# The plant virosphere: catalogue, determinants of discovery, and the scale of what remains

**DOI:** 10.64898/2026.12.20.775680

**Authors:** Humberto Debat, Nicolas Bejerman

**Affiliations:** Instituto Nacional de Tecnología Agropecuaria, Instituto de Patología Vegetal (IPAVE-CIAP-INTA), Córdoba, Argentina

**Keywords:** plant virome, virus discovery, virosphere size, metagenomics, sequence read archive, sampling bias

## Abstract

How much of the plant virosphere is described, and what governs the rate at which it is being revealed, are unquantified. Combining every plant-infecting virus record in GenBank and ICTV species data with the complete record of plant sequencing in the public read archives, we estimate the size of the plant virosphere and identify what limits its discovery.

Public archives contain 163,326 records describing 3,704 plant-infecting virus species across 2,800 hosts, on uneven evidence: two thirds of records are shorter than 1.5 kb, 16% of species have no near-complete genome, and 40% rest on a single isolate. Virus richness accumulates with exponents of 0.640 against years of sampling, 0.506 against sequencing effort and 0.159 against geographic range, making time four times stronger an axis than geography. Host viromes are close to disjoint, with a mean pairwise overlap of 0.053, so wild plant viromes are not a redundant sample of crop viromes.

Applying these parameters across plant families gives a plant-infecting virosphere of approximately 519,000 virus species over a ten-year window (90% CI 395,000– 682,000), of which 0.71% is described; the interval propagates parameter uncertainty only, not structural uncertainty in the model, and the central value should be read as order-of-magnitude; because richness per host does not saturate, the estimate ranges from 337,000 for a single snapshot to 1,047,000 over thirty years. Growth models validated by out-of-sample backcasting project 6,166 described species by 2036, or 1.4% of the census.

Neither sequencing capacity nor taxonomic throughput limits discovery: yield has fallen from 410 to 19 species per thousand sequences, global sequencing output peaked in 2022, and formal taxonomy is keeping pace. The constraints are compositional. Of 831,399 plant transcriptomic runs, 854 used chemistry optimal of revealing viruses, covering 28 plant species; 1.69% of plant species have virus-informative data; and nine laboratory model species receive 2,336 times the sequencing of a wild species. DNA and RNA viruses are discovered through separate technological economies, and the post-2018 decline in DNA virus description is confined to *Geminiviridae* rather than reflecting saturation. The undescribed virosphere is concentrated in large tropical families, in weeds of cultivated land, and in material already held in herbaria.

## Introduction

Plant virology has described roughly 3,700 virus species. Whether that represents a substantial fraction of what exists or a negligible one is not known, and the question has practical consequences: it determines whether the discipline’s central task is characterisation of a nearly complete inventory or exploration of a largely unknown one. Estimates of global viral diversity provide little guidance. Combining prokaryote species counts with measured virome sizes yields totals for the earth virome between 10^8^ and 10^12^ virus species [1], an interval that reflects genuine uncertainty in the number of prokaryotic hosts. Plants are a more tractable case. The vascular flora is enumerated to within roughly 25%, plant virus records carry host annotations, and the sequencing effort behind those records is itself documented in the public archives. The parameters needed to bound the plant virosphere are therefore measurable rather than assumable.

Three observations motivate this work. First, the sequencing available to plant virology has grown by three orders of magnitude while descriptions have grown by one. This is usually read as a lag, on the expectation that improved detection will close it. An alternative reading is that discovery accumulates sublinearly against effort, in which case the gap is structural and will widen regardless of algorithmic improvement. The two readings imply opposite strategies and are distinguishable from the record.

Second, the catalogue’s per-species evidence has not kept pace with its growth. Species are increasingly erected from sequence alone, and concerns that metagenomic pipelines overestimate viral diversity through false positives and misclassification have prompted purpose-built corrective tools [2]. Less examined is the sufficiency of the evidence behind species that are not spurious: how many rest on complete genomes, how many on a single isolate, and whether the host ranges recorded for them reflect biology or sampling.

Third, the plant sequencing archive was assembled for purposes other than virology. Its composition, which species, which tissues, which seasons, which library chemistries, was determined by questions in plant development, breeding and stress physiology. Because virus discovery from public data is largely a by-product of that effort, the shape of the described virosphere should carry the shape of the archive. Whether it does, and how strongly, has not been measured.

Two further considerations bear on any estimate. Virus richness per host is known to depend on sampling effort, but it also depends on where and when a host is sampled, and these dependencies have not been quantified for plants in a form that can be applied to a census. And the extent to which viruses are shared between host species, a parameter that scales any extrapolation from sampled to unsampled plants, has been inferred from record counts that are themselves effort-limited. Whether wild plant viromes are largely distinct from crop viromes or a nested subset of them determines whether the unsampled flora represents genuinely new diversity, and it is directly testable from host–virus incidence structure. Recent agroecosystem surveys suggest the former, with the majority of novel species in one nationwide survey detected exclusively in non-crop plants [3].

This study addresses four questions. What does the described plant virosphere contain, and how solid is the evidence behind it? What has determined which viruses are in it, effort, method, chemistry, host choice, geography? What rules govern how plant virus richness accumulates along the axes of effort, time, space and host phylogeny? And, given those rules, how large is the plant virosphere, how much of it will be described in the coming decade, and where does the remainder lie?

## Results

### The described plant virosphere is a thin catalogue

Public archives contain 163,326 nucleotide records of plant-infecting viruses, describing 3,704 virus species across 2,800 plant host species (Figure 2; Table S6). The evidence supporting those species is markedly weaker than the count suggests.

Two thirds of records are shorter than 1.5 kb, and the median record is 855 nt (Figure 2a). These are coat protein or polymerase fragments rather than genomes. Aggregated to the species level, 607 of the 3,704 described species (16.4%) have no record annotated as a complete genome or complete sequence, classified from the GenBank record definition rather than a fixed length threshold (Figure 2b). For about one in six of the catalogue there is therefore no near-complete genome, and no basis for the genome organisation and functional inference that classification presupposes.

A second, independent measure gives a similar picture. Isolate names are present on 94.4% of records, and 1,472 species (39.7% of the catalogue) are known from a single isolate (Figure 2b). For these there is no population-level information of any kind: no within-species diversity, no geographic structure, no repeat sampling.

Host range is similarly overstated as a biological property. Raw host breadth is 3.28 plant hosts per virus species, and 63.4% of species are recorded from a single host (Figure 2d). This apparent specificity is an artefact of sampling depth. Breadth scales as records^0.41 (r = 0.79): virus species with at least 10 records average 8.1 hosts, those with at least 200 average 25.5, and those with at least 1,000 average 53.1 (Figure 2e). Extrapolated to complete sampling, effort-corrected host breadth is 12– 23. The raw value is a floor imposed by sequencing effort, not an estimate of host specificity, and plant viruses are shared across hosts far more extensively than the records imply.

Restricting analysis to near-complete genome records raises the host-accumulation exponent for RNA viruses, from 0.81 to 0.87, but leaves it essentially unchanged for DNA viruses (0.80 to 0.80), whose records are mostly complete already. Fragmentary RNA records therefore describe, disproportionately, viruses already known from other hosts, inflating apparent redundancy rather than apparent novelty.

### Discovery has accelerated while its efficiency has collapsed

The rate at which plant virus species are described has approximately doubled every decade: 20 species per year through the 1990s, 90 through the 2000s, 150 through the 2010s, and 328 per year since 2020 (Figure 4a). Because deposition lags collection by a median of 2.76 years, the most recent two to three years of this series are provisional. Sequencing output over the same period grew far faster. Plant virus sequences deposited per year rose from 12 in the late 1980s to 11,521 in the early 2020s, roughly a thousandfold, while species descriptions rose sixteenfold. Yield fell from 410 species per 1,000 sequences in 1985–94 to 19 in 2020–24, and has been flat since 2010 (Figure 4b). Discovery accumulates against sequencing effort with an exponent of 0.506 (SE 0.012), so doubling the sequences examined returns approximately 42% more species (Figure 4c).

The constraint is not the taxonomic process. Across twelve archived Master Species Lists, ICTV-ratified plant virus species rose from 1,311 in 2015 to 3,579 in 2025 [4–6], a factor of 2.73, while discrete entities recovered from sequence rose by a factor of 2.15 over the same period (Figure 4d). The ratio of recovered entities to ratified species narrowed from 3.48 to 2.74. Formal taxonomy has been closing the gap, not falling behind, in part because the ICTV began accepting species defined by sequence alone; large ratification cycles in 2020 and 2023 added 382 and 490 plant virus species respectively, the latter coinciding with the creation of the phylum *Ambiviricota* and the completion of binomial renaming [6].

Nor is the constraint sequencing capacity in the simple sense. Global ENA output peaked in 2022 and has not recovered, and plant-specific run growth fell from 23.4% per year over the past decade to 8.0% over the past five (Figure 9d). Under an effort-driven model with an exponent of 0.506, even a renewed 35% annual growth in sequencing would raise described species by only about 49% by 2036 (computed on the loose species base of 4,564, not the ICTV base of 3,704 used for the model-averaged projection above, so the two percentages are not directly comparable).

### Virus description lags the data it is drawn from by a median of five years

Because a virus is dated here by the deposition of its sequence rather than by the generation of the host material that contained it, description and data generation are separable events, and the interval between them is directly measurable for viruses recovered by re-mining. Third Party Annotation records are by definition assembled from existing public data and carry a link to their source run. Across 330 plant-virus TPA records for which both dates are recoverable, the median virus was described five years after its source data became public; 83% were described at least three years after, and 55% at least five (Figure 10a, Table S4). The joint distribution of source-run and description years shows the interval widening rather than closing: descriptions deposited in recent years draw on progressively older archived runs (Figure 10b).

Data mining therefore operates on an accumulating backlog, and its annual yield tracks the depth of the archive rather than the current year’s sequencing.

### DNA and RNA viruses are discovered through separate economies

Plant virus discovery proceeds through two routes that differ in method, cost, output and geography (Figure 3). DNA viruses account for 36.5% of described species but only 24.3% of sequence records: they are described from fewer sequences each (Figure 3a). They are also far better characterised. 65.4% of DNA virus records are near-complete genomes against 29.8% of RNA virus records (Figure 3b), and median DNA record length rises to approximately 2,600 nt from 2016 onward and remains there, the geminivirid genome component, recovered whole (Figure 2c). Median RNA record length was 844 nt in 2000 and 1,061 nt in 2025.

The mechanism is a difference in accessible chemistry. Circular single-stranded DNA genomes can be amplified by rolling-circle amplification with phi29 polymerase and sequenced by Sanger, yielding complete genomes at low cost without high-throughput infrastructure or assembly. Complete RNA virus genomes usually require high-throughput sequencing and assembly, where assembly rather than detection is the limiting step [7]. The rolling-circle route is well established for characterising novel geminivirids [8,9]. Rolling-circle amplification with Sanger sequencing has therefore yielded a higher proportion of complete genomes than high-throughput sequencing for two decades, and the difference persists.

Geography follows method. The DNA share of a country’s plant virus records, computed by sample origin, ranges from 87% in Pakistan and 56% in India through 55% in Mexico and 43% in Nigeria to 16% in China and 6% in Canada (Figure 3d). Countries with limited sequencing infrastructure describe the part of the virosphere their available methods can reach, and they do so productively: India has described 390 DNA virus species, second only to the United States.

The two routes have diverged sharply. Between 2012–17 and 2018–25, RNA species descriptions rose from 58 to 159 per year while DNA descriptions fell from 68 to 43 (Figure 3c). Before 2018 DNA discovery was outpacing RNA. The decline is not general to DNA viruses: *Genomoviridae* species descriptions grew 7.5-fold between 2006–15 and 2016–25, while *Geminiviridae* fell by half (433 to 223 species) and their *Tolecusatellitidae* satellites likewise (123 to 61) (Figure 3e). The plateau is confined to the two taxa that dominated rolling-circle discovery, and reflects a shift of effort toward high-throughput pipelines poorly suited to circular single-stranded DNA rather than exhaustion of geminivirid diversity, of which an estimated 0.58% is described.

The fastest-growing families are those classical methods could not reach: *Amalgaviridae* (3 to 69 species, 23-fold), *Rhabdoviridae* (15 to 131, 8.7-fold) and *Genomoviridae* (4 to 30, 7.5-fold); *Phenuiviridae* grew from 1 to 20 species, a ratio resting on a single species in the earlier window and therefore reported as a count rather than a fold change. *Amalgaviridae* in particular are asymptomatic, persistent and vertically transmitted, and were effectively invisible to symptom-driven survey.

### The archive was not built to find viruses

Coverage of the plant kingdom is far thinner than sequencing volume implies, and its shape reflects the purposes for which plants have been sequenced (Figure 6).

Of the 426,951 accepted vascular plant species in the GBIF backbone, 20.05% have sequence data of any kind, 3.32% have transcriptomic data, and 7,124 species, 1.69%, have data generated by chemistry prone to revealing viruses, rRNA-depleted, small-RNA or random-primed non-poly-A libraries (Figure 6a). Small-RNA libraries, the most virus-informative plant chemistry, exist for 556 species, or one in seven hundred and seventy.

Effort is highly concentrated. Ten species account for 42.4% of all 2.87 million plant sequencing runs, with *Arabidopsis thaliana* alone at 9.6% (Figure 6c). A crop species receives a mean of 10,156 runs against 15 for a wild species, a factor of 694. The 163 cultivated species examined here constitute 0.04% of the flora and absorb 51.6% of plant sequencing. Nine laboratory model species, among them *Arabidopsis thaliana, Nicotiana benthamiana* and *Medicago truncatula*, absorb a further 10.8%, 307,586 runs between them, at a mean of 34,176 each and 2,336 times the sequencing received by a wild species.

Coverage falls as families grow larger. *Asteraceae*, with 41,756 species, has transcriptomic data for 618 of them (1.48%); *Orchidaceae* 330 of 33,355 (0.99%); *Rubiaceae* 82 of 15,594 (0.53%); *Melastomataceae* 25 of 6,189 (0.40%) (Figure 6b; Table S2, and Table S5 for all 778 families). *Poaceae* and *Brassicaceae* together hold 403,681 transcriptomic runs for 19,446 species, while *Asteraceae* and *Orchidaceae* hold 21,615 runs for 75,111 species, a seventyfold difference in sequencing per species between the crop-and-model families and the two largest plant families.

Direct examination of library construction protocols shows how little of this sequencing was designed to detect viruses. Across 831,399 plant transcriptomic runs, 356 mention rolling-circle amplification, 157 mention double-stranded RNA enrichment, and none mention virion-associated nucleic acid. Runs mentioning any virus-aware chemistry number 854, or 0.10% of the archive, and cover 28 plant species in 13 families (Figure 2f). Since protocol text is populated for only 29.7% of runs these are lower bounds, but the order of magnitude is not in doubt: essentially all plant virus discovery from public sequence data is a by-product of experiments designed for other purposes.

Sampling is also restricted in tissue and season. Of runs recording tissue, 30.4% are leaf and 13.7% root, while pollen, the compartment relevant to seed transmission and pollinator-mediated spread, accounts for 0.29% (Figure 6e). Of the 135,301 runs with a parseable collection date, 35% were collected in June, July or August against 25% expected under uniformity for a three-month window, a 1.4-fold enrichment, and 16% in December through February (Figure 9f). Collection date is recorded for 42.3% of runs but parses for only 16.3%.

### Sampling is geographically displaced from plant diversity

Sequencing effort and plant diversity are close to inversely distributed (Figure 7). Measuring each country’s share of plant diversity from a random sample of the flora, and its share of geolocated plant sequencing from the archive, China sequences at 3.65 times parity while Brazil sits at 0.02, Colombia and Peru at 0.02, Indonesia at 0.01, and Venezuela, the Democratic Republic of the Congo and Papua New Guinea at effectively zero (Figure 7a; Table S3). Because GBIF occurrence data itself over-represents Europe and North America, these tropical deficits are conservative.

The pattern holds at coordinate resolution. Of the 3.9% of runs carrying coordinates, 54.8% fall in the northern subtropics and 28.9% in the northern temperate zone, while 13.6% fall in the tropics; the southern hemisphere contributes 7% in total; the southern and tropical bands overlap, so the categories are not a partition and do not sum to 100% (Figure 7b). Georeferenced sampling occupies 1,159 one-degree cells, of which 21.4% contain a single run.

Sampling bias extends to which plants are chosen. The hosts that have virus data occupy a median of 91 countries; a random vascular plant species occupies 7 (Figure 7d). Even the narrowest quartile of virus-sampled hosts spans 27 countries. Virus data therefore comes overwhelmingly from unusually widespread plants, and the narrow-range species that constitute most of the flora are almost unrepresented.

Provenance is displaced from origin. Submitter country and country of origin are both present for 140,575 records and agree in 77.5%, correlating across countries at r = 0.74. For countries of origin with at least 300 records, Ghana, Gabon, the Democratic Republic of the Congo and the Central African Republic have 100% of their plant virus records submitted from abroad, with Madagascar at 99%, Sudan 98% and Côte d’Ivoire 90% (Figure 7e). The United States submits 14.7% of records but supplies 9.6% of the underlying material; France submits 6.5% and supplies 2.1%. This displacement is a measurement problem as well as an equity one. Country-level statements about virus distribution built on submitter country attribute biodiversity to the institutions that sequence it: on submitter country Ireland appears to have a plant virome that is 84.3% DNA viruses, whereas by sample origin the figure is 1.5%.

### Three scaling laws govern the accumulation of plant virus richness

Virus richness accumulates along three measurable axes, and their exponents differ substantially (Figure 5a). Time is the strongest axis. Across 95 hosts sampled in at least eight distinct years, virus richness accumulates with years of sampling at an exponent of 0.640. A host sampled in a single year yields a median of one seventh of the richness it yields across decades: *Solanum lycopersicum* has 425 virus species recorded across 34 years and a mean of 42.9 in any one year; *Nicotiana tabacum* 151 across 33 years and 11.4 in one.

Sequencing effort is intermediate, with an exponent of 0.506 (SE 0.012) across 1,236 hosts. Geography is the weakest, at 0.159 (SE 0.015). This is lower than an analysis restricted to well-sampled hosts suggests, because the relationship flattens among narrow-range species: fitted on hosts occupying ten countries or fewer, the range coefficient falls to 0.055. Richness does rise with range, but weakly. That time exceeds geography has a direct consequence for sampling design: resampling a host across years yields more than sampling it across additional countries.

A fourth axis operates across host taxa. Adding host species within a genus accumulates viruses at an exponent of 0.789; adding genera within a family, 0.865; adding families, 0.936 (Figure 5b, c). An exponent of 1 would indicate no sharing between the units sampled. Virus sharing therefore decays with host phylogenetic distance, and a newly sampled family is worth approximately 1.19 times a newly sampled genus, which is worth 1.19 times a new species of an already-sampled genus.

### Wild plant viromes are not a redundant sample of crop viromes

Whether sampling wild plants yields new viruses or re-finds known ones determines whether the undescribed virosphere is reachable at all. It is directly testable from the host–virus incidence structure. Viromes are close to disjoint. The mean overlap between two host viromes, expressed as shared species divided by the smaller virome, is 0.053, and one virome is a strict subset of another in 0.1% of host pairs. Displayed as an incidence matrix ordered by virome size and virus prevalence, in which a nested structure would appear as a filled triangle, the observed matrix is 10.2% filled and scattered (Figure 5d). Of virus species recorded from wild hosts, 64.4% are recorded from no crop; of those recorded from crops, 51.8% are recorded from no wild host.

Richness per host differs by host class, and not in the direction sampling effort would predict. Rarefied to 50 records, weeds of cultivated land carry a median of 21.7 virus species per host, crops 11.9, and other wild plants 8.3 (Figure 5e). Weeds receive 1.8% of plant sequencing and 1,777 runs per species, against 10,156 for crops and 34,176 for laboratory model species. This result rests on the five weed hosts meeting the rarefaction threshold and is better regarded as a strong hypothesis than a settled parameter, but it is consistent with the individual case that first indicated it: *Dinebra chinensis*, a rice-paddy weed sampled 96 times, yields more virus species per unit effort than tomato sampled 12,370 times.

Proximity to agriculture predicts richness ecologically rather than phylogenetically. Along a gradient from crops through weeds of cultivated land, crop wild relatives, other members of crop families, and species with no crop relative, richness at equal effort is 11.9, 21.7, 7.5, 8.3 and 9.2 respectively (Figure 8d). Crop wild relatives, the plants taxonomically closest to crops, carry the fewest viruses per unit effort of any class.

### The plant virosphere is estimated at a few hundred thousand species

Combining measured richness, host-taxonomic accumulation, range, virome overlap and temporal accumulation, the plant-infecting virosphere over a ten-year window is estimated at 519,000 virus species (90% CI 395,000–682,000), of which the 3,704 described represent 0.71% (Figure 1a, b; Table S1 and Table S5).

**Figure 1.**
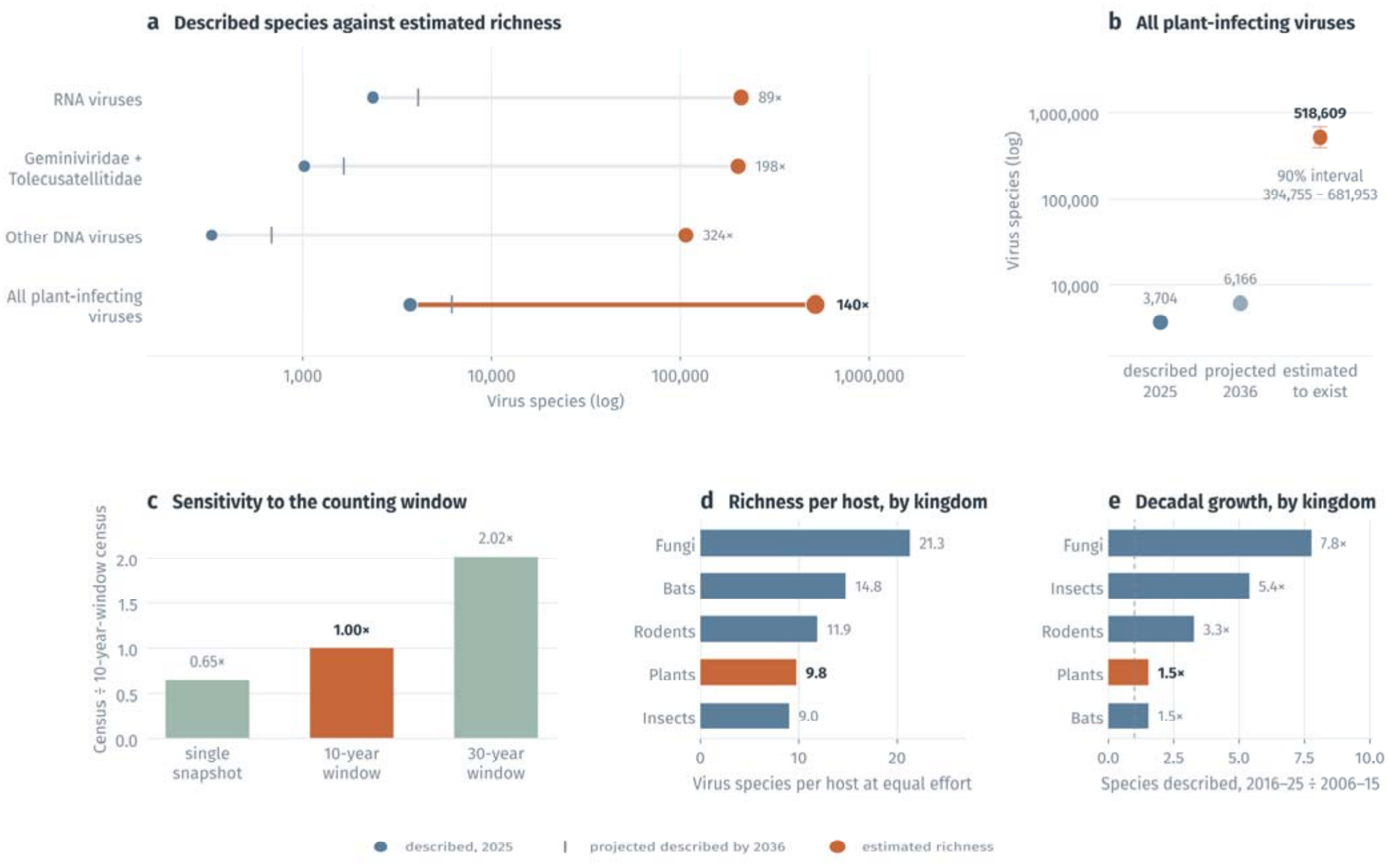
The plant virosphere: ∼519,000 species, of which 0.7% are described. Values in panel c are expressed relative to the ten-year window, which is adopted throughout as the conservative default; the ratio is invariant to the absolute census. A single snapshot gives 0.65x and a thirty-year window 2.02x the ten-year total. **(a)** Described species (solid), projected described by 2036 (mid tone) and estimated total (pale) for each of three clades, on a logarithmic axis. Clades are RNA viruses, Geminiviridae with their Tolecusatellitidae satellites, and all other DNA viruses; Geminiviridae are separated because their discovery trajectory differs from other DNA viruses. Census values are the medians of a Monte Carlo model in which each plant family’s virus richness is projected from its sampled hosts to its full species count using a within-family accumulation exponent of 0.78, then corrected for host range, cross-family overlap (measured at 0.053), unclassified viruses (1.13) and a ten-year temporal window (1.54). Percentages beside each bar are described ÷ estimated. **(b)** The same three quantities for all plant-infecting viruses combined. The error bar on the rightmost point is the 90% credible interval of the Monte Carlo (395,000– 682,000). *Caveat: the interval propagates parameter uncertainty but not structural uncertainty in the model itself, and is therefore optimistic*. **(c)** Sensitivity of the census to the temporal window. Because virus richness per host continues to accumulate with years of sampling (exponent 0.640) and does not saturate, “how many viruses exist” depends on the period over which existence is assessed. The ten-year value is adopted throughout as the conservative default. *This is a definitional choice, not an empirical result*. **(d)** Virus species per host species after rarefaction to a common sampling depth of 50 records, for five host kingdoms analysed through the identical pipeline. Birds are excluded: their records are dominated by influenza surveillance, giving 0.2 viruses per host and no meaningful diversity signal. *Caveat: absolute values are ∼10× below estimates from systematic sampling, which reports approximately 58 viruses per mammal species [16], because GenBank records are opportunistic. Relative comparison between kingdoms is the interpretable quantity*. **(e)** Ratio of new virus species described per year in 2016–25 to 2006–15, by host kingdom. Bats match plants at 1.5× for a different reason: bat virology surged after 2003 and has since plateaued.

**Figure 2.**
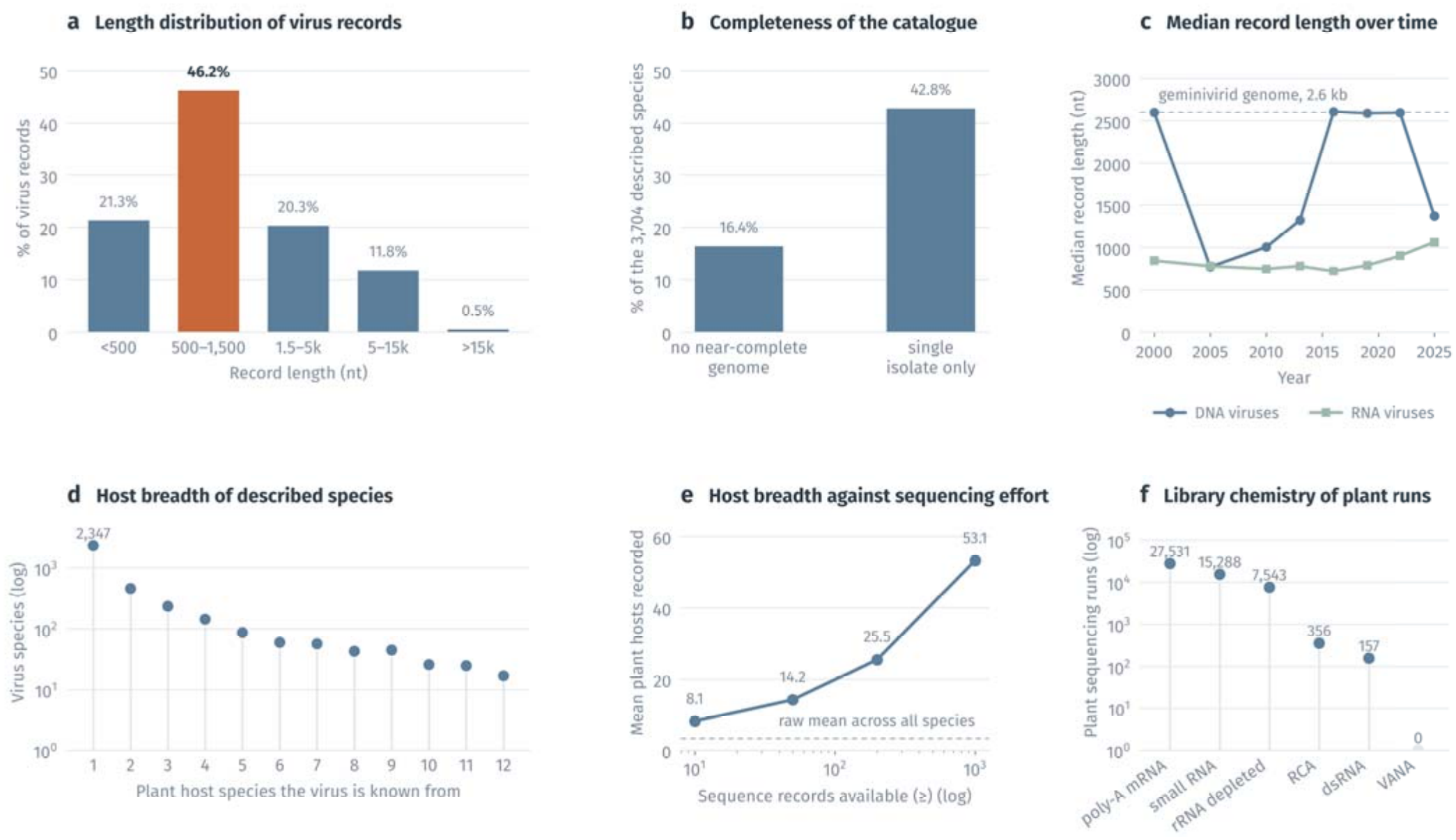
What the described plant virosphere consists of. **(a)** Length distribution of all 163,326 plant virus nucleotide records. Median 855 nt. **(b)** Percentage of the 3,704 described plant virus species for which no record is a near-complete genome, and percentage known from only a single named isolate. A record is counted as near-complete when its GenBank definition line designates it a complete genome or complete sequence, or, for records designated complete cds or carrying no completeness term, when its length reaches 80% of the family’s median complete-genome length (Methods); this replaces a fixed length threshold, which mis-scores the small-genome families. A species is near-complete if any of its records qualifies. These are independent measures of catalogue thinness and are not mutually exclusive. **(c)** Median record length by year and genome type. The dotted line marks the ∼2.6 kb geminivirid genome component. The step in DNA records around 2016 reflects adoption of rolling-circle amplification, which recovers whole circular genomes. **(d)** Number of virus species recorded from 1, 2, 3 … distinct plant host species, logarithmic y-axis, truncated at 12 hosts. 63.4% of species are recorded from a single host. **(e)** Mean number of plant hosts recorded per virus species, for virus species with at least the indicated number of sequence records. The dashed line is the raw mean across all species (3.28). The rise from 8.1 to 53.1 demonstrates that apparent host specificity is largely a sampling artefact; the raw mean is a floor, not an estimate. **(f)** Plant sequencing runs whose free-text `library_construction_protocol` field matches each method, logarithmic axis. Only 29.7% of runs carry any protocol text, so these are lower bounds. VANA is absent entirely. Runs matching any virus-aware method (dsRNA, VANA, rolling-circle or explicit virus enrichment) total 854, or 0.10% of the archive, and cover 28 plant species.

**Figure 3.**
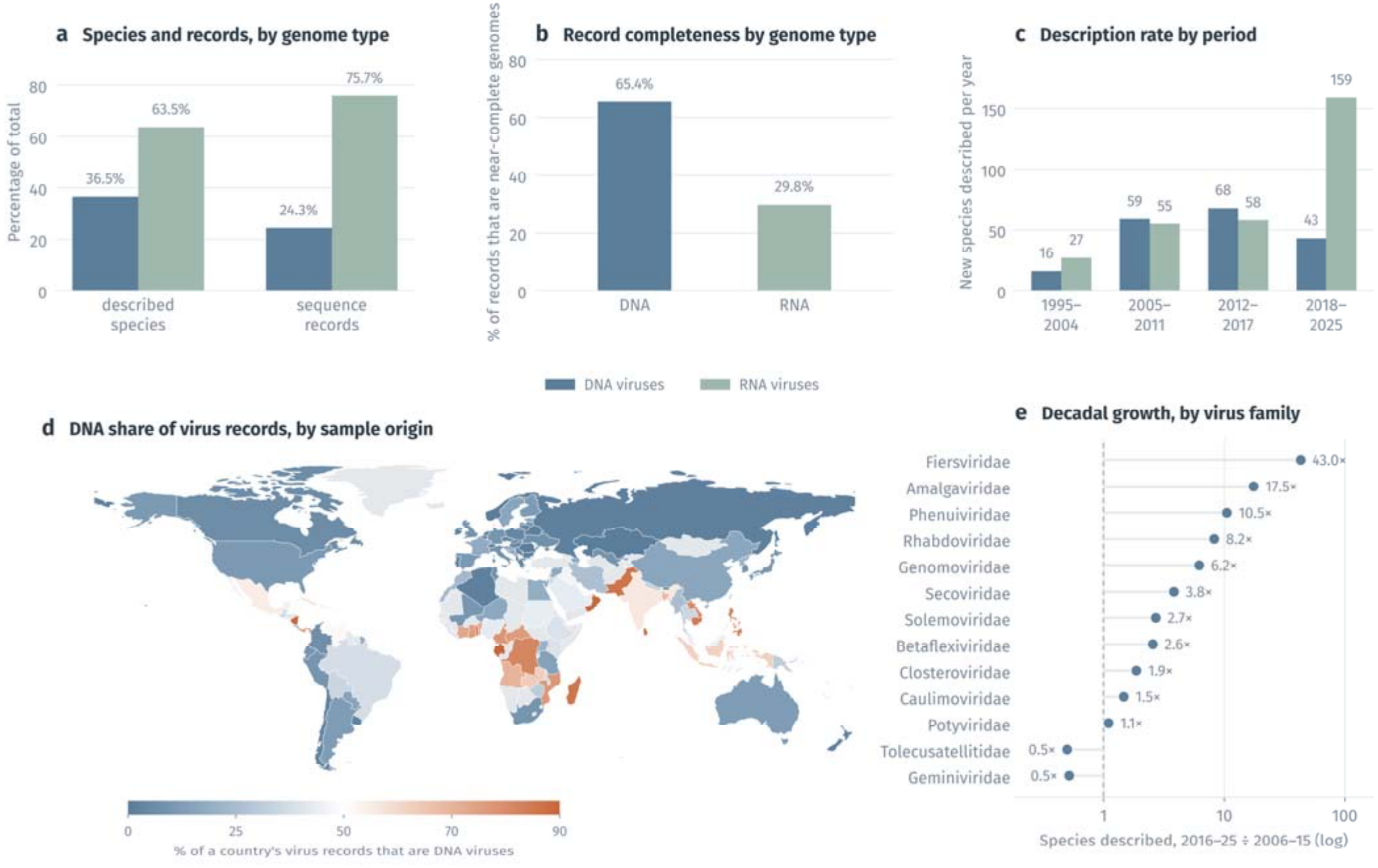
DNA and RNA plant viruses are discovered by different methods, in different countries. **(a)** Share of described species and of sequence records accounted for by each genome type. Genome type is assigned from ICTV MSL41 by species, then genus, then family. **(b)** Percentage of records that are near-complete genomes, by genome type, classified from the GenBank record definition rather than a fixed length threshold (Methods). **(c)** New species described per year, averaged within four periods chosen to bracket the arrival of high-throughput sequencing. **(d)** Choropleth of the percentage of a country’s plant virus records that are DNA viruses, by sample origin country, for 121 countries with at least 40 records. Grey indicates fewer than 40 records or none. **(e)** Ratio of species described in 2016–25 to 2006–15, by virus family, logarithmic axis, for families with at least 20 species described in the recent period. Colour encodes the same ratio. Values below 1 indicate declining discovery.

The estimate is close to evenly divided between clades, despite their unequal representation in the records: RNA viruses 210,000 species (1.12% described), *Geminiviridae* with satellites 202,000 (0.51%), and other DNA viruses 107,000 (0.31%) (Table 1). Non-geminivirid DNA viruses are the least explored group, and separating them from *Geminiviridae* is necessary: pooled, their high growth rate is masked by the geminivirid decline. Expressed as discrete entities at 90% nucleotide identity, and applying the segment-corrected inflation factor of 1.82, the census is approximately 944,000 entities (562,000–1,210,000).

**Table 1.**
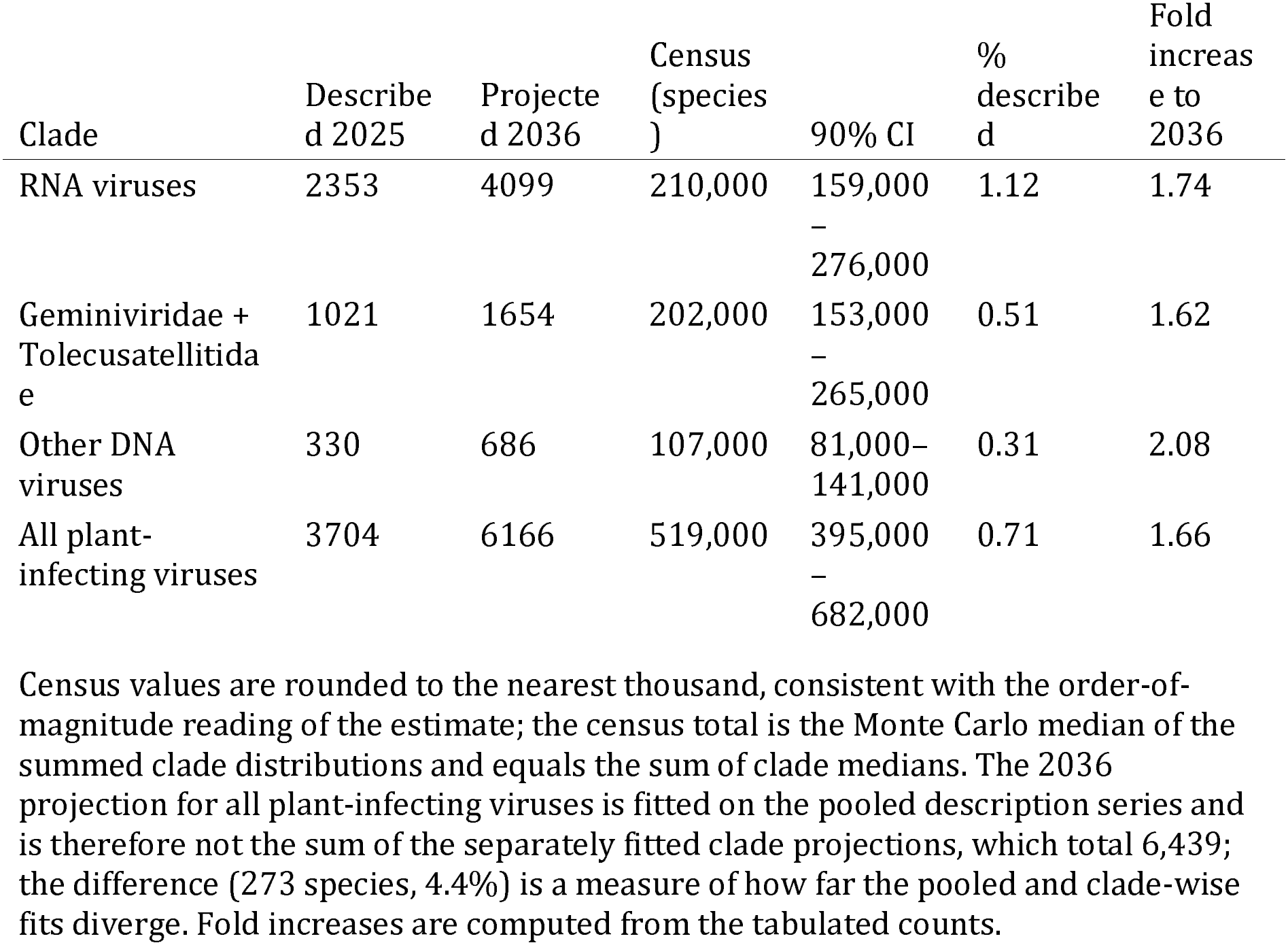
The plant virosphere by clade, with 90% Monte Carlo interval and fractions described.

The figure depends on the period over which existence is assessed, because richness per host does not saturate with continued sampling. Under a single-snapshot convention the census is 337,000; over a ten-year window 519,000; over thirty years 1,047,000 (Figure 1c). The ten-year value is used throughout. This dependence is a property of the system, not an artefact of the model: any statement about how many plant viruses exist requires a stated time horizon.

### Described species are projected to reach 6,166 by 2036, a 1.66-fold increase

Six growth models were fitted to the cumulative discovery record and validated by refitting to 1990–2015 and predicting the observed 2025 total. The models that project approximately a doubling are those that predict the present correctly: power law errs by −4.5% and cubic by −8.7%, while exponential overshoots by 69.4% and logistic and linear undershoot by roughly 47% (Figure 9c).

The model-averaged projection gives 6,166 described species by 2036, a 1.66-fold increase, reaching 1.4% of the census (Figure 1b, 4e). The clades diverge: other DNA viruses 2.08-fold, RNA viruses 1.74-fold, *Geminiviridae* 1.62-fold. On a release-date basis and given the 2.76-year deposition lag, this describes field activity to approximately 2033. The apparent tension between a discovery rate that doubles each decade and a cumulative total that grows only 1.7-fold in ten years is not a contradiction. The rate is rising polynomially against a base that is already large.

**Figure 4.**
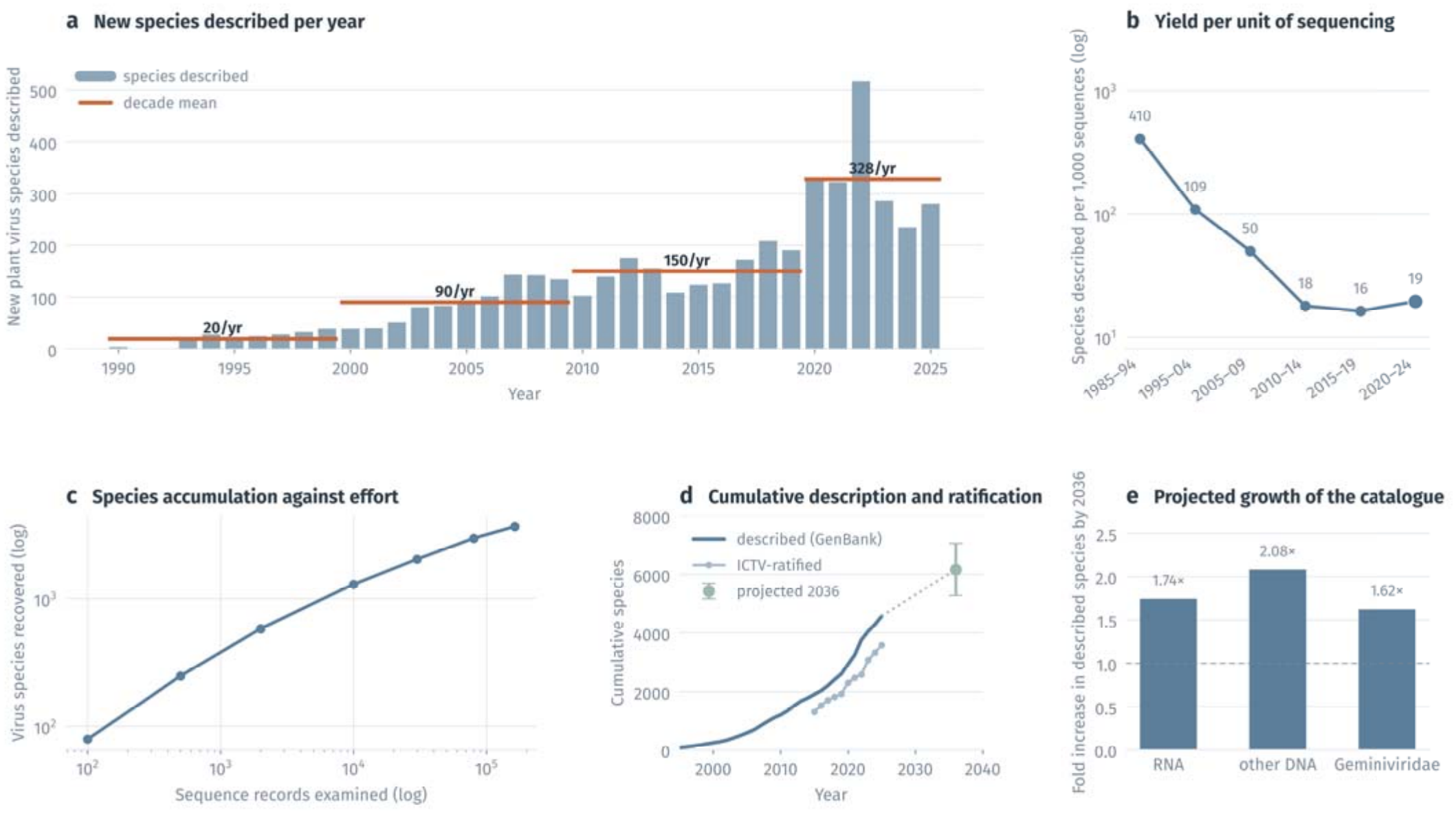
Discovery accelerates, but efficiency per sequence has collapsed. **(a)** New plant virus species described per year, dated by first deposition of any sequence of that species. Horizontal rules are decade means: 20, 90, 150 and 328 species per year for the 1990s, 2000s, 2010s and 2020–25. *Deposition lag is 2*.*76 years (median), so the last two to three years are provisional and may rise as material is released*. **(b)** Species described per 1,000 plant virus sequences deposited, by period, logarithmic axis. **(c)** Species accumulation against sequencing effort, from random subsamples of the record set. The fitted exponent is 0.506. **(d)** Cumulative described species (GenBank, teal) against cumulative ICTV-ratified plant virus species (purple), compiled from twelve archived Master Species Lists, MSL30 (2015) to MSL41 (2025). The 2036 point is the model-averaged projection with its 90% interval. *ICTV counts include species entering by reclassification as well as by new discovery; the 2020 and 2023 steps coincide with megataxonomy reorganisations*. **(e)** Projected fold increase in described species by 2036, by clade, from monotone-constrained growth models selected by out-of-sample backcast error.

**Figure 5.**
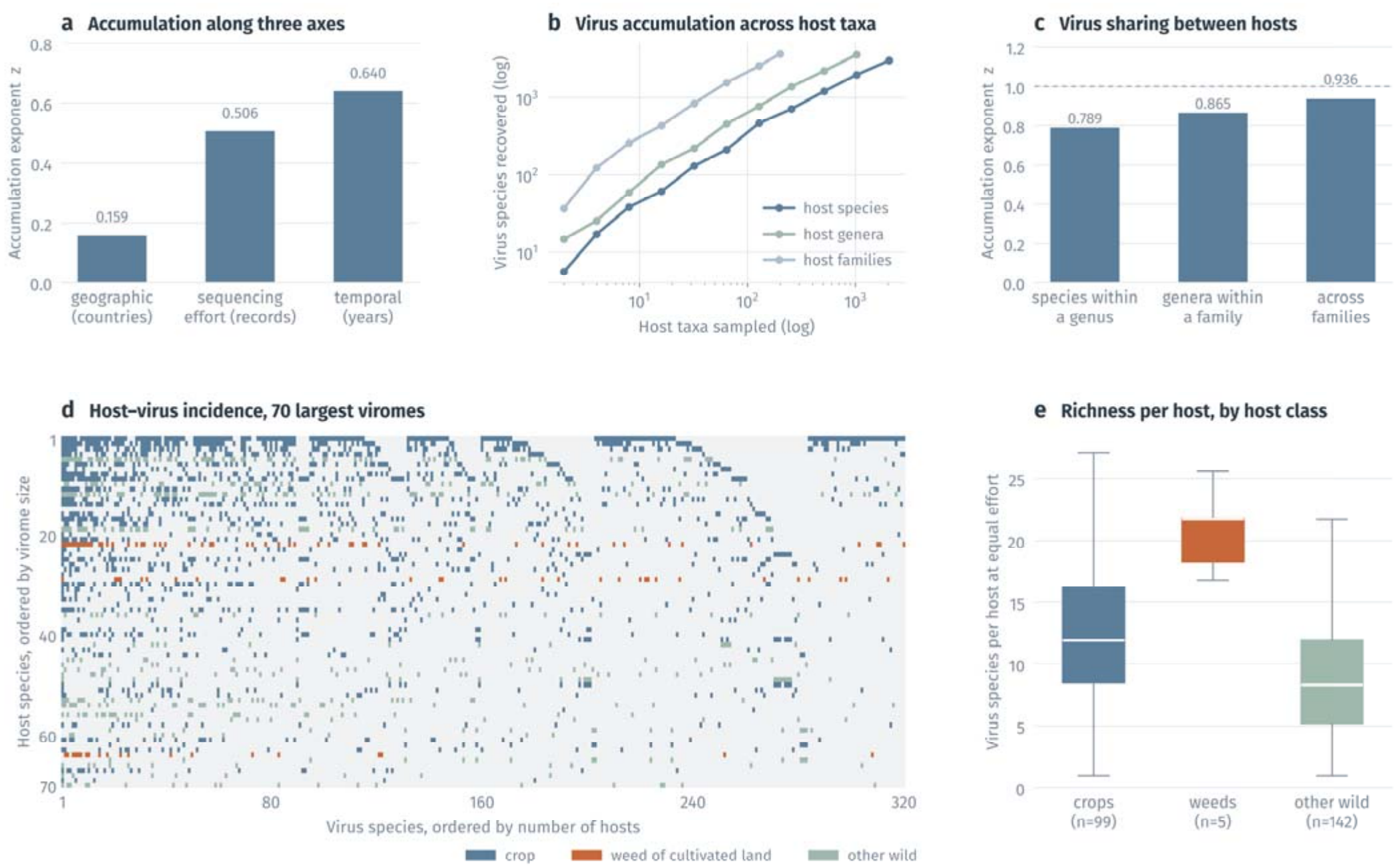
How plant virus richness accumulates, and why wild hosts are not redundant. **(a)** The three measured accumulation exponents. Geographic: virus richness against number of countries a host is sampled in (376 hosts with at least 20 virus records). Effort: richness against sequence records (1,236 hosts). Temporal: richness against distinct years sampled (95 hosts, ≥8 years and ≥200 records). **(b)** Virus species recovered against number of host taxa sampled, at species, genus and family level, from 40 random subsamples per point. Higher curves indicate less sharing between the units sampled. **(c)** Accumulation exponents from (b) expressed as single values. An exponent of 1 would mean each newly sampled unit contributes entirely novel viruses. **(d)** Host-by-virus incidence matrix for the 70 hosts with the largest viromes and the 320 most prevalent viruses. Rows ordered by virome size, columns by number of hosts. Filled cells coloured by host class. A perfectly nested structure would appear as a filled triangle; the observed matrix is 10.2% filled and scattered. *Truncation to 70 × 320 is for legibility; the full matrix is sparser still*. **(e)** Virus species per host after rarefaction to 50 records, by host class. Medians annotated.

**Figure 6.**
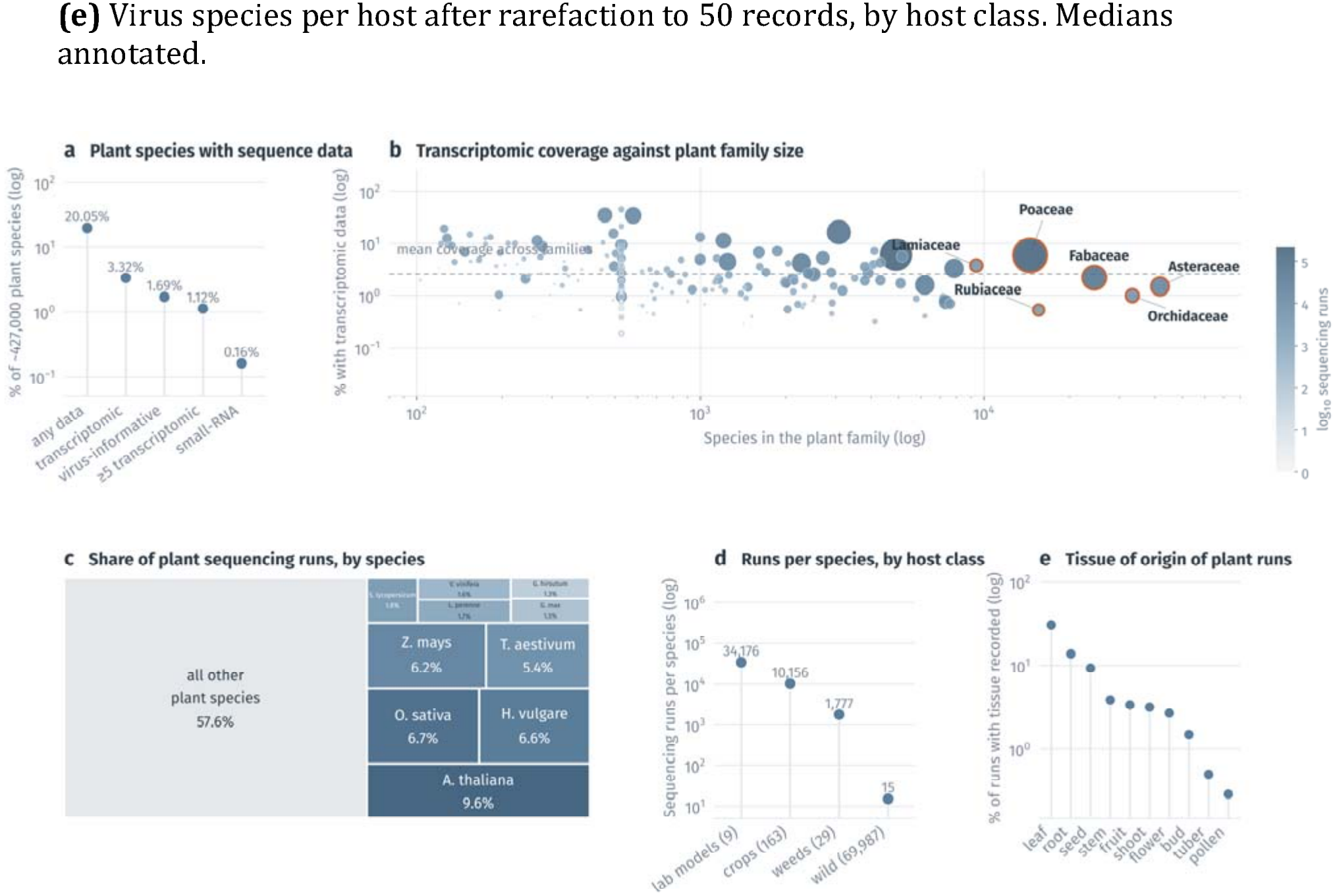
How little of the plant kingdom has been sequenced in a way that can reveal viruses. **(a)** Percentage of ∼427,000 accepted vascular plant species with each class of data, logarithmic axis. “Virus-informative” means rRNA-depleted, small-RNA, or random-primed non-poly-A libraries. Categories overlap and are ordered by magnitude, not nested. **(b)** Percentage of species within each plant family that have transcriptomic data, against family size. Point area is proportional to the square root of runs; colour encodes log_10_ runs. Families with fewer than 100 species are excluded. Dashed line is the mean coverage across families. **(c)** Treemap of plant sequencing runs, ten most-sequenced species against all others. Areas are proportional to share of 2.87 million runs. **(d)** Sequencing runs per species by host class, logarithmic axis. Laboratory model species are kept separate from crops throughout: their virus records reflect experimental inoculation rather than natural infection, as Figure 9b shows. Nine model species, *Arabidopsis thaliana, Nicotiana benthamiana, Nicotiana glutinosa, Medicago truncatula, Brachypodium distachyon, Setaria viridis, Lotus japonicus, Physcomitrium patens and Chenopodium quinoa*, receive a mean of 34,176 runs each, against 15 for a wild species. **(e)** Distribution of `tissue_type` across the 666,713 runs (80.2%) where it is recorded, logarithmic axis. *Free-text field, bucketed by keyword; unclassifiable entries are omitted, so values do not sum to 100*.

**Figure 7.**
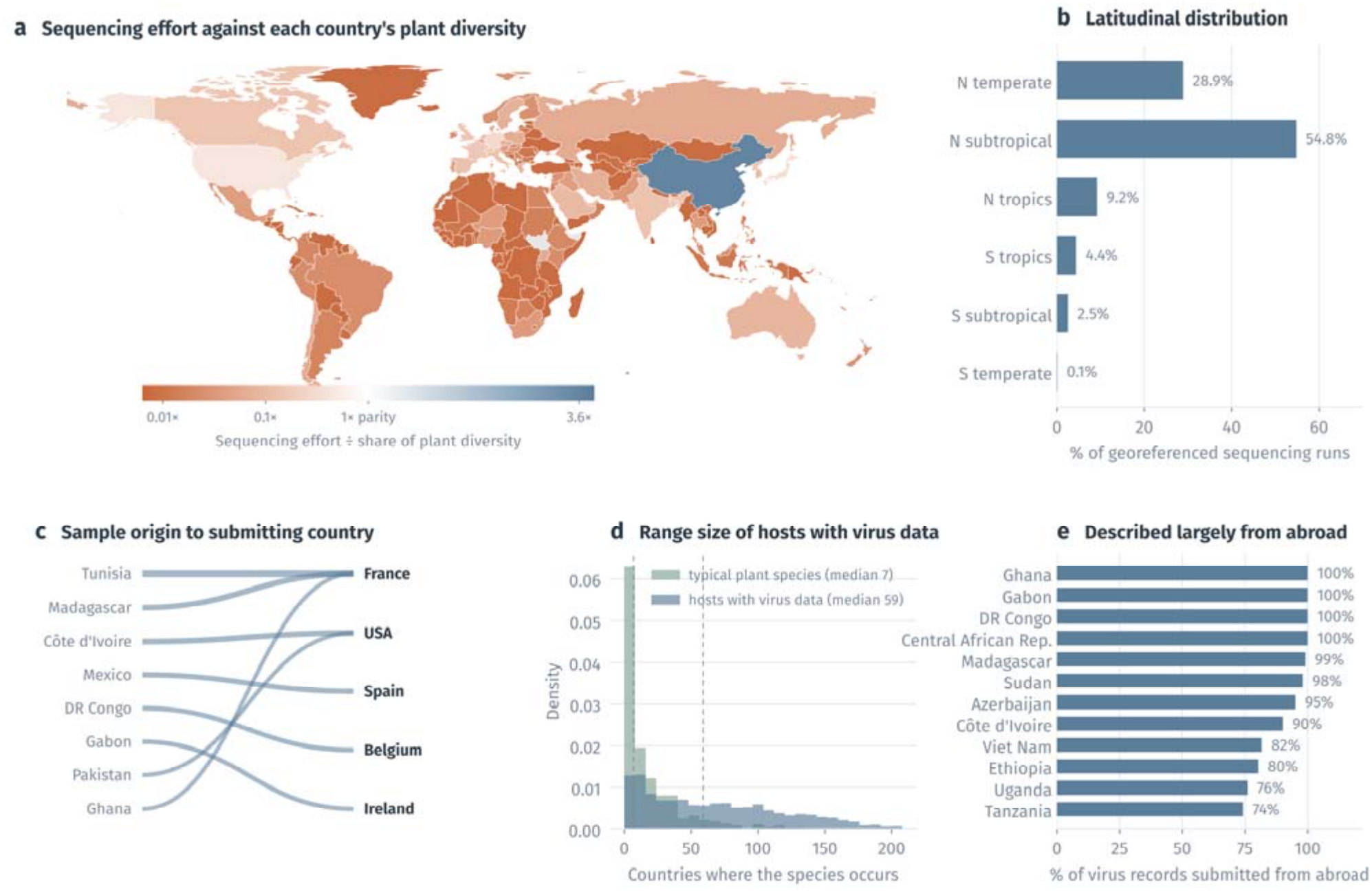
The geography of plant sequencing, virus discovery, and where diversity actually is. **(a)** Choropleth of sequencing effort divided by share of plant diversity, logarithmic colour scale, 167 countries. Effort is each country’s share of geolocated plant sequencing runs. Diversity is estimated from a random sample of 900 vascular plant species, each species’ country list retrieved from GBIF; a country’s share is the proportion of that random sample occurring there, which is an unbiased estimator not dependent on national reporting. Values above 1 indicate sequencing above parity with diversity. *GBIF occurrence data carries its own collection bias favouring Europe and North America, which makes the tropical deficits shown here conservative*. **(b)** Distribution of georeferenced plant sequencing runs by latitude band. Only 3.9% of runs carry coordinates, so this is a subsample and may not represent the archive as a whole. **(c)** Flows from sample origin to submitting country for the eight largest bilateral flows, line width proportional to record count. 22.5% of records with both fields have different values. **(d)** Distribution of range size, comparing a random sample of the flora with the hosts that have virus data. Dashed lines are medians (7 and 91 countries). **(e)** For countries of origin with at least 300 plant virus records, the percentage of those records submitted from a different country, computed across all 140,575 records carrying both fields.

### Expected returns differ by an order of magnitude between sampling strategies

The measured parameters permit competing allocations of sampling effort to be costed against each other rather than argued for. Placing each on a common currency of 10,000 virus-informative sequencing runs spent over a decade, and propagating parameter uncertainty by Monte Carlo, gives the expected yields in Table 2. Continuing the present allocation, deeper sequencing of hosts that are already deep, returns a median of 42 new virus species (90% CI 22–82). This is the derivative of a sublinear accumulation curve evaluated at a host with several hundred existing records, discounted by the fraction of its viruses not already known from relatives. Sequencing harder returns the same, since additional volume leaves the exponent unchanged.

**Table 2.**
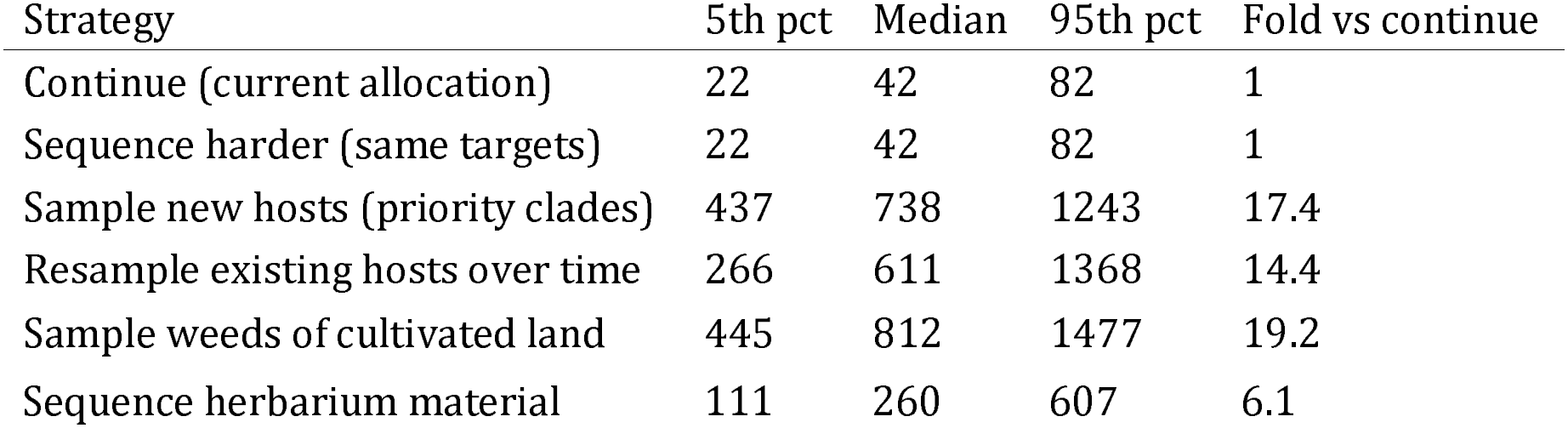
Expected new virus species from 10,000 virus-informative sequencing runs under six strategies, over a decade on a common budget, with 90% Monte Carlo interval.

| Strategy | 5th pct | Median | 95th pct | Fold vs continue |
|---|---|---|---|---|
| Continue (current allocation) | 22 | 42 | 82 | 1 |
| Sequence harder (same targets) | 22 | 42 | 82 | 1 |
| Sample new hosts (priority clades) | 437 | 738 | 1243 | 17.4 |
| Resample existing hosts over time | 266 | 611 | 1368 | 14.4 |
| Sample weeds of cultivated land | 445 | 812 | 1477 | 19.2 |
| Sequence herbarium material | 111 | 260 | 607 | 6.1 |

Redirecting the same effort returns between six and nineteen times more. Sampling weeds of cultivated land yields a median of 812 species (445–1,477), the highest of any strategy, reflecting their measured richness at equal effort and their near-absence from the archive. Sampling new host species in priority clades yields 738 (437–1,243). Resampling existing hosts across seasons and years yields 611 (266–1,368), driven by the temporal exponent of 0.640 and requiring no new host species at all. Sequencing herbarium material in the priority families yields 260 (111–607) after discounting for incomplete recovery from dried tissue, and requires no fieldwork.

The ranking is insensitive to the absolute size of the census, because every strategy scales with the same richness and sharing parameters. It is insensitive to the census being wrong, because every strategy scales with the same underlying richness and sharing parameters: a virosphere three times smaller changes all five totals and leaves their order unchanged. And the strategies differ in what they consume. Weeds and priority clades require field collection; repeat sampling requires only return visits to hosts already being studied; herbarium sequencing requires neither, drawing on material already collected, dated and geolocated.

### Plant virus discovery is slower than in other host groups

Applying the identical pipeline to virus records from four further host groups places the plant figures in context (Figure 1d, e). Archive-based virome reconstruction has been applied in the same way to invertebrate, soil-organism and avian hosts [10,11,12]. Rarefied to a common depth of 50 records, plants carry 9.8 virus species per host, against fungi 21.3, bats 14.8, rodents 11.9 and insects 9.0. Plants are unexceptional in per-host virus richness, and the size of the plant virosphere follows from the number of plant species rather than from any elevated richness per host.

Discovery dynamics differ more sharply. Comparing description rates in 2016–25 with 2006–15, fungal virus discovery grew 7.8-fold, birds 5.7, insects 5.4, rodents 3.3, and plants 1.5-fold, the slowest of any group examined. Bats also stand at 1.5-fold, but for a different reason: bat virology expanded rapidly after 2003 and has since plateaued. The absolute values from this pipeline are calibrated low. Systematic sampling of a single bat species has been extrapolated to approximately 58 virus species per mammal species, against 6.8 per bat host and 4.3 per rodent host in the unrarefied archive means (the rarefied values above, 14.8 and 11.9, are not comparable to a designed survey because rarefaction equalises effort rather than completing it). Opportunistic archive records therefore undercount per-host richness by roughly an order of magnitude relative to designed surveys, which implies the census reported above is conservative. Relative comparisons between host groups, analysed identically, are unaffected.

### The undescribed diversity is concentrated and reachable

The expected yield of additional sampling declines as a clade is more heavily sampled, following the derivative of within-family accumulation. Ranking plant families by expected new virus species per 100 additional plant species sampled, and de-biasing per-family richness for sequencing effort, gives *Cyperaceae* 198, *Verbenaceae* 181, *Melanthiaceae* 152, *Acanthaceae* 148 and *Nyctaginaceae* 143 (Figure 8a; Table S2). De-biasing is essential and changes the ranking entirely. Calibrated on observed viruses alone the model ranks *Solanaceae, Vitaceae* and *Cucurbitaceae* highest, reproducing existing research attention rather than expected yield; corrected for records per host, *Poaceae* falls from 5th to 278th and Fabaceae from 3rd to 254th.

**Figure 8.**
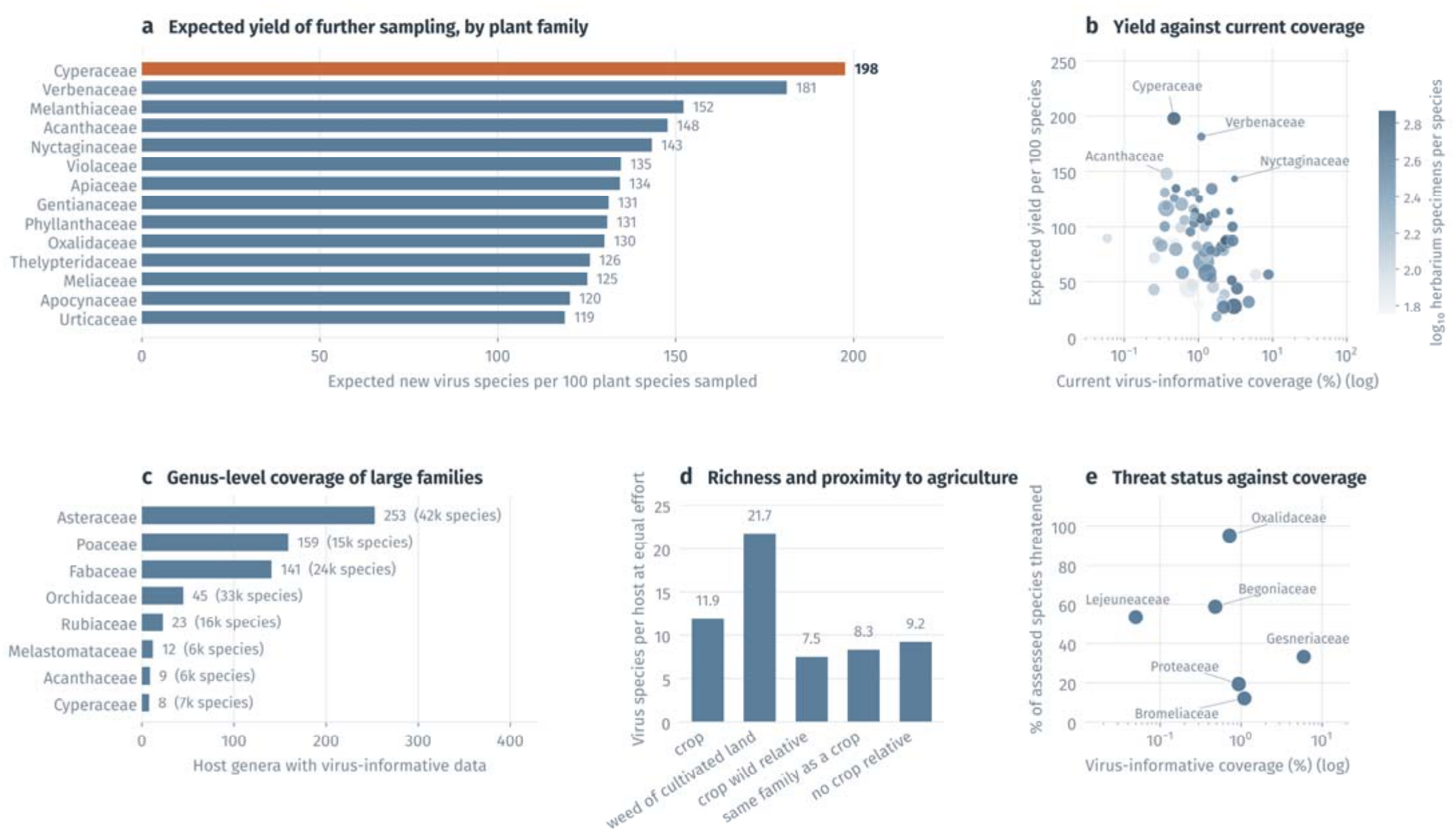
Where the undescribed plant virosphere is concentrated. **(a)** Expected new virus species from sampling 100 additional plant species in each family, from a marginal-yield model: virus accumulation within a family follows V = k·n^0.78, so the yield of additional sampling declines as n rises. k is calibrated per family from observed viruses and de-biased for records per host using the effort exponent (0.506), without which the model simply re-prioritises well-studied crop families. **(b)** Expected yield against current virus-informative coverage; point area proportional to the square root of family size, colour encodes log_10_ herbarium specimens per species from GBIF preserved-specimen counts. **(c)** Number of host genera with virus-informative data in eight large families, with family size annotated. Colour encodes the same count. **(d)** Virus species per host at equal effort along a five-tier gradient of proximity to agriculture. Crop wild relatives are congeners of crops that are not themselves *cultivated. The gradient is not monotonic: ecological proximity, not phylogenetic relatedness, predicts richness*. **(e)** Percentage of assessed species threatened (IUCN categories CR, EN, VU via GBIF occurrence facets) against virus-informative coverage. *Percentages are of assessed occurrences, not of all species, and overstate whole-family threat where assessment is patchy, Oxalidaceae’s 95% especially*.

**Figure 9.**
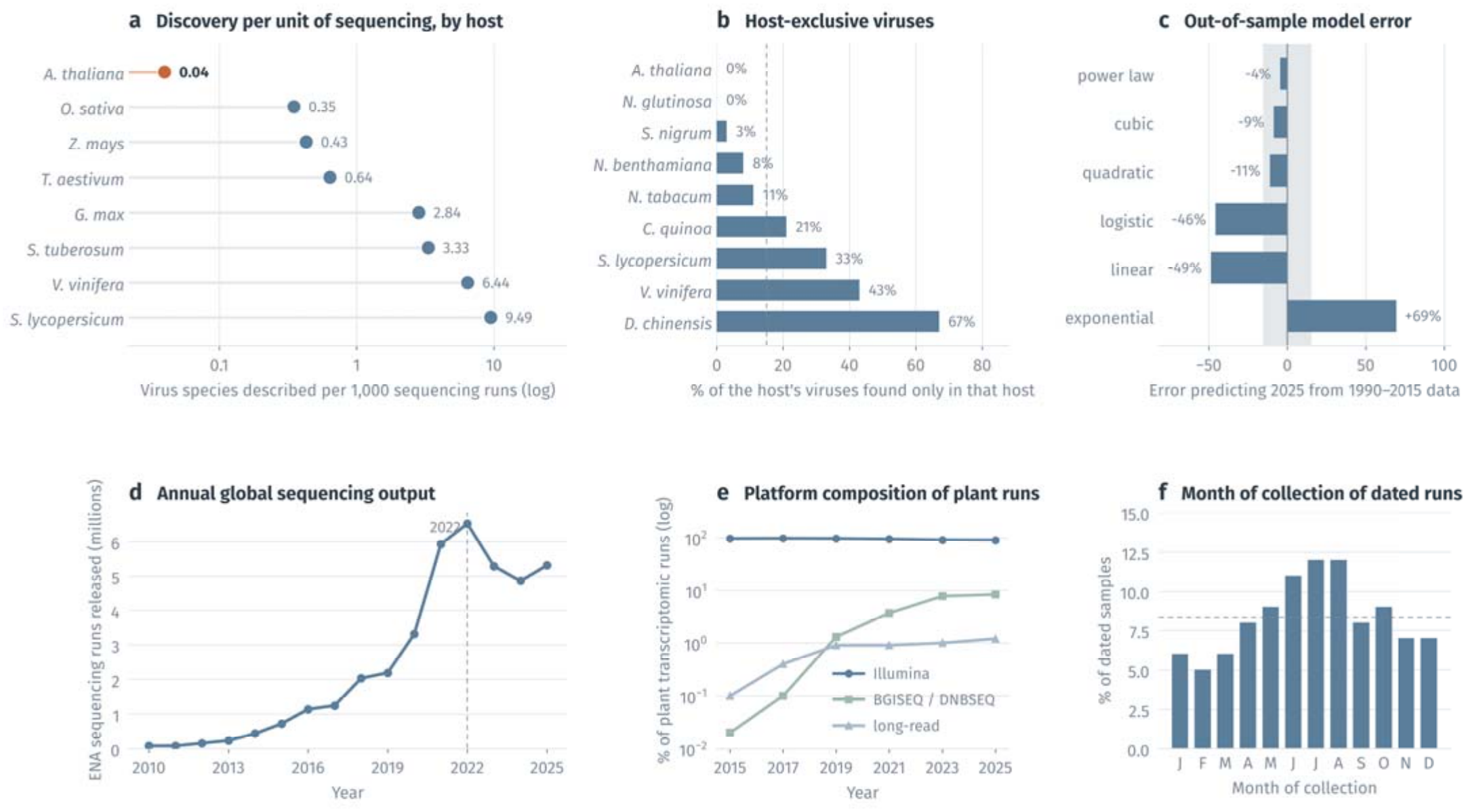
Validation. **(a)** Virus species described per 1,000 sequencing runs of that host species, logarithmic axis. The 240-fold spread between *Arabidopsis* and tomato demonstrates that sequencing volume does not by itself yield virus discovery. **(b)** Percentage of each host’s viruses that are recorded from no other host. Hosts below ∼15% are laboratory indicator species whose virus lists reflect experimental inoculation rather than natural infection; *Dinebra chinensis*, a rice-paddy weed sampled 96 times by unbiased virome sequencing, is the opposite case. **(c)** Out-of-sample validation of the growth models: each was fitted to 1990–2015 data only and used to predict the observed 2025 total. Shaded band is ±15% error. Only the models projecting roughly a doubling by 2036 predict the present correctly; exponential growth overshoots by 69%. **(d)** Annual ENA sequencing runs released, all organisms. The 2022 peak is why projections here are not exponential. **(e)** Platform composition of plant transcriptomic runs on a logarithmic y-axis, so that minority platforms remain legible. Long-read is Oxford Nanopore plus PacBio. **(f)** Month of collection for the 135,301 runs (16.3% of the archive) with a parseable collection date. Dashed line is the uniform expectation. *Collection date is recorded for 42*.*3% of runs but parses for only 16*.*3%, and the sample is northern-hemisphere dominated, so the summer peak partly reflects where sampling happens as well as when*.

The highest-ranked families are also the least covered at genus level, where sharing is lowest and novelty consequently highest. *Cyperaceae* has 8 genera with virus-informative data, *Acanthaceae* 9 and *Melastomataceae* 12, against 253 for *Asteraceae* and 159 for *Poaceae* (Figure 8c). Across the flora, 2,817 plant genera have virus-informative data, or 20.9% of approximately 13,460 accepted vascular genera, substantially better coverage than the 1.69% at species level, indicating that the phylogenetic backbone is better sampled than species counts suggest and that the gaps are concentrated within families rather than between them.

Much of the highest-yield material has already been collected. *Cyperaceae* is represented by 4.85 million herbarium specimens, 676 per species, against virus-informative coverage of 0.46% (Figure 8b; Table S2). Since viral genomes have been recovered from herbarium small RNAs at ages exceeding ninety years [13], with established protocols for archival material [14], existing collections offer dated, geolocated, pre-collected access to the families with the highest expected yield. Some diversity is at risk of being lost before it is sampled. Among families with at least 300 species (Table S2), *Begoniaceae* combines 58.8% of assessed species threatened with 0.48% virus-informative coverage, *Lejeuneaceae* 53.4% with 0.05%, and *Proteaceae* 19.3% with 0.94% (Figure 8e). These percentages are of assessed occurrences rather than of all species and overstate whole-family threat where assessment is patchy.

Finally, herbivore diversity does not predict virus richness. Across 26 families with both virus records and interaction data, the number of insect herbivore taxa recorded on a plant family does not explain virus species per host once hosts sampled and records per host are controlled (coefficient −0.077, SE 0.126). The expectation that virus richness should track vector and herbivore diversity is not supported at family level, although the interaction data carry their own sampling bias and the test is coarse.

## Discussion

### A bounded virosphere

Estimates of global viral diversity span many orders of magnitude. Combining prokaryote species counts with virome size gives totals for the earth virome that are, in the authors’ own description, astronomically large, in the range of 10^8^ to 10^12^ virus species [1]. Virus taxonomy has been reorganised around this expanded diversity into six realms defined by hallmark replication and capsid proteins, with host range as a principal determinant of ecological distribution [15]. Against that backdrop, the plant-infecting virosphere is small and, unlike those estimates, bounded: approximately 5.2 × 10^5^ species over a ten-year window, of which 0.7% is described.

The boundedness follows from a structural property of the plant virosphere rather than from any assumption in the model. Plants carry no more viruses per host than other host kingdoms, 9.8 virus species per host at equal effort, against 21.3 for fungi and 14.8 for bats, so the size of the plant virosphere is set principally by the number of plant species and by how extensively viruses are shared among them. Because the number of vascular plant species is known to within roughly 25%, and because sharing is now measured rather than assumed, the estimate inherits far tighter bounds than estimates for the prokaryotic virosphere, where host counts are themselves uncertain by orders of magnitude.

The estimate is conservative. Applied without modification to bats and rodents, the pipeline returns 6.8 and 4.3 virus species per host, against the estimate of 58 viruses per mammal species obtained by repeated systematic sampling of *Pteropus giganteus* and extrapolated to approximately 320,000 mammalian viruses [16]. Opportunistic archive records therefore undercount per-host richness by roughly an order of magnitude relative to designed surveys. Two further conservatisms operate in the same direction: 16% of described species lack a near-complete genome and 40% rest on a single isolate, so the described baseline is itself soft; and the ten-year window is the most restrictive of the three reported.

The census also excludes agents that fall outside the ICTV plant-infecting assignment used here, among them viroid-like circular RNAs, whose described diversity expanded roughly fivefold through targeted metatranscriptome mining [17] and which continue to yield novel lineages from plant data [18]. Working in the opposite direction, families with no virus data are assumed to behave like sampled families, and are likely to be smaller and narrower-ranged. The plausible range remains wide, and the appropriate reading of the central estimate is order-of-magnitude: the plant-infecting virosphere is a few hundred thousand species, not a few thousand and not tens of millions.

### Effort is not the constraint

The most consequential result for how the field allocates resources is that discovery accumulates against sequencing effort with an exponent of 0.506. Doubling the sequences examined returns approximately 42% more species. Global sequencing output has in any case ceased to grow exponentially, having peaked in 2022, and plant-specific growth has fallen to 8% annually. Under these conditions even a renewed 35% annual expansion of plant sequencing would add only about half again to the described total by 2036.

Two distinct activities are folded into the word “discovery” here, and they are worth separating. New material can be sequenced, or material already in the archive can be re-mined. The two draw on the same public record but have very different costs: re-mining consumes no new sequencing and no new collection, only computation, and it is the mode behind much recent plant virus description. Arabidopsis latent virus 1 was found by re-mining *Arabidopsis* libraries deposited years earlier [19]; the concurrent recovery of over a thousand plant virus genera [20] added no new sequencing at all. Because species are dated here by the deposition of their virus sequence rather than by the sequencing of the host material that contained it, re-mining registers in the discovery series at the moment of analysis, often years after the run was generated; the anomalous peak of 516 species in 2022 is consistent with such re-analysis campaigns rather than with a surge in sequencing. The latency is directly measurable from Third Party Annotation records, and the median plant virus recovered this way was described five years after its source data became public (Figure 10, Table S4). Data mining is therefore drawing on a growing backlog of older archived material, and its yield depends on the accumulated depth of the archive rather than on the current year’s sequencing. Re-mining is bounded by the same accumulation exponent; it operates on the archive as it stands, whose composition is fixed, so it redistributes discovery in time without altering the sublinear return on the archive as a whole. It extracts more of what was incidentally captured, and its ceiling is set by what the archive already contains: the 854 virus-informative runs, the leaf-and-summer bias, the fifty crops. Re-mining is the cheapest discovery available and should be exhausted first, but it cannot reach viruses that were never in a library.

**Figure 10.**
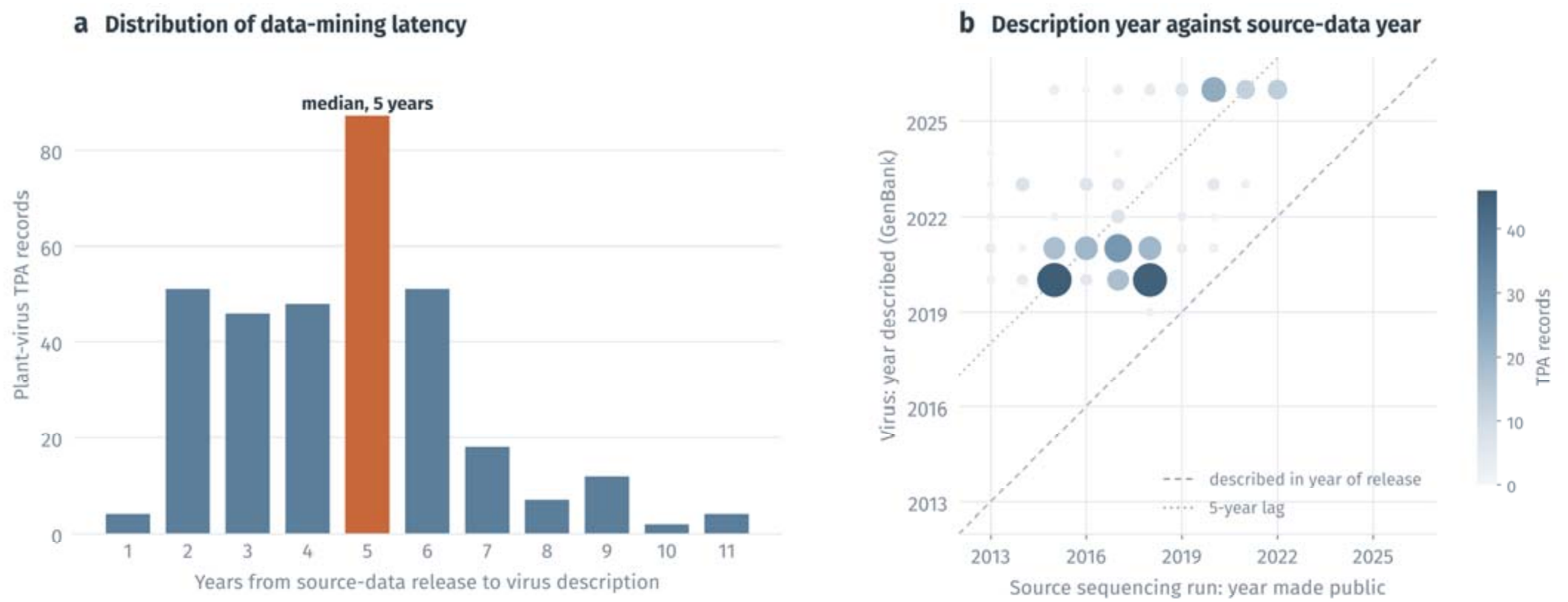
Data-mining latency in plant virus discovery. **(a)** Distribution of the interval between the public release of a source sequencing run and the GenBank release of the virus described from it, for 330 plant-virus Third Party Annotation (TPA:assembly) records carrying both dates. Median five years. TPA records are assembled from existing archived data rather than newly sequenced material, so this interval measures how long a virus sat undescribed in public data. **(b)** Year the source run was made public against year the virus was described, same records. Points below the 1:1 line describe viruses from data released in earlier years; the dotted line marks a five-year lag. *Caveat: TPA records are by construction data-mining products, so this quantifies latency within the mining mode, not the share of all discovery attributable to mining*.

The fall in yield from 410 to 19 species per thousand sequences follows from the sublinear accumulation exponent as effort concentrates on hosts already sampled, and is compounded by the archive’s composition. Of 831,399 plant transcriptomic runs, 854, one in a thousand, used chemistry designed optimally to reveal viruses, covering 28 plant species. Plant virus discovery from public data is overwhelmingly a by-product of experiments designed to measure gene expression. That the field has recovered a good fraction of the 3,704 species this way is a reflection of how much virus signal survives incidental sequencing, not evidence that the archive is a well-designed resource for virology. The archive’s composition was fixed by experimental questions asked in other fields, so better algorithms operate only on what was already sequenced. Improved detection tools operate on what was sequenced, and the sublinear exponent bounds what they can return. The composition of future sequencing, rather than its volume, is what can be changed.

### Time, not geography, is the neglected axis

Among the three scaling axes, the temporal exponent of 0.640 exceeds the geographic exponent of 0.159 by a factor of four. A host sampled in one year yields roughly one seventh of the virus richness it yields across decades. Tomato has 425 virus species recorded over 34 years and a mean of 43 in any single year.

This runs against the intuition that geographic expansion is the principal route to undescribed diversity, and it has a direct practical consequence: for a fixed budget, repeated sampling of a host across seasons and years returns more than single sampling across additional countries. The temporal deficit is compounded by the archive’s seasonality, with 35% of dated collections falling in June through August, and by its tissue bias, with leaves accounting for 30% of recorded tissue and pollen 0.29%. Viruses that are latent, seasonal, dormancy-associated or restricted to reproductive tissue are systematically under-represented, and no repeat-sampling design currently addresses this. The dependence of the census on the temporal window is a property of the system rather than a modelling artefact, and it should be stated whenever a virosphere size is quoted. Under a single-snapshot convention the plant virosphere contains 337,000 species; over thirty years, 1,047,000. Both are plausibly correct.

### Two technological economies, and the geminivirid plateau

Plant virus discovery has proceeded through two routes with different costs and outputs. Rolling-circle amplification with Sanger sequencing yields complete circular DNA genomes without high-throughput infrastructure, and the consequence is visible in the record: 65% of DNA virus records are near-complete genomes against 30% of RNA virus records, and median DNA record length has sat at the geminivirid genome size since 2016 while RNA records have remained sub-genomic for twenty-five years. The same principle is being rediscovered in human virology, where rolling-circle amplification combined with long-read sequencing has been introduced specifically because standard metagenomic protocols are biased against circular genomes [21].

This has shaped the geography of discovery. Countries with limited sequencing capacity describe the part of the virosphere their available methods reach, and do so productively: the DNA share of records reaches 87% in Pakistan and 56% in India, against 6% in Canada. The decline in DNA virus description after 2018 is therefore not saturation. It is confined to Geminiviridae and their satellites, whose descriptions halved, while *Genomoviridae* grew 7.5-fold over the same period. Only 0.58% of the estimated geminivirid virosphere is described. The plateau reflects a migration of effort toward high-throughput pipelines that are poorly suited to circular single-stranded DNA, and it is reversible by method rather than by scale. Meanwhile the fastest-growing families, *Amalgaviridae* at 23-fold and *Rhabdoviridae* at 8.7-fold, together with *Phenuiviridae* (1 to 20 species), are those that classical, symptom-driven approaches could not detect. Amalgavirids in particular are persistent, vertically transmitted and asymptomatic, consistent with long-standing observations that viruses in wild plants are common but rarely symptomatic and are frequently neutral or even beneficial to their hosts [22], with pathogenicity itself modulated by environment and by the transmission regime of managed versus wild ecosystems. Their rise is consistent with unbiased sequencing recovering viruses that symptom-led survey could not.

### Reconciliation with a recent archive-wide count

A concurrent study mined the transcriptomes and genomes of 2,402 land-plant species and reported approximately 35,000 plant-associated RNA viruses, a 2.2-fold increase in known diversity [20]. The two studies measure different quantities and are complementary rather than in tension. That work counts observed sequence clusters in a fixed set of sampled hosts; the estimate here projects total diversity from an effort-corrected model. Its stated 2.2-fold increase is defined at the genus level, where it reports 1,135 clusters against 620 previously known; its rarefaction curves at finer thresholds do not saturate, which is independent confirmation that observed diversity in even a large sample remains far from complete, the central premise of the present analysis. The larger figure of 35,000 is a count of finer clusters and variants rather than of species, and includes endogenous viral elements (32% of assembled contigs in that study) and agents of the plant holobiont; it is not directly comparable to a species census. Read in genus units, 1,135 observed genera from roughly two thousand sampled hosts sits comfortably within a projected plant-infecting virosphere of the order of 10^5^–10^6^ species, and the divergence between a plant-associated count and the plant-infecting census reported here is, by construction, the holobiont contribution that the ICTV host filter removes.

### The catalogue is thinner than it counts

That 16% of described plant virus species have no near-complete genome and 40% rest on a single isolate bears on what a species name in this field currently guarantees. Both figures bear on what a species name in this field currently guarantees.

Concerns about inflation of apparent viral diversity are established. Bioinformatic pipelines for virus discovery from metagenomic data frequently generate false positives, overestimate viral diversity and misclassify sequences, motivating tools designed explicitly to control these errors [2]. Even accredited plant diagnostic pipelines report substantial false discovery: a validated grapevine HTS assay achieved 98% sensitivity across 264 virus and viroid infections with a false discovery rate of approximately one in five [23], and detection outcomes vary with extraction method, platform and analysis pipeline [24,25]. Coverage-based criteria that require identification of viral replicase functions have been proposed to make detection thresholds explicit [26]. Technical artefacts compound this: index swapping on patterned flow cells occurs at 0.2–6% and produces cross-sample contamination unless non-redundant dual indexing is used [27], and archival material is particularly susceptible [28]. The results here identify a distinct and complementary problem: not that described species are spurious, but that a large fraction are supported by fragments, and that fragment-based RNA records disproportionately represent viruses already known from other hosts, since restricting analysis to near-complete genome records raises the host-accumulation exponent for RNA viruses.

Apparent host specificity is affected in the same direction. Raw host breadth of 3.28, with 63% of species recorded from a single host, is a sampling floor: breadth rises to 53 hosts among viruses with at least a thousand records, and the effort-corrected value is 12–23. Statements about plant virus host range drawn from record counts are therefore describing sequencing depth. This matters for risk assessment, where host range is a principal criterion.

### Wild hosts are not redundant, and weeds may be exceptional

Whether the undescribed virosphere is reachable depends on whether unsampled hosts carry different viruses or the same ones. The host–virus incidence structure answers this directly: mean virome overlap between host pairs is 0.053, strict nesting occurs in 0.1% of pairs, and 64% of viruses recorded from wild hosts occur in no crop. Wild plant viromes are not a redundant sample of crop viromes, and the census does not collapse under the alternative hypothesis.

The finding that weeds of cultivated land carry more viruses per unit sampling than crops rests here on five hosts and is best regarded as a hypothesis. It is, however, independently supported. A nationwide viromic survey of tomatoes and weeds detected 125 viruses including 79 novel species, of which 65 were found exclusively in weeds, and concluded that a large part of the plant virome in even well-studied agroecosystems remains unknown and resides mainly in understudied non-crop plants [3]. That study also reported ten classified viruses shared between tomatoes and weeds, consistent with the reservoir role the incidence structure implies.

The gradient result sharpens the target. Crop wild relatives, the plants taxonomically closest to crops, carry the fewest viruses per unit effort of any class examined, while weeds of cultivated land carry the most. Ecological proximity to agriculture, not phylogenetic relatedness to crops, predicts richness. Sampling programmes organised around crop wild relatives are therefore poorly aimed for virus discovery, whatever their merits for breeding.

### Provenance is a measurement problem

Country of origin and submitter country agree for 77.5% of plant virus records and correlate at r = 0.74. The consequences of conflating them are not subtle: computed on submitter country, Ireland’s plant virome appears 84.3% DNA viruses; computed on sample origin, 1.5%. Any country-level statement about virus distribution built on submitter country attributes biodiversity to the institutions that sequence it. The underlying displacement is substantial. Ghana, Gabon, the Democratic Republic of the Congo and the Central African Republic each have 100% of their plant virus records submitted from abroad, and the United States and France submit considerably more than they supply. This is usually discussed as a question of equity and of digital sequence information governance, where whether and how sequence data fall under access and benefit-sharing obligations remains unsettled and sits in tension with open-data principles [29,30,31]. It is also, and more immediately for this field, a source of systematic error in any analysis that uses record provenance as a proxy for viral biogeography (Table S3).

### What would change these numbers

Four measurements would alter the estimates more than any further modelling. Deep, repeated sampling of a small number of hosts. The temporal exponent rests on 95 hosts and is the largest single term in the census. Sampling ten hosts intensively across five years, in multiple tissues, would constrain it directly and would test whether accumulation eventually saturates.

A weed virome programme. Fifty weed species sampled with virus-informative chemistry would convert the strongest sampling recommendation here from a five-host inference into a measured parameter, and would test the prediction that yield per sample exceeds that from crops.

Herbarium sequencing in the priority families. Cyperaceae carries 4.85 million herbarium specimens, 676 per species, against 0.46% virus-informative coverage (Table S2). A 90-year-old cassava mosaic geminivirus genome has been reconstructed from herbarium small RNAs, and its inclusion materially altered molecular clock estimates and lineage divergence times [13]; protocols for recovering viral sequences from ancient herbarium DNA are established [14]. Existing collections therefore offer dated, geolocated access to precisely the families with the highest expected yield, at a fraction of the cost of new collection.

Systematic sampling of one plant species, by analogy with the bat study. The single largest uncertainty is the calibration between opportunistic and designed sampling, currently estimated at roughly tenfold from mammalian data. One plant species sampled to saturation would fix it.

### Limitations

Every result derives from public archives, and no sequence data were generated here. The described baseline of 3,704 species depends on the ICTV assignment used to exclude mycoviruses, bacteriophages and insect viruses from plant host annotations. The census assumes that unsampled plant families behave like sampled ones. The temporal window is a definitional choice. Coordinates exist for 3.9% of runs and parseable collection dates for 16.3%, so the geographic and seasonal analyses rest on subsamples that may not represent the archive. The credible intervals propagate parameter uncertainty but not structural uncertainty in the model, and are therefore optimistic. Finally, the analysis is a snapshot of August 2026, and the archives it describes grow continuously.

### Consequences for sequence-directed control and surveillance

Plant viruses account for a substantial share of emerging plant disease and of global yield loss [32,33], and the control strategies now being developed, RNA-based protection and CRISPR/Cas-mediated resistance, are sequence-directed and therefore depend on the catalogue this paper describes [32,34]. A catalogue in which one in six species lack a near-complete genome and 40% rest on a single isolate constrains what those approaches can target. The same limitation applies to surveillance: small RNA sequencing can reconstruct whole viromes of perennial crops from certified propagation material [35], but only against reference sequences that exist.

### Conclusion

The plant-infecting virosphere is of the order of a few hundred thousand virus species over a decadal window, with a central estimate near 520,000, of which 0.7% is described and, on current trajectories and the assumptions set out above, approximately 1.4% would be described by 2036. Neither sequencing capacity nor taxonomic throughput is the binding constraint: discovery scales as the square root of effort, sequencing output has stopped growing, and formal taxonomy is keeping pace. What limits discovery is which plants are sequenced, with what chemistry, and how often. One in a thousand plant sequencing runs was designed to find viruses; one plant species in seven hundred and seventy has small-RNA data; a crop species receives nearly seven hundred times the sequencing of a wild one, and a laboratory model species over two thousand times; and time, the strongest of the three scaling axes, is the one no sampling programme currently exploits.

## Methods

### Sequence data

All analyses derive from public sequence archives retrieved in August 2026. Both are members of the International Nucleotide Sequence Database Collaboration [36]. Two archives were used and are kept distinct throughout: GenBank, accessed through the NCBI Virus interface, for assembled virus sequences and their annotation; and ENA/SRA, accessed through the ENA Portal API, for raw sequencing runs and their sample metadata. No sequence data were generated for this work, and no result depends on unpublished material.

Virus records were retrieved for every nucleotide sequence whose annotated host lies within Viridiplantae (`VirusLineageId 10239`, `HostLineageId 33090`), returning 177,987 records. The NCBI Virus download interface truncates at approximately 122,000 records, so each query was issued twice, sorted ascending and descending by accession, and the results merged; this recovers the complete set and was verified by record count. Fields retrieved were accession, virus species, genus and family, host, submitter country, sample country of origin, creation date, sequence length, segment and isolate.

Plant sequencing runs were retrieved for `tax_tree(33090)`, returning 2,870,002 runs, of which 831,399 are transcriptomic. Metadata comprised taxon, instrument platform and model, sequencing centre, country, collection date, tissue type, isolation source, base count, release date, library source, strategy and selection, study and sample accession, coordinates, cultivar, specimen voucher, environmental biome, collector and library construction protocol.

### Definition of a plant-infecting virus

Host annotation in GenBank records the organism a sequence was obtained from, not the organism a virus infects. Applied without correction it admits mycoviruses of plant-associated fungi, bacteriophages of the phyllosphere, and insect viruses, and does so most strongly for hosts studied by metagenomics.

Virus records were therefore filtered against the ICTV Virus Metadata Resource, MSL41 [37]. A record was retained as plant-infecting if its virus species carries a plant host designation in the VMR, or, where the species is unlisted, if its genus does. Families that contain both plant-infecting and other viruses, among them *Rhabdoviridae* (42% plant), *Phenuiviridae* (12%), *Genomoviridae* (15%), *Mitoviridae* (9%) and *Botourmiaviridae* (1%), were resolved at genus rather than family level. Hosts outside the land plants, principally green algae carrying chloroviruses and prasinoviruses, were excluded. Host annotation alone spans multiple viral realms in plant-associated material, including mycoviruses of plant-associated fungi [38] and viruses of plant-feeding insects [39].

Filtering retains 163,326 records comprising 3,704 virus species across 2,800 plant host species. The ICTV host-source field distinguishes experimentally attributed hosts from hosts inferred from the sample a sequence was recovered from, the latter marked “(s)”. Treating both as evidence of a plant host reimports, at the level of ICTV annotation, the same error the filter corrects at the level of GenBank annotation: 58 species, predominantly bacteriophage families such as *Fiersviridae* recovered from plant-associated metagenomes, qualify as plant-infecting only through a sample-inferred annotation. Reproducing the filter and applying this restriction removes 58 species and 92 records, leaving approximately 3,650 species and moving the described fraction from 0.71% to 0.70%. We retain the larger set for comparability with the figures and tables reported here, and note that the difference is immaterial at the order-of-magnitude precision of the census, but species counts drawn from this catalogue should use the restricted definition, and the family growth rates reported above do. As an external check, the filter returns 106 virus species for *Vitis vinifera*, against approximately 90–100 reported in the grapevine literature; the unfiltered host annotation returns 300, of which 70 are fungal and 15 phage or insect viruses.

Two species counts are used in this paper and are never interchanged. ICTV-assigned plant-infecting species (n = 3,704) is used wherever a defensible species identity is required: the census, all per-clade estimates, and every percentage described. Plant virus species including unclassified and family-ambiguous entries (n = 4,564) is used only for the discovery time series, because restricting that series to ICTV-assigned taxa introduces a ratification lag that depresses recent years: only 57–68% of species first deposited in 2020–2025 are ICTV-classified, against 82–88% for 2016–2019.

### Genome type

Genome composition was taken from the VMR, whose annual updates are published as taxonomy proposal summaries [40], and collapsed to DNA, RNA and reverse-transcribing, assigned by species, then genus, then family. Because *Geminiviridae* and their *Tolecusatellitidae* satellites follow a discovery trajectory unlike other DNA viruses, they are treated as a separate clade in all clade-stratified analyses, giving three groups: RNA viruses, *Geminiviridae* with satellites, and other DNA viruses.

Genome completeness was taken from the GenBank record rather than from a fixed length threshold, because a single threshold misclassifies families whose complete genomes are unusually small (for example Mitoviridae and Partitiviridae, ∼2–3 kb) or large. Each record’s DEFINITION line was retrieved from NCBI and classed as complete (“complete genome” or “complete sequence”), coding-complete (“complete cds”), partial, or unstated. A record was counted as a near-complete genome if it was annotated complete, or if it was coding-complete or unstated and its length reached at least 80% of the median complete-genome length of its family, so that a full polyprotein submitted as “complete cds” counts whereas a single-gene “complete cds” fragment does not. A species was counted as having a near-complete genome if at least one of its records qualified.

### Sequence clustering

Discrete viral entities at 90% nucleotide identity were defined with `cd-hit-est` (`-c 0.90 -G 0 -aS 0.8`), following standard practice for clustering viral genome sequences [41], using local coverage so that partial sequences are not spuriously separated from complete genomes, and restricted to sequences of at least 1 kb.

All-against-all clustering of the full record set exceeded available resources, so inflation was decomposed. Splitting was measured by clustering each species separately across a stratified sample of 109 species spanning 2 to approximately 950 sequences; clusters scale as sequences^0.488, predicting 7,300 clusters across the 3,355 species with sequences of at least 1 kb, an inflation of 2.18. Merging was measured by clustering 900 species representatives, which collapsed to 881 clusters, a merge rate of 2.11%. Inspection of merged pairs shows most to be the same virus under pre- and post-binomial names, following the ICTV mandate for binomial species nomenclature [4] and its completion in 2024 [6].

Multipartite viruses are over-split by this procedure, since segments are separate records: 21.8% of records carry a segment label and 831 species are multipartite, averaging 4.5 segments. The resulting over-split factor of 1.17 gives a corrected OTU inflation of 1.82, which is applied wherever counts are expressed in 90% identity units. This distinction matters when comparing diversity counts across studies: clustering at 99% nucleotide identity or at fixed amino-acid-identity thresholds coarser or finer than the species rank yields unit counts that differ from species counts by factors of this order (cf. [20], whose 0.5 amino-acid-identity clusters correspond approximately to genera and whose 99% nucleotide clusters count variants). Segments do not inflate species counts, since all components of a multipartite virus share a species name.

### Plant taxonomic and distributional reference

Host names were mapped to genus, family and order through the NCBI taxonomy ranked lineage. Family species counts were taken from the GBIF backbone (accepted species, 809 plant families). The GBIF backbone summed across families gives 426,951 accepted vascular plant species [42], and this is the flora denominator used for every coverage percentage in this paper. The more conservative curated figure from the World Checklist of Vascular Plants (342,953 accepted species; [43]) is reported where the size of the flora is itself at issue, and the difference between the two propagates to roughly a 29% change in the census, since richness accumulates sublinearly.

Species range was measured as the number of countries with GBIF occurrence records, retrieved for 1,236 virus-sampled hosts and for a random sample of 900 accepted vascular species drawn from the GBIF backbone. The random sample serves two purposes: it estimates the range distribution of a typical plant, and, because the proportion of that sample occurring in a given country is an unbiased estimator of that country’s share of plant diversity, it provides a diversity reference that does not depend on national reporting effort. Herbarium availability was taken as GBIF preserved-specimen counts per family; threat status from IUCN Red List categories exposed through GBIF occurrence facets, expressed as a percentage of assessed occurrences; and insect herbivore diversity from the Global Biotic Interactions database.

### Sequencing effort and library classification

Sequencing effort is measured in ENA runs. Runs are not fully independent, 831,399 runs correspond to 676,443 samples, a mean of 1.23 runs per sample, and this is noted where effort exponents are reported.

Small RNA sequencing recovers viral sequences from all genome types through the host RNA silencing response and permits virome reconstruction independent of virus taxonomy [44,45]. Host species were classed as crops (163 cultivated species), laboratory models (9 species, including *Arabidopsis thaliana, Nicotiana benthamiana* and *Medicago truncatula*), weeds of cultivated land (29 species), or wild. Laboratory models are kept separate from crops throughout: they are grown under controlled conditions and their virus records reflect experimental inoculation rather than natural infection, as the host-specificity analysis confirms.

Libraries were classed as virus-informative where selection indicates rRNA depletion, strategy indicates small RNA or non-coding RNA, or selection is random or cDNA without poly-A enrichment. Poly-A selected libraries were classed separately, since they deplete the many plant viruses that are not polyadenylated. Free-text `library_construction_protocol` was also searched for enrichment chemistries: double-stranded RNA extraction, virion-associated nucleic acid, rolling-circle amplification, and explicit virus enrichment. This field is populated for 29.7% of runs, so counts derived from it are lower bounds.

### Provenance

GenBank carries two country fields with different meanings, and they are not interchangeable: submitter country, the country of the depositing institution, and country of origin, the geographic source of the sample. Both are present for 140,575 records and agree in 77.5%; across countries the two correlate at r = 0.74. Statements about *who performs the work* use submitter country; statements about *where viruses occur* use country of origin. Country names from both archives were harmonised to ISO 3166-1 alpha-3 through `pycountry` with a supplementary lookup for historical and non-standard forms.

### Richness estimation

Observed richness is confounded with sampling effort, so three estimators are used. Rarefaction. Expected richness at a common sample size was computed analytically [46]. A depth of 50 records is used throughout for comparisons between hosts or host classes, which retains 246 hosts. Coverage-based richness. Asymptotic richness per host was estimated with bias-corrected Chao1 [47,48], with Good–Turing sample coverage. Records are not independent sampling units, several may derive from one isolate or one study, so completeness from this estimator is optimistic and is reported as such.

Accumulation exponents. Richness was regressed on log effort, log range, log years sampled, or number of host taxa, as appropriate. Accumulation across host taxa was computed by repeated random subsampling of units (40 draws per point) and fitting a power law to the resulting curve. Host breadth is reported in two forms and always named. Raw host breadth is the mean number of plant hosts per virus species in the records (3.28). Effort-corrected host breadth accounts for the observation that breadth scales as records^0.41 (r = 0.79), rising from 8.1 for viruses with at least 10 records to 53.1 for those with at least 1,000; extrapolated to full sampling it is 12–23. The raw value is a sampling floor and is not used in any estimate.

### Census model

The census is built hierarchically and separately for each of the three clades. Within a plant family, virus richness accumulates across host species as V = k·n^z_w, with z_w = 0.78 measured per genome type. Each family with at least two sampled hosts was projected from its sampled hosts to its full GBIF species count, and the sum scaled to the flora by the fraction of plant species held in projectable families. Four corrections are applied. Range: richness scales as range^0.159, and virus-sampled hosts occupy a median of 91 countries against 7 for a typical plant, giving a downward correction of 0.665. Overlap: measured virome overlap between host pairs is 0.053, replacing an assumed value. Unclassified: the proportion of ambiguous virus species expected to be plant-infecting was estimated from the plant purity of the viral families they belong to, giving 1.13. Uncertainty was propagated by Monte Carlo (4 × 10^5^ draws) over all fitted parameters and their standard errors, with the flora size drawn uniformly across its plausible range. Intervals are 5th–95th percentiles and reflect parameter uncertainty only, not structural uncertainty in the model.

### The temporal window

Virus richness per host continues to accumulate with years of sampling, with an exponent of 0.640 measured across 95 hosts sampled in at least 8 distinct years, and shows no sign of saturation. The number of virus species that “exist” therefore depends on the period over which existence is assessed, and this is a definitional choice rather than an empirical result.

A naive correction using the observed 7.1-fold ratio between multi-year and single-year richness is inappropriate, because it assumes every host is sampled in one year. Weighting by the years each host is actually sampled across, and by the virus species each contributes, gives a multiplier of 1.54 to a ten-year window and 3.11 to a thirty-year window. The ten-year window is adopted throughout as the conservative default; census values for a single snapshot (336,664) and a thirty-year window (1,047,111) are reported alongside.

### Discovery time series and projection

Species were dated by the first deposition of any sequence assigned to them. This dates a species to the moment its virus sequence enters the archive, which for viruses recovered by re-mining is the moment of analysis rather than of host sequencing, and can post-date the underlying run by years; the series therefore registers re-analysis of existing data as contemporaneous discovery. Deposition also lags collection by a median of 2.76 years, with 44% of runs released more than three years after collection, so the most recent two to three years of any series are provisional.

Six growth models, linear, quadratic, cubic, power law, exponential and logistic, were fitted to cumulative described species and compared by AICc. Extrapolations that are non-monotone or fall below the observed endpoint were rejected, since cumulative counts cannot decrease. Models were validated out of sample by refitting to 1990– 2015 and predicting the observed 2025 total. Projections are Akaike-weighted model averages with parameter uncertainty propagated, and are stated on a release-date basis.

### Strategy costing

Competing allocations of sampling effort were placed on a common currency of 10,000 virus-informative sequencing runs spent over a decade, with a benchmark depth of 50 records per host. Expected yield for each strategy was computed from the measured parameters: marginal yield on an already-deep host as the derivative of the within-host accumulation curve; yield from newly sampled hosts as their rarefied richness discounted by within-family accumulation and by measured virome overlap; yield from repeat sampling as the temporal accumulation multiplier applied to hosts already in the archive; and yield from herbarium material as the priority-clade richness discounted by an assumed recovery fraction from dried tissue, the one parameter in this model that is assumed rather than measured. Uncertainty was propagated by Monte Carlo (2 × 10^5^ draws) over richness, sharing and recovery terms, and intervals are 5th–95th percentiles. Because all strategies scale with the same richness parameters, the ranking is invariant to the absolute size of the census.

### Data-mining latency

The interval between data generation and virus description was measured from Third Party Annotation records (GenBank keyword TPA:assembly), which are viral sequences assembled from existing public data rather than from newly generated reads. All such records within plant-infecting virus families were retrieved, and each record’s GenBank release date was paired with the public-release date of its linked source run (recovered from the DBLINK Sequence Read Archive field and the NCBI SRA run-info service). The difference is the data-mining latency. 330 records carried both dates. Because TPA records are by definition data-mining products, this measures latency within the mining mode and not the fraction of all discovery attributable to it.

### Controls

The complete pipeline was applied without modification to virus records from four further host groups, fungi, insects, bats and rodents, to establish whether plant parameters are unusual and whether the estimator reproduces independent published values. Birds were examined and excluded: their records are dominated by influenza surveillance, giving 0.2 virus species per host and no interpretable diversity signal. Cross-kingdom reference sharing is asymmetric in practice: clinical metagenomic assays retain plant and animal virus references specifically to detect divergent human pathogens by homology [49].

Calibration against systematic sampling used the estimate of approximately 58 viruses per mammal species derived from intensive sampling of a single bat species. The pipeline returns 6.8 viruses per bat host and 4.3 per rodent host, indicating that opportunistic archive records undercount per-host richness by roughly an order of magnitude relative to designed surveys.

### Sampling priority model

Expected yield from additional sampling is the marginal derivative of within-family accumulation, dV/dn = z_w·k·n^(z_w−1), which declines as a family is more heavily sampled. Per-family k is calibrated from observed viruses and de-biased for records per host using the effort exponent; without this de-biasing the model reproduces existing research attention and ranks well-studied crop families highest. Yield is reported as expected new species per 100 additional plant species sampled, and is weighted by range, herbarium availability and threat status where stated.

### Endogenous viral elements

Endogenous viral elements derived from Caulimoviridae are widespread in vascular plant genomes [50] and can be mistaken for episomal sequences; they were excluded by the requirement that records carry a plant-infecting virus assignment, and dedicated tools exist for their identification [51].

### Software and reproducibility

Analyses used Python 3.12 with NumPy, pandas, SciPy, scikit-learn, GeoPandas and Matplotlib; clustering used cd-hit-est. All retrieval, analysis and figure scripts, the derived data tables, and a build script reproducing the figures in dependency order are provided in the reproducibility package, provided as Supplementary Material 1.

## Supplementary Tables

The following tables are large and are provided as machine-readable data files in the reproducibility package, Supplementary Material 1.

**Table S1.** Measured parameters (98 quantities), with values, uncertainties, sample sizes and source scripts (`TableS1_parameters.csv`). **Table S2**. Sampling coverage and expected yield for 132 plant families with at least 500 species (`TableS2_family_coverage.csv`). **Table S3**. Country-level sampling, discovery and provenance for 185 countries (`TableS3_country_summary.csv`). **Table S4**. Data-mining latency: source-run and description dates for 330 plant-virus TPA records (`TableS4_mining_latency.csv`). **Table S5**. Sequencing coverage for all 778 plant families (`TableS5_all_families.csv`). **Table S6**. Observed, Chao1 and rarefied virus richness for 759 host species (`TableS6_host_richness.csv`).

## Author contributions

H.D. conceived the study, performed the analyses and wrote the manuscript. N.B. contributed to interpretation and revised the manuscript. Both authors approved the final version.

## Acknowledgements

The authors thank the colleagues worldwide who generated and openly and transparently shared the raw plant sequencing data on which this study depends. This work rests entirely on their willingness to deposit data and virus sequences in public archives.

## Data and code availability

All analyses derive from public archives retrieved in August 2026: GenBank via the NCBI Virus interface, the European Nucleotide Archive, the ICTV Virus Metadata Resource MSL41, archived ICTV Master Species Lists MSL30-MSL41, the GBIF backbone and occurrence store, the International Plant Names Index, and the Global Biotic Interactions database. Retrieval, analysis and figure scripts, derived data tables, and a build script reproducing all figures in dependency order are provided as a reproducibility package.

## Declaration of generative AI and AI-assisted technologies in the manuscript preparation process

During the preparation of this work, the authors used Claude Opus 5.5 (Anthropic) to assist with analysis of public sequence data, figure preparation, and drafting and editing of the text. The authors reviewed and edited the output as needed and take full responsibility for the content of the published article.

