## Supplementary Material 1 for "The plant virosphere: catalogue, determinants of discovery, and the scale of what remains": 01_gbif_ranges.py

```
import pandas as pd, numpy as np, urllib.request, json, time, sys
from concurrent.futures import ThreadPoolExecutor

def get(url, tries=3):
    for i in range(tries):
        try:
            req = urllib.request.Request(url, headers={"User-Agent": "range-analysis/1.0"})
            return json.load(urllib.request.urlopen(req, timeout=30))
        except Exception:
            time.sleep(1 + i)
    return None

def range_of(name):
    m = get(f"https://api.gbif.org/v1/species/match?name={urllib.parse.quote(name)}")
    if not m or m.get("rank") != "SPECIES" or "usageKey" not in m:
        return None
    k = m["usageKey"]
    o = get(f"https://api.gbif.org/v1/occurrence/search?taxonKey={k}&limit=0"
            f"&facet=country&facetLimit=300")
    if not o:
        return None
    fac = o.get("facets", [])
    ncty = len(fac[0]["counts"]) if fac else 0
    return {"name": name, "gbif_key": k, "occurrences": o.get("count", 0),
            "countries": ncty, "family": m.get("family", "")}

import urllib.parse

# ---- hosts that appear in the virus dataset ----
df = pd.read_csv("virus_host_strict.csv", low_memory=False)
rec = df.host_sp.value_counts()
hosts = list(rec[rec >= 20].index)
hosts = [h for h in hosts if len(h.split()) == 2]
print(f"querying GBIF for {len(hosts)} virus-sampled hosts", file=sys.stderr)

with ThreadPoolExecutor(max_workers=8) as ex:
    res = list(ex.map(range_of, hosts))
H = pd.DataFrame([r for r in res if r])
H.to_csv("gbif_hosts.csv", index=False)
print(f"got {len(H)} hosts", file=sys.stderr)

# ---- random sample of the flora, for the background distribution ----
print("sampling the flora from GBIF backbone", file=sys.stderr)
flora = []
offset = 0
while len(flora) < 1200 and offset < 40000:
    d = get(f"https://api.gbif.org/v1/species/search?rank=SPECIES&status=ACCEPTED"
            f"&highertaxonKey=7707728&limit=100&offset={offset}")   # Tracheophyta
    if not d or not d.get("results"):
        break
    for r in d["results"]:
        if r.get("kingdom") == "Plantae" and r.get("rank") == "SPECIES":
            flora.append(r.get("canonicalName") or r.get("scientificName"))
    offset += 100
flora = [f for f in dict.fromkeys(flora) if f and len(f.split()) == 2]
rng = np.random.default_rng(1)
flora = list(rng.choice(flora, size=min(600, len(flora)), replace=False))
print(f"sampling ranges for {len(flora)} random flora species", file=sys.stderr)

with ThreadPoolExecutor(max_workers=8) as ex:
    res2 = list(ex.map(range_of, flora))
Fl = pd.DataFrame([r for r in res2 if r])
Fl.to_csv("gbif_flora.csv", index=False)
print(f"got {len(Fl)} flora species", file=sys.stderr)
print("done")
```
