## Supplementary Material 1 for "The plant virosphere: catalogue, determinants of discovery, and the scale of what remains": 02_gbif_families.py

```
import pandas as pd, numpy as np, urllib.request, urllib.parse, json, time, sys
from concurrent.futures import ThreadPoolExecutor

def get(url, tries=3):
    for i in range(tries):
        try:
            req = urllib.request.Request(url, headers={"User-Agent": "range/1.0"})
            return json.load(urllib.request.urlopen(req, timeout=30))
        except Exception:
            time.sleep(0.7 + i)
    return None

def range_of(name):
    m = get(f"https://api.gbif.org/v1/species/match?name={urllib.parse.quote(name)}")
    if not m or m.get("rank") != "SPECIES" or "usageKey" not in m:
        return None
    k = m["usageKey"]
    o = get(f"https://api.gbif.org/v1/occurrence/search?taxonKey={k}&limit=0"
            f"&facet=country&facetLimit=300")
    if not o: return None
    fac = o.get("facets", [])
    return {"name": name, "occurrences": o.get("count", 0),
            "countries": len(fac[0]["counts"]) if fac else 0,
            "family": m.get("family", ""), "familyKey": m.get("familyKey")}

df = pd.read_csv("virus_host_strict.csv", low_memory=False)
rec = df.host_sp.value_counts()
have = set(pd.read_csv("gbif_hosts.csv")["name"])

# extend DOWN to low-record hosts - these are the narrow-range ones we lack
todo = [h for h in rec[(rec >= 3) & (rec < 20)].index
        if len(h.split()) == 2 and h not in have]
print(f"extending to {len(todo)} low-record hosts", file=sys.stderr)
with ThreadPoolExecutor(max_workers=10) as ex:
    res = list(ex.map(range_of, todo))
E = pd.DataFrame([r for r in res if r])
E.to_csv("gbif_hosts_low.csv", index=False)
print(f"got {len(E)}", file=sys.stderr)

# ---- accepted species count per plant family (for the hierarchical estimator) ----
rows = []
with open("rankedlineage.dmp") as f:
    for line in f:
        p = [x.strip() for x in line.rstrip("\n").rstrip("|").split("\t|\t")]
        if len(p) >= 10: rows.append((p[1], p[4]))
n2f = dict(rows)
df["pfam"] = df.host_sp.map(n2f)
fams = sorted(set(df.pfam.dropna()) - {""})
print(f"getting species counts for {len(fams)} plant families", file=sys.stderr)

def fam_size(fam):
    m = get(f"https://api.gbif.org/v1/species/match?name={urllib.parse.quote(fam)}&rank=FAMILY")
    if not m or "usageKey" not in m: return None
    k = m["usageKey"]
    d = get(f"https://api.gbif.org/v1/species/search?rank=SPECIES&status=ACCEPTED"
            f"&highertaxonKey={k}&limit=0")
    if not d: return None
    return {"family": fam, "n_species": d.get("count", 0)}

with ThreadPoolExecutor(max_workers=8) as ex:
    fs = list(ex.map(fam_size, fams))
F = pd.DataFrame([r for r in fs if r])
F.to_csv("family_sizes.csv", index=False)
print(f"got {len(F)} family sizes", file=sys.stderr)
print("done")
```
