## Supplementary Material 1 for "The plant virosphere: catalogue, determinants of discovery, and the scale of what remains": 03_flora_geography.py

```
"""
Reference layer for the sampling census.

To say a country or family is under-sampled we need an unbiased estimate of where
plant diversity actually is. A random sample of the flora, with each species'
country list from GBIF, gives exactly that: the proportion of sampled species
occurring in country X is an unbiased estimator of X's share of plant diversity.
"""

import urllib.request, urllib.parse, json, time, sys, random
import pandas as pd, numpy as np
from concurrent.futures import ThreadPoolExecutor

def get(url, tries=3):
    for i in range(tries):
        try:
            r = urllib.request.Request(url, headers={"User-Agent": "census/1.0"})
            return json.load(urllib.request.urlopen(r, timeout=35))
        except Exception:
            time.sleep(0.6 + i)
    return None

def countries_of(name):
    m = get(f"https://api.gbif.org/v1/species/match?name={urllib.parse.quote(name)}")
    if not m or m.get("rank") != "SPECIES" or "usageKey" not in m:
        return None
    o = get(f"https://api.gbif.org/v1/occurrence/search?taxonKey={m['usageKey']}"
            f"&limit=0&facet=country&facetLimit=300")
    if not o or not o.get("facets"):
        return None
    cts = [c["name"] for c in o["facets"][0]["counts"]]
    return {"name": name, "family": m.get("family",""), "order": m.get("order",""),
            "n_countries": len(cts), "countries": ";".join(cts),
            "occurrences": o.get("count", 0)}

# random flora sample, larger than before
random.seed(7)
flora = []
offset = 0
while len(flora) < 2500 and offset < 60000:
    d = get(f"https://api.gbif.org/v1/species/search?rank=SPECIES&status=ACCEPTED"
            f"&highertaxonKey=7707728&limit=100&offset={offset}")
    if not d or not d.get("results"): break
    for r in d["results"]:
        if r.get("kingdom") == "Plantae" and r.get("rank") == "SPECIES":
            n = r.get("canonicalName") or r.get("scientificName")
            if n and len(n.split()) == 2:
                flora.append(n)
    offset += 100
flora = list(dict.fromkeys(flora))
sample = random.sample(flora, min(900, len(flora)))
print(f"flora pool {len(flora)}, sampling {len(sample)}", file=sys.stderr)

with ThreadPoolExecutor(max_workers=10) as ex:
    res = list(ex.map(countries_of, sample))
F = pd.DataFrame([r for r in res if r])
F.to_csv("flora_countries.csv", index=False)
print(f"got country lists for {len(F)} species")

# country-level diversity index
from collections import Counter
c = Counter()
for s in F.countries.dropna():
    for x in str(s).split(";"):
        if x: c[x] += 1
D = pd.DataFrame(sorted(c.items(), key=lambda t:-t[1]), columns=["country","n_species_in_sample"])
D["share_of_flora_pct"] = 100*D.n_species_in_sample/len(F)
D.to_csv("country_diversity.csv", index=False)
print("\ntop 20 countries by share of the sampled flora:")
print(D.head(20).to_string(index=False))
```
