## Supplementary Material 1 for "The plant virosphere: catalogue, determinants of discovery, and the scale of what remains": 04_gbif_iucn_herbarium.py

```
"""
Joining three open datasets to the sampling priority model.

  GloBI  - insect herbivore/vector diversity per plant family. Virus richness should
           track the diversity of insects feeding on a host; this has been absent
           from every model so far.
  GBIF/IUCN - threatened fraction per family. Viruses of threatened plants are lost
           with their hosts, so threat status is an urgency weight, not a richness one.
  GBIF preserved specimens - herbarium material already collected and archived, which
           is orders of magnitude cheaper to sample than new fieldwork.
"""

import pandas as pd, numpy as np, urllib.request, urllib.parse, json, time, sys
from concurrent.futures import ThreadPoolExecutor

def get(url, tries=3, timeout=45):
    for i in range(tries):
        try:
            r = urllib.request.Request(url, headers={"User-Agent": "census/1.0"})
            return json.load(urllib.request.urlopen(r, timeout=timeout))
        except Exception:
            time.sleep(0.6 + i)
    return None

P = pd.read_csv("priority_model.csv")
fams = P.nlargest(55, "n_species").family.tolist()
fams += [f for f in P.nlargest(25, "budget_yield").family if f not in fams]
print(f"joining data for {len(fams)} families", file=sys.stderr)

def famkey(fam):
    m = get(f"https://api.gbif.org/v1/species/match?name={urllib.parse.quote(fam)}&rank=FAMILY")
    return m.get("usageKey") if m else None

def gbif_join(fam):
    k = famkey(fam)
    if not k: return None
    out = {"family": fam, "gbif_key": k}
    d = get(f"https://api.gbif.org/v1/occurrence/search?taxonKey={k}"
            f"&facet=iucnRedListCategory&limit=0&facetLimit=20")
    if d and d.get("facets") and d["facets"][0]["counts"]:
        c = {x["name"]: x["count"] for x in d["facets"][0]["counts"]}
        tot = sum(c.values())
        thr = c.get("CR",0)+c.get("EN",0)+c.get("VU",0)
        out["iucn_assessed"] = tot
        out["pct_threatened"] = 100*thr/tot if tot else np.nan
    s = get(f"https://api.gbif.org/v1/occurrence/search?taxonKey={k}"
            f"&basisOfRecord=PRESERVED_SPECIMEN&limit=0")
    out["herbarium_specimens"] = s.get("count") if s else np.nan
    return out

with ThreadPoolExecutor(max_workers=8) as ex:
    g = [r for r in ex.map(gbif_join, fams) if r]
G = pd.DataFrame(g)
print(f"GBIF join: {len(G)} families", file=sys.stderr)


G.to_csv("join_gbif.csv", index=False)
print("saved join_gbif.csv:", len(G))
```
