## Supplementary Material 1 for "The plant virosphere: catalogue, determinants of discovery, and the scale of what remains": 05_globi_herbivores.py

```
import pandas as pd, urllib.request, urllib.parse, json, time, sys
from concurrent.futures import ThreadPoolExecutor

G = pd.read_csv("join_gbif.csv")
fams = G.family.tolist()[:32]

def get(url, tries=2, timeout=140):
    for i in range(tries):
        try:
            r = urllib.request.Request(url, headers={"User-Agent":"census/1.0"})
            return json.load(urllib.request.urlopen(r, timeout=timeout))
        except Exception:
            time.sleep(0.4)
    return None

def globi(fam):
    d = get("https://api.globalbioticinteractions.org/interaction?"
            f"sourceTaxon=Insecta&targetTaxon={urllib.parse.quote(fam)}"
            "&interactionType=eats&type=json&fields=source_taxon_name&limit=400")
    if not d or "data" not in d:
        return {"family": fam, "insect_taxa": None}
    ins = {r[0] for r in d["data"] if r and r[0]}
    return {"family": fam, "insect_taxa": len(ins), "globi_rows": len(d["data"])}

with ThreadPoolExecutor(max_workers=8) as ex:
    res = list(ex.map(globi, fams))
GI = pd.DataFrame(res)
GI.to_csv("join_globi.csv", index=False)
print("saved join_globi.csv:", GI.insect_taxa.notna().sum(), "families with data")
```
