## Supplementary Material 1 for "The plant virosphere: catalogue, determinants of discovery, and the scale of what remains": 06_fetch_record_titles.py

```
import sys, time, json, urllib.request, urllib.parse, os
IDS=[l.strip() for l in open('all_ids.txt') if l.strip()]
OUT='gb_titles.tsv'
done=set()
if os.path.exists(OUT):
    for l in open(OUT):
        done.add(l.split('\t',1)[0])
todo=[i for i in IDS if i not in done]
print(f"total {len(IDS)} | done {len(done)} | todo {len(todo)}", flush=True)
BASE="https://eutils.ncbi.nlm.nih.gov/entrez/eutils/esummary.fcgi"
B=200
f=open(OUT,'a')
sess=0
for k in range(0,len(todo),B):
    batch=todo[k:k+B]
    params=urllib.parse.urlencode({'db':'nuccore','id':','.join(batch),'retmode':'json'})
    url=BASE+'?'+params
    for attempt in range(4):
        try:
            with urllib.request.urlopen(url, timeout=60) as r:
                d=json.load(r)
            res=d.get('result',{})
            got={}
            for uid in res.get('uids',[]):
                e=res[uid]
                acc=e.get('accessionversion') or e.get('caption','')
                got[acc]={'title':e.get('title','').replace('\t',' ').replace('\n',' '),
                          'slen':e.get('slen',''),'comp':e.get('completeness','')}
            # write by requested accession (match on accessionversion)
            for acc in batch:
                if acc in got:
                    g=got[acc]
                    f.write(f"{acc}\t{g['slen']}\t{g['comp']}\t{g['title']}\n")
                else:
                    f.write(f"{acc}\t\t\tNOT_RETURNED\n")
            f.flush(); sess+=len(batch)
            break
        except Exception as ex:
            if attempt==3:
                for acc in batch: f.write(f"{acc}\t\t\tFETCH_ERROR\n")
                f.flush()
            else:
                time.sleep(2*(attempt+1))
    time.sleep(0.4)
    if (k//B)%25==0:
        print(f"  ...{k+len(batch)}/{len(todo)} fetched this run", flush=True)
f.close()
print("run complete; wrote", sess, "this session", flush=True)
```
