## Supplementary Material 1 for "The plant virosphere: catalogue, determinants of discovery, and the scale of what remains": 01_ictv_filter.py

```
"""
Correcting a systematic error.

GenBank host annotation records the organism the sequence was obtained FROM, not
the organism the virus infects. For hosts studied by metagenomics this imports
mycoviruses (Botourmiaviridae, Mitoviridae), bacteriophages (Fiersviridae) and
insect viruses into the plant virus count. Grapevine appeared to have 300 virus
species; ~70 of those are fungal and ~15 phage/insect.

Here we build an authoritative plant-virus taxon filter from the ICTV Virus
Metadata Resource (MSL41) and reclassify every record.
"""

import pandas as pd, numpy as np

vmr = pd.read_excel("vmr.xlsx", sheet_name="VMR MSL41")
vmr["hs"] = vmr["Host source"].astype(str).str.lower()

is_plant = vmr["hs"].str.contains("plant")
plant_species = set(vmr.loc[is_plant, "Species"].dropna().astype(str))
plant_genera  = set(vmr.loc[is_plant, "Genus"].dropna().astype(str))
plant_families = set(vmr.loc[is_plant, "Family"].dropna().astype(str))

print(f"ICTV MSL41: {len(vmr):,} isolate rows, {vmr['Species'].nunique():,} species")
print(f"  plant-host species : {len(plant_species):,}")
print(f"  plant-host genera  : {len(plant_genera):,}")
print(f"  families containing plant viruses: {len(plant_families):,}")

# family purity: what fraction of each family's species are plant-infecting
fam = vmr.groupby("Family").agg(
    n_sp=("Species", "nunique"),
    n_plant=("Species", lambda s: vmr.loc[s.index][is_plant.loc[s.index]]["Species"].nunique()))
fam["purity"] = fam["n_plant"] / fam["n_sp"]
mixed = fam[(fam.purity > 0) & (fam.purity < 1)].sort_values("n_sp", ascending=False)
print(f"\nfamilies that are mixed (plant + non-plant hosts): {len(mixed)}")
print(mixed.head(12)[["n_sp", "n_plant", "purity"]].round(2).to_string())

# ---------------------------------------------------------------
# reclassify GenBank records
# ---------------------------------------------------------------
df = pd.read_csv("virus_host.csv", low_memory=False)
df.columns = [c.strip() for c in df.columns]

def binom(s):
    p = str(s).replace("(", " ").split()
    return " ".join(p[:2]) if len(p) >= 2 else str(s)

df["host_sp"] = df["host"].map(binom)
df = df[df["species"].notna() & (df["species"].astype(str).str.strip() != "")]
df = df[~df["host_sp"].str.contains("sp\\.|nan|unidentified|environmental|hybrid",
                                    case=False, na=True)]

# exclude non-land-plant "hosts" (algae carry chloroviruses etc.)
algae = ["Chlorella","Micromonas","Ostreococcus","Bathycoccus","Phaeocystis",
         "Emiliania","Chaetoceros","Symbiodinium","Ectocarpus","Dunaliella",
         "Chlamydomonas","Volvox","Haematococcus","Acutodesmus","Tetraselmis"]
df = df[~df["host_sp"].str.split().str[0].isin(algae)]

def classify(r):
    if r["species"] in plant_species:
        return "plant"
    if r["genus"] in plant_genera:
        return "plant"
    if r["family"] in plant_families:
        return "ambiguous"          # family contains plant viruses but genus unknown
    if pd.isna(r["family"]) or str(r["family"]).strip() == "":
        return "unclassified"
    return "non-plant"

df["cls"] = df.apply(classify, axis=1)
print("\n--- RECLASSIFICATION OF 171k RECORDS ---")
print(df["cls"].value_counts().to_string())
print()
print("distinct virus species by class:")
print(df.groupby("cls")["species"].nunique().to_string())

# what got removed
nonplant = df[df.cls == "non-plant"]
print("\ntop non-plant families wrongly counted as plant viruses:")
print(nonplant.groupby("family")["species"].nunique().sort_values(ascending=False).head(12).to_string())

# ---------------------------------------------------------------
# corrected richness per host
# ---------------------------------------------------------------
strict = df[df.cls == "plant"]
loose  = df[df.cls.isin(["plant", "ambiguous"])]

print("\n--- GRAPEVINE, CORRECTED ---")
for lbl, dd in [("all host-annotated (old, wrong)", df),
                ("plant + ambiguous", loose),
                ("strict ICTV plant taxa", strict)]:
    g = dd[dd.host_sp == "Vitis vinifera"]
    print(f"  {lbl:<34} {g['species'].nunique():>4} virus species  ({len(g):>6,} records)")

print("\n--- MAJOR HOSTS: old vs corrected ---")
print(f"{'host':<26}{'old':>7}{'strict':>9}{'loose':>8}{'removed':>10}")
for h in ["Solanum lycopersicum","Vitis vinifera","Capsicum annuum","Oryza sativa",
          "Zea mays","Triticum aestivum","Solanum tuberosum","Glycine max",
          "Arabidopsis thaliana","Nicotiana benthamiana","Citrus sinensis",
          "Prunus persica","Malus domestica","Musa acuminata"]:
    o = df[df.host_sp == h]["species"].nunique()
    s = strict[strict.host_sp == h]["species"].nunique()
    l = loose[loose.host_sp == h]["species"].nunique()
    if o:
        print(f"{h:<26}{o:>7}{s:>9}{l:>8}{100*(1-s/o):>9.0f}%")

strict.to_csv("virus_host_strict.csv", index=False)
loose.to_csv("virus_host_loose.csv", index=False)
print(f"\nstrict set: {len(strict):,} records, {strict['species'].nunique():,} virus species, "
      f"{strict['host_sp'].nunique():,} host species")
print(f"loose set:  {len(loose):,} records, {loose['species'].nunique():,} virus species, "
      f"{loose['host_sp'].nunique():,} host species")
```
