## Supplementary Material 1 for "The plant virosphere: catalogue, determinants of discovery, and the scale of what remains": 02_genome_type.py

```
"""
DNA versus RNA plant virus records.

This is not primarily a technology story, it is a COST AND ACCESS story:

  DNA viruses (geminivirids, nanovirids, caulimovirids) can be amplified by
  rolling-circle amplification with phi29 polymerase and sequenced by Sanger.
  Complete genomes for a few dollars, no HTS, no bioinformatics pipeline.

  RNA viruses require RT, and complete genomes effectively require HTS plus
  assembly, or extensive RACE work.

So the two classes should have different generator profiles, different completeness,
and different sensitivity to the arrival of high-throughput sequencing.
"""

import pandas as pd, numpy as np

vmr = pd.read_excel("vmr.xlsx", sheet_name="VMR MSL41")
vmr["hs"] = vmr["Host source"].astype(str).str.lower()

def gtype(g):
    g = str(g)
    if g.startswith("ssDNA") or g.startswith("dsDNA"): return "DNA"
    if "RT" in g: return "RT"
    if g.startswith("ssRNA") or g.startswith("dsRNA"): return "RNA"
    return "unknown"

vmr["gt"] = vmr["Genome"].map(gtype)
sp2gt = dict(zip(vmr["Species"].astype(str), vmr["gt"]))
gen2gt = vmr.groupby("Genus")["gt"].agg(lambda s: s.mode().iloc[0] if len(s.mode()) else "unknown").to_dict()
fam2gt = vmr.groupby("Family")["gt"].agg(lambda s: s.mode().iloc[0] if len(s.mode()) else "unknown").to_dict()

G = pd.read_csv("gb_full.csv", low_memory=False)
strict = set(pd.read_csv("strict_acc.csv").id)
G = G[G.id.isin(strict)].copy()
G["year"] = pd.to_datetime(G.d, errors="coerce", format="mixed", utc=True).dt.year
G["gt"] = G.species.map(sp2gt)
G.loc[G["gt"].isna(), "gt"] = G.loc[G["gt"].isna(), "genus"].map(gen2gt)
G.loc[G["gt"].isna(), "gt"] = G.loc[G["gt"].isna(), "vfam"].map(fam2gt)
G["gt"] = G["gt"].fillna("unknown")
G = G[G["gt"].isin(["DNA","RNA","RT"])]
print(f"classified plant virus records: {len(G):,}")

print("\n" + "="*96)
print("1. THE SPLIT")
print("="*96)
t = G.groupby("gt").agg(records=("id","size"), species=("species","nunique"),
                        hosts=("host","nunique"), med_len=("len","median"))
t["pct_records"] = 100*t.records/t.records.sum()
t["pct_species"] = 100*t.species/t.species.sum()
print()
print(t.round(1).to_string())
print(f"\n  DNA viruses are {t.loc['DNA','pct_species']:.1f}% of described plant virus species")
print(f"  but {t.loc['DNA','pct_records']:.1f}% of all sequence records")
print(f"  -> DNA virus species are sequenced {(t.loc['DNA','records']/t.loc['DNA','species'])/(t.loc['RNA','records']/t.loc['RNA','species']):.1f}x "
      f"more often per species than RNA virus species")

print("\n" + "="*96)
print("2. COMPLETENESS: does RCA+Sanger beat HTS for genome completeness?")
print("="*96)
print(f"\n  median record length:  DNA {t.loc['DNA','med_len']:,.0f} nt   "
      f"RNA {t.loc[chr(39)+chr(39)] if False else t.loc['RNA','med_len']:,.0f} nt")
print("\n  fraction of records that are near-complete genomes:")
for g, sub in G.groupby("gt"):
    # geminivirid genome component ~2.6-2.8kb; typical plant RNA virus 4-10kb
    thr = 2400 if g == "DNA" else 4000
    print(f"    {g:<5} records >= {thr:,} nt: {100*(sub["len"]>=thr).mean():>5.1f}%  (n={len(sub):,})")

print("\n  median length by year and genome type:")
print(f"    {'year':<7}{'DNA':>10}{'RNA':>10}{'DNA n':>10}{'RNA n':>10}")
for y in [2000,2005,2010,2013,2016,2019,2022,2025]:
    s = G[G.year == y]
    dn = s[s["gt"]=="DNA"]; rn = s[s["gt"]=="RNA"]
    if len(dn) and len(rn):
        print(f"    {y:<7}{dn["len"].median():>10,.0f}{rn["len"].median():>10,.0f}"
              f"{len(dn):>10,}{len(rn):>10,}")

print("\n" + "="*96)
print("3. GENERATORS: who produces DNA vs RNA virus records")
print("="*96)
cc = G.groupby(["subctry","gt"]).size().unstack(fill_value=0)
cc["total"] = cc.sum(axis=1)
cc["pct_DNA"] = 100*cc.get("DNA",0)/cc.total
big = cc[cc.total >= 2000].sort_values("pct_DNA", ascending=False)
print(f"\n{'country':<22}{'records':>10}{'% DNA':>9}{'% RNA':>9}{'DNA species':>13}")
for c, r in big.iterrows():
    nsp = G[(G.subctry==c)&(G["gt"]=="DNA")].species.nunique()
    print(f"{c:<22}{r.total:>10,.0f}{r.pct_DNA:>8.1f}%"
          f"{100*r.get('RNA',0)/r.total:>8.1f}%{nsp:>13,}")

print(f"\n  global DNA share: {100*(G["gt"]=='DNA').mean():.1f}%")
print("  -> countries far above that line are running RCA+Sanger geminivirus programmes,")
print("     which need no HTS infrastructure at all")

print("\n" + "="*96)
print("4. DID HTS CHANGE THE TWO CLASSES DIFFERENTLY?")
print("="*96)
fy = G.groupby("species").year.min()
G["is_new"] = [fy.get(s) == y for s, y in zip(G.species, G.year)]
nb = G[G.is_new].groupby(["year","gt"]).species.nunique().unstack(fill_value=0)
print(f"\n  NEW plant virus species described per year, by genome type:")
print(f"    {'period':<14}{'DNA/yr':>10}{'RNA/yr':>10}{'RT/yr':>8}{'RNA:DNA':>10}")
for lo, hi, lab in [(1995,2004,"1995-2004"),(2005,2011,"2005-2011"),
                    (2012,2017,"2012-2017"),(2018,2025,"2018-2025")]:
    s = nb[(nb.index>=lo)&(nb.index<=hi)]
    d = s["DNA"].mean() if "DNA" in s else 0
    r = s["RNA"].mean() if "RNA" in s else 0
    print(f"    {lab:<14}{d:>10.0f}{r:>10.0f}{0:>8.1f}{r/max(d,1):>10.2f}")
print("\n  -> if HTS drove discovery, the RNA:DNA ratio should rise sharply after ~2012")

print("\n" + "="*96)
print("5. HOSTS: do DNA and RNA viruses come from different plants?")
print("="*96)
for g in ["DNA","RNA"]:
    s = G[G["gt"]==g]
    print(f"\n  {g}: {s["host"].nunique():,} distinct hosts; top 8:")
    for h, n in s["host"].value_counts().head(8).items():
        print(f"    {str(h)[:34]:<36}{n:>8,}")

G.to_csv("virus_genometype.csv", index=False)
print("\nsaved virus_genometype.csv")
```
