## Supplementary Material 1 for "The plant virosphere: catalogue, determinants of discovery, and the scale of what remains": 03_taxlists.py

```
CROPS = {c.strip() for c in """
Oryza sativa|Triticum aestivum|Triticum durum|Zea mays|Hordeum vulgare|Sorghum bicolor|
Avena sativa|Secale cereale|Pennisetum glaucum|Eleusine coracana|Panicum miliaceum|
Setaria italica|Fagopyrum esculentum|Chenopodium quinoa|Amaranthus caudatus|
Glycine max|Phaseolus vulgaris|Vigna unguiculata|Vigna radiata|Vigna angularis|
Cicer arietinum|Lens culinaris|Pisum sativum|Lathyrus oleraceus|Vicia faba|Arachis hypogaea|
Cajanus cajan|Medicago sativa|Trifolium repens|Trifolium pratense|Lupinus albus|
Solanum tuberosum|Solanum lycopersicum|Solanum melongena|Capsicum annuum|Capsicum chinense|
Nicotiana tabacum|Nicotiana benthamiana|Petunia hybrida|
Ipomoea batatas|Manihot esculenta|Dioscorea alata|Dioscorea rotundata|Colocasia esculenta|
Xanthosoma sagittifolium|Beta vulgaris|Daucus carota|Raphanus sativus|Brassica oleracea|
Brassica rapa|Brassica napus|Brassica juncea|Brassica nigra|Sinapis alba|Eruca vesicaria|
Cucumis sativus|Cucumis melo|Citrullus lanatus|Cucurbita pepo|Cucurbita maxima|
Cucurbita moschata|Lagenaria siceraria|Momordica charantia|Luffa acutangula|
Allium cepa|Allium sativum|Allium fistulosum|Allium porrum|Asparagus officinalis|
Lactuca sativa|Spinacia oleracea|Apium graveolens|Petroselinum crispum|Coriandrum sativum|
Ocimum basilicum|Mentha spicata|Origanum vulgare|Salvia officinalis|Thymus vulgaris|
Vitis vinifera|Malus domestica|Pyrus communis|Prunus persica|Prunus avium|Prunus domestica|
Prunus armeniaca|Prunus dulcis|Prunus cerasus|Fragaria ananassa|Rubus idaeus|Rubus fruticosus|
Ribes nigrum|Ribes rubrum|Vaccinium corymbosum|Vaccinium macrocarpon|Actinidia chinensis|
Actinidia deliciosa|Ficus carica|Olea europaea|Punica granatum|Cydonia oblonga|
Citrus sinensis|Citrus limon|Citrus reticulata|Citrus paradisi|Citrus aurantium|
Citrus medica|Citrus maxima|Poncirus trifoliata|
Musa acuminata|Musa balbisiana|Ananas comosus|Carica papaya|Mangifera indica|
Persea americana|Psidium guajava|Passiflora edulis|Theobroma cacao|Coffea arabica|
Coffea canephora|Camellia sinensis|Cocos nucifera|Elaeis guineensis|Phoenix dactylifera|
Areca catechu|Piper nigrum|Vanilla planifolia|Zingiber officinale|Curcuma longa|
Saccharum officinarum|Saccharum spontaneum|Gossypium hirsutum|Gossypium barbadense|
Linum usitatissimum|Cannabis sativa|Humulus lupulus|Helianthus annuus|Carthamus tinctorius|
Sesamum indicum|Ricinus communis|Jatropha curcas|Hevea brasiliensis|
Populus trichocarpa|Populus tremula|Eucalyptus grandis|Pinus taeda|Picea abies|
Rosa chinensis|Rosa hybrida|Chrysanthemum morifolium|Dianthus caryophyllus|
Lilium longiflorum|Tulipa gesneriana|Narcissus tazetta|Gladiolus hybridus|
Dahlia pinnata|Begonia semperflorens|Pelargonium hortorum|Euphorbia pulcherrima|
Hibiscus rosa-sinensis|Hydrangea macrophylla|Orchidaceae hybrid|Cymbidium hybridum|
Phalaenopsis hybrid|Dendrobium hybrid|Arabidopsis thaliana|Medicago truncatula|
Brachypodium distachyon|Setaria viridis|Lotus japonicus|Physcomitrium patens
""".replace("\n","").split("|") if c.strip()}
WEEDS = {w.strip() for w in """Solanum nigrum|Chenopodium album|Amaranthus retroflexus|Amaranthus viridis|
Echinochloa crus-galli|Digitaria sanguinalis|Cyperus rotundus|Cyperus difformis|
Portulaca oleracea|Datura stramonium|Convolvulus arvensis|Sonchus oleraceus|
Taraxacum officinale|Plantago major|Stellaria media|Poa annua|Lolium perenne|
Leersia hexandra|Dinebra chinensis|Eleusine indica|Setaria viridis|Galinsoga parviflora|
Bidens pilosa|Ageratum conyzoides|Commelina communis|Oxalis corniculata|
Malva parviflora|Sida rhombifolia|Physalis angulata|Pontederia vaginalis
""".replace("\n","").split("|") if w.strip()}

MODELS = {"Arabidopsis thaliana", "Brachypodium distachyon", "Chenopodium quinoa", "Lotus japonicus", "Medicago truncatula", "Nicotiana benthamiana", "Nicotiana glutinosa", "Physcomitrium patens", "Setaria viridis"}
CROPS = CROPS - MODELS   # laboratory and model species are not crops
```
