## Supplementary Material 1 for "The plant virosphere: catalogue, determinants of discovery, and the scale of what remains": 04_country_harmonise.py

```
"""
Maximise country coverage on both maps.

The bar charts were limited to countries above a share-of-diversity threshold and a
hand-written name mapping. Both maps should instead show every country for which a
value can be computed, so that absence of colour means absence of data.
"""

import pandas as pd, numpy as np, geopandas as gpd, pycountry, re
from collections import Counter

W = gpd.read_file("world.geojson")
W = W[W.ADMIN != "Antarctica"]

# ---------- harmonisation helpers ----------
def iso3_from_iso2(code):
    try:
        return pycountry.countries.get(alpha_2=str(code).strip().upper()).alpha_3
    except Exception:
        return None

MANUAL = {
    "usa": "USA", "united states": "USA", "united states of america": "USA",
    "uk": "GBR", "united kingdom": "GBR", "great britain": "GBR",
    "south korea": "KOR", "korea, south": "KOR", "republic of korea": "KOR",
    "north korea": "PRK", "russia": "RUS", "viet nam": "VNM", "vietnam": "VNM",
    "iran": "IRN", "syria": "SYR", "tanzania": "TZA", "bolivia": "BOL",
    "venezuela": "VEN", "laos": "LAO", "moldova": "MDA", "brunei": "BRN",
    "czech republic": "CZE", "czechia": "CZE", "ivory coast": "CIV",
    "cote d'ivoire": "CIV", "côte d'ivoire": "CIV",
    "democratic republic of the congo": "COD", "congo, democratic republic": "COD",
    "republic of the congo": "COG", "congo": "COG", "cape verde": "CPV",
    "swaziland": "SWZ", "eswatini": "SWZ", "macedonia": "MKD",
    "north macedonia": "MKD", "burma": "MMR", "myanmar": "MMR",
    "palestine": "PSE", "west bank": "PSE", "gaza": "PSE",
    "taiwan": "TWN", "hong kong": "HKG", "macau": "MAC",
    "reunion": "REU", "réunion": "REU", "guadeloupe": "GLP", "martinique": "MTQ",
    "french guiana": "GUF", "new caledonia": "NCL", "french polynesia": "PYF",
    "puerto rico": "PRI", "usa: hawaii": "USA", "bosnia and herzegovina": "BIH",
    "trinidad and tobago": "TTO", "sao tome and principe": "STP",
    "antigua and barbuda": "ATG", "saint lucia": "LCA", "cayman islands": "CYM",
    "virgin islands": "VIR", "netherlands antilles": "NLD", "curacao": "CUW",
}

def to_iso3(name):
    if not isinstance(name, str): return None
    s = name.split(":")[0].strip().lower()
    s = re.sub(r"\s+", " ", s)
    if s in ("", "missing", "not applicable", "unknown", "na", "none", "nan"):
        return None
    if s in MANUAL: return MANUAL[s]
    try:
        return pycountry.countries.lookup(s).alpha_3
    except LookupError:
        pass
    try:
        m = pycountry.countries.search_fuzzy(s)
        if m: return m[0].alpha_3
    except Exception:
        return None
    return None

# ---------- layer 1: plant diversity per country (random flora sample) ----------
FC = pd.read_csv("flora_countries.csv")
cnt = Counter()
for s in FC.countries.dropna():
    for c in str(s).split(";"):
        i3 = iso3_from_iso2(c)
        if i3: cnt[i3] += 1
n_sample = len(FC)
DIV = pd.DataFrame([(k, v, 100*v/n_sample) for k, v in cnt.items()],
                   columns=["iso3", "n_species", "share_flora_pct"])
print(f"plant diversity computed for {len(DIV)} countries "
      f"(was 42 in the bar chart)")

# ---------- layer 2: sequencing effort per country ----------
P = pd.read_csv("plant_prov.tsv", sep="\t", low_memory=False,
                on_bad_lines="skip", quoting=3)
P["iso3"] = P.country.map(to_iso3)
EFF = P.iso3.value_counts().rename_axis("iso3").reset_index(name="runs")
EFF["share_effort_pct"] = 100*EFF.runs/EFF.runs.sum()
print(f"sequencing effort computed for {len(EFF)} countries")

M = DIV.merge(EFF, on="iso3", how="outer")
M["share_flora_pct"] = M.share_flora_pct.fillna(0)
M["share_effort_pct"] = M.share_effort_pct.fillna(0)
M = M[(M.share_flora_pct > 0.15) | (M.runs.fillna(0) >= 30)]
M["ratio"] = np.where(M.share_flora_pct > 0,
                      M.share_effort_pct/M.share_flora_pct, np.nan)
M = M.dropna(subset=["ratio"])
print(f"countries with BOTH diversity and effort: {len(M)}")
M.to_csv("map_effort_diversity.csv", index=False)

# ---------- layer 3: DNA share per country ----------
G = pd.read_csv("virus_genometype.csv", low_memory=False)
G["iso3"] = G.subctry.map(to_iso3)
cc = G.dropna(subset=["iso3"]).groupby(["iso3", "gt"]).size().unstack(fill_value=0)
cc["total"] = cc.sum(axis=1)
cc["pct_DNA"] = 100*cc.get("DNA", 0)/cc.total
DNA = cc[cc.total >= 40].reset_index()
print(f"DNA share computed for {len(DNA)} countries (was 14 shown as bars)")
DNA.to_csv("map_dna_share.csv", index=False)

# ---------- layer 4: virus records submitted per country ----------
REC = G.dropna(subset=["iso3"]).groupby("iso3").agg(
    records=("id", "size"), species=("species", "nunique"),
    hosts=("host", "nunique")).reset_index()
REC.to_csv("map_records.csv", index=False)
print(f"virus records computed for {len(REC)} countries")

# coverage check against the map
for nm, df in [("effort/diversity", M), ("DNA share", DNA), ("records", REC)]:
    matched = W.ADM0_A3.isin(df.iso3).sum()
    print(f"  {nm:<18} matches {matched} of {len(W)} country polygons")
```
