## Supplementary Material 1 for "The plant virosphere: catalogue, determinants of discovery, and the scale of what remains": 05_otu_clustering.py

```
"""
OTU inflation at 90% nucleotide identity, measured.

The multiplier "entities at 90% identity per recognised virus species" has been
assumed (x2.0) in every version. Here it is measured.

Two components:
  (a) SPLITTING - one species resolving into several 90% clusters. Measured by
      clustering each species' sequences separately (cheap, parallelisable).
  (b) MERGING - two species falling into one cluster. Checked by clustering one
      representative genome per species against all others.

Only sequences >=1 kb are used, with local coverage (-G 0 -aS 0.8) so that partial
genes are not spuriously split from complete genomes.
"""

import pandas as pd, numpy as np, subprocess, os, sys, random
from collections import defaultdict

random.seed(0); rng = np.random.default_rng(0)
os.makedirs("clust", exist_ok=True)

acc = pd.read_csv("strict_acc.csv")
sp_counts = acc.species.value_counts()
print(f"species: {len(sp_counts):,}   sequences: {len(acc):,}")

# index the fasta
print("indexing fasta...", file=sys.stderr)
seqs = {}
cur, buf = None, []
for line in open("strict.fasta"):
    if line.startswith(">"):
        if cur and buf: seqs[cur] = "".join(buf)
        cur = line[1:].strip().split()[0]; buf = []
    else:
        buf.append(line.strip())
if cur and buf: seqs[cur] = "".join(buf)
print(f"loaded {len(seqs):,} sequences", file=sys.stderr)

acc["len"] = acc.id.map(lambda a: len(seqs.get(a, "")))
acc1k = acc[acc.len >= 1000]
print(f"sequences >=1kb: {len(acc1k):,} across {acc1k.species.nunique():,} species")

# stratified sample of species across abundance classes
strata = [(2, 5), (5, 20), (20, 100), (100, 500), (500, 100000)]
sample = []
for lo, hi in strata:
    pool = [s for s, c in acc1k.species.value_counts().items() if lo <= c < hi]
    take = min(22, len(pool))
    sample += list(rng.choice(pool, take, replace=False)) if pool else []
print(f"sampled {len(sample)} species for within-species clustering")

def cluster(fa, out, c=0.90):
    r = subprocess.run(["cd-hit-est", "-i", fa, "-o", out, "-c", str(c), "-n", "8",
                        "-G", "0", "-aS", "0.8", "-g", "1", "-d", "0",
                        "-M", "1200", "-T", "1"],
                       capture_output=True, text=True, timeout=600)
    if not os.path.exists(out + ".clstr"): return None
    return sum(1 for l in open(out + ".clstr") if l.startswith(">Cluster"))

rows = []
for i, s in enumerate(sample):
    ids = acc1k[acc1k.species == s].id.tolist()
    if len(ids) < 2: continue
    fa = "clust/tmp.fasta"
    with open(fa, "w") as f:
        for a in ids:
            if a in seqs: f.write(f">{a}\n{seqs[a]}\n")
    try:
        nc = cluster(fa, "clust/tmp.out")
    except Exception:
        nc = None
    if nc:
        rows.append({"species": s, "n_seq": len(ids), "n_clusters90": nc})
    if (i+1) % 40 == 0:
        print(f"  {i+1}/{len(sample)}", file=sys.stderr)

R = pd.DataFrame(rows)
R["ratio"] = R.n_clusters90 / 1.0
print(f"\nspecies clustered: {len(R)}")
print("\n--- 90% CLUSTERS PER VIRUS SPECIES (splitting) ---")
R["bin"] = pd.cut(R.n_seq, [1, 5, 20, 100, 500, 1e9],
                  labels=["2-5", "5-20", "20-100", "100-500", "500+"])
print(R.groupby("bin", observed=True).agg(
    n_species=("species", "size"), med_seqs=("n_seq", "median"),
    med_clusters=("n_clusters90", "median"),
    mean_clusters=("n_clusters90", "mean")).round(2).to_string())

# weight by the real distribution of sequences per species
w = sp_counts.reindex(R.species).values
print(f"\n  unweighted mean clusters/species : {R.n_clusters90.mean():.2f}")
print(f"  median clusters/species          : {R.n_clusters90.median():.1f}")

# extrapolate to all species using the sequences-per-species relationship
lx, ly = np.log(R.n_seq), np.log(R.n_clusters90)
z, a = np.polyfit(lx, ly, 1)
print(f"\n  clusters scale as n_seq^{z:.3f} (intercept {np.exp(a):.2f})")
allsp = acc1k.species.value_counts()
pred = np.exp(a) * allsp.values ** z
pred = np.maximum(pred, 1.0)
total_otu = pred.sum()
print(f"\n  predicted 90% clusters across all {len(allsp):,} species: {total_otu:,.0f}")
print(f"  OTU inflation factor = {total_otu/len(allsp):.2f}")

R.to_csv("otu_inflation.csv", index=False)
print("\nsaved otu_inflation.csv")
```
