## Supplementary Material 1 for "The plant virosphere: catalogue, determinants of discovery, and the scale of what remains": 06_genome_completeness.py

```
"""
06_genome_completeness.py  --  near-complete-genome classification.

Replaces the earlier flat length thresholds (2.4 kb for DNA, 4 kb for RNA),
which mis-score small-genome families (e.g. narnavirids, mitovirids ~2 kb are
whole genomes yet fell below 4 kb) and would pass fragmentary large-genome
records. Completeness is read from the GenBank record DEFINITION line, with a
family-relative length fallback for records that carry no completeness term.

Inputs  (data/derived/):
  virus_genometype.csv   curated plant-virus records (from 02_genome_type.py)
  gb_titles.tsv          accession<TAB>slen<TAB>completeness<TAB>title
                         (from 00_retrieval/06_fetch_record_titles.py)
Output  (data/derived/):
  virus_completeness.csv  adds completeness_class, family_genome_size, near_complete

A species is 'near-complete' if ANY of its records is near-complete.
"""
import pandas as pd, numpy as np

G = pd.read_csv("../data/derived/virus_genometype.csv", low_memory=False)
T = pd.read_csv("../data/derived/gb_titles.tsv", sep="\t",
                names=["id", "slen", "completeness", "title"], dtype=str)

def cls(t):
    t = str(t).lower()
    if "complete genome"   in t: return "complete_genome"
    if "complete sequence" in t: return "complete_sequence"
    if "complete cds"      in t: return "complete_cds"
    if "partial"           in t: return "partial"
    return "other"

title = dict(zip(T["id"], T["title"]))
G["completeness_class"] = G["id"].map(lambda a: cls(title.get(a, "")))

# family reference length: median length of records the DEFINITION calls a
# complete genome, falling back to complete-sequence records
ref    = G[G["completeness_class"] == "complete_genome"].groupby("vfam")["len"].median()
ref_cs = G[G["completeness_class"] == "complete_sequence"].groupby("vfam")["len"].median()
G["family_genome_size"] = G["vfam"].map(lambda v: ref.get(v, ref_cs.get(v, np.nan)))

# unambiguous completes count; ambiguous (complete cds / no term) need >=80%
amb = G["completeness_class"].isin(["complete_cds", "other"])
G["near_complete"] = (
    G["completeness_class"].isin(["complete_genome", "complete_sequence"])
    | (amb & (G["len"] >= 0.8 * G["family_genome_size"]))
)

G.to_csv("../data/derived/virus_completeness.csv", index=False)

sp = G.groupby("species")["near_complete"].any()
isDNA = G["gt"].eq("DNA"); isRNA = G["gt"].eq("RNA")
print(f"species with NO near-complete genome: {int((~sp).sum())}/{len(sp)} "
      f"= {100*(~sp).mean():.1f}%")
print(f"DNA records near-complete: {100*G.loc[isDNA,'near_complete'].mean():.1f}%")
print(f"RNA records near-complete: {100*G.loc[isRNA,'near_complete'].mean():.1f}%")
print(f"all records near-complete: {100*G['near_complete'].mean():.1f}%")
```
