## Supplementary Material 1 for "The plant virosphere: catalogue, determinants of discovery, and the scale of what remains": 01_archive_audit.py

```
import pandas as pd
import numpy as np

df = pd.read_csv("plant_all.tsv", sep="\t", low_memory=False)
df.columns = [c.strip() for c in df.columns]
print("total runs:", len(df))

tx = pd.read_csv("plant_txome.tsv", sep="\t", low_memory=False)

# ---- species coverage ----
def clean_species(s):
    """Collapse cultivar/subspecies strings to binomial where possible."""
    parts = str(s).split()
    if len(parts) >= 2 and parts[0][0].isupper():
        return " ".join(parts[:2])
    return str(s)

df["sp"] = df["scientific_name"].map(clean_species)
tx["sp"] = tx["scientific_name"].map(clean_species)

# drop obvious non-species entries
bad = df["sp"].str.contains(
    "sp\\.|environmental|metagenome|uncultured|unidentified|library|synthetic|vector",
    case=False, na=True)
sp_all = df.loc[~bad, "sp"]
bad_tx = tx["sp"].str.contains(
    "sp\\.|environmental|metagenome|uncultured|unidentified|library|synthetic|vector",
    case=False, na=True)
sp_tx = tx.loc[~bad_tx, "sp"]

n_sp_all = sp_all.nunique()
n_sp_tx = sp_tx.nunique()
n_taxid_all = df["tax_id"].nunique()

print(f"\ndistinct plant tax_ids (any run):        {n_taxid_all:,}")
print(f"distinct plant binomials (any run):     {n_sp_all:,}")
print(f"distinct plant binomials (transcriptomic): {n_sp_tx:,}")

N_FLORA = 350_000
print(f"\ncoverage of flora, any data:            {100*n_sp_all/N_FLORA:.2f}%")
print(f"coverage of flora, transcriptomic:      {100*n_sp_tx/N_FLORA:.2f}%")

# ---- concentration ----
counts = sp_all.value_counts()
tot = counts.sum()
print("\n--- concentration of plant sequencing effort ---")
for k in (10, 20, 50, 100, 500, 1000):
    print(f"  top {k:>4} species hold {100*counts.head(k).sum()/tot:5.1f}% of all runs")
print("\ntop 15 species by run count:")
for s, c in counts.head(15).items():
    print(f"  {s:<38} {c:>9,}  ({100*c/tot:4.1f}%)")

# how many species have only a trivial amount of data
print("\n--- depth per species ---")
for thr in (1, 2, 5, 10, 50):
    n = (counts >= thr).sum()
    print(f"  species with >= {thr:>3} runs: {n:>7,}  ({100*n/N_FLORA:.2f}% of flora)")

ctx = sp_tx.value_counts()
print("\n  transcriptomic: species with >=1 run:", f"{(ctx>=1).sum():,}")
print("  transcriptomic: species with >=5 runs:", f"{(ctx>=5).sum():,}")

# ---- library informativeness for virus detection ----
print("\n--- library chemistry (virus informativeness) ---")
sel = tx["library_selection"].value_counts()
print(sel.head(10).to_string())

polya = tx["library_selection"].str.contains("PolyA", case=False, na=False).sum()
total_tx = len(tx)
print(f"\n  poly-A selected transcriptomic runs: {polya:,} ({100*polya/total_tx:.1f}%)")

# species reachable ONLY via poly-A libraries (weak for non-polyadenylated viruses)
tx["is_polya"] = tx["library_selection"].str.contains("PolyA", case=False, na=False)
g = tx[~bad_tx].groupby("sp")["is_polya"].agg(["sum", "count"])
only_polya = ((g["sum"] == g["count"]) & (g["count"] > 0)).sum()
print(f"  species whose ONLY transcriptomic data is poly-A: {only_polya:,} "
      f"({100*only_polya/max(n_sp_tx,1):.1f}% of transcriptomically covered species)")

# small RNA - highly informative for plant viruses
srna = tx["library_strategy"].str.contains("miRNA|ncRNA|RNA-Seq", case=False, na=False)
mir = tx["library_strategy"].str.contains("miRNA", case=False, na=False)
sp_mir = tx.loc[mir & ~bad_tx, "sp"].nunique()
print(f"  species with small-RNA (miRNA-Seq) data: {sp_mir:,} "
      f"({100*sp_mir/N_FLORA:.3f}% of flora)")

# ---- family-level phylogenetic coverage proxy ----
genus_all = sp_all.str.split().str[0]
print(f"\ndistinct plant genera with any data:     {genus_all.nunique():,} "
      f"(of ~13,460 accepted genera = {100*genus_all.nunique()/13460:.1f}%)")

out = {
    "n_runs_total": int(len(df)),
    "n_species_any": int(n_sp_all),
    "n_species_txome": int(n_sp_tx),
    "n_species_ge5": int((counts >= 5).sum()),
    "n_species_srna": int(sp_mir),
    "n_genera": int(genus_all.nunique()),
    "frac_polya_tx": float(polya / total_tx),
    "only_polya_species": int(only_polya),
    "top100_share": float(counts.head(100).sum() / tot),
}
pd.Series(out).to_json("audit_summary.json")
print("\nsaved audit_summary.json")
```
