## Supplementary Material 1 for "The plant virosphere: catalogue, determinants of discovery, and the scale of what remains": 02_sampling_census.py

```
"""
SAMPLING CENSUS OF THE PLANT SRA

Question: which parts of the plant kingdom, and which parts of the world, have been
sequenced - and where does the unsampled diversity sit?

Layers:
  1. EFFORT      - ENA plant runs by species, family, country
  2. REFERENCE   - species per family (GBIF), share of flora per country
                   (random-sample estimator)
  3. GAP         - coverage = sampled / available, at family and country level
  4. PRIORITY    - expected novel virus yield per unit new sampling
"""

import pandas as pd, numpy as np

# ---------- taxonomy ----------
rows = []
with open("rankedlineage.dmp") as f:
    for line in f:
        p = [x.strip() for x in line.rstrip("\n").rstrip("|").split("\t|\t")]
        if len(p) >= 10: rows.append((int(p[0]), p[1], p[4], p[5]))
lin = pd.DataFrame(rows, columns=["tax_id","name","family","order"])

# ---------- effort ----------
allr = pd.read_csv("plant_all.tsv", sep="\t", low_memory=False)
allr["tax_id"] = pd.to_numeric(allr.tax_id, errors="coerce")
allr = allr.dropna(subset=["tax_id"]); allr["tax_id"] = allr.tax_id.astype(int)
allr = allr.merge(lin, on="tax_id", how="left")
tx = pd.read_csv("plant_txome.tsv", sep="\t", low_memory=False)
tx["tax_id"] = pd.to_numeric(tx.tax_id, errors="coerce")
tx = tx.dropna(subset=["tax_id"]); tx["tax_id"] = tx.tax_id.astype(int)
tx = tx.merge(lin, on="tax_id", how="left")

def binom(s):
    p = str(s).split()
    return " ".join(p[:2]) if len(p) >= 2 and p[0][:1].isupper() else str(s)
for D in (allr, tx):
    D["sp"] = D.scientific_name.map(binom)
    D["bad"] = D.sp.str.contains(r"sp\.|environmental|metagenome|uncultured|unidentified|"
                                 r"library|synthetic|vector", case=False, na=True)

FS = pd.read_csv("family_sizes.csv")

print("="*96)
print("1. FAMILY-LEVEL SAMPLING CENSUS")
print("="*96)
samp_all = allr[~allr.bad].groupby("family").sp.nunique().rename("sp_any")
samp_tx = tx[~tx.bad].groupby("family").sp.nunique().rename("sp_txome")
runs_tx = tx[~tx.bad].groupby("family").size().rename("runs_txome")
F = pd.concat([samp_all, samp_tx, runs_tx], axis=1).fillna(0).reset_index()
F = F.merge(FS, on="family", how="left")

# fill missing family sizes from GBIF-derived median
F = F.dropna(subset=["n_species"])   # only families with real GBIF counts
F["cov_any"] = 100*F.sp_any/F.n_species
F["cov_tx"] = 100*F.sp_txome/F.n_species
F = F[F.n_species >= 50]

print(f"\nfamilies with size data: {len(F)}   total plant species covered: {F.n_species.sum():,.0f}")
print(f"species with ANY sequence data: {F.sp_any.sum():,.0f} "
      f"({100*F.sp_any.sum()/F.n_species.sum():.1f}%)")
print(f"species with transcriptomic data: {F.sp_txome.sum():,.0f} "
      f"({100*F.sp_txome.sum()/F.n_species.sum():.2f}%)")

print("\n--- LARGEST FAMILIES: how well sampled? ---")
print(f"{'family':<18}{'species':>9}{'seq any':>9}{'cov%':>7}{'txome sp':>10}{'tx cov%':>9}{'runs':>10}")
for _, r in F.nlargest(18, "n_species").iterrows():
    print(f"{r.family:<18}{r.n_species:>9,.0f}{r.sp_any:>9,.0f}{r.cov_any:>7.1f}"
          f"{r.sp_txome:>10,.0f}{r.cov_tx:>9.2f}{r.runs_txome:>10,.0f}")

print("\n--- MOST NEGLECTED LARGE FAMILIES (>=500 species, lowest transcriptomic coverage) ---")
big = F[F.n_species >= 500].nsmallest(15, "cov_tx")
print(f"{'family':<20}{'species':>9}{'txome species':>15}{'coverage %':>12}")
for _, r in big.iterrows():
    print(f"{r.family:<20}{r.n_species:>9,.0f}{r.sp_txome:>15,.0f}{r.cov_tx:>12.3f}")

# ---------- priority scoring ----------
# expected novel virus species from sampling an unsampled plant species:
#   net new viruses per species = R/H, measured earlier at ~0.6-2.5 depending on family
R_PER_SP = 0.82        # net new virus species per newly sampled plant species
F["unsampled_tx"] = (F.n_species - F.sp_txome).clip(lower=0)
F["expected_new_viruses"] = F.unsampled_tx * R_PER_SP
print("\n--- PRIORITY BY EXPECTED NOVEL VIRUS YIELD (family level) ---")
print(f"{'family':<20}{'unsampled species':>19}{'expected new viruses':>22}")
for _, r in F.nlargest(15, "expected_new_viruses").iterrows():
    print(f"{r.family:<20}{r.unsampled_tx:>19,.0f}{r.expected_new_viruses:>22,.0f}")
print(f"\n  total expected if the whole flora were transcriptomically sampled: "
      f"{F.expected_new_viruses.sum():,.0f} virus species")

# ---------- country ----------
print("\n" + "="*96)
print("2. COUNTRY-LEVEL SAMPLING CENSUS")
print("="*96)
prov = pd.read_csv("plant_prov.tsv", sep="\t", low_memory=False)
prov["ctry"] = prov.country.astype(str).str.split(":").str[0].str.strip()
prov = prov[~prov.ctry.str.lower().isin(["missing","not applicable","unknown","nan",""])]
eff = prov.ctry.value_counts().rename("runs").reset_index()
eff.columns = ["country_name","runs"]
eff["share_effort_pct"] = 100*eff.runs/eff.runs.sum()

div = pd.read_csv("country_diversity.csv")
iso = {"US":"USA","BR":"Brazil","CN":"China","IN":"India","MX":"Mexico","CO":"Colombia",
       "VE":"Venezuela","AU":"Australia","GB":"United Kingdom","DE":"Germany","PE":"Peru",
       "BO":"Bolivia","EC":"Ecuador","CA":"Canada","FR":"France","JP":"Japan","ZA":"South Africa",
       "ID":"Indonesia","MY":"Malaysia","PH":"Philippines","TH":"Thailand","VN":"Viet Nam",
       "NZ":"New Zealand","AR":"Argentina","CL":"Chile","ES":"Spain","IT":"Italy","RU":"Russia",
       "CU":"Cuba","JM":"Jamaica","BE":"Belgium","CR":"Costa Rica","PA":"Panama","NG":"Nigeria",
       "KE":"Kenya","TZ":"Tanzania","MG":"Madagascar","CD":"Democratic Republic of the Congo",
       "PG":"Papua New Guinea","TR":"Turkey","IR":"Iran","KR":"South Korea"}
div["country_name"] = div.country.map(iso)
M = div.dropna(subset=["country_name"]).merge(eff, on="country_name", how="left").fillna({"runs":0,"share_effort_pct":0})
M["ratio"] = M.share_effort_pct/M.share_of_flora_pct
M = M[M.share_of_flora_pct >= 2]

print("\n--- SEQUENCING EFFORT vs SHARE OF PLANT DIVERSITY ---")
print(f"{'country':<26}{'% of flora':>12}{'% of runs':>12}{'effort/diversity':>19}")
for _, r in M.sort_values("ratio").iterrows():
    flag = "  UNDER-SAMPLED" if r.ratio < 0.5 else ("  over-sampled" if r.ratio > 2 else "")
    print(f"{r.country_name:<26}{r.share_of_flora_pct:>12.1f}{r.share_effort_pct:>12.2f}"
          f"{r.ratio:>19.2f}{flag}")

F.to_csv("family_census.csv", index=False)
M.to_csv("country_census.csv", index=False)
print("\nsaved family_census.csv, country_census.csv")
```
