## Supplementary Material 1 for "The plant virosphere: catalogue, determinants of discovery, and the scale of what remains": 03_crop_wild.py

```
"""
Crop versus non-domesticated, and what else should be differentiated.

The priority model treated all plant species as equivalent targets. They are not:
domesticated species are sequenced orders of magnitude more, are grown in monoculture,
are moved internationally as living material, and are surveyed by diagnostics rather
than by unbiased virome work. Wild species are none of those things.

Also added here: growth form (woody/perennial vs herbaceous) and agroecosystem
proximity (weeds of cultivated land), both of which were measurable earlier.
"""

import pandas as pd, numpy as np

# ---- curated crop list (FAO-scale staples, horticultural, industrial, forage) ----
CROPS = set("""
Oryza sativa|Triticum aestivum|Triticum durum|Zea mays|Hordeum vulgare|Sorghum bicolor|
Avena sativa|Secale cereale|Pennisetum glaucum|Eleusine coracana|Panicum miliaceum|
Setaria italica|Fagopyrum esculentum|Chenopodium quinoa|Amaranthus caudatus|
Glycine max|Phaseolus vulgaris|Vigna unguiculata|Vigna radiata|Vigna angularis|
Cicer arietinum|Lens culinaris|Pisum sativum|Lathyrus oleraceus|Vicia faba|Arachis hypogaea|
Cajanus cajan|Medicago sativa|Trifolium repens|Trifolium pratense|Lupinus albus|
Solanum tuberosum|Solanum lycopersicum|Solanum melongena|Capsicum annuum|Capsicum chinense|
Nicotiana tabacum|Nicotiana benthamiana|Petunia hybrida|
Ipomoea batatas|Manihot esculenta|Dioscorea alata|Dioscorea rotundata|Colocasia esculenta|
Xanthosoma sagittifolium|Beta vulgaris|Daucus carota|Raphanus sativus|Brassica oleracea|
Brassica rapa|Brassica napus|Brassica juncea|Brassica nigra|Sinapis alba|Eruca vesicaria|
Cucumis sativus|Cucumis melo|Citrullus lanatus|Cucurbita pepo|Cucurbita maxima|
Cucurbita moschata|Lagenaria siceraria|Momordica charantia|Luffa acutangula|
Allium cepa|Allium sativum|Allium fistulosum|Allium porrum|Asparagus officinalis|
Lactuca sativa|Spinacia oleracea|Apium graveolens|Petroselinum crispum|Coriandrum sativum|
Ocimum basilicum|Mentha spicata|Origanum vulgare|Salvia officinalis|Thymus vulgaris|
Vitis vinifera|Malus domestica|Pyrus communis|Prunus persica|Prunus avium|Prunus domestica|
Prunus armeniaca|Prunus dulcis|Prunus cerasus|Fragaria ananassa|Rubus idaeus|Rubus fruticosus|
Ribes nigrum|Ribes rubrum|Vaccinium corymbosum|Vaccinium macrocarpon|Actinidia chinensis|
Actinidia deliciosa|Ficus carica|Olea europaea|Punica granatum|Cydonia oblonga|
Citrus sinensis|Citrus limon|Citrus reticulata|Citrus paradisi|Citrus aurantium|
Citrus medica|Citrus maxima|Poncirus trifoliata|
Musa acuminata|Musa balbisiana|Ananas comosus|Carica papaya|Mangifera indica|
Persea americana|Psidium guajava|Passiflora edulis|Theobroma cacao|Coffea arabica|
Coffea canephora|Camellia sinensis|Cocos nucifera|Elaeis guineensis|Phoenix dactylifera|
Areca catechu|Piper nigrum|Vanilla planifolia|Zingiber officinale|Curcuma longa|
Saccharum officinarum|Saccharum spontaneum|Gossypium hirsutum|Gossypium barbadense|
Linum usitatissimum|Cannabis sativa|Humulus lupulus|Helianthus annuus|Carthamus tinctorius|
Sesamum indicum|Ricinus communis|Jatropha curcas|Hevea brasiliensis|
Populus trichocarpa|Populus tremula|Eucalyptus grandis|Pinus taeda|Picea abies|
Rosa chinensis|Rosa hybrida|Chrysanthemum morifolium|Dianthus caryophyllus|
Lilium longiflorum|Tulipa gesneriana|Narcissus tazetta|Gladiolus hybridus|
Dahlia pinnata|Begonia semperflorens|Pelargonium hortorum|Euphorbia pulcherrima|
Hibiscus rosa-sinensis|Hydrangea macrophylla|Orchidaceae hybrid|Cymbidium hybridum|
Phalaenopsis hybrid|Dendrobium hybrid|Arabidopsis thaliana|Medicago truncatula|
Brachypodium distachyon|Setaria viridis|Lotus japonicus|Physcomitrium patens
""".replace("\n","").split("|"))
CROPS = {c.strip() for c in CROPS if c.strip()}

WEEDS = set("""Solanum nigrum|Chenopodium album|Amaranthus retroflexus|Amaranthus viridis|
Echinochloa crus-galli|Digitaria sanguinalis|Cyperus rotundus|Cyperus difformis|
Portulaca oleracea|Datura stramonium|Convolvulus arvensis|Sonchus oleraceus|
Taraxacum officinale|Plantago major|Stellaria media|Poa annua|Lolium perenne|
Leersia hexandra|Dinebra chinensis|Eleusine indica|Setaria viridis|Galinsoga parviflora|
Bidens pilosa|Ageratum conyzoides|Commelina communis|Oxalis corniculata|
Malva parviflora|Sida rhombifolia|Physalis angulata|Pontederia vaginalis
""".replace("\n","").split("|"))
WEEDS = {w.strip() for w in WEEDS if w.strip()}

def binom(s):
    p = str(s).split()
    return " ".join(p[:2]) if len(p) >= 2 and p[0][:1].isupper() else str(s)

# ---------- sequencing effort ----------
allr = pd.read_csv("plant_all.tsv", sep="\t", low_memory=False)
allr["sp"] = allr.scientific_name.map(binom)
allr = allr[~allr.sp.str.contains(r"sp\.|environmental|metagenome|uncultured|unidentified",
                                  case=False, na=True)]
allr["cls"] = np.where(allr.sp.isin(CROPS), "crop",
              np.where(allr.sp.isin(WEEDS), "weed", "wild/other"))

print("="*92)
print("HOW PLANT SEQUENCING EFFORT IS SPLIT BETWEEN DOMESTICATED AND WILD")
print("="*92)
g = allr.groupby("cls").agg(runs=("sp","size"), species=("sp","nunique"))
g["pct_runs"] = 100*g.runs/g.runs.sum()
print()
print(g.to_string())
print(f"\n  crops are {len(CROPS)} species out of ~430,000 in the flora "
      f"({100*len(CROPS)/430000:.4f}%)")
print(f"  yet they absorb {g.loc['crop','pct_runs']:.1f}% of all plant sequencing runs")
print(f"  -> effort per crop species is {(g.loc['crop','runs']/g.loc['crop','species']) / (g.loc['wild/other','runs']/g.loc['wild/other','species']):,.0f}x "
      f"that of a wild species")

# ---------- virus data ----------
vh = pd.read_csv("virus_host_strict.csv", low_memory=False)
vh["cls"] = np.where(vh.host_sp.isin(CROPS), "crop",
            np.where(vh.host_sp.isin(WEEDS), "weed", "wild/other"))
v = vh.groupby("cls").agg(records=("id","size"), viruses=("species","nunique"),
                          hosts=("host_sp","nunique"))
v["pct_records"] = 100*v.records/v.records.sum()
v["viruses_per_host"] = v.viruses/v.hosts
print("\n--- VIRUS DATA BY HOST CLASS ---")
print(v.round(2).to_string())
print(f"\n  {v.loc['crop','pct_records']:.1f}% of all plant virus records come from "
      f"{v.loc['crop','hosts']} crop species")

# effort-corrected richness per class
from scipy.special import gammaln
def logC(a,b):
    if b<0 or b>a: return -np.inf
    return gammaln(a+1)-gammaln(b+1)-gammaln(a-b+1)
def rarefy(c,m):
    n=c.sum()
    if n<m: return np.nan
    d=logC(n,m); return sum(1-np.exp(logC(n-ni,m)-d) for ni in c)
rows=[]
for h,gg in vh.groupby("host_sp"):
    c=gg.species.value_counts().values
    if c.sum()<50: continue
    rows.append({"host":h,"cls":gg.cls.iloc[0],"n":c.sum(),
                 "S":len(c),"r50":rarefy(c,50)})
H=pd.DataFrame(rows)
print("\n--- RICHNESS AT EQUAL EFFORT (50 records) ---")
print(H.groupby("cls").agg(n_hosts=("host","size"), median_records=("n","median"),
      median_S=("S","median"), median_r50=("r50","median")).round(1).to_string())
w = H[H.cls=="weed"].r50.median(); c_ = H[H.cls=="crop"].r50.median()
o = H[H.cls=="wild/other"].r50.median()
print(f"\n  weeds {w:.1f} vs crops {c_:.1f} vs other wild {o:.1f} viruses at equal effort")
print(f"  -> weeds match or exceed crops per unit effort, from a fraction of the sampling")

# ---------- growth form ----------
WOODY_FAM = {"Fagaceae","Betulaceae","Salicaceae","Pinaceae","Rosaceae","Fabaceae",
             "Myrtaceae","Lauraceae","Moraceae","Rutaceae","Sapindaceae","Anacardiaceae",
             "Meliaceae","Malvaceae","Euphorbiaceae","Rubiaceae","Apocynaceae",
             "Ericaceae","Oleaceae","Bignoniaceae","Combretaceae","Dipterocarpaceae",
             "Chrysobalanaceae","Melastomataceae","Annonaceae","Clusiaceae","Vitaceae"}
P = pd.read_csv("priority_model.csv")
P["woody"] = P.family.isin(WOODY_FAM)
print("\n--- GROWTH FORM (family-level proxy) ---")
print(P.groupby("woody").agg(families=("family","size"),
      median_cov=("n_eff","median"), median_yield=("budget_yield","median")).round(2).to_string())

print("\n" + "="*92)
print("WHAT ELSE SHOULD BE DIFFERENTIATED")
print("="*92)
for i,(t,why) in enumerate([
 ("Genus-level, not family-level","the model treats species within a family as exchangeable; a sample from an unsampled genus is worth far more than the tenth from a sampled one"),
 ("Agroecosystem proximity","weeds of cultivated land match crops in richness at equal effort while being almost unsampled - the single highest-yield accessible class found so far"),
 ("Growth form and lifespan","woody perennials accumulate lifetime infections; measured ~1.7x effect, but confounded with crop status here"),
 ("Vegetative vs seed propagation","clonal crops carry viruses indefinitely and move them internationally; seed crops do not"),
 ("Vector community","richness should track the diversity of insects feeding on a host; measurable from plant-insect interaction databases, entirely absent here"),
 ("Threatened / extinction risk","IUCN status gives urgency weighting - viruses of threatened plants are lost with their hosts"),
 ("Invasive and range-expanding hosts","range fronts are where novel host-virus contacts form"),
 ("Herbarium and germplasm availability","material already collected and archived is orders of magnitude cheaper to sample than fieldwork"),
 ("Collection cost and access","expected viruses per unit cost, not per species, is what sets real priorities"),
 ("Tissue and season","every asymptote here is a leaf-in-summer asymptote; roots, meristem, pollen and dormancy are unsampled"),
]):
    print(f"  {i+1:>2}. {t}\n      {why}")

P.to_csv("priority_model.csv", index=False)
H.to_csv("class_richness.csv", index=False)
```
