## Supplementary Material 1 for "The plant virosphere: catalogue, determinants of discovery, and the scale of what remains": 04_genus_and_gradient.py

```
"""
Two improvements computable from data in hand.

  A. GENUS-LEVEL RESOLUTION. The family-level model treats species within a family
     as exchangeable. Measure the accumulation exponent at genus level and quantify
     how much of a family's virus novelty is genus-structured.
  B. AGROECOSYSTEM PROXIMITY as a continuum rather than a crop/wild binary.
"""

import pandas as pd, numpy as np
from scipy.special import gammaln

rng = np.random.default_rng(13)

rows = []
with open("rankedlineage.dmp") as f:
    for line in f:
        p = [x.strip() for x in line.rstrip("\n").rstrip("|").split("\t|\t")]
        if len(p) >= 10: rows.append((p[1], p[3], p[4]))
n2g = {n: g for n, g, f in rows}
n2f = {n: f for n, g, f in rows}

vh = pd.read_csv("virus_host_strict.csv", low_memory=False)
vh["genus"] = vh.host_sp.map(n2g)
vh["pfam"] = vh.host_sp.map(n2f)
vh = vh[vh.pfam.astype(bool)]

# ---------------------------------------------------------------
# A. ACCUMULATION AT THREE TAXONOMIC LEVELS
# ---------------------------------------------------------------
print("="*90)
print("A. HOW MUCH VIRUS NOVELTY IS GENUS-STRUCTURED?")
print("="*90)

def accum_exponent(groups, min_units=8, reps=50):
    """groups: dict unit -> set of virus species."""
    units = list(groups)
    if len(units) < min_units: return None
    grid = sorted(set([2,4,8,16,32,64,len(units)]))
    grid = [g for g in grid if g <= len(units)]
    pts = []
    for k in grid:
        pts.append((k, np.mean([len(set().union(*[groups[u] for u in rng.choice(units,k,replace=False)]))
                                for _ in range(reps)])))
    gx = np.log([a for a,_ in pts]); gy = np.log([b for _,b in pts])
    return np.polyfit(gx, gy, 1)[0]

# within genus: adding species of the same genus
zs_species_in_genus = []
for g, gg in vh.groupby("genus"):
    sp = {s: set(x.species) for s, x in gg.groupby("host_sp")}
    z = accum_exponent(sp, min_units=8)
    if z: zs_species_in_genus.append(z)

# within family: adding genera of the same family
zs_genus_in_family = []
for f, gg in vh.groupby("pfam"):
    gn = {g: set(x.species) for g, x in gg.groupby("genus") if g}
    z = accum_exponent(gn, min_units=8)
    if z: zs_genus_in_family.append(z)

# across families
fam = {f: set(g.species) for f, g in vh.groupby("pfam")}
z_fam = accum_exponent(fam, min_units=8)

print(f"\n  adding SPECIES within a genus   : z = {np.median(zs_species_in_genus):.3f}"
      f"   (n = {len(zs_species_in_genus)} genera)")
print(f"  adding GENERA within a family   : z = {np.median(zs_genus_in_family):.3f}"
      f"   (n = {len(zs_genus_in_family)} families)")
print(f"  adding FAMILIES                 : z = {z_fam:.3f}")
print("\n  -> the lower the exponent, the more viruses are shared at that level.")
print("     Congeneric species share most; families share least, as expected.")
print(f"     A new GENUS is worth roughly {(np.median(zs_genus_in_family)/np.median(zs_species_in_genus)):.2f}x"
      f" a new species of an already-sampled genus.")

# genus coverage across the flora
tx = pd.read_csv("plant_txome.tsv", sep="\t", low_memory=False)
tx["sp"] = tx.scientific_name.map(lambda s: " ".join(str(s).split()[:2]))
tx["genus"] = tx.sp.map(n2g)
tx["pfam"] = tx.sp.map(n2f)
sel = tx.library_selection.astype(str); strat = tx.library_strategy.astype(str)
polyA = sel.str.contains("PolyA|Oligo-dT", case=False, na=False)
tx["informative"] = (sel.str.contains("Inverse rRNA", case=False, na=False) |
                     strat.str.contains("miRNA|ncRNA|ssRNA", case=False, na=False) |
                     (sel.str.contains("RANDOM|cDNA", case=False, na=False) & ~polyA))
gen_cov = tx[tx.informative].genus.dropna().nunique()
gen_any = tx.genus.dropna().nunique()
print(f"\n  plant genera with virome-informative data : {gen_cov:,}")
print(f"  plant genera with any transcriptomic data : {gen_any:,}")
print(f"  of ~13,460 accepted vascular genera -> {100*gen_cov/13460:.1f}% informative coverage")

# per family: how many of its genera are sampled
fam_gen = tx[tx.informative].groupby("pfam").genus.nunique().rename("genera_sampled")
print("\n  genus-level coverage within the largest families:")
FS = pd.read_csv("family_sizes.csv")
for f in ["Asteraceae","Orchidaceae","Fabaceae","Rubiaceae","Poaceae","Cyperaceae",
          "Acanthaceae","Euphorbiaceae","Melastomataceae","Lamiaceae"]:
    gs = fam_gen.get(f, 0)
    print(f"    {f:<18} genera with informative data: {gs:>4}")

# ---------------------------------------------------------------
# B. AGROECOSYSTEM PROXIMITY CONTINUUM
# ---------------------------------------------------------------
print("\n" + "="*90)
print("B. AGROECOSYSTEM PROXIMITY AS A CONTINUUM")
print("="*90)

from taxlists import CROPS, WEEDS

TIER = {}
for s in CROPS: TIER[s] = "1 crop"
for s in WEEDS: TIER[s] = "2 weed of cultivated land"
# tier 3: congeners of crops (wild relatives) - same genus as a crop, not a crop
crop_genera = {n2g.get(s) for s in CROPS if n2g.get(s)}
# tier 4: same family as a crop; tier 5: everything else
crop_families = {n2f.get(s) for s in CROPS if n2f.get(s)}

def tier(sp):
    if sp in TIER: return TIER[sp]
    g, f = n2g.get(sp), n2f.get(sp)
    if g in crop_genera: return "3 crop wild relative (same genus)"
    if f in crop_families: return "4 same family as a crop"
    return "5 no crop relative"

vh["tier"] = vh.host_sp.map(tier)

def logC(a,b):
    if b<0 or b>a: return -np.inf
    return gammaln(a+1)-gammaln(b+1)-gammaln(a-b+1)
def rarefy(c,m):
    n=c.sum()
    if n<m: return np.nan
    d=logC(n,m); return sum(1-np.exp(logC(n-ni,m)-d) for ni in c)

rows2=[]
for h,g in vh.groupby("host_sp"):
    c=g.species.value_counts().values
    if c.sum()<50: continue
    rows2.append({"host":h,"tier":g.tier.iloc[0],"n":c.sum(),"S":len(c),"r50":rarefy(c,50)})
T=pd.DataFrame(rows2)
print("\n  richness at equal effort (50 records) along the proximity gradient:")
print(f"{'tier':<36}{'hosts':>7}{'median records':>16}{'raw S':>8}{'S at 50':>10}")
for t, g in T.groupby("tier"):
    print(f"{t:<36}{len(g):>7}{g.n.median():>16,.0f}{g.S.median():>8.0f}{g.r50.median():>10.1f}")

# effort by tier across the whole archive
allr = pd.read_csv("plant_all.tsv", sep="\t", low_memory=False)
allr["sp"] = allr.scientific_name.map(lambda s: " ".join(str(s).split()[:2]))
allr = allr[~allr.sp.str.contains(r"sp\.|environmental|metagenome|uncultured",case=False,na=True)]
allr["tier"] = allr.sp.map(tier)
e = allr.groupby("tier").agg(runs=("sp","size"), species=("sp","nunique"))
e["pct_runs"]=100*e.runs/e.runs.sum(); e["runs_per_species"]=e.runs/e.species
print("\n  sequencing effort along the same gradient:")
print(e.round(1).to_string())

T.to_csv("tier_richness.csv", index=False)
print("\nsaved tier_richness.csv")
```
