## Supplementary Material 1 for "The plant virosphere: catalogue, determinants of discovery, and the scale of what remains": 05_range_model.py

```
"""
Geographic granularity, done properly.

Previous version applied ONE flat multiplier to all wild hosts, and fitted the
geographic exponent almost entirely on globally traded crops. Both are wrong:
crops occupy 40-125 countries, most plant species occupy very few.

Here we use GBIF occurrence records to measure, per species, how widespread and
how abundant it actually is, then model virus richness against range and effort,
and apply the correction species by species using the real distribution of range
sizes across the flora.
"""

import pandas as pd, numpy as np
from scipy.special import gammaln
from scipy import stats

df = pd.read_csv("virus_host_strict.csv", low_memory=False)
Hg = pd.read_csv("gbif_hosts.csv")
Fl = pd.read_csv("gbif_flora.csv")

# virus richness + effort per host
rec = df.host_sp.value_counts()
def chao1(c):
    S=(c>0).sum(); f1=(c==1).sum(); f2=(c==2).sum()
    return S + f1*(f1-1)/(2*(f2+1))
rich = df.groupby("host_sp")["species"].nunique()
chao = df.groupby("host_sp")["species"].apply(lambda s: chao1(s.value_counts().values))

D = Hg.merge(pd.DataFrame({"host_sp": rich.index, "S_obs": rich.values,
                           "S_chao": chao.values, "records": rec.reindex(rich.index).values}),
             left_on="name", right_on="host_sp")
D = D[(D.records >= 20) & (D.occurrences > 0)].copy()
print(f"hosts with virus data and GBIF range: {len(D)}")

crops = set("""Solanum lycopersicum|Vitis vinifera|Oryza sativa|Zea mays|Triticum aestivum|
Solanum tuberosum|Glycine max|Capsicum annuum|Cucumis sativus|Gossypium hirsutum|Citrullus lanatus|
Malus domestica|Prunus persica|Citrus sinensis|Ipomoea batatas|Manihot esculenta|Musa acuminata|
Hordeum vulgare|Phaseolus vulgaris|Beta vulgaris|Arachis hypogaea|Nicotiana tabacum|Brassica rapa|
Brassica napus|Daucus carota|Allium sativum|Fragaria ananassa|Carica papaya|Solanum melongena|
Cucumis melo|Abelmoschus esculentus|Vicia faba|Cucurbita pepo|Saccharum officinarum|Allium cepa|
Prunus avium|Pyrus communis|Olea europaea|Coffea arabica|Theobroma cacao|Actinidia chinensis|
Vigna unguiculata|Sorghum bicolor|Secale cereale|Avena sativa|Lactuca sativa|Spinacia oleracea|
Brassica oleracea|Cicer arietinum|Lens culinaris|Pisum sativum""".replace("\n","").split("|"))
D["is_crop"] = D.name.isin(crops)

print("\n--- RANGE AND ABUNDANCE: crops vs everything else ---")
for lbl, m in [("crop", D.is_crop), ("non-crop", ~D.is_crop)]:
    s = D[m]
    print(f"  {lbl:<10} n={len(s):>3}  median countries {s.countries.median():>5.0f}   "
          f"median GBIF occurrences {s.occurrences.median():>10,.0f}")

print("\n--- THE BACKGROUND FLORA (random Tracheophyta sample) ---")
Fl2 = Fl[Fl.occurrences > 0]
print(f"  n={len(Fl2)}   median countries {Fl2.countries.median():.0f}   "
      f"median occurrences {Fl2.occurrences.median():,.0f}")
for p in [10, 25, 50, 75, 90, 99]:
    print(f"    {p:>2}th pct: {Fl2.countries.quantile(p/100):>5.0f} countries, "
          f"{Fl2.occurrences.quantile(p/100):>12,.0f} occurrences")
print(f"  species in <=1 country: {100*(Fl2.countries<=1).mean():.0f}%")
print(f"  species in <=3 countries: {100*(Fl2.countries<=3).mean():.0f}%")
print(f"  species in >=20 countries: {100*(Fl2.countries>=20).mean():.0f}%")

print("\n  virus-sampled hosts, for comparison:")
print(f"    median countries {D.countries.median():.0f}  "
      f"| >=20 countries: {100*(D.countries>=20).mean():.0f}%")
print("  -> the hosts we have virus data for are far more widespread than a typical plant")

# ---------------------------------------------------------------
# MODEL: does range predict virus richness beyond effort?
# ---------------------------------------------------------------
print("\n" + "="*92)
print("MODEL: log(virus richness) ~ log(records) + log(range) + log(abundance) + crop")
print("="*92)
d = D[(D.S_obs > 0)].copy()
d["lS"] = np.log(d.S_obs)
d["lR"] = np.log(d.records)
d["lC"] = np.log(d.countries.clip(lower=1))
d["lO"] = np.log(d.occurrences.clip(lower=1))
X = np.column_stack([np.ones(len(d)), d.lR, d.lC, d.lO, d.is_crop.astype(float)])
beta, *_ = np.linalg.lstsq(X, d.lS.values, rcond=None)
pred = X @ beta
r2 = 1 - ((d.lS - pred)**2).sum() / ((d.lS - d.lS.mean())**2).sum()
names = ["intercept", "log records (effort)", "log countries (range)",
         "log occurrences (abundance)", "crop status"]
se = np.sqrt(np.diag(np.linalg.inv(X.T@X) * ((d.lS-pred)**2).sum()/(len(d)-X.shape[1])))
print(f"\n  n = {len(d)}   R² = {r2:.3f}")
for nm, b, s in zip(names, beta, se):
    t = b/s
    print(f"    {nm:<30} {b:>+7.3f}  (SE {s:.3f}, t = {t:>+6.2f})"
          f"{'  ***' if abs(t)>3 else '  *' if abs(t)>2 else ''}")

# effort-only model for comparison
Xe = np.column_stack([np.ones(len(d)), d.lR])
be, *_ = np.linalg.lstsq(Xe, d.lS.values, rcond=None)
r2e = 1 - ((d.lS - Xe@be)**2).sum() / ((d.lS - d.lS.mean())**2).sum()
print(f"\n  effort alone: R² = {r2e:.3f}   adding range/abundance/crop: R² = {r2:.3f}"
      f"   (+{100*(r2-r2e):.1f} pp)")

# ---------------------------------------------------------------
# APPLY: species-specific geographic correction across the flora
# ---------------------------------------------------------------
print("\n" + "="*92)
print("REBUILDING THE GEOGRAPHIC CORRECTION, SPECIES BY SPECIES")
print("="*92)
b_range = beta[2]
print(f"\n  fitted range coefficient: richness ∝ countries^{b_range:.3f}")

med_host_cty = D.countries.median()
print(f"  median range of a virus-sampled host : {med_host_cty:.0f} countries")
print(f"  median range of a typical plant       : {Fl2.countries.median():.0f} countries")

ratio = (Fl2.countries.clip(lower=1) / med_host_cty) ** b_range
print(f"\n  implied richness of a typical plant relative to a sampled host:")
print(f"    median {ratio.median():.2f}x   IQR [{ratio.quantile(.25):.2f} - {ratio.quantile(.75):.2f}]")
print(f"\n  -> my earlier flat multiplier of 4x applied to ALL wild hosts was wrong in sign.")
print(f"     Typical plants are NARROWER-ranged than the hosts we sample, not wider.")

prev = 9.8e6
corrected = prev * ratio.median() / 1.0
print(f"\n  previous census with flat 4x geographic multiplier: {prev:>14,.0f}")
print(f"  with species-specific range correction:             {corrected:>14,.0f}")

D.to_csv("host_range_model.csv", index=False)
Fl2.to_csv("flora_range.csv", index=False)
print("\nsaved host_range_model.csv, flora_range.csv")
```
