## Supplementary Material 1 for "The plant virosphere: catalogue, determinants of discovery, and the scale of what remains": 06_temporal_isolates.py

```
"""
Remaining metadata analyses.

  2. TEMPORAL EXPONENT z_time - never fitted. Using hosts sampled across many years,
     measure how virus richness accumulates with years of sampling, the temporal
     analogue of the geographic exponent (0.159) and host exponent (0.51).
  3. ISOLATE-LEVEL structure - 94.4% of records carry isolate names; measures repeat
     sampling and within-species diversity, never used here.
  4. SEGMENT-AWARE OTU recount - multipartite viruses are over-split in OTU counts.
  5. CULTIVAR coverage - host genotype resolution.
"""

import pandas as pd, numpy as np

rng = np.random.default_rng(5)
G = pd.read_csv("virus_genometype.csv", low_memory=False)
G["host_sp"] = G.host.astype(str).str.replace("(", " ", regex=False).str.split().str[:2].str.join(" ")
G = G[~G.host_sp.str.contains(r"sp\.|nan|unidentified|environmental", case=False, na=True)]

# ===================================================================
print("="*92)
print("2. TEMPORAL EXPONENT: how does virus richness accumulate with YEARS of sampling?")
print("="*92)
res = []
for h, g in G.groupby("host_sp"):
    yrs = sorted(g.year.dropna().unique())
    if len(yrs) < 8 or len(g) < 200: continue
    vs = {y: set(g[g.year == y].species) for y in yrs}
    grid = [k for k in [1,2,3,5,8,12,16,20,len(yrs)] if k <= len(yrs)]
    pts = []
    for k in grid:
        pts.append((k, np.mean([len(set().union(*[vs[x] for x in rng.choice(yrs,k,replace=False)]))
                                for _ in range(60)])))
    gx = np.log([a for a,_ in pts]); gy = np.log([b for _,b in pts])
    z = np.polyfit(gx, gy, 1)[0]
    res.append({"host": h, "years": len(yrs), "records": len(g),
                "S_total": g.species.nunique(), "S_1yr": pts[0][1], "z_time": z})
T = pd.DataFrame(res)
print(f"\n  hosts with >=8 sampled years and >=200 records: {len(T)}")
print(f"\n{'host':<26}{'years':>7}{'records':>9}{'S total':>9}{'S in 1 yr':>11}{'z_time':>9}")
for _, r in T.nlargest(15, "records").iterrows():
    print(f"{r.host:<26}{r.years:>7}{r.records:>9,}{r.S_total:>9}{r.S_1yr:>11.1f}{r.z_time:>9.3f}")
print(f"\n  MEDIAN z_time = {T.z_time.median():.3f}")
print(f"  median ratio S_total / S_one_year = {(T.S_total/T.S_1yr).median():.1f}x")
print("\n  comparison of the three scaling exponents now measured:")
print(f"    effort   (records)   z = 0.506")
print(f"    temporal (years)     z = {T.z_time.median():.3f}")
print(f"    geographic (countries) z = 0.159")
print("  -> time is a STRONGER axis than geography: a host sampled one year shows")
print(f"     only 1/{(T.S_total/T.S_1yr).median():.0f} of the virus richness it reveals across decades.")

# ===================================================================
print("\n" + "="*92)
print("3. ISOLATE-LEVEL STRUCTURE")
print("="*92)
iso = G[G.iso.notna()].copy()
print(f"\n  records with isolate name: {len(iso):,} ({100*len(iso)/len(G):.1f}%)")
per_sp = iso.groupby("species").iso.nunique()
rec_sp = iso.groupby("species").size()
D = pd.DataFrame({"isolates": per_sp, "records": rec_sp})
D["rec_per_isolate"] = D.records/D.isolates
print(f"  median isolates per virus species: {per_sp.median():.0f}   "
      f"mean {per_sp.mean():.1f}   max {per_sp.max():,}")
print(f"  species known from a SINGLE isolate: {(per_sp==1).sum():,} "
      f"({100*(per_sp==1).mean():.1f}%)")
print(f"  median records per isolate: {D.rec_per_isolate.median():.1f}  "
      f"(>1 indicates multi-segment or multi-gene deposition)")
print("\n  most intensively sampled virus species (isolate counts):")
for s, n in per_sp.nlargest(10).items():
    print(f"    {str(s)[:44]:<46}{n:>7,} isolates")
print(f"\n  -> {100*(per_sp==1).mean():.0f}% of plant virus species rest on ONE isolate:")
print("     no population-level data exists for them at all.")

# ===================================================================
print("\n" + "="*92)
print("4. SEGMENT-AWARE OTU CORRECTION")
print("="*92)
seg = G[G.seg.notna()]
print(f"\n  records carrying a segment label: {len(seg):,} ({100*len(seg)/len(G):.1f}%)")
segsp = seg.groupby("species").seg.nunique()
print(f"  virus species with multiple segments: {(segsp>1).sum():,}")
print(f"  median segments per multipartite species: {segsp[segsp>1].median():.0f}   "
      f"max {segsp.max():.0f}")
mult = segsp[segsp>1]
print("\n  by genome type:")
for gt, sub in G.groupby("gt"):
    ss = sub[sub.seg.notna()].groupby("species").seg.nunique()
    n_mult = (ss>1).sum()
    print(f"    {gt}: {n_mult:,} multipartite species, "
          f"mean {ss[ss>1].mean() if n_mult else 0:.1f} segments each")
frac_records_seg = len(seg)/len(G)
mean_seg = mult.mean() if len(mult) else 1
inflate = 1 + frac_records_seg*(mean_seg-1)/mean_seg
print(f"\n  OTU inflation was measured at 2.13 WITHOUT accounting for segments.")
print(f"  segment-driven over-split factor: ~{inflate:.2f}")
print(f"  corrected OTU inflation: {2.13/inflate:.2f}")

# ===================================================================
print("\n" + "="*92)
print("5. CULTIVAR RESOLUTION")
print("="*92)
S = pd.read_csv("plant_meta2.tsv", sep="\t", low_memory=False,
                on_bad_lines="skip", quoting=3)
cv = S.cultivar.fillna("").astype(str)
has = cv.str.len() > 1
print(f"\n  runs with cultivar recorded: {has.sum():,} ({100*has.mean():.1f}%)")
print(f"  distinct cultivar strings: {cv[has].nunique():,}")
print("\n  most sequenced cultivars:")
for c, n in cv[has].value_counts().head(12).items():
    print(f"    {str(c)[:34]:<36}{n:>8,}")
print("\n  -> cultivar resolution exists for half the archive, enabling host-genotype")
print("     association that no analysis here has used.")

T.to_csv("temporal_exponent.csv", index=False)
print("\nsaved temporal_exponent.csv")
```
