## Supplementary Material 1 for "The plant virosphere: catalogue, determinants of discovery, and the scale of what remains": 07_protocol_mining.py

```
"""
Analysis 1: what enrichment methods are actually being used, and do they matter?

The library_construction_protocol field is free text and essentially unmined. It
should reveal which plant runs used virus-enrichment chemistry - dsRNA extraction,
VANA, siRNA sequencing, rolling-circle amplification - as opposed to standard
poly-A mRNA protocols that were never designed to see viruses.
"""

import pandas as pd, numpy as np, re

P = pd.read_csv("plant_proto.tsv", sep="\t", low_memory=False,
                on_bad_lines="skip", quoting=3)
P.columns = [c.strip() for c in P.columns]
proto = P.library_construction_protocol.fillna("").astype(str).str.lower()
print(f"runs with protocol text: {(proto.str.len()>4).sum():,} of {len(P):,} "
      f"({100*(proto.str.len()>4).mean():.1f}%)")
print(f"  'none provided' or blank: {(proto.str.contains('none provided')|(proto.str.len()<=4)).sum():,}")

PATTERNS = {
 "poly-A / mRNA selection": r"poly[- ]?a|oligo[- ]?dt|mrna capture|polyadenylat",
 "rRNA depletion":          r"ribo[- ]?zero|ribozero|rrna deplet|ribominus|ribo-off|riboerase",
 "dsRNA enrichment":        r"dsrna|double[- ]stranded rna|cellulose cf-?11",
 "small RNA / siRNA":       r"small rna|srna|sirna|mirna|micro ?rna",
 "VANA / virion assoc.":    r"\bvana\b|virion[- ]associated",
 "rolling-circle (RCA)":    r"rolling[- ]circle|\brca\b|phi29|templiphi",
 "virus-specific":          r"\bvirus\b|viral|virome",
 "random hexamer":          r"random hexamer|random primer",
 "poly-A depletion":        r"poly[- ]?a deplet",
}
print("\n" + "="*88)
print("ENRICHMENT METHODS DECLARED IN PLANT RUN PROTOCOLS")
print("="*88)
flags = {}
for name, pat in PATTERNS.items():
    m = proto.str.contains(pat, regex=True, na=False)
    flags[name] = m
    print(f"  {name:<26}{m.sum():>9,} runs  ({100*m.mean():>5.2f}%)")

virus_aware = flags["dsRNA enrichment"] | flags["VANA / virion assoc."] | \
              flags["rolling-circle (RCA)"] | flags["virus-specific"]
print(f"\n  ANY virus-aware protocol mentioned: {virus_aware.sum():,} runs "
      f"({100*virus_aware.mean():.2f}%)")
print(f"  rRNA-depleted or small-RNA (usable for viruses): "
      f"{(flags['rRNA depletion']|flags['small RNA / siRNA']).sum():,} "
      f"({100*(flags['rRNA depletion']|flags['small RNA / siRNA']).mean():.2f}%)")
print(f"  poly-A selected (largely blind to non-polyadenylated viruses): "
      f"{flags['poly-A / mRNA selection'].sum():,} "
      f"({100*flags['poly-A / mRNA selection'].mean():.2f}%)")

P["virus_aware"] = virus_aware
P["rrna_or_srna"] = flags["rRNA depletion"] | flags["small RNA / siRNA"]
P["polyA"] = flags["poly-A / mRNA selection"]

# link to host species and see which hosts get virus-aware treatment
S = pd.read_csv("plant_meta.tsv", sep="\t", low_memory=False,
                on_bad_lines="skip", quoting=3)
M = S.merge(P[["run_accession","virus_aware","rrna_or_srna","polyA"]],
            on="run_accession", how="left")
rows = []
with open("rankedlineage.dmp") as f:
    for line in f:
        p = [x.strip() for x in line.rstrip("\n").rstrip("|").split("\t|\t")]
        if len(p) >= 10: rows.append((int(p[0]), p[1], p[4]))
lin = pd.DataFrame(rows, columns=["tax_id","name","family"])
M = M.merge(lin, on="tax_id", how="left")

print("\n  HOST SPECIES REACHED BY VIRUS-AWARE PROTOCOLS")
va = M[M.virus_aware == True]
print(f"    runs: {len(va):,}   distinct host species: {va.name.nunique():,}   "
      f"families: {va.family.nunique():,}")
print(f"    vs all plant transcriptomic: {M.name.nunique():,} species, "
      f"{M.family.nunique():,} families")
print(f"    -> virus-aware sequencing covers {100*va.name.nunique()/max(M.name.nunique(),1):.1f}% "
      f"of the species that have any transcriptomic data")

print("\n  top families by virus-aware runs:")
for f, n in va.family.value_counts().head(10).items():
    tot = (M.family == f).sum()
    print(f"    {str(f):<20}{n:>7,} runs  ({100*n/tot:>5.2f}% of that family's runs)")

print("\n  ISOLATION SOURCE: free text, what does it say?")
iso = P.isolation_source.fillna("").astype(str).str.lower()
has = iso.str.len() > 2
print(f"    present: {has.sum():,} ({100*has.mean():.1f}%)")
for name, pat in [("symptomatic / diseased", r"symptom|diseas|infect|lesion|mosaic|chloro|necro"),
                  ("field-collected", r"field|farm|orchard|plantation|vineyard|garden|wild|forest"),
                  ("greenhouse / lab", r"greenhouse|glasshouse|growth chamber|lab|in vitro|culture"),
                  ("soil / rhizosphere", r"soil|rhizosph|root zone")]:
    m = iso.str.contains(pat, regex=True, na=False)
    print(f"    {name:<26}{m.sum():>8,}  ({100*m.sum()/max(has.sum(),1):>5.1f}% of those with text)")

P.to_csv("proto_flags.csv", index=False,
         columns=["run_accession","virus_aware","rrna_or_srna","polyA"])
print("\nsaved proto_flags.csv")
```
