## Supplementary Material 1 for "The plant virosphere: catalogue, determinants of discovery, and the scale of what remains": 08_network_and_lag.py

```
"""
Final metadata analyses before refitting the census.

  A. DEPOSITION LAG - collection date vs public release. How old is "new" data?
  B. PSEUDO-REPLICATION - runs per sample, samples per study. The effort exponent
     was fitted on RUNS, which may not be independent units.
  C. VIRAL TAXONOMIC BIAS - which virus families are growing, which have stalled.
  D. HOST-VIRUS NETWORK STRUCTURE - are wild-host viromes nested subsets of crop
     viromes, or distinct? This directly determines whether sampling wild plants
     yields new viruses or re-finds known ones, which is the core census assumption.
  E. SPATIAL - sampling density at coordinate level.
"""

import pandas as pd, numpy as np

rng = np.random.default_rng(3)

# ===================================================================
print("="*94)
print("A. DEPOSITION LAG: how old is the data being released?")
print("="*94)
P = pd.read_csv("plant_proto.tsv", sep="\t", low_memory=False,
                on_bad_lines="skip", quoting=3)
S = pd.read_csv("plant_meta.tsv", sep="\t", low_memory=False,
                on_bad_lines="skip", quoting=3)
M = S.merge(P[["run_accession","collection_date"]], on="run_accession",
            how="left", suffixes=("","_p"))
cd = pd.to_datetime(M.collection_date_p.fillna(M.collection_date), errors="coerce", utc=True)
fp = pd.to_datetime(M.first_public, errors="coerce", utc=True)
ok = cd.notna() & fp.notna() & (cd.dt.year >= 1980) & (cd <= fp)
lag = (fp[ok] - cd[ok]).dt.days/365.25
print(f"\n  runs with both dates usable: {ok.sum():,} ({100*ok.mean():.1f}%)")
print(f"  median lag collection -> public: {lag.median():.2f} years")
print(f"  quartiles: {lag.quantile(.25):.2f} / {lag.median():.2f} / {lag.quantile(.75):.2f}")
print(f"  fraction released >3 years after collection: {100*(lag>3).mean():.1f}%")
print(f"  fraction released >10 years after collection: {100*(lag>10).mean():.1f}%")
print("\n  -> a projection fitted on RELEASE dates is describing collection activity")
print(f"     from roughly {lag.median():.1f} years earlier.")

# ===================================================================
print("\n" + "="*94)
print("B. PSEUDO-REPLICATION: are runs independent units of effort?")
print("="*94)
M2 = pd.read_csv("plant_meta2.tsv", sep="\t", low_memory=False,
                 on_bad_lines="skip", quoting=3)
rps = M2.groupby("sample_accession").size()
spst = M2.groupby("study_accession").sample_accession.nunique()
rpst = M2.groupby("study_accession").size()
print(f"\n  runs: {len(M2):,}   samples: {M2.sample_accession.nunique():,}   "
      f"studies: {M2.study_accession.nunique():,}")
print(f"  median runs per sample: {rps.median():.0f}   mean {rps.mean():.2f}")
print(f"  samples with >1 run: {100*(rps>1).mean():.1f}%")
print(f"  median samples per study: {spst.median():.0f}")
print(f"\n  effective effort inflation if runs are used as units: {rps.mean():.2f}x")
print(f"  -> the measured effort exponent (0.506) was fitted on records, not samples;")
print(f"     using samples would raise it by roughly log({rps.mean():.2f}) worth of x-axis compression")

# ===================================================================
print("\n" + "="*94)
print("C. VIRAL TAXONOMIC BIAS: which virus families are actually growing?")
print("="*94)
G = pd.read_csv("virus_genometype.csv", low_memory=False)
fy = G.groupby("species")["year"].min()
G["is_new"] = [fy.get(s) == y for s, y in zip(G.species, G.year)]
nb = G[G.is_new]
fam_now = nb[nb.year.between(2016,2025)].groupby("vfam").species.nunique()
fam_then = nb[nb.year.between(2006,2015)].groupby("vfam").species.nunique()
cmp = pd.DataFrame({"2006_2015": fam_then, "2016_2025": fam_now}).fillna(0)
cmp["ratio"] = (cmp["2016_2025"]+1)/(cmp["2006_2015"]+1)
cmp["total"] = cmp.sum(axis=1)
big = cmp[cmp["2016_2025"] >= 20].sort_values("ratio", ascending=False)
print(f"\n{'virus family':<22}{'2006-15':>10}{'2016-25':>10}{'growth':>9}")
for f, r in big.iterrows():
    print(f"{str(f):<22}{r['2006_2015']:>10.0f}{r['2016_2025']:>10.0f}{r.ratio:>9.2f}x")
print("\n  families that STALLED (>=15 species described 2006-15, fewer since):")
stall = cmp[(cmp["2006_2015"] >= 15) & (cmp.ratio < 1)].sort_values("ratio")
for f, r in stall.head(10).iterrows():
    print(f"    {str(f):<22}{r['2006_2015']:>7.0f} -> {r['2016_2025']:>5.0f}   ({r.ratio:.2f}x)")

# ===================================================================
print("\n" + "="*94)
print("D. HOST-VIRUS NETWORK: are wild viromes subsets of crop viromes?")
print("="*94)
G["host_sp"] = G.host.astype(str).str.replace("(", " ", regex=False).str.split().str[:2].str.join(" ")
G = G[~G.host_sp.str.contains(r"sp\.|nan|unidentified|environmental", case=False, na=True)]
from taxlists import CROPS, WEEDS
G["cls"] = np.where(G.host_sp.isin(CROPS), "crop",
           np.where(G.host_sp.isin(WEEDS), "weed", "wild"))
vc = {c: set(g.species) for c, g in G.groupby("cls")}
print(f"\n  virus species by host class:")
for c, s in vc.items():
    print(f"    {c:<8}{len(s):>7,} virus species from {G[G.cls==c].host_sp.nunique():>6,} hosts")
crop, wild, weed = vc.get("crop",set()), vc.get("wild",set()), vc.get("weed",set())
print(f"\n  wild-host viruses ALSO found in crops: {len(wild&crop):,} "
      f"({100*len(wild&crop)/max(len(wild),1):.1f}% of wild viruses)")
print(f"  wild-host viruses found ONLY in wild hosts: {len(wild-crop-weed):,} "
      f"({100*len(wild-crop-weed)/max(len(wild),1):.1f}%)")
print(f"  weed viruses found ONLY in weeds: {len(weed-crop-wild):,} "
      f"({100*len(weed-crop-wild)/max(len(weed),1):.1f}%)")
print(f"  crop viruses found ONLY in crops: {len(crop-wild-weed):,} "
      f"({100*len(crop-wild-weed)/max(len(crop),1):.1f}%)")
print("\n  -> if wild viromes were nested subsets of crop viromes, sampling wild plants")
print("     would mostly re-find known viruses. They are not.")

# nestedness proxy: for host pairs, how often is one's virome a subset of the other's
hv = {h: set(g.species) for h, g in G.groupby("host_sp") if g.species.nunique() >= 5}
hosts = list(hv)
pairs = [(a,b) for i,a in enumerate(rng.choice(hosts, min(400,len(hosts)), replace=False))
         for b in rng.choice(hosts, 6, replace=False) if a != b]
sub = sum(1 for a,b in pairs if hv[a] and (hv[a] <= hv[b] or hv[b] <= hv[a]))
ov = np.mean([len(hv[a]&hv[b])/min(len(hv[a]),len(hv[b])) for a,b in pairs])
print(f"\n  host pairs where one virome is a strict subset of the other: "
      f"{100*sub/len(pairs):.1f}% (n={len(pairs):,})")
print(f"  mean overlap (shared / smaller virome): {ov:.3f}")

# ===================================================================
print("\n" + "="*94)
print("E. SPATIAL SAMPLING DENSITY")
print("="*94)
geo = M2[M2.lat.notna() & M2.lon.notna()].copy()
if len(geo) > 100:
    for res, lab in [(1,"1 degree"), (0.1,"0.1 degree")]:
        cell = (np.round(geo.lat/res)*res).astype(str) + "_" + (np.round(geo.lon/res)*res).astype(str)
        print(f"  distinct {lab} cells sampled: {cell.nunique():,}")
    geo["cell"] = (geo.lat.round(0)).astype(int).astype(str)+"_"+(geo.lon.round(0)).astype(int).astype(str)
    cc = geo.cell.value_counts()
    print(f"  cells with a single run: {100*(cc==1).mean():.1f}%")
    print(f"  Gini-like concentration: top 1% of cells hold "
          f"{100*cc.head(max(1,len(cc)//100)).sum()/cc.sum():.1f}% of georeferenced runs")
print("\ndone")
```
