## Supplementary Material 1 for "The plant virosphere: catalogue, determinants of discovery, and the scale of what remains": 09_provenance_audit.py

```
"""
Submitter versus sample origin, applied to every country-level result.

The DNA map inverted when recomputed on sample origin. Any other country-level
claim built on submitter country is suspect and needs the same treatment.
"""

import pandas as pd, numpy as np, re, pycountry
src = open("map_data.py").read()
exec(src.split("# ---------- harmonisation helpers ----------")[1].split("# ---------- layer 1")[0])

G = pd.read_csv("gb_full.csv", low_memory=False)
strict = set(pd.read_csv("strict_acc.csv").id)
G = G[G.id.isin(strict)].copy()
G["year"] = pd.to_datetime(G.d, errors="coerce", format="mixed", utc=True).dt.year
G["sub3"] = G.subctry.map(to_iso3)
G["org3"] = G.ctry.map(to_iso3)
G["host_sp"] = G.host.astype(str).str.replace("(", " ", regex=False).str.split().str[:2].str.join(" ")
from taxlists import CROPS
G["is_crop"] = G.host_sp.isin(CROPS)

def name(i3):
    try: return pycountry.countries.get(alpha_3=i3).name
    except Exception: return i3

print("="*94)
print("COVERAGE OF THE TWO FIELDS")
print("="*94)
print(f"  records with submitter country : {G.sub3.notna().sum():,} "
      f"({100*G.sub3.notna().mean():.1f}%)   {G.sub3.nunique()} countries")
print(f"  records with sample origin     : {G.org3.notna().sum():,} "
      f"({100*G.org3.notna().mean():.1f}%)   {G.org3.nunique()} countries")
both = G[G.sub3.notna() & G.org3.notna()]
print(f"  records with both              : {len(both):,}, "
      f"agreeing in {100*(both.sub3 == both.org3).mean():.1f}%")

print("\n" + "="*94)
print("1. WHO DESCRIBES PLANT VIRUSES — submitter vs origin")
print("="*94)
a = G.sub3.value_counts(normalize=True).mul(100)
b = G.org3.value_counts(normalize=True).mul(100)
J = pd.DataFrame({"as_submitter": a, "as_origin": b}).fillna(0)
J["delta"] = J.as_origin - J.as_submitter
J["name"] = [name(i) for i in J.index]
print(f"\n{'country':<26}{'% as submitter':>16}{'% as origin':>14}{"delta":>9}")
for i, r in J.nlargest(12, "as_origin").iterrows():
    print(f"{r['name'][:25]:<26}{r.as_submitter:>15.1f}%{r.as_origin:>13.1f}%{r.delta:>+9.1f}")
print("\n  countries that contribute far more material than they submit:")
for i, r in J.nlargest(8, "delta").iterrows():
    print(f"    {r['name'][:30]:<32}submits {r.as_submitter:>5.2f}%   supplies {r.as_origin:>5.2f}%"
          f"   ({r.delta:+.2f})")
print("\n  countries that submit far more than they supply:")
for i, r in J.nsmallest(8, "delta").iterrows():
    print(f"    {r['name'][:30]:<32}submits {r.as_submitter:>5.2f}%   supplies {r.as_origin:>5.2f}%"
          f"   ({r.delta:+.2f})")

print("\n" + "="*94)
print("2. HOST BREADTH AND CROP FOCUS — recomputed on sample origin")
print("="*94)
for lab, col in [("SUBMITTER", "sub3"), ("SAMPLE ORIGIN", "org3")]:
    d = G.dropna(subset=[col])
    agg = d.groupby(col).agg(records=("id","size"), hosts=("host_sp","nunique"),
                             crop=("is_crop","mean"))
    agg = agg[agg.records >= 1500]
    agg["name"] = [name(i) for i in agg.index]
    print(f"\n  {lab} (countries with >=1,500 records)")
    print(f"  {'country':<24}{'records':>9}{'hosts':>8}{'% crop':>9}")
    for i, r in agg.nsmallest(8, "crop").iterrows():
        print(f"  {r['name'][:23]:<24}{r.records:>9,}{r.hosts:>8,}{100*r.crop:>8.1f}%")

print("\n" + "="*94)
print("3. DOES THE 'INDIA SAMPLES THE MOST NON-CROP HOSTS' CLAIM SURVIVE?")
print("="*94)
for lab, col in [("submitter", "sub3"), ("origin", "org3")]:
    d = G.dropna(subset=[col])
    agg = d.groupby(col).agg(records=("id","size"), hosts=("host_sp","nunique"),
                             crop=("is_crop","mean"))
    agg = agg[agg.records >= 1500]
    top = agg.nlargest(3, "hosts")
    print(f"  by {lab:<10} most host-diverse: " +
          ", ".join(f"{name(i)} ({int(r.hosts)} hosts, {100*r.crop:.0f}% crop)"
                    for i, r in top.iterrows()))

print("\n" + "="*94)
print("4. EXTRACTION INTENSITY: share of a country's material submitted abroad")
print("="*94)
d = both.copy()
d["exported"] = d.sub3 != d.org3
ex = d.groupby("org3").agg(records=("id","size"), exported=("exported","mean"))
ex = ex[ex.records >= 300]
ex["name"] = [name(i) for i in ex.index]
print(f"\n  {'country of origin':<28}{'records':>9}{'% submitted abroad':>21}")
for i, r in ex.nlargest(14, "exported").iterrows():
    print(f"  {r['name'][:27]:<28}{r.records:>9,}{100*r.exported:>20.1f}%")
print(f"\n  countries retaining their own material:")
for i, r in ex.nsmallest(6, "exported").iterrows():
    print(f"    {r['name'][:27]:<28}{100*r.exported:>6.1f}% submitted abroad")

ex.to_csv("extraction_intensity.csv")
J.to_csv("submitter_vs_origin.csv")
print("\nsaved extraction_intensity.csv, submitter_vs_origin.csv")
```
