## Supplementary Material 1 for "The plant virosphere: catalogue, determinants of discovery, and the scale of what remains": 10_discovery_series.py

```
"""
Projection on the DISCOVERY series (includes unclassified viruses), which is free of
the ICTV ratification lag that depresses recent years in the ratified series.
"""

import pandas as pd, numpy as np
from scipy.optimize import curve_fit

d = pd.read_csv("vh_dates.csv", low_memory=False)
d = d[d.species.notna() & d.d.notna()]
def binom(s):
    p = str(s).replace("(", " ").split()
    return " ".join(p[:2]) if len(p) >= 2 else str(s)
d["host_sp"] = d.host.map(binom)
d = d[~d.host_sp.str.contains(r"sp\.|nan|unidentified|environmental|hybrid", case=False, na=True)]
algae = ["Chlorella","Micromonas","Ostreococcus","Bathycoccus","Phaeocystis","Emiliania",
         "Chaetoceros","Symbiodinium","Ectocarpus","Dunaliella","Chlamydomonas","Volvox",
         "Haematococcus","Acutodesmus","Tetraselmis"]
d = d[~d.host_sp.str.split().str[0].isin(algae)]
d["year"] = pd.to_datetime(d.d, errors="coerce", format="mixed", utc=True).dt.year

vmr = pd.read_excel("vmr.xlsx", sheet_name="VMR MSL41")
ip = vmr["Host source"].astype(str).str.lower().str.contains("plant")
psp = set(vmr.loc[ip,"Species"].dropna().astype(str))
pgen = set(vmr.loc[ip,"Genus"].dropna().astype(str))
pfam = set(vmr.loc[ip,"Family"].dropna().astype(str))
d = d[d.species.isin(psp) | d.genus.isin(pgen) | d.family.isin(pfam)]
d = d[d.year.between(1980, 2025)]
print(f"discovery series: {len(d):,} records, {d.species.nunique():,} virus species")

first = d.groupby("species")["year"].min()
years = np.arange(1990, 2026)
new = first.value_counts().reindex(years, fill_value=0).sort_index()
cum = new.cumsum() + (first < 1990).sum()
now = cum.values[-1]
print(f"cumulative described by end-2025: {now:,}")

print("\n--- DISCOVERY RATE, DECADE BY DECADE ---")
for lo, hi in [(1990,1999),(2000,2009),(2010,2019),(2020,2025)]:
    m = (years >= lo) & (years <= hi)
    print(f"  {lo}-{hi}: {new[m].mean():>6.0f} new species/yr   "
          f"decade doubling: {'yes' if new[m].mean()>0 else ''}")
r10 = new[(years>=2016)&(years<=2025)].mean()
r00 = new[(years>=2006)&(years<=2015)].mean()
r90 = new[(years>=1996)&(years<=2005)].mean()
print(f"\n  1996-2005 mean: {r90:.0f}/yr")
print(f"  2006-2015 mean: {r00:.0f}/yr   ({r00/r90:.2f}x previous decade)")
print(f"  2016-2025 mean: {r10:.0f}/yr   ({r10/r00:.2f}x previous decade)")

t = years - 1990
Y = cum.values.astype(float)

def expo(t,a,b): return a*np.exp(b*t)
def linear(t,a,b): return a+b*t
def quad(t,a,b,c): return a+b*t+c*t**2
def cubic(t,a,b,c,e): return a+b*t+c*t**2+e*t**3
def power(t,a,b): return a*(t+1)**b
def logistic(t,K,b,t0): return K/(1+np.exp(-b*(t-t0)))

fits = {}
for nm, fn, p0 in [("exponential",expo,[200,0.09]),("linear",linear,[200,90]),
                   ("quadratic",quad,[200,20,2]),("cubic",cubic,[200,20,1,0.05]),
                   ("power law",power,[10,1.6]),("logistic",logistic,[9000,0.14,40])]:
    try:
        p,cv = curve_fit(fn,t,Y,p0=p0,maxfev=400000)
        res = Y-fn(t,*p); rss=(res**2).sum(); n=len(Y); k=len(p)
        fits[nm]={"p":p,"cov":cv,"fn":fn,"rss":rss,
                  "aic":n*np.log(rss/n)+2*k+2*k*(k+1)/max(n-k-1,1),
                  "r2":1-rss/((Y-Y.mean())**2).sum()}
    except Exception: pass

t36 = 2036-1990
print("\n" + "="*80)
print("MODEL COMPETITION on the discovery series (1990-2025)")
print("="*80)
print(f"{'model':<14}{'R²':>9}{'AICc':>10}{'ΔAICc':>9}{'2036':>10}{'fold':>8}")
best = min(fits, key=lambda k: fits[k]["aic"])
for nm in sorted(fits, key=lambda k: fits[k]["aic"]):
    f = fits[nm]; pr = f["fn"](t36,*f["p"])
    print(f"{nm:<14}{f['r2']:>9.4f}{f['aic']:>10.1f}{f['aic']-fits[best]['aic']:>9.1f}"
          f"{pr:>10,.0f}{pr/now:>8.2f}x")

# Akaike weights -> model-averaged projection
dl = np.array([fits[n]["aic"]-fits[best]["aic"] for n in fits])
w = np.exp(-dl/2); w /= w.sum()
print(f"\n  Akaike weights: " + "  ".join(f"{n}={ww:.3f}" for n,ww in zip(fits,w)))

rng = np.random.default_rng(11)
samples = []
for (nm,f),ww in zip(fits.items(), w):
    k = max(int(40000*ww), 200)
    try:
        dr = rng.multivariate_normal(f["p"], f["cov"], k)
    except Exception:
        dr = np.tile(f["p"], (k,1))
    v = np.array([f["fn"](t36,*pp) for pp in dr])
    samples.append(v[np.isfinite(v)])
S = np.concatenate(samples)
S = S[(S > now) & (S < 1e7)]
p5,p50,p95 = np.percentile(S,[5,50,95])
print(f"\n  MODEL-AVERAGED PROJECTION to 2036")
print(f"    described now (end-2025): {now:,}")
print(f"    projected 2036: median {p50:,.0f}   90% CI [{p5:,.0f} - {p95:,.0f}]")
print(f"    FOLD INCREASE: median {p50/now:.2f}x   90% CI [{p5/now:.2f} - {p95/now:.2f}]")

# what fraction of the census
C = np.load("C_v22.npy")
Cs = rng.choice(C, len(S))
print(f"\n    % of census described now : {100*now/np.median(C):.2f}%")
frac = 100*S/rng.choice(C,len(S))
print(f"    % of census described 2036: median {np.median(frac):.2f}%  "
      f"90% CI [{np.percentile(frac,5):.2f} - {np.percentile(frac,95):.2f}]")

# backcast validation: fit to 1990-2015, predict 2025
print("\n  BACKCAST VALIDATION (fit 1990-2015, predict 2025)")
m = years <= 2015
obs25 = cum.values[-1]
for nm,f in fits.items():
    try:
        p,_ = curve_fit(f["fn"], t[m], Y[m], p0=f["p"], maxfev=200000)
        pred = f["fn"](2025-1990, *p)
        print(f"    {nm:<14} predicted {pred:>8,.0f}   observed {obs25:,}   "
              f"error {100*(pred-obs25)/obs25:>+7.1f}%")
    except Exception: pass

pd.DataFrame({"year":years,"new":new.values,"cum":cum.values}).to_csv("discovery_loose.csv",index=False)
np.save("proj2036.npy", S)
```
