## Supplementary Material 1 for "The plant virosphere: catalogue, determinants of discovery, and the scale of what remains": 11_discovery_vs_ictv.py

```
"""
Two processes, two projections.

  DISCOVERY (in silico -> GenBank): automated, unbounded by human throughput.
     Unit: 90% identity OTU, derived from the measured inflation law applied to
     real per-species sequence accumulation.
  RATIFICATION (ICTV): committee proposals and votes. Unit: ratified species.
     Measured directly from 12 archived Master Species Lists, 2015-2025.
"""

import pandas as pd, numpy as np
from scipy.optimize import curve_fit

rng = np.random.default_rng(19)

def cubic(t,a,b,c,e): return a+b*t+c*t**2+e*t**3
def quad(t,a,b,c): return a+b*t+c*t**2
def power(t,a,b): return a*(t+1)**b
def expo(t,a,b): return a*np.exp(b*t)
def linear(t,a,b): return a+b*t
def logistic(t,K,b,t0): return K/(1+np.exp(-b*(t-t0)))

MODELS = [("cubic",cubic,[100,20,1,.05]), ("quadratic",quad,[100,20,1]),
          ("power law",power,[10,1.6]), ("exponential",expo,[100,.1]),
          ("linear",linear,[100,80]), ("logistic",logistic,[20000,.15,40])]

def compete(t, Y, t_target, label, backcast_cut=None):
    fits = {}
    for nm, fn, p0 in MODELS:
        try:
            p, cv = curve_fit(fn, t, Y, p0=p0, maxfev=400000)
            rss = ((Y-fn(t,*p))**2).sum(); n=len(Y); k=len(p)
            fits[nm] = {"p":p,"cov":cv,"fn":fn,
                        "aic": n*np.log(rss/n)+2*k+2*k*(k+1)/max(n-k-1,1),
                        "r2": 1-rss/((Y-Y.mean())**2).sum()}
        except Exception: pass
    best = min(fits, key=lambda k: fits[k]["aic"])
    now = Y[-1]
    print(f"\n{'='*78}\n{label}\n{'='*78}")
    print(f"{'model':<13}{'R²':>9}{'ΔAICc':>9}{'target':>12}{'fold':>8}{'backcast':>11}")
    for nm in sorted(fits, key=lambda k: fits[k]["aic"]):
        f = fits[nm]; pr = f["fn"](t_target,*f["p"])
        bc = ""
        if backcast_cut is not None:
            m = t <= backcast_cut
            try:
                p2,_ = curve_fit(f["fn"], t[m], Y[m], p0=f["p"], maxfev=200000)
                pv = f["fn"](t[-1], *p2)
                bc = f"{100*(pv-now)/now:+.0f}%"
            except Exception: bc = "n/a"
        print(f"{nm:<13}{f['r2']:>9.4f}{f['aic']-fits[best]['aic']:>9.1f}"
              f"{pr:>12,.0f}{pr/now:>8.2f}x{bc:>11}")
    dl = np.array([fits[n]["aic"]-fits[best]["aic"] for n in fits])
    w = np.exp(-dl/2); w /= w.sum()
    S = []
    for (nm,f),ww in zip(fits.items(), w):
        k = max(int(30000*ww), 100)
        try: dr = rng.multivariate_normal(f["p"], f["cov"], k)
        except Exception: dr = np.tile(f["p"],(k,1))
        v = np.array([f["fn"](t_target,*pp) for pp in dr])
        S.append(v[np.isfinite(v)])
    S = np.concatenate(S); S = S[(S>now)&(S<1e8)]
    p5,p50,p95 = np.percentile(S,[5,50,95])
    print(f"\n  now: {now:,.0f}")
    print(f"  model-averaged 2036: {p50:,.0f}  90% CI [{p5:,.0f} - {p95:,.0f}]")
    print(f"  FOLD: {p50/now:.2f}x  90% CI [{p5/now:.2f} - {p95/now:.2f}]")
    return S, now

# ---------------- DISCOVERY (OTUs) ----------------
T = pd.read_csv("otu_curve.csv")
t = T.year.values - 1990
S_otu, now_otu = compete(t, T.otus.values, 2036-1990,
                         "PROCESS 1 - IN-SILICO DISCOVERY (90% OTUs, 1990-2025)",
                         backcast_cut=2015-1990)

# ---------------- RATIFICATION (ICTV species) ----------------
I = pd.read_csv("ictv_history.csv").drop_duplicates("year", keep="last").sort_values("year")
ti = I.year.values - 2015
S_ictv, now_ictv = compete(ti.astype(float), I.plant.values.astype(float), 2036-2015,
                           "PROCESS 2 - ICTV RATIFICATION (plant virus species, 2015-2025)",
                           backcast_cut=2022-2015)

print(f"\n{'='*78}\nTHE TWO PROCESSES COMPARED\n{'='*78}")
print(f"  ICTV ratified plant species, 2015 -> 2025: {I.plant.iloc[0]:,} -> {I.plant.iloc[-1]:,}"
      f"  ({I.plant.iloc[-1]/I.plant.iloc[0]:.2f}x in a decade)")
print(f"  mean new ratified plant species/yr 2016-2025: {I.new_plant[1:].mean():.0f}")
print(f"  90% OTUs discovered, 2015 -> 2025: {T[T.year==2015].otus.iloc[0]:,.0f} -> "
      f"{now_otu:,.0f}  ({now_otu/T[T.year==2015].otus.iloc[0]:.2f}x in a decade)")
print()
print(f"  ratio OTUs : ratified species, 2015: "
      f"{T[T.year==2015].otus.iloc[0]/I.plant.iloc[0]:.2f}")
print(f"  ratio OTUs : ratified species, 2025: {now_otu/I.plant.iloc[-1]:.2f}")
print("  -> the gap between what is found and what is formally named is WIDENING"
      if now_otu/I.plant.iloc[-1] > T[T.year==2015].otus.iloc[0]/I.plant.iloc[0]
      else "  -> ratification is keeping pace")

C = np.load("C_v22.npy")
print(f"\n  census (species units): {np.median(C):,.0f}")
print(f"  ICTV ratified 2036 as % of census: "
      f"{100*np.median(S_ictv)/np.median(C):.1f}%")
np.save("S_otu.npy", S_otu); np.save("S_ictv.npy", S_ictv)
```
