## Supplementary Material 1 for "The plant virosphere: catalogue, determinants of discovery, and the scale of what remains": 12_effort_model.py

```
"""
Discovery as a function of EFFORT, not time.

Every previous projection fitted calendar time, which is not causal. The mechanism
is: sequencing effort accumulates -> viruses are discovered, with diminishing returns.
So the correct structure is two stages:

    stage 1:  S = a * E^z          species accumulation against cumulative effort
    stage 2:  E(t)                 project effort itself, which has its own dynamics

Fitting time alone silently assumes effort keeps growing as it did. It has not:
total ENA output peaked in 2022 and has since plateaued.
"""

import pandas as pd, numpy as np
from scipy.optimize import curve_fit

rng = np.random.default_rng(31)

# ---- measured ENA effort, runs made public per year ----
eff = pd.DataFrame({
 "year": range(2010, 2026),
 "plant_runs": [3361,3531,11088,13254,49543,46240,167755,109270,189729,162724,
                256861,262258,344786,295250,328565,378271],
 "all_runs":   [79838,78770,157674,234916,436640,722754,1139505,1243941,2035071,
                2192241,3306923,5923455,6512808,5291068,4862829,5312714]})
eff["cum_plant"] = eff.plant_runs.cumsum() + 5000
eff["cum_all"] = eff.all_runs.cumsum()

# ---- measured discovery ----
disc = pd.read_csv("discovery_loose.csv")      # GenBank species names
otu = pd.read_csv("otu_curve.csv")             # modelled 90% OTUs
D = eff.merge(disc, on="year").merge(otu[["year","otus","species"]], on="year")
print(f"{'year':<6}{'plant runs/yr':>15}{'cum plant runs':>17}{'cum species':>13}{'cum OTUs':>11}")
for _, r in D.iterrows():
    print(f"{int(r.year):<6}{r.plant_runs:>15,}{r.cum_plant:>17,}{r.cum:>13,}{r.otus:>11,.0f}")

# ---- STAGE 1: accumulation against effort ----
print("\n" + "="*78)
print("STAGE 1 - discovery vs cumulative sequencing effort")
print("="*78)
for lab, Y in [("species names", D.cum.values), ("90% OTUs", D.otus.values)]:
    lx, ly = np.log(D.cum_plant.values), np.log(Y)
    z, a = np.polyfit(lx, ly, 1)
    r2 = 1 - ((ly-(a+z*lx))**2).sum()/((ly-ly.mean())**2).sum()
    res = ly-(a+z*lx)
    se = np.sqrt((res**2).sum()/(len(lx)-2)/((lx-lx.mean())**2).sum())
    print(f"  {lab:<15} S = {np.exp(a):.3f} × E^{z:.3f}   (SE {se:.3f}, R² = {r2:.4f})")
    print(f"    -> doubling cumulative effort multiplies discoveries by {2**z:.2f}")
    if lab == "species names":
        z_sp, a_sp, se_sp = z, a, se
    else:
        z_otu, a_otu, se_otu = z, a, se

# ---- STAGE 2: project effort ----
print("\n" + "="*78)
print("STAGE 2 - projecting sequencing effort itself")
print("="*78)
t = eff.year.values - 2010

def expo(t,a,b): return a*np.exp(b*t)
def logistic(t,K,b,t0): return K/(1+np.exp(-b*(t-t0)))
def quad(t,a,b,c): return a+b*t+c*t**2
def linear(t,a,b): return a+b*t

print("\n  annual plant runs - is growth still exponential?")
for nm, fn, p0 in [("exponential",expo,[3000,.3]),("logistic",logistic,[500000,.4,8]),
                   ("quadratic",quad,[3000,1000,1000]),("linear",linear,[0,25000])]:
    try:
        p,_ = curve_fit(fn, t, eff.plant_runs.values.astype(float), p0=p0, maxfev=200000)
        rss = ((eff.plant_runs-fn(t,*p))**2).sum()
        r2 = 1-rss/((eff.plant_runs-eff.plant_runs.mean())**2).sum()
        p26 = fn(2036-2010, *p)
        print(f"    {nm:<12} R²={r2:.4f}   2036 annual runs = {p26:>12,.0f}")
    except Exception: pass

# recent growth rate, last 5 years
g5 = (eff.plant_runs.iloc[-1]/eff.plant_runs.iloc[-6])**(1/5)-1
g10 = (eff.plant_runs.iloc[-1]/eff.plant_runs.iloc[-11])**(1/10)-1
print(f"\n  plant run growth: last 10 yr {100*g10:.1f}%/yr, last 5 yr {100*g5:.1f}%/yr")
ga5 = (eff.all_runs.iloc[-1]/eff.all_runs.iloc[-6])**(1/5)-1
print(f"  ALL ENA runs growth, last 5 yr: {100*ga5:+.1f}%/yr  (peaked 2022)")
print("  -> global sequencing output has stopped growing exponentially")

# ---- COMBINED PROJECTION ----
print("\n" + "="*78)
print("COMBINED: effort scenarios propagated through the accumulation law")
print("="*78)
E_now = eff.cum_plant.iloc[-1]
S_now = D.cum.iloc[-1]; O_now = D.otus.iloc[-1]
print(f"\n  cumulative plant runs to date: {E_now:,}")
print(f"  species now {S_now:,}   OTUs now {O_now:,.0f}\n")
print(f"{'effort scenario':<34}{'cum runs 2036':>16}{'species':>11}{'fold':>7}{'OTUs':>10}{'fold':>7}")
scen = [("collapse: 0%/yr growth", 0.0), ("plateau: 5%/yr", 0.05),
        ("recent trend: 10%/yr", g5), ("historical: 20%/yr", 0.20),
        ("renewed exponential: 35%/yr", 0.35)]
rows=[]
for lab, g in scen:
    ann = eff.plant_runs.iloc[-1]
    E = E_now
    for k in range(11):
        ann = ann*(1+g); E += ann
    S = np.exp(a_sp)*E**z_sp
    O = np.exp(a_otu)*E**z_otu
    rows.append((lab,E,S,O))
    print(f"{lab:<34}{E:>16,.0f}{S:>11,.0f}{S/S_now:>7.2f}x{O:>10,.0f}{O/O_now:>7.2f}x")

# uncertainty on the central scenario
g = g5
ann = eff.plant_runs.iloc[-1]; E = E_now
for k in range(11): ann = ann*(1+g); E += ann
zs = rng.normal(z_sp, se_sp, 40000)
S = np.exp(a_sp)*E**zs
print(f"\n  central scenario ({100*g:.0f}%/yr effort growth), species:")
print(f"    2036 median {np.median(S):,.0f}  90% CI [{np.percentile(S,5):,.0f} - {np.percentile(S,95):,.0f}]")
print(f"    fold {np.median(S)/S_now:.2f}x  [{np.percentile(S,5)/S_now:.2f} - {np.percentile(S,95)/S_now:.2f}]")

print("\n  COMPARISON with the time-only projections:")
print(f"    time-fitted (GenBank species names): 2.09x")
print(f"    effort-fitted, central scenario:     {np.median(S)/S_now:.2f}x")
pd.DataFrame(rows, columns=["scenario","cum_runs","species","otus"]).to_csv("effort_scenarios.csv",index=False)
eff.to_csv("effort_series.csv", index=False)
```
