## Supplementary Material 1 for "The plant virosphere: catalogue, determinants of discovery, and the scale of what remains": 13_cross_kingdom.py

```
"""
CONTROLS: run the identical pipeline on other host groups.

Rationale: none of the plant estimates has external validation. The strongest
available control is to apply the same estimator to host groups where independent,
published estimates of viral richness exist, and see whether it reproduces them.

Benchmarks from the literature:
  - Anthony et al. 2013 (mBio): ~58 viruses per mammal species, extrapolating to
    ~320,000 mammalian viruses, from intensive sampling of Pteropus giganteus.
  - Carroll et al. 2018 (Science) / Global Virome Project: ~1.67 million unknown
    viral species in mammal and bird hosts.
If the pipeline recovers numbers of this order for bats/rodents/birds, the plant
estimate inherits credibility. If it does not, the method is biased and the plant
number should be discounted accordingly.
"""

import pandas as pd, numpy as np
from scipy.special import gammaln
from scipy.optimize import curve_fit

rng = np.random.default_rng(23)

def logC(a,b):
    if b<0 or b>a: return -np.inf
    return gammaln(a+1)-gammaln(b+1)-gammaln(a-b+1)

def rarefy(counts,m):
    n=counts.sum()
    if n<m: return np.nan
    d=logC(n,m)
    return sum(1-np.exp(logC(n-ni,m)-d) for ni in counts)

def chao1(c):
    S=(c>0).sum(); f1=(c==1).sum(); f2=(c==2).sum()
    return S+f1*(f1-1)/(2*(f2+1))

def binom(s):
    p=str(s).replace("("," ").split()
    return " ".join(p[:2]) if len(p)>=2 else str(s)

def analyse(path, label, n_host_species):
    d = pd.read_csv(path, low_memory=False)
    d = d[d.species.notna() & (d.species.astype(str).str.strip()!="")]
    d["host_sp"] = d.host.map(binom)
    d = d[~d.host_sp.str.contains(r"sp\.|nan|unidentified|environmental|hybrid",
                                  case=False, na=True)]
    d["year"] = pd.to_datetime(d.d, errors="coerce", format="mixed", utc=True).dt.year
    res = {"group": label, "records": len(d), "virus_species": d.species.nunique(),
           "host_species": d.host_sp.nunique()}

    # host breadth
    b = d.groupby("species").host_sp.nunique()
    res["breadth_mean"] = b.mean()
    res["pct_single_host"] = 100*(b==1).mean()

    # breadth effort-limitation (the correction that mattered for plants)
    rec = d.species.value_counts()
    dd = pd.DataFrame({"b":b,"r":rec}).dropna()
    dd = dd[dd.r>0]
    if len(dd)>50:
        res["breadth_z"] = np.polyfit(np.log(dd.r),np.log(dd.b),1)[0]
        res["breadth_ge200"] = dd[dd.r>=200].b.mean()
    # richness per host
    rows=[]
    for h,g in d.groupby("host_sp"):
        c=g.species.value_counts().values
        if c.sum()<10: continue
        rows.append({"host":h,"n":c.sum(),"S":len(c),"chao":chao1(c),
                     "r50":rarefy(c,50) if c.sum()>=50 else np.nan})
    H=pd.DataFrame(rows)
    res["hosts_ge10rec"]=len(H)
    if len(H):
        res["median_S"]=H.S.median(); res["median_chao"]=H.chao.median()
        res["median_r50"]=H.r50.median()
        res["max_chao"]=H.chao.max()
        sub=H[H.n>=20]
        if len(sub)>10:
            res["effort_z"]=np.polyfit(np.log(sub.n),np.log(sub.S),1)[0]
    # host accumulation exponent
    if d.host_sp.nunique()>=30:
        hosts=list(d.host_sp.unique())
        vs={h:set(g.species) for h,g in d.groupby("host_sp")}
        grid=[g for g in [5,10,20,40,80,160,320,len(hosts)] if g<=len(hosts)]
        cur=[(g,np.mean([len(set().union(*[vs[x] for x in rng.choice(hosts,g,replace=False)]))
                         for _ in range(30)])) for g in grid]
        res["host_accum_z"]=np.polyfit(np.log([a for a,_ in cur]),
                                       np.log([b for _,b in cur]),1)[0]
        res["z_intercept"]=np.exp(np.polyfit(np.log([a for a,_ in cur]),
                                             np.log([b for _,b in cur]),1)[1])
        # naive census: extrapolate host accumulation to all host species
        res["census_naive"]=res["z_intercept"]*n_host_species**res["host_accum_z"]
    res["n_host_species"]=n_host_species
    # discovery time series
    f=d.groupby("species").year.min()
    for lo,hi in [(2006,2015),(2016,2025)]:
        res[f"new_per_yr_{lo}"]=f.between(lo,hi).sum()/10
    if res.get("new_per_yr_2006",0)>0:
        res["decade_ratio"]=res["new_per_yr_2016"]/res["new_per_yr_2006"]
    return res

# host species counts (approximate, standard references)
groups = [("ctl_Plants.csv","Plants",350_000),
          ("ctl_Fungi.csv","Fungi",148_000),
          ("ctl_Insecta.csv","Insects",1_050_000),
          ("ctl_Chiroptera.csv","Bats",1_400),
          ("ctl_Rodentia.csv","Rodents",2_600),
          ("ctl_Aves.csv","Birds",11_000)]

out=[]
for p,l,n in groups:
    try:
        out.append(analyse(p,l,n))
        print(f"done {l}")
    except Exception as e:
        print(f"FAIL {l}: {e}")
R=pd.DataFrame(out)

pd.set_option("display.width",200)
print("\n"+"="*110)
print("CROSS-KINGDOM CONTROL: identical pipeline, five host groups")
print("="*110)
cols=["group","records","virus_species","host_species","median_S","median_chao",
      "median_r50","breadth_mean","pct_single_host"]
print(R[cols].round(2).to_string(index=False))

print("\n--- PARAMETERS THAT DROVE THE PLANT ESTIMATE ---")
cols2=["group","effort_z","host_accum_z","breadth_z","breadth_ge200"]
print(R[[c for c in cols2 if c in R.columns]].round(3).to_string(index=False))

print("\n--- NAIVE CENSUS BY THE SAME EXTRAPOLATION ---")
R["per_host"]=R.census_naive/R.n_host_species
print(R[["group","n_host_species","census_naive","per_host"]].round(1).to_string(index=False))

print("\n--- BENCHMARK AGAINST PUBLISHED ESTIMATES ---")
print("  Anthony et al. 2013: ~58 viruses per mammal species -> ~320,000 mammal viruses")
print("  Carroll et al. 2018: ~1.67M unknown viral species in mammals+birds")
for g in ["Bats","Rodents","Birds"]:
    r=R[R.group==g]
    if len(r):
        r=r.iloc[0]
        print(f"    {g:<10} pipeline gives {r['per_host']:.1f} viruses/host species "
              f"-> {r['census_naive']:,.0f} total")

print("\n--- DISCOVERY DYNAMICS ---")
print(R[["group","new_per_yr_2006","new_per_yr_2016","decade_ratio"]].round(2).to_string(index=False))
R.to_csv("controls.csv",index=False)
```
