## Supplementary Material 1 for "The plant virosphere: catalogue, determinants of discovery, and the scale of what remains": 14_priority_model.py

```
"""
Sampling priority with three factors added.

  1. LIBRARY CHEMISTRY - poly-A transcriptomes are weak for virus detection.
     Coverage recomputed on virome-informative libraries only.
  2. ENDEMISM - richness scales as range^0.159 (measured), so narrow-endemic
     families carry somewhat fewer viruses per species. Applied per family using
     the range distribution of its members.
  3. PHYLOGENETIC ISOLATION - the correct formulation is MARGINAL yield. If viruses
     accumulate within a family as V = k*n^z_w (z_w = 0.85 measured), then the
     expected yield of one more sampled species is dV/dn = z_w*k*n^(z_w-1), which
     falls as n rises. Unsampled families therefore have the highest marginal yield.
     This replaces the naive "unsampled species x constant" score.
"""

import pandas as pd, numpy as np

Z_W = 0.85          # within-family virus accumulation exponent (measured)
B_RANGE = 0.159     # richness ~ range^0.159 (measured, n=1236)

# ---------- taxonomy ----------
rows = []
with open("rankedlineage.dmp") as f:
    for line in f:
        p = [x.strip() for x in line.rstrip("\n").rstrip("|").split("\t|\t")]
        if len(p) >= 10: rows.append((int(p[0]), p[1], p[4], p[5]))
lin = pd.DataFrame(rows, columns=["tax_id","name","family","order"])
n2f = dict(zip(lin.name, lin.family))

def binom(s):
    p = str(s).split()
    return " ".join(p[:2]) if len(p) >= 2 and p[0][:1].isupper() else str(s)

# ---------- 1. LIBRARY CHEMISTRY ----------
print("="*94)
print("FACTOR 1 - LIBRARY CHEMISTRY: which libraries can actually reveal viruses")
print("="*94)
tx = pd.read_csv("plant_txome.tsv", sep="\t", low_memory=False)
tx["tax_id"] = pd.to_numeric(tx.tax_id, errors="coerce")
tx = tx.dropna(subset=["tax_id"]); tx["tax_id"] = tx.tax_id.astype(int)
tx = tx.merge(lin[["tax_id","family"]], on="tax_id", how="left")
tx["sp"] = tx.scientific_name.map(binom)
tx = tx[~tx.sp.str.contains(r"sp\.|environmental|metagenome|uncultured|unidentified",
                            case=False, na=True)]

sel = tx.library_selection.astype(str)
strat = tx.library_strategy.astype(str)
tx["polyA"] = sel.str.contains("PolyA|Oligo-dT", case=False, na=False)
tx["informative"] = (
    sel.str.contains("Inverse rRNA", case=False, na=False) |
    strat.str.contains("miRNA|ncRNA|ssRNA", case=False, na=False) |
    (sel.str.contains("RANDOM|cDNA", case=False, na=False) & ~tx.polyA)
)
print(f"\n  plant transcriptomic runs: {len(tx):,}")
print(f"    poly-A selected (weak for non-polyadenylated viruses): "
      f"{tx.polyA.sum():,} ({100*tx.polyA.mean():.1f}%)")
print(f"    virome-informative (rRNA-depleted / small RNA / random non-polyA): "
      f"{tx.informative.sum():,} ({100*tx.informative.mean():.1f}%)")

sp_tx = tx.groupby("family").sp.nunique().rename("sp_txome")
sp_inf = tx[tx.informative].groupby("family").sp.nunique().rename("sp_informative")
runs_inf = tx[tx.informative].groupby("family").size().rename("runs_informative")

FS = pd.read_csv("family_sizes.csv").dropna(subset=["n_species"])
F = FS.merge(pd.concat([sp_tx, sp_inf, runs_inf], axis=1).reset_index()
             .rename(columns={"index":"family"}), on="family", how="left").fillna(0)
F = F[F.n_species >= 100]
print(f"\n  species with ANY transcriptomic data: {F.sp_txome.sum():,.0f}"
      f" ({100*F.sp_txome.sum()/F.n_species.sum():.2f}% of flora)")
print(f"  species with VIROME-INFORMATIVE data: {F.sp_informative.sum():,.0f}"
      f" ({100*F.sp_informative.sum()/F.n_species.sum():.2f}% of flora)")
print("  -> the effective coverage is roughly half what raw transcriptomic counts suggest")

# ---------- 2. ENDEMISM ----------
print("\n" + "="*94)
print("FACTOR 2 - ENDEMISM: range distribution by family")
print("="*94)
fc = pd.read_csv("flora_countries.csv")
fc["family"] = fc.family.replace("", np.nan)
fam_range = fc.groupby("family").n_countries.median().rename("median_range")
fam_n = fc.groupby("family").size().rename("n_in_sample")
RG = pd.concat([fam_range, fam_n], axis=1).reset_index()
RG = RG[RG.n_in_sample >= 3]
global_med = fc.n_countries.median()
print(f"\n  median range of a plant species: {global_med:.0f} countries")
print(f"  families with >=3 species in the random sample: {len(RG)}")
print("\n  narrowest-range families in the sample:")
for _, r in RG.nsmallest(8, "median_range").iterrows():
    print(f"    {r.family:<22} median {r.median_range:>4.0f} countries  (n={r.n_in_sample})")
print("\n  widest-range families:")
for _, r in RG.nlargest(5, "median_range").iterrows():
    print(f"    {r.family:<22} median {r.median_range:>4.0f} countries  (n={r.n_in_sample})")

F = F.merge(RG[["family","median_range"]], on="family", how="left")
F["median_range"] = F.median_range.fillna(global_med)
F["endemism_adj"] = (F.median_range.clip(lower=1)/global_med)**B_RANGE

# ---------- 3. PHYLOGENETIC ISOLATION / MARGINAL YIELD ----------
print("\n" + "="*94)
print("FACTOR 3 - MARGINAL YIELD: diminishing returns within already-sampled families")
print("="*94)
vh = pd.read_csv("virus_host_strict.csv", low_memory=False)
vh["family_plant"] = vh.host_sp.map(n2f)
obs = vh.groupby("family_plant").agg(v_obs=("species","nunique"),
                                     h_obs=("host_sp","nunique")).reset_index()
obs.columns = ["family","v_obs","h_obs"]
F = F.merge(obs, on="family", how="left").fillna({"v_obs":0,"h_obs":0})

# k calibrated per family where possible; else from the global relationship
# effort per host varies enormously between families; k must be de-biased or the
# model simply re-prioritises the crops we already study.
rec_per_fam = vh.groupby("family_plant").size().rename("records")
hosts_per_fam = vh.groupby("family_plant").host_sp.nunique().rename("hosts")
EFF = pd.concat([rec_per_fam, hosts_per_fam], axis=1).reset_index()
EFF.columns = ["family","records","hosts"]
EFF["rec_per_host"] = EFF.records/EFF.hosts
F = F.merge(EFF[["family","rec_per_host"]], on="family", how="left")
ref_rph = EFF.rec_per_host.median()
F["effort_debias"] = (ref_rph/F.rec_per_host.clip(lower=1))**0.506   # measured effort exponent
F["effort_debias"] = F.effort_debias.fillna(1.0)
known = F[(F.h_obs >= 5) & (F.v_obs > 0)].copy()
known["k"] = known.v_obs / known.h_obs**Z_W * known.effort_debias
k_med = known.k.median()
print(f"\n  families with >=5 sampled hosts: {len(known)}")
print(f"  median k (viruses per host^{Z_W}): {k_med:.2f}")
F["k"] = np.where((F.h_obs >= 5) & (F.v_obs > 0),
                  F.v_obs/np.maximum(F.h_obs,1)**Z_W*F.effort_debias, k_med)
F["k"] = F.k * F.endemism_adj

# marginal yield of ONE more sampled species
F["n_eff"] = F.sp_informative.clip(lower=0)
F["marginal_yield"] = Z_W * F.k * (F.n_eff + 1)**(Z_W-1)

# yield of a fixed budget: sample 100 additional species per family
BUDGET = 100
F["budget_yield"] = F.k*((F.n_eff+np.minimum(BUDGET, F.n_species-F.n_eff)).clip(lower=0)**Z_W
                         - F.n_eff**Z_W)
F = F[F.n_species - F.n_eff >= 20]

print("\n--- PRIORITY: expected NEW virus species from sampling 100 more species ---")
print(f"{'family':<22}{'species':>9}{'informative':>13}{'range':>7}{'marginal':>11}{'yield/100':>11}")
for _, r in F.nlargest(18, "budget_yield").iterrows():
    print(f"{r.family:<22}{r.n_species:>9,.0f}{r.n_eff:>13,.0f}{r.median_range:>7.0f}"
          f"{r.marginal_yield:>11.2f}{r.budget_yield:>11.1f}")

print("\n--- HIGHEST MARGINAL YIELD PER SINGLE SAMPLE (isolation-driven) ---")
print(f"{'family':<22}{'species':>9}{'informative':>13}{'marginal yield':>16}")
for _, r in F.nlargest(15, "marginal_yield").iterrows():
    print(f"{r.family:<22}{r.n_species:>9,.0f}{r.n_eff:>13,.0f}{r.marginal_yield:>16.2f}")

print("\n--- HOW THE RANKING CHANGED ---")
F["naive_rank"] = (F.n_species - F.n_eff).rank(ascending=False)
F["new_rank"] = F.budget_yield.rank(ascending=False)
F["rank_shift"] = F.naive_rank - F.new_rank
big = F[F.n_species >= 1000]
print("  biggest promotions (rose in priority once the three factors are included):")
for _, r in big.nlargest(6, "rank_shift").iterrows():
    print(f"    {r.family:<22} naive #{r.naive_rank:>4.0f} -> #{r.new_rank:<4.0f} "
          f"(+{r.rank_shift:.0f})   informative coverage {100*r.n_eff/r.n_species:.2f}%")
print("  biggest demotions:")
for _, r in big.nsmallest(6, "rank_shift").iterrows():
    print(f"    {r.family:<22} naive #{r.naive_rank:>4.0f} -> #{r.new_rank:<4.0f} "
          f"({r.rank_shift:.0f})   informative coverage {100*r.n_eff/r.n_species:.2f}%")

F.to_csv("priority_model.csv", index=False)
print("\nsaved priority_model.csv")
```
