## Supplementary Material 1 for "The plant virosphere: catalogue, determinants of discovery, and the scale of what remains": 15_priority_joins.py

```
import pandas as pd, numpy as np

P = pd.read_csv("priority_model.csv")
G = pd.read_csv("join_gbif.csv")
GI = pd.read_csv("join_globi.csv")
M = P.merge(G, on="family", how="left").merge(GI, on="family", how="left")
M["specimens_per_species"] = M.herbarium_specimens/M.n_species
M["insects_per_1k_sp"] = 1000*M.insect_taxa/M.n_species

print("="*104)
print("JOINED DATASETS: herbivore diversity (GloBI), threat status (IUCN via GBIF), herbarium material (GBIF)")
print("="*104)
show = M[M.insect_taxa.notna()].nlargest(18, "n_species")
print(f"\n{'family':<18}{'species':>9}{'sampled':>9}{'insects':>9}{'%threat':>9}"
      f"{'herb.spec':>12}{'spec/sp':>9}{'yield/100':>11}")
for _, r in show.iterrows():
    print(f"{r.family:<18}{r.n_species:>9,.0f}{r.n_eff:>9,.0f}{r.insect_taxa:>9,.0f}"
          f"{r.pct_threatened:>9.2f}{r.herbarium_specimens:>12,.0f}"
          f"{r.specimens_per_species:>9.0f}{r.budget_yield:>11.1f}")

# ---- does herbivore diversity predict virus richness? ----
print("\n" + "="*104)
print("TEST: does insect herbivore diversity predict virus richness per host?")
print("="*104)
sub = M[(M.v_obs > 0) & (M.insect_taxa > 0) & (M.h_obs >= 5)].copy()
sub["v_per_host"] = sub.v_obs/sub.h_obs
print(f"  families with both virus and herbivore data: {len(sub)}")
if len(sub) >= 10:
    lx, ly = np.log(sub.insect_taxa), np.log(sub.v_per_host)
    r = np.corrcoef(lx, ly)[0,1]
    z = np.polyfit(lx, ly, 1)[0]
    print(f"  raw: log(viruses/host) ~ log(insect taxa)   slope {z:+.3f}   r = {r:+.3f}")
    X = np.column_stack([np.ones(len(sub)), lx, np.log(sub.h_obs), np.log(sub.rec_per_host)])
    b, *_ = np.linalg.lstsq(X, ly, rcond=None)
    pred = X@b
    r2 = 1-((ly-pred)**2).sum()/((ly-ly.mean())**2).sum()
    res = ly-pred
    se = np.sqrt(((res**2).sum()/(len(sub)-4))*np.linalg.inv(X.T@X)[1,1])
    print(f"  controlling for hosts sampled AND records per host:")
    print(f"    insect coefficient {b[1]:+.3f} (SE {se:.3f}, t = {b[1]/se:+.2f})   R² = {r2:.3f}")
    if abs(b[1]/se) < 2:
        print("    -> NOT significant. Herbivore diversity does not explain virus richness")
        print("       once sampling effort is controlled. A negative result worth reporting.")
    else:
        print("    -> significant: herbivore diversity is a real predictor")

# ---- herbarium: cheap sampling already collected ----
print("\n" + "="*104)
print("HERBARIUM MATERIAL PER UNIT OF UNSAMPLED DIVERSITY")
print("="*104)
h = M[M.herbarium_specimens.notna() & (M.n_species >= 300)].copy()
h["cheap_score"] = h.budget_yield * np.log10(h.specimens_per_species.clip(lower=1)+1)
print(f"\n{'family':<20}{'species':>9}{'inform.cov%':>13}{'spec/species':>14}{'yield/100':>11}{'yield x access':>16}")
for _, r in h.nlargest(14, "cheap_score").iterrows():
    print(f"{r.family:<20}{r.n_species:>9,.0f}{100*r.n_eff/r.n_species:>12.2f}%"
          f"{r.specimens_per_species:>14.0f}{r.budget_yield:>11.1f}{r.cheap_score:>16.1f}")

# ---- threat as urgency ----
print("\n" + "="*104)
print("THREAT-WEIGHTED URGENCY: diversity that may be lost before it is sampled")
print("="*104)
t = M[M.pct_threatened.notna() & (M.n_species >= 300)].copy()
t["urgency"] = t.budget_yield * t.pct_threatened
print(f"\n{'family':<20}{'species':>9}{'%threatened':>13}{'inform.cov%':>13}{'urgency':>11}")
for _, r in t.nlargest(12, "urgency").iterrows():
    print(f"{r.family:<20}{r.n_species:>9,.0f}{r.pct_threatened:>13.2f}"
          f"{100*r.n_eff/r.n_species:>12.2f}%{r.urgency:>11.0f}")

M.to_csv("priority_joined.csv", index=False)
print("\nsaved priority_joined.csv")
```
