## Supplementary Material 1 for "The plant virosphere: catalogue, determinants of discovery, and the scale of what remains": 16_technology.py

```
"""
Technology, originators, and the metadata we have not used.

  1. TECHNOLOGY - Illumina vs long-read vs Sanger, in SRA and in GenBank virus records
  2. ORIGINATORS - who generates the data: submitting country for GenBank virus
     records, submitting centre for SRA runs, and how that compares to where the
     samples came from
  3. UNUSED METADATA - tissue, isolation source, collection date, cultivar,
     sequencing depth: fields present in the archive that no analysis here has touched
"""

import pandas as pd, numpy as np

M = pd.read_csv("plant_meta.tsv", sep="\t", low_memory=False)
M["year"] = pd.to_datetime(M.first_public, errors="coerce").dt.year
print(f"plant transcriptomic runs with metadata: {len(M):,}")

# ===================================================================
print("\n" + "="*100)
print("1. SEQUENCING TECHNOLOGY")
print("="*100)
p = M.instrument_platform.fillna("unknown").value_counts()
print("\n  platform share of plant transcriptomic runs:")
for k, v in p.head(8).items():
    print(f"    {k:<26}{v:>10,}  ({100*v/len(M):>5.1f}%)")

print("\n  platform by year (% of that year's runs):")
yrs = range(2012, 2026)
plats = ["ILLUMINA","OXFORD_NANOPORE","PACBIO_SMRT","BGISEQ","DNBSEQ","ION_TORRENT","CAPILLARY"]
print(f"    {'year':<7}" + "".join(f"{x[:11]:>13}" for x in plats))
for y in yrs:
    s = M[M.year == y]
    if len(s) == 0: continue
    row = f"    {y:<7}"
    for pl in plats:
        row += f"{100*(s.instrument_platform==pl).mean():>12.1f}%"
    print(row)

lr = M[M.instrument_platform.isin(["OXFORD_NANOPORE","PACBIO_SMRT"])]
print(f"\n  long-read (ONT + PacBio) plant transcriptomic runs: {len(lr):,} "
      f"({100*len(lr)/len(M):.2f}%)")
print(f"    ONT: {(M.instrument_platform=='OXFORD_NANOPORE').sum():,}   "
      f"PacBio: {(M.instrument_platform=='PACBIO_SMRT').sum():,}")
print(f"  species reached ONLY by long-read: "
      f"{len(set(lr.tax_id) - set(M[~M.instrument_platform.isin(['OXFORD_NANOPORE','PACBIO_SMRT'])].tax_id)):,}")

# depth
M["gb"] = M.base_count/1e9
print(f"\n  sequencing depth: median {M.gb.median():.2f} Gb per run, "
      f"total {M.gb.sum()/1000:.1f} Tb")
print("  median Gb/run by platform:")
for pl, g in M.groupby("instrument_platform"):
    if len(g) > 500:
        print(f"    {pl:<24}{g.gb.median():>8.2f} Gb   (n={len(g):,})")

# ===================================================================
print("\n" + "="*100)
print("2. ORIGINATORS")
print("="*100)
V = pd.read_csv("vh_sub_all.csv", low_memory=False)
V["year"] = pd.to_datetime(V.d, errors="coerce", format="mixed", utc=True).dt.year
strict = set(pd.read_csv("strict_acc.csv").id)
Vs = V[V.id.isin(strict)]
print(f"\n  plant-infecting virus records with submitter country: {Vs.subctry.notna().sum():,}")
sc = Vs.subctry.value_counts()
print("\n  WHO SUBMITS PLANT VIRUS SEQUENCES (top 15):")
for k, v in sc.head(15).items():
    print(f"    {k:<26}{v:>9,}  ({100*v/sc.sum():>5.1f}%)")

print("\n  shift over time (% of records submitted that period):")
per = [(1990,2004),(2005,2012),(2013,2018),(2019,2026)]
tops = list(sc.head(8).index)
print(f"    {'country':<22}" + "".join(f"{f'{a}-{b}':>12}" for a,b in per))
for c in tops:
    row = f"    {c:<22}"
    for a,b in per:
        s = Vs[(Vs.year>=a)&(Vs.year<=b)]
        row += f"{100*(s.subctry==c).mean():>11.1f}%"
    print(row)

# submitter vs sample origin
VH = pd.read_csv("vh_submitters.csv", low_memory=False)
VH = VH[VH.id.isin(strict)]
both = VH[VH.subctry.notna() & VH.ctry.notna() & (VH.ctry.astype(str).str.strip()!="")]
both = both.copy()
both["origin"] = both.ctry.astype(str).str.split(":").str[0].str.strip()
match = (both.subctry == both.origin).mean()
print(f"\n  records where submitter country == sample origin country: {100*match:.1f}%"
      f"  (n={len(both):,})")
mism = both[both.subctry != both.origin]
print("  top flows where sample origin differs from submitter (sample -> submitter):")
fl = mism.groupby(["origin","subctry"]).size().sort_values(ascending=False)
for (o,s), n in fl.head(12).items():
    print(f"    {o:<22} -> {s:<22}{n:>7,}")

# SRA centres
print("\n  WHO GENERATES PLANT SRA DATA (top centres):")
cn = M.center_name.fillna("unknown").value_counts()
for k, v in cn.head(12).items():
    print(f"    {str(k)[:34]:<36}{v:>10,}  ({100*v/len(M):>5.1f}%)")

# ===================================================================
print("\n" + "="*100)
print("3. METADATA WE HAVE NOT USED")
print("="*100)
for f in ["tissue_type","isolation_source","collection_date","country"]:
    nn = M[f].notna() & (M[f].astype(str).str.strip()!="")
    print(f"  {f:<20} present in {nn.sum():>9,} runs ({100*nn.mean():>5.1f}%)")

print("\n  TISSUE: what part of the plant has actually been sequenced")
t = M.tissue_type.dropna().astype(str).str.lower().str.strip()
t = t[t.str.len()>1]
def bucket(x):
    for k in ["leaf","root","seed","flower","fruit","stem","shoot","meristem","pollen",
              "bud","tuber","bark","phloem","xylem","callus","embryo","anther","ovule"]:
        if k in x: return k
    return "other"
tb = t.map(bucket).value_counts()
print(f"    (of {len(t):,} runs with tissue recorded)")
for k, v in tb.head(14).items():
    print(f"    {k:<14}{v:>9,}  ({100*v/len(t):>5.1f}%)")
print(f"\n    leaf+shoot share: {100*(tb.get('leaf',0)+tb.get('shoot',0))/len(t):.1f}%")
print(f"    root share:       {100*tb.get('root',0)/len(t):.1f}%")
print(f"    pollen share:     {100*tb.get('pollen',0)/len(t):.2f}%")

print("\n  COLLECTION DATE: can seasonality be reconstructed?")
cd = pd.to_datetime(M.collection_date, errors="coerce")
print(f"    parseable collection dates: {cd.notna().sum():,} ({100*cd.notna().mean():.1f}%)")
if cd.notna().sum() > 1000:
    mo = cd.dt.month.value_counts().sort_index()
    print("    runs by month of collection:")
    print("      " + "  ".join(f"{m}:{100*v/mo.sum():.0f}%" for m, v in mo.items()))

M.to_csv("meta_summary.csv", index=False, columns=["tax_id","instrument_platform","center_name","year"])
print("\nsaved")
```
