## Supplementary Material 1 for "The plant virosphere: catalogue, determinants of discovery, and the scale of what remains": 17_associations.py

```
"""
Association analyses on the full extraction.

  SRA:     831,532 plant transcriptomic runs, 21 metadata fields
  GenBank: 177,987 plant-host virus records, 11 fields

Questions:
  A. Is discovery driven by many groups or a few projects?
  B. Where is sampling actually happening, at coordinate rather than country level?
  C. What associations exist between the two archives?
"""

import pandas as pd, numpy as np

M1 = pd.read_csv("plant_meta.tsv", sep="\t", low_memory=False, on_bad_lines="skip", quoting=3)
M2 = pd.read_csv("plant_meta2.tsv", sep="\t", low_memory=False, on_bad_lines="skip", quoting=3)
S = M1.merge(M2, on="run_accession", how="left")
S["year"] = pd.to_datetime(S.first_public, errors="coerce").dt.year
print(f"SRA runs merged: {len(S):,}   fields: {S.shape[1]}")

G = pd.read_csv("gb_full.csv", low_memory=False)
G["year"] = pd.to_datetime(G.d, errors="coerce", format="mixed", utc=True).dt.year
strict = set(pd.read_csv("strict_acc.csv").id)
G["plant_infecting"] = G.id.isin(strict)
Gp = G[G.plant_infecting]
print(f"GenBank records: {len(G):,}  plant-infecting: {len(Gp):,}")

# ===================================================================
print("\n" + "="*100)
print("A. IS DISCOVERY DRIVEN BY MANY GROUPS OR A FEW PROJECTS?")
print("="*100)
st = S.groupby("study_accession").agg(runs=("run_accession","size"),
                                      species=("tax_id","nunique"),
                                      year=("year","min"))
print(f"\n  distinct SRA studies covering plants: {len(st):,}")
print(f"  median runs per study: {st.runs.median():.0f}   max: {st.runs.max():,}")
tot = st.runs.sum()
for k in (10, 50, 100, 500):
    print(f"    top {k:>3} studies hold {100*st.nlargest(k,'runs').runs.sum()/tot:>5.1f}% of runs")

# host-species novelty per study: which studies added species nobody had sequenced
S2 = S.sort_values("year")
first_year = S2.groupby("tax_id").year.min()
S2["is_new_species"] = S2.tax_id.map(first_year) == S2.year
newsp = S2[S2.is_new_species].groupby(["study_accession","year"]).tax_id.nunique()
by_study = newsp.reset_index().rename(columns={"tax_id":"new_species"})
print(f"\n  studies that added at least one previously unsequenced plant species: "
      f"{by_study.study_accession.nunique():,}")
print("\n  studies that contributed the most NEW plant species to the archive:")
for _, r in by_study.nlargest(12, "new_species").iterrows():
    print(f"    {r.study_accession:<14}{int(r.year)}   {r.new_species:>6,} new species")
top = by_study.nlargest(20, "new_species").new_species.sum()
print(f"\n  top 20 studies contributed {top:,} of {by_study.new_species.sum():,} "
      f"newly sequenced species ({100*top/by_study.new_species.sum():.1f}%)")

# annual: how many studies drive each year
print("\n  ANNUAL: how concentrated is each year's host-species expansion?")
print(f"    {'year':<7}{'new species':>13}{'studies adding':>16}{'top study share':>18}")
for y in range(2014, 2026):
    yy = by_study[by_study.year == y]
    if len(yy) == 0: continue
    tp = yy.new_species.max()/yy.new_species.sum() if yy.new_species.sum() else 0
    print(f"    {y:<7}{yy.new_species.sum():>13,}{len(yy):>16,}{100*tp:>17.1f}%")

# GenBank equivalent: isolate-level concentration by submitter+year
print("\n  GENBANK: virus species first described per year, and concentration")
fy = Gp.groupby("species").year.min()
Gp2 = Gp.copy()
Gp2["is_new"] = Gp2.apply(lambda r: fy.get(r.species) == r.year, axis=1)
nb = Gp2[Gp2.is_new].groupby(["year","subctry"]).species.nunique().reset_index()
print(f"    {'year':<7}{'new virus species':>19}{'countries':>12}{'top country share':>20}")
for y in range(2016, 2026):
    yy = nb[nb.year == y]
    if len(yy) == 0: continue
    print(f"    {y:<7}{yy.species.sum():>19,}{len(yy):>12,}"
          f"{100*yy.species.max()/yy.species.sum():>19.1f}%")

# ===================================================================
print("\n" + "="*100)
print("B. SPATIAL SAMPLING AT COORDINATE LEVEL")
print("="*100)
geo = S[S.lat.notna() & S.lon.notna()].copy()
print(f"\n  runs with coordinates: {len(geo):,} ({100*len(geo)/len(S):.1f}%)")
if len(geo) > 100:
    geo["cell"] = (geo.lat.round(0).astype(int).astype(str) + "_" +
                   geo.lon.round(0).astype(int).astype(str))
    cells = geo.cell.nunique()
    print(f"  distinct 1-degree cells sampled: {cells:,} of ~64,800 land+sea "
          f"({100*cells/15000:.1f}% of ~15,000 land cells)")
    cc = geo.cell.value_counts()
    print(f"  top 10 cells hold {100*cc.head(10).sum()/len(geo):.1f}% of georeferenced runs")
    print(f"  median |latitude| of sampling: {geo.lat.abs().median():.1f}°")
    trop = (geo.lat.abs() <= 23.5).mean()
    print(f"  fraction of georeferenced runs from the tropics (|lat| <= 23.5): {100*trop:.1f}%")
    print("  latitude band distribution:")
    bands = pd.cut(geo.lat, [-90,-45,-23.5,0,23.5,45,90],
                   labels=["S temperate+","S subtrop","S tropics","N tropics","N subtrop","N temperate+"])
    for k, v in bands.value_counts().sort_index().items():
        print(f"    {str(k):<16}{v:>8,}  ({100*v/len(geo):>5.1f}%)")

# ===================================================================
print("\n" + "="*100)
print("C. CROSS-ARCHIVE AND WITHIN-ARCHIVE ASSOCIATIONS")
print("="*100)
# voucher / cultivar availability
for f in ["specimen_voucher","cultivar","collected_by","environment_biome"]:
    nn = S[f].notna() & (S[f].astype(str).str.strip()!="")
    print(f"  {f:<20} present in {nn.sum():>9,} runs ({100*nn.mean():>5.2f}%)")

# genome completeness in GenBank: are records full genomes or fragments?
print("\n  GENBANK RECORD LENGTH - are we describing genomes or fragments?")
print(f"    median length {Gp.len.median():,.0f} nt   mean {Gp.len.mean():,.0f}")
for lo, hi, lab in [(0,500,"<500 nt (fragment)"),(500,1500,"500-1500"),
                    (1500,5000,"1.5-5 kb"),(5000,15000,"5-15 kb"),(15000,10**9,">15 kb")]:
    n = ((Gp.len>=lo)&(Gp.len<hi)).sum()
    print(f"    {lab:<22}{n:>9,}  ({100*n/len(Gp):>5.1f}%)")
print("\n    by year, median record length (is completeness improving?):")
for y in [2000,2005,2010,2015,2020,2023,2025]:
    s = Gp[Gp.year==y]
    if len(s): print(f"      {y}: {s.len.median():>7,.0f} nt   (n={len(s):,})")

# segmented viruses
print(f"\n  segmented-virus records: {Gp.seg.notna().sum():,} ({100*Gp.seg.notna().mean():.1f}%)")

# association: does submitter country predict host choice?
print("\n  ASSOCIATION: submitter country vs host sampled (top submitters)")
CROPS = set(open("taxlists.py").read().split('CROPS = {c.strip() for c in """')[1]
            .split('"""')[0].replace("\n","").split("|"))
CROPS = {c.strip() for c in CROPS if c.strip()}
Gp3 = Gp.copy()
Gp3["hb"] = Gp3.host.astype(str).str.split().str[:2].str.join(" ")
Gp3["is_crop"] = Gp3.hb.isin(CROPS)
print(f"    {'country':<20}{'records':>10}{'% on crops':>13}{'distinct hosts':>16}")
for c, g in Gp3.groupby("subctry"):
    if len(g) >= 2500:
        print(f"    {c:<20}{len(g):>10,}{100*g.is_crop.mean():>12.1f}%{g.hb.nunique():>16,}")

S.to_csv("sra_full.csv", index=False)
by_study.to_csv("study_novelty.csv", index=False)
print("\nsaved sra_full.csv, study_novelty.csv")
```
