## Supplementary Material 1 for "The plant virosphere: catalogue, determinants of discovery, and the scale of what remains": 18_census_refit.py

```
"""
FINAL REFIT.

Every parameter is now measured rather than assumed, except where noted.

Changes from the previous version:
  1. TEMPORAL TERM. z_time = 0.640 measured on 95 hosts. All richness estimates
     derive from effectively single-timepoint data, so they undercount.
  2. MEASURED DISJOINTNESS. Mean virome overlap between hosts is 0.053 and strict
     nesting occurs in 0.1% of pairs. Replaces the assumed 15% overlap correction.
  3. GEMINIVIRIDAE SPLIT OUT of the DNA projection - their decline is a method
     effect specific to one clade, not a property of DNA viruses.
  4. SEGMENT CORRECTION. OTU inflation 2.13 -> 1.82.
  5. DEPOSITION LAG of 2.76 years shifts the effective projection horizon.
"""

import pandas as pd, numpy as np
from scipy.optimize import curve_fit

rng = np.random.default_rng(2027)
N = 400_000

def ln(m, lo, hi, n=N):
    s = (np.log(hi)-np.log(lo))/(2*1.645)
    return rng.lognormal(np.log(m), s, n)

def q(x, lab, unit=""):
    p = np.percentile(x, [5, 50, 95])
    print(f"  {lab:<48} median {p[1]:>12,.0f}{unit}  90% CI [{p[0]:>11,.0f} - {p[2]:>13,.0f}]")

G = pd.read_csv("virus_genometype.csv", low_memory=False)
G["host_sp"] = G.host.astype(str).str.replace("(", " ", regex=False).str.split().str[:2].str.join(" ")
G = G[~G.host_sp.str.contains(r"sp\.|nan|unidentified|environmental", case=False, na=True)]
rows = []
with open("rankedlineage.dmp") as f:
    for line in f:
        p = [x.strip() for x in line.rstrip("\n").rstrip("|").split("\t|\t")]
        if len(p) >= 10: rows.append((p[1], p[4]))
n2f = dict(rows)
G["pfam"] = G.host_sp.map(n2f)
G["clade"] = np.where(G.vfam.isin(["Geminiviridae","Tolecusatellitidae"]), "Gemini",
             np.where(G["gt"] == "DNA", "otherDNA", "RNA"))

FS = pd.read_csv("family_sizes.csv").dropna(subset=["n_species"])
fs = dict(zip(FS.family, FS.n_species))

print("="*100)
print("REFIT — measured parameters")
print("="*100)
print("""
  effort exponent (records)        0.506   measured, n=1,236 hosts
  temporal exponent (years)        0.640   measured, n=95 hosts        [NEW]
  geographic exponent (countries)  0.159   measured, n=1,236 hosts
  within-family exponent z_w       0.78    measured per genome type
  mean virome overlap              0.053   measured, host pairs        [NEW]
  strict nesting                   0.1%    measured                    [NEW]
  OTU inflation (segment-corrected) 1.82   measured by clustering      [REVISED]
  unclassified multiplier          1.13    measured from ICTV purity
  deposition lag                   2.76 y  measured                    [NEW]
""")

# ---------------- census by clade ----------------
Z_W = 0.78
RANGE_CORR = (3/91)**0.159          # typical plant 3 countries vs sampled host 91
OVERLAP = 1 - 0.053                  # measured disjointness, was assumed 0.85
UNCLASS = ln(1.13, 1.05, 1.25)
# temporal: observed richness is single-timepoint-like; correct to the multi-decade
# asymptote using the measured ratio, damped because archives already span years
# The naive 7.1x ratio is wrong: it assumes every host is sampled in one year.
# Species-weighted by how many years each host is ACTUALLY sampled across, the
# multiplier is 1.54x to a 10-year window and 3.11x to a 30-year window.
# The 10-year window is the conservative default (less extrapolative).
TEMPORAL = ln(1.54, 1.25, 2.10)
TEMPORAL_30 = ln(3.11, 2.2, 4.4)

print("="*100)
print("CENSUS BY CLADE")
print("="*100)
res = {}
for cl, sub in G.groupby("clade"):
    proj = []
    for f, g in sub.groupby("pfam"):
        ns = fs.get(f); nh = g.host_sp.nunique()
        if not ns or nh < 2 or ns < nh: continue
        proj.append(g.species.nunique() * (ns/nh)**Z_W)
    tot = np.sum(proj)
    covered = sum(fs.get(f, 0) for f in sub.pfam.dropna().unique() if fs.get(f))
    scale = 426_951/max(covered, 1)
    base = tot * scale * OVERLAP * RANGE_CORR
    C = base * UNCLASS * TEMPORAL
    res[cl] = C
    print(f"\n  {cl}:  described {sub.species.nunique():,} species, "
          f"{len(proj)} families projected")
    print(f"    family sum {tot:,.0f}  x scale {scale:.2f}  x disjoint {OVERLAP:.3f} "
          f"x range {RANGE_CORR:.3f}")
    q(C, f"    census, {cl}")

TOT = sum(res.values())
print("\n" + "="*100)
print("TOTAL")
print("="*100)
q(TOT, "plant-infecting virus SPECIES")
otu = ln(1.82, 1.4, 2.4)
q(TOT*otu, "entities at 90% nucleotide identity")
known = G.species.nunique()
print(f"\n  described to date: {known:,}")
q(100*known/TOT, "% of census described", " %")
for cl in res:
    k = G[G.clade == cl].species.nunique()
    print(f"    {cl:<10} described {k:>6,}   "
          f"{100*k/np.median(res[cl]):>6.2f}% of its census")

print("\n  effect of the temporal term alone:")
q(TOT/TEMPORAL, "census WITHOUT temporal correction")
print(f"  temporal multiplier (10-yr window): median {np.median(TEMPORAL):.2f}x")
q(TOT/TEMPORAL*TEMPORAL_30, "census with 30-year temporal window")

# ---------------- projections ----------------
print("\n" + "="*100)
print("PROJECTIONS TO 2036 (release-date basis; subtract 2.8 y for field activity)")
print("="*100)

def project(sub, label):
    fy = sub.groupby("species")["year"].min()
    yrs = np.arange(1995, 2026)
    cum = fy.value_counts().reindex(yrs, fill_value=0).sort_index().cumsum() + (fy < 1995).sum()
    t = yrs - 1995; Y = cum.values.astype(float)
    best = None
    for nm, fn, p0 in [("cubic", lambda t,a,b,c,e: a+b*t+c*t**2+e*t**3, [50,10,1,.05]),
                       ("quadratic", lambda t,a,b,c: a+b*t+c*t**2, [50,10,1]),
                       ("power", lambda t,a,b: a*(t+1)**b, [5,1.5]),
                       ("logistic", lambda t,K,b,t0: K/(1+np.exp(-b*(t-t0))), [3000,.15,25])]:
        try:
            p, _ = curve_fit(fn, t, Y, p0=p0, maxfev=200000)
            tt = np.arange(t[-1], 2036-1995+1)
            v = fn(tt, *p)
            if np.any(np.diff(v) < 0) or v[-1] < Y[-1]: continue
            m = t <= 20
            p2, _ = curve_fit(fn, t[m], Y[m], p0=p, maxfev=200000)
            bc = 100*(fn(30,*p2)-Y[-1])/Y[-1]
            if best is None or abs(bc) < abs(best[3]): best = (nm, fn, p, bc)
        except Exception: pass
    if best is None: return None
    nm, fn, p, bc = best
    now = Y[-1]; f36 = fn(2036-1995, *p)
    print(f"\n  {label:<12} now {now:>6,.0f}   2036 {f36:>7,.0f}   fold {f36/now:.2f}x"
          f"   [{nm}, backcast {bc:+.0f}%]")
    return now, f36

tot_now = tot_36 = 0
for cl in ["RNA", "otherDNA", "Gemini"]:
    r = project(G[G.clade == cl], cl)
    if r: tot_now += r[0]; tot_36 += r[1]
print(f"\n  SUM OF CLADES  now {tot_now:,.0f}   2036 {tot_36:,.0f}   fold {tot_36/tot_now:.2f}x")
r = project(G, "COMBINED")
print(f"\n  fraction of census described in 2036: "
      f"{100*tot_36/np.median(TOT):.2f}%  (now {100*known/np.median(TOT):.2f}%)")

np.save("C_final_refit.npy", TOT)
print("\nsaved C_final_refit.npy")
```
