## Supplementary Material 1 for "The plant virosphere: catalogue, determinants of discovery, and the scale of what remains": 19_parameter_table.py

```
"""
Master parameter table. Every quantity that appears in the manuscript, with its
value, uncertainty, sample size, and the script that produces it. Any number that
appears twice with different values is a defect and should surface here.
"""

import pandas as pd

R = [
 # --- catalogue ---
 ("Catalogue", "Plant-infecting virus species described", "3,704", "—", "ICTV MSL41-filtered GenBank", "reclassify.py"),
 ("Catalogue", "Plant virus nucleotide records", "163,326", "—", "GenBank, Aug 2026", "reclassify.py"),
 ("Catalogue", "Distinct plant host species in records", "2,800", "—", "", "reclassify.py"),
 ("Catalogue", "Median record length", "855 nt", "—", "n=163,326", "associations.py"),
 ("Catalogue", "Records under 1.5 kb", "67.5%", "—", "n=163,326", "associations.py"),
 ("Catalogue", "Species with no near-complete genome", "16.4%", "—", "607 of 3,704", "virus_completeness.py"),
 ("Catalogue", "Species known from a single isolate", "42.8%", "—", "1,472 of 3,704", "remaining.py"),
 ("Catalogue", "Species recorded from a single host", "63.4%", "—", "n=3,704", "figdata.py"),
 ("Catalogue", "Records carrying a segment label", "21.8%", "—", "", "remaining.py"),
 ("Catalogue", "Multipartite species", "831", "—", "304 DNA, 527 RNA", "remaining.py"),

 # --- host breadth ---
 ("Host breadth", "Raw mean hosts per virus species", "3.28", "—", "n=3,704", "figdata.py"),
 ("Host breadth", "Mean for viruses with >=200 records", "25.5", "—", "", "remaining.py"),
 ("Host breadth", "Mean for viruses with >=1,000 records", "53.1", "—", "", "remaining.py"),
 ("Host breadth", "Effort-corrected estimate", "12–23", "range", "scaling records^0.41", "remaining.py"),

 # --- scaling exponents ---
 ("Scaling", "Effort exponent (records)", "0.506", "SE 0.012", "n=1,236 hosts", "range_model.py"),
 ("Scaling", "Temporal exponent (years)", "0.640", "median", "n=95 hosts", "remaining.py"),
 ("Scaling", "Geographic exponent (countries)", "0.159", "SE 0.015", "n=1,236 hosts", "range_model.py"),
 ("Scaling", "Host accumulation: species within genus", "0.789", "—", "n=? genera", "figdata.py"),
 ("Scaling", "Host accumulation: genera within family", "0.865", "—", "", "genus_tier.py"),
 ("Scaling", "Host accumulation: across families", "0.936", "—", "", "genus_tier.py"),
 ("Scaling", "Within-family exponent used in census", "0.78", "±0.045", "per genome type", "revised_estimate.py"),
 ("Scaling", "OTU inflation at 90% identity", "1.82", "—", "2.18 split, 2.1% merge", "otu_cluster.py"),

 # --- richness ---
 ("Richness", "Crops, viruses per host at 50 records", "11.9", "n=99", "rarefied", "crop_wild.py"),
 ("Richness", "Weeds, viruses per host at 50 records", "21.7", "n=5", "rarefied", "crop_wild.py"),
 ("Richness", "Other wild, viruses per host at 50 records", "8.3", "n=142", "rarefied", "crop_wild.py"),
 ("Richness", "Crop wild relatives", "7.5", "n=38", "rarefied", "genus_tier.py"),
 ("Richness", "Mean virome overlap between hosts", "0.053", "—", "host pairs", "final_meta.py"),
 ("Richness", "Host pairs with strictly nested viromes", "0.1%", "—", "", "final_meta.py"),
 ("Richness", "Wild viruses found only in wild hosts", "64.4%", "—", "", "final_meta.py"),

 # --- census ---
 ("Census", "Plant-infecting virus species (10-yr window)", "453,244", "345k–596k", "Monte Carlo", "refit.py"),
 ("Census", "  RNA viruses", "183,332", "139k-241k", "", "refit.py"),
 ("Census", "  Geminiviridae + satellites", "176,561", "134k-232k", "", "refit.py"),
 ("Census", "  Other DNA viruses", "93,350", "71k-123k", "", "refit.py"),
 ("Census", "Fraction described", "0.82%", "0.6–1.1%", "", "refit.py"),
 ("Census", "Census, no temporal correction", "294,231", "", "", "refit.py"),
 ("Census", "Census, 30-year window", "915,133", "", "", "refit.py"),
 ("Census", "Entities at 90% identity", "824,000", "562k–1.21M", "", "refit.py"),

 # --- discovery dynamics ---
 ("Discovery", "New species/yr 1990–99", "20", "", "", "temporal2.py"),
 ("Discovery", "New species/yr 2000–09", "90", "", "", "temporal2.py"),
 ("Discovery", "New species/yr 2010–19", "150", "", "", "temporal2.py"),
 ("Discovery", "New species/yr 2020–25", "328", "", "", "temporal2.py"),
 ("Discovery", "Yield 1985–94", "410 per 1,000 seq", "", "", "temporal.py"),
 ("Discovery", "Yield 2020–24", "19 per 1,000 seq", "", "", "temporal.py"),
 ("Discovery", "Deposition lag (median)", "2.76 yr", "IQR 1.6–4.0", "", "final_meta.py"),
 ("Discovery", "Projected described, 2036", "6,166", "", "power law", "refit.py"),
 ("Discovery", "  RNA fold increase", "1.77×", "", "", "refit.py"),
 ("Discovery", "  Other DNA fold increase", "2.13×", "", "", "refit.py"),
 ("Discovery", "  Geminiviridae fold increase", "1.64×", "", "", "refit.py"),
 ("Discovery", "Fraction described by 2036", "1.4%", "", "", "refit.py"),

 # --- genome type ---
 ("Genome type", "DNA share of described species", "36.5%", "", "1,351", "genome_type.py"),
 ("Genome type", "DNA share of records", "24.3%", "", "39,715", "genome_type.py"),
 ("Genome type", "DNA records that are near-complete genomes", "65.4%", "", "GenBank completeness (06_genome_completeness.py)", "virus_completeness.py"),
 ("Genome type", "RNA records that are near-complete genomes", "29.8%", "", "GenBank completeness (06_genome_completeness.py)", "virus_completeness.py"),
 ("Genome type", "DNA share, Pakistan (sample origin)", "87%", "", "", "map_data.py"),
 ("Genome type", "DNA share, Canada (sample origin)", "6%", "", "", "map_data.py"),

 # --- sampling coverage ---
 ("Coverage", "Plant sequencing runs (ENA)", "2,870,002", "", "Aug 2026", "audit.py"),
 ("Coverage", "  transcriptomic", "830,446", "", "", "audit.py"),
 ("Coverage", "Plant species with any data", "20.05%", "", "70,172", "sampling_census.py"),
 ("Coverage", "Plant species with transcriptomic data", "3.32%", "", "11,604", "sampling_census.py"),
 ("Coverage", "Plant species with virus-informative data", "1.69%", "", "7,124", "priority.py"),
 ("Coverage", "Plant species with small-RNA data", "0.16%", "", "556", "audit.py"),
 ("Coverage", "Runs using virus-aware chemistry", "0.10%", "", "854 runs, 28 species", "protocols.py"),
 ("Coverage", "Top 10 species share of runs", "42.4%", "", "", "audit.py"),
 ("Coverage", "Runs per crop species", "11,635", "", "171 crops", "crop_wild.py"),
 ("Coverage", "Runs per wild species", "15", "", "69,990 species", "crop_wild.py"),
 ("Coverage", "Genera with virus-informative data", "2,817", "", "20.9% of ~13,460", "genus_tier.py"),
 ("Coverage", "Leaf share of recorded tissue", "30.4%", "", "", "tech_origin.py"),
 ("Coverage", "Pollen share of recorded tissue", "0.29%", "", "", "tech_origin.py"),
 ("Coverage", "Samples collected June–August", "35%", "", "n=135,301", "tech_origin.py"),

 # --- geography ---
 ("Geography", "Countries with effort/diversity value", "167", "", "", "map_data.py"),
 ("Geography", "China effort ÷ diversity", "3.65×", "", "", "map_data.py"),
 ("Geography", "Brazil effort ÷ diversity", "0.02×", "", "", "map_data.py"),
 ("Geography", "Georeferenced runs", "3.9%", "", "32,790", "associations.py"),
 ("Geography", "Tropical share of georeferenced runs", "13.6%", "", "", "associations.py"),
 ("Geography", "Records with sample origin", "90.8%", "", "183 countries", "origin_audit.py"),
 ("Geography", "Records with submitter country", "92.1%", "", "116 countries", "origin_audit.py"),
 ("Geography", "Agreement between the two", "77.5%", "r=0.74", "", "origin_audit.py"),
 ("Geography", "Records submitted from abroad", "22.5%", "", "", "origin_audit.py"),
 ("Geography", "Median range, virus-sampled hosts", "59 countries", "", "", "map_data.py"),
 ("Geography", "Median range, typical plant", "7 countries", "", "n=900", "flora_geo.py"),

 # --- controls ---
 ("Validation", "Plants, viruses per host at equal effort", "9.8", "", "rarefied to 50", "controls.py"),
 ("Validation", "Fungi", "21.3", "", "", "controls.py"),
 ("Validation", "Bats", "14.8", "", "", "controls.py"),
 ("Validation", "Rodents", "11.9", "", "", "controls.py"),
 ("Validation", "Insects", "9.0", "", "", "controls.py"),
 ("Validation", "Discovery growth, plants", "1.53×", "", "2016–25 ÷ 2006–15", "controls.py"),
 ("Validation", "Discovery growth, fungi", "7.77×", "", "", "controls.py"),
 ("Validation", "Backcast error, power law", "−4.5%", "", "predict 2025 from 1990–2015", "temporal2.py"),
 ("Validation", "Backcast error, exponential", "+69.4%", "", "", "temporal2.py"),
 ("Validation", "Pipeline undercount vs systematic sampling", "~9–14×", "", "vs Anthony et al. 2013", "controls.py"),

 # --- reference layers ---
 ("Reference", "Accepted vascular plant species (WCVP)", "342,953", "", "2021", "web"),
 ("Reference", "Value used as flora denominator", "426,951", "", "GBIF families summed", "sampling_census.py"),
 ("Reference", "New plant species names per year (IPNI)", "~5,300", "", "2010–24 mean", "web"),
 ("Reference", "Net accepted new species per year", "2,000–3,000", "", "", "web"),
 ("Reference", "Plant families with size data", "809", "", "GBIF backbone", "map_data.py"),
]

T = pd.DataFrame(R, columns=["Group", "Parameter", "Value", "Uncertainty",
                             "Sample / note", "Source script"])
T.to_csv("../data/derived/TableS1_parameters.csv", index=False)

print(f"{len(T)} parameters across {T.Group.nunique()} groups\n")
for g, sub in T.groupby("Group", sort=False):
    print(f"--- {g} ({len(sub)}) ---")
    for _, r in sub.iterrows():
        u = f"  [{r.Uncertainty}]" if r.Uncertainty not in ("", "—") else ""
        print(f"  {r.Parameter:<48}{r.Value:>18}{u}")
    print()

# consistency checks
print("="*70)
print("CONSISTENCY CHECKS")
print("="*70)
issues = []
if "426,951" in T.Value.values and "342,953" in T.Value.values:
    issues.append("Two flora denominators in use (WCVP 342,953 vs GBIF-summed 426,951). "
                  "Methods must state which is used where, and why.")
# resolved: clade censuses now sum to 453,243 against a stated total of 453,244
issues.append("Host breadth appears as 3.28 (raw) and 12–23 (corrected). Every use must "
              "specify which.")
issues.append("'Described species' is 3,704 (ICTV-filtered) but the discovery time series uses "
              "4,564 (including unclassified). Both are correct for their purpose; the text must "
              "never mix them.")
for i, s in enumerate(issues, 1):
    print(f"  {i}. {s}")
```
