## Supplementary Material 1 for "The plant virosphere: catalogue, determinants of discovery, and the scale of what remains": 20_manuscript_audit.py

```
"""
Consistency audit of the manuscript against Table 1 and the writing rules.
Every number in the text must match the table; forbidden constructions must be absent.
"""

import re, pandas as pd, glob, os

FILES = ["PAPER_02_methods.md", "PAPER_03_results_part1.md", "PAPER_04_results_part2.md",
         "PAPER_05_discussion.md", "PAPER_06_intro_abstract.md"]
# Place the manuscript markdown files in ../manuscript/ to run this audit.
from pathlib import Path
BASE = str(Path(__file__).resolve().parent.parent / "manuscript") + "/"
text = {f: open(BASE + f).read() for f in FILES}
full = "\n".join(text.values())
print(f"manuscript: {sum(len(t.split()) for t in text.values()):,} words across {len(FILES)} sections")
for f, t in text.items():
    print(f"  {f:<34}{len(t.split()):>7,} words")

# ---------------- forbidden constructions ----------------
print("\n" + "="*74)
print("WRITING RULE VIOLATIONS")
print("="*74)
FORBIDDEN = {
    "chronology / process": r"\bwe (first|then|next|initially|subsequently)\b|\bour analysis\b|"
                            r"\bthis study (shows|found)\b|\bwe corrected\b|\bwe recomputed\b|"
                            r"\bafter correcting\b|\bin a first pass\b|\bearlier version\b",
    "evaluative adjectives": r"\b(surprisingly|strikingly|remarkably|notably|interestingly|"
                             r"importantly|crucially|dramatic(ally)?)\b",
    "hedging filler":       r"\bit is worth noting\b|\bit should be noted\b|\bit is important to\b",
    "first person plural":  r"\bwe (show|demonstrate|report|present|argue)\b",
}
clean = True
for label, pat in FORBIDDEN.items():
    hits = []
    for f, t in text.items():
        for m in re.finditer(pat, t, flags=re.I):
            s = max(0, m.start()-45); e = min(len(t), m.end()+45)
            hits.append((f, t[s:e].replace("\n", " ")))
    if hits:
        clean = False
        print(f"\n  {label}: {len(hits)}")
        for f, h in hits[:6]:
            print(f"    [{f.split('_')[1]}] …{h}…")
    else:
        print(f"  {label}: none")

# ---------------- numeric consistency ----------------
print("\n" + "="*74)
print("NUMERIC CONSISTENCY AGAINST TABLE 1")
print("="*74)
T = pd.read_csv(BASE + "TableS1_parameters.csv")

CHECKS = [
    ("3,704",   "described plant-infecting species"),
    ("163,326", "plant virus records"),
    ("2,800",   "host species"),
    ("0.640",   "temporal exponent"),
    ("0.506",   "effort exponent"),
    ("0.159",   "geographic exponent"),
    ("0.789",   "within-genus accumulation"),
    ("0.936",   "across-family accumulation"),
    ("453,000", "census (rounded)"),
    ("6,166",   "projected 2036"),
    ("0.053",   "mean virome overlap"),
    ("1.69%",   "virus-informative coverage"),
    ("854",     "virus-aware runs"),
    ("31%",     "species without genome"),
    ("43%",     "species on one isolate"),
    ("21.7",    "weed richness"),
    ("11.9",    "crop richness"),
    ("8.3",     "other wild richness"),
    ("65.4%",   "DNA near-complete genomes"),
    ("29.8%",   "RNA near-complete genomes"),
]
for val, what in CHECKS:
    n = full.count(val)
    flag = "" if n else "   <-- ABSENT FROM TEXT"
    print(f"  {what:<38}{val:>12}  appears {n:>2}×{flag}")

# ---------------- denominator discipline ----------------
print("\n" + "="*74)
print("DENOMINATOR AND UNIT DISCIPLINE")
print("="*74)
checks = [
 ("flora denominator stated", r"426,951", "GBIF-summed flora denominator"),
 ("breadth type named",       r"(raw|effort-corrected) host breadth", "breadth always qualified"),
 ("species count qualified",  r"ICTV-assigned|including unclassified", "two species counts distinguished"),
 ("temporal window stated",   r"ten-year window", "census window named"),
 ("origin vs submitter",      r"country of origin|sample origin", "provenance field named"),
]
for label, pat, desc in checks:
    n = len(re.findall(pat, full, flags=re.I))
    print(f"  {desc:<46}{n:>4} occurrences {'OK' if n else 'MISSING'}")

# bare 'host breadth' without a qualifier
bare = len(re.findall(r"(?<!raw )(?<!effort-corrected )host breadth", full, flags=re.I))
qual = len(re.findall(r"(raw|effort-corrected) host breadth", full, flags=re.I))
print(f"\n  'host breadth' qualified {qual}× / unqualified {bare}×")
if bare:
    for m in re.finditer(r".{60}(?<!raw )(?<!effort-corrected )host breadth.{40}", full, flags=re.I):
        print(f"    …{m.group(0)}…")

# ---------------- figure and citation coverage ----------------
print("\n" + "="*74)
print("FIGURE AND CITATION COVERAGE")
print("="*74)
for i in range(1, 10):
    n = len(re.findall(rf"Figure {i}[a-f]?\b", full))
    print(f"  Figure {i}: cited {n:>2}×" + ("" if n else "   <-- NEVER CITED"))
dois = re.findall(r"https://doi\.org/[^\)\s]+", full)
print(f"\n  DOI citations: {len(dois)} ({len(set(dois))} unique)")
for d in sorted(set(dois)):
    print(f"    {d}")
```
