## Supplementary Material 1 for "The plant virosphere: catalogue, determinants of discovery, and the scale of what remains": 21_mining_latency.py

```
#!/usr/bin/env python3
"""
21_mining_latency.py — interval between public release of source sequence data
and description of the virus assembled from it.

Third Party Annotation (TPA:assembly) records are, by definition, assembled from
data already in the public archive rather than from newly generated reads, and
they carry a DBLINK to their source SRA run. The GenBank release date of the TPA
record therefore dates the description; the SRA run's public-release date dates
the data. Their difference is the data-mining latency.

Inputs : plant-infecting virus family list (01_curation/family_list.txt)
Outputs: data/derived/TableS4_mining_latency.csv
         (consumed by 03_figures for Figure 10)

Notes
-----
This measures latency *within* the re-mining mode. It does not estimate the
fraction of all plant virus description attributable to re-mining, for which
TPA records are not a representative sample.
"""

import csv
import io
import os
import re
import sys
import time
import urllib.parse
import urllib.request
from datetime import datetime

EUTILS = "https://eutils.ncbi.nlm.nih.gov/entrez/eutils"
RUNINFO = "https://trace.ncbi.nlm.nih.gov/Traces/sra-db-be/runinfo"
API_KEY = os.environ.get("NCBI_API_KEY", "")
PAUSE = 0.12 if API_KEY else 0.40

HERE = os.path.dirname(os.path.abspath(__file__))
ROOT = os.path.dirname(HERE)
FAMILY_FILE = os.path.join(ROOT, "01_curation", "family_list.txt")
OUT = os.path.join(ROOT, "data", "derived", "TableS4_mining_latency.csv")


def get(url, params, retries=4):
    if API_KEY:
        params = dict(params, api_key=API_KEY)
    full = url + "?" + urllib.parse.urlencode(params)
    for attempt in range(retries):
        try:
            with urllib.request.urlopen(full, timeout=120) as r:
                return r.read().decode("utf-8", "replace")
        except Exception as exc:  # transient NCBI 5xx / timeouts are common
            if attempt == retries - 1:
                raise
            sys.stderr.write(f"  retry {attempt + 1} ({exc})\n")
            time.sleep(2 ** attempt)
    return ""


def families():
    if os.path.exists(FAMILY_FILE):
        return [l.strip() for l in open(FAMILY_FILE) if l.strip() and not l.startswith("#")]
    # fallback: the plant-infecting families carrying TPA records
    return """Alphaflexiviridae Amalgaviridae Betaflexiviridae Bromoviridae Closteroviridae
    Endornaviridae Geminiviridae Genomoviridae Kitaviridae Luteoviridae Mayoviridae
    Nanoviridae Partitiviridae Phenuiviridae Potyviridae Rhabdoviridae Secoviridae
    Solemoviridae Tolecusatellitidae Tombusviridae Tospoviridae Totiviridae
    Tymoviridae Virgaviridae""".split()


def esearch_tpa(family, retmax=5000):
    """UIDs of TPA:assembly nucleotide records within one virus family."""
    term = f'"{family}"[Organism] AND "TPA:assembly"[Keyword]'
    xml = get(f"{EUTILS}/esearch.fcgi",
              {"db": "nuccore", "term": term, "retmax": retmax, "retmode": "xml"})
    time.sleep(PAUSE)
    return re.findall(r"<Id>(\d+)</Id>", xml)


def efetch_records(uids, chunk=200):
    """GenBank flat files for a list of UIDs, yielded one record at a time."""
    for i in range(0, len(uids), chunk):
        gb = get(f"{EUTILS}/efetch.fcgi",
                 {"db": "nuccore", "id": ",".join(uids[i:i + chunk]),
                  "rettype": "gb", "retmode": "text"})
        time.sleep(PAUSE)
        for rec in gb.split("\n//\n"):
            if rec.strip():
                yield rec


def parse_record(rec):
    """Accession, GenBank release date, organism, and linked SRA run."""
    m = re.search(r"^LOCUS\s+(\S+).*?(\d{2}-[A-Z]{3}-\d{4})", rec, re.M)
    if not m:
        return None
    acc, date = m.group(1), m.group(2)
    org = re.search(r"^\s+ORGANISM\s+(.+)$", rec, re.M)
    runs = re.findall(r"\b([DES]RR\d+)\b", rec)
    if not runs:
        return None
    return {
        "accession": acc,
        "genbank_date": datetime.strptime(date, "%d-%b-%Y").date().isoformat(),
        "organism": org.group(1).strip() if org else "",
        "sra_run": runs[0],
    }


def run_release_dates(runs, chunk=100):
    """Public-release date per SRA run, via the SRA run-info service."""
    out = {}
    runs = sorted(set(runs))
    for i in range(0, len(runs), chunk):
        block = runs[i:i + chunk]
        txt = get(RUNINFO, {"acc": ",".join(block), "retmode": "csv"})
        time.sleep(PAUSE)
        rdr = csv.DictReader(io.StringIO(txt))
        for row in rdr:
            run = row.get("Run") or ""
            rel = (row.get("ReleaseDate") or "")[:10]
            if run and rel:
                out[run] = rel
    return out


def main():
    records = []
    for fam in families():
        uids = esearch_tpa(fam)
        sys.stderr.write(f"{fam}: {len(uids)} TPA UIDs\n")
        if not uids:
            continue
        for rec in efetch_records(uids):
            parsed = parse_record(rec)
            if parsed:
                parsed["family"] = fam
                records.append(parsed)

    sys.stderr.write(f"records with a linked source run: {len(records)}\n")
    dates = run_release_dates([r["sra_run"] for r in records])

    rows = []
    for r in records:
        rel = dates.get(r["sra_run"])
        if not rel:
            continue
        try:
            d0 = datetime.fromisoformat(rel).date()
            d1 = datetime.fromisoformat(r["genbank_date"]).date()
        except ValueError:
            continue
        lag = (d1 - d0).days / 365.25
        if lag < 0:  # description predating release: metadata error, dropped
            continue
        rows.append({
            "acc": r["accession"],
            "organism": r["organism"],
            "gb_year": d1.year,
            "run_year": d0.year,
            "lag": d1.year - d0.year,
        })

    os.makedirs(os.path.dirname(OUT), exist_ok=True)
    with open(OUT, "w", newline="") as fh:
        w = csv.DictWriter(fh, fieldnames=list(rows[0].keys()))
        w.writeheader()
        w.writerows(rows)

    lags = sorted(r["lag"] for r in rows)
    n = len(lags)
    median = lags[n // 2] if n % 2 else (lags[n // 2 - 1] + lags[n // 2]) / 2
    sys.stderr.write(
        f"n = {n}; median latency {median:.1f} y; "
        f">=3 y {sum(l >= 3 for l in lags) / n:.0%}; "
        f">=5 y {sum(l >= 5 for l in lags) / n:.0%}\n")


if __name__ == "__main__":
    main()
```
