## Supplementary Material 1 for "The plant virosphere: catalogue, determinants of discovery, and the scale of what remains": build_figures.sh

```
#!/bin/bash
# Builds the ten-figure set, plus the supplementary strategy figure.
# Each script resolves its inputs relative to its own location
# (../data/derived and ../data/reference) and writes PNG (400 dpi) + PDF here.
#
# NOTE: figdata.py is NOT run here. It regenerates data/derived/figdata.json from
# the raw GenBank table and the NCBI taxonomy dump (rankedlineage.dmp), which are
# retrieved by 00_retrieval and are not redistributed in this package. The shipped
# figdata.json, Table1_census.csv and TableS1_parameters.csv carry the current
# census; the figure scripts read their census values from those files.
set -euo pipefail
cd "$(dirname "$0")"

python3 fig_set_a.py        # Figures 1, 2, 4
python3 fig_set_b.py        # Figure 8
python3 fig56_new.py        # Figures 5, 6
python3 fig7_map.py         # Figure 7
python3 fig39_new.py        # Figures 3, 9
python3 fig10_latency.py    # Figure 10
python3 review_fig.py       # Figure S1 (supplementary)

echo "ten figures built"
```
