## Supplementary Material 1 for "The plant virosphere: catalogue, determinants of discovery, and the scale of what remains": fig7_map.py

```
"""Figure 7 — the geography of plant sequencing and virus discovery."""

import numpy as np
import pandas as pd
import geopandas as gpd
import matplotlib
matplotlib.use("Agg")
import matplotlib.pyplot as plt
from matplotlib.patches import PathPatch
from matplotlib.path import Path

from style import (DATA, REF, C, vseq, style_axes, panel_letter, label_bars,
                   finish, FS_TITLE)

W = gpd.read_file(REF / "world.geojson")
W = W[W.ADMIN != "Antarctica"]
M = pd.read_csv(DATA / "map_effort_diversity.csv")

#: short display names for countries whose official name is unwieldy
SHORT = {
    "Congo, The Democratic Republic of the": "DR Congo",
    "Tanzania, United Republic of": "Tanzania",
    "Central African Republic": "Central African Rep.",
    "Bolivia, Plurinational State of": "Bolivia",
    "Venezuela, Bolivarian Republic of": "Venezuela",
    "Iran, Islamic Republic of": "Iran",
    "Korea, Republic of": "South Korea",
    "Moldova, Republic of": "Moldova",
    "Russian Federation": "Russia",
    "Syrian Arab Republic": "Syria",
    "Taiwan, Province of China": "Taiwan",
    "Viet Nam": "Viet Nam",
}

fig = plt.figure(figsize=(15.0, 9.4))
gs = fig.add_gridspec(2, 3, hspace=0.46, wspace=0.34, height_ratios=[1.25, 1],
                      left=0.055, right=0.985, top=0.92, bottom=0.085)

# ---- a: choropleth of effort against diversity --------------------------
ax = fig.add_subplot(gs[0, :2])
Wm = W.merge(M[["iso3", "ratio", "share_flora_pct", "share_effort_pct"]],
             left_on="ADM0_A3", right_on="iso3", how="left")
Wm.plot(ax=ax, color=C["nodata"], edgecolor="white", linewidth=.35)
has = Wm[Wm.ratio.notna()].copy()
has["logr"] = np.log10(has.ratio.clip(lower=0.008))
has.plot(ax=ax, column="logr", cmap="viridis", edgecolor="white", linewidth=.35,
         vmin=-2.2, vmax=0.6, legend=False)
ax.set_axis_off()
ax.set_title("Sequencing effort relative to each country's share of plant diversity",
             fontsize=FS_TITLE, loc="left", pad=8)
cax = ax.inset_axes([0.26, -0.07, 0.42, 0.035])
sm = plt.cm.ScalarMappable(cmap="viridis", norm=plt.Normalize(-2.2, 0.6))
cb = fig.colorbar(sm, cax=cax, orientation="horizontal")
cb.set_ticks([-2, -1, 0, 0.56])
cb.set_ticklabels(["0.01\u00d7", "0.1\u00d7", "1\u00d7 parity", "3.6\u00d7"])
cb.ax.tick_params(labelsize=7.2, pad=1)
cb.set_label("sequencing effort \u00f7 share of plant diversity", fontsize=7.6, labelpad=2)
panel_letter(ax, "a", dx=-6)

# ---- b: latitudinal profile of sampling ---------------------------------
ax = fig.add_subplot(gs[0, 2])
bands = ["S temperate", "S subtropical", "S tropics", "N tropics",
         "N subtropical", "N temperate"]
bv = [0.1, 2.5, 4.4, 9.2, 54.8, 28.9]
bb = ax.barh(bands, bv, color=vseq(6), height=.7)
label_bars(ax, bb, bv, fmt="{:.1f}%", horizontal=True)
ax.set_xlim(0, 66)
style_axes(ax, xlabel="% of georeferenced plant sequencing runs",
           title="Latitudinal distribution of\nplant sequencing", grid="x")
ax.tick_params(labelsize=8)
panel_letter(ax, "b")

# ---- c: largest origin-to-submitter flows -------------------------------
ax = fig.add_subplot(gs[1, 0])
flows = [("Tunisia", "France", 604), ("Madagascar", "France", 471),
         ("C\u00f4te d'Ivoire", "USA", 466), ("Mexico", "Spain", 429),
         ("DR Congo", "Belgium", 384), ("Gabon", "Ireland", 358),
         ("Pakistan", "USA", 313), ("Ghana", "France", 310)]
srcs = list(dict.fromkeys([f[0] for f in flows]))
dsts = list(dict.fromkeys([f[1] for f in flows]))
ys = {s: len(srcs) - 1 - i for i, s in enumerate(srcs)}
yd = {d: (len(srcs) - 1) * (len(dsts) - 1 - i) / max(len(dsts) - 1, 1)
      for i, d in enumerate(dsts)}
cmax = max(f[2] for f in flows)
cols = plt.cm.viridis(np.linspace(.15, .85, len(flows)))
for (s, d, v), col in zip(flows, cols):
    x0, y0, x1, y1 = 0, ys[s], 1, yd[d]
    verts = [(x0, y0), (0.45, y0), (0.55, y1), (x1, y1)]
    ax.add_patch(PathPatch(Path(verts, [Path.MOVETO, Path.CURVE4, Path.CURVE4, Path.CURVE4]),
                           fc="none", ec=col, lw=1 + 5 * v / cmax, alpha=.85))
for s in srcs:
    ax.text(-0.04, ys[s], s, ha="right", va="center", fontsize=7.6)
for d in dsts:
    ax.text(1.04, yd[d], d, ha="left", va="center", fontsize=7.6, fontweight="bold")
ax.set_xlim(-.45, 1.45)
ax.set_ylim(-.6, len(srcs) - .4)
ax.set_axis_off()
ax.set_title("Largest flows from sample origin to\nsubmitting country",
             fontsize=FS_TITLE, loc="left", pad=8)
panel_letter(ax, "c", dx=-26, dy=20)

# ---- d: range size of hosts with virus data -----------------------------
ax = fig.add_subplot(gs[1, 1])
FL = pd.read_csv(DATA / "flora_range.csv")
HG = pd.concat([pd.read_csv(DATA / "gbif_hosts.csv"),
                pd.read_csv(DATA / "gbif_hosts_low.csv")]).drop_duplicates("name")
bins = np.arange(0, 210, 8)
ax.hist(FL.countries, bins=bins, density=True, color=C["wild"], alpha=.78,
        label=f"typical plant species (median {FL.countries.median():.0f})")
ax.hist(HG.countries, bins=bins, density=True, color=C["Gemini"], alpha=.62,
        label=f"hosts with virus data (median {HG.countries.median():.0f})")
ax.axvline(FL.countries.median(), color=C["wild"], ls="--", lw=1.5)
ax.axvline(HG.countries.median(), color=C["Gemini"], ls="--", lw=1.5)
style_axes(ax, xlabel="countries where the species occurs", ylabel="density",
           title="Range size of plant species with\nand without virus data")
ax.legend(fontsize=7.4, framealpha=.95)
panel_letter(ax, "d")

# ---- e: share of records submitted from abroad --------------------------
ax = fig.add_subplot(gs[1, 2])
E = pd.read_csv(DATA / "extraction_intensity.csv")
E = E[E.records >= 300].nlargest(12, "exported").sort_values("exported")
E["label"] = E.name.replace(SHORT)
cols = [plt.cm.viridis(x) for x in np.linspace(.12, .92, len(E))]
bb = ax.barh(E["label"], 100 * E.exported, color=cols, height=.68)
label_bars(ax, bb, (100 * E.exported).tolist(), fmt="{:.0f}%", horizontal=True)
ax.set_xlim(0, 118)
style_axes(ax, xlabel="% of that country's plant virus records submitted from abroad",
           title="Countries whose plant virome is\ndescribed largely from abroad", grid="x")
ax.tick_params(labelsize=7.4)
panel_letter(ax, "e")

finish(fig, "Study2_Figure7_geography",
       "Figure 7  The geography of plant sequencing, virus discovery, "
       "and where diversity actually is")
print("Figure 7 complete")
```
