## Supplementary Material 1 for "The plant virosphere: catalogue, determinants of discovery, and the scale of what remains": fig10_latency.py

```
"""Figure 10 — data-mining latency in plant virus discovery.

Input: data/derived/TableS4_mining_latency.csv (02_analysis/21_mining_latency.py).
"""

import numpy as np
import pandas as pd
import matplotlib
matplotlib.use("Agg")
import matplotlib.pyplot as plt
from matplotlib.lines import Line2D

from style import DATA, C, vseq, style_axes, panel_letter, finish, FS_ANNOT

T = pd.read_csv(DATA / "TableS4_mining_latency.csv")
T = T[T.lag >= 0]
med = float(T.lag.median())

fig = plt.figure(figsize=(12.6, 5.4))
gs = fig.add_gridspec(1, 2, wspace=0.26, left=0.070, right=0.985, top=0.84, bottom=0.135)

# ---- a: distribution of the latency --------------------------------------
ax = fig.add_subplot(gs[0, 0])
counts = T.lag.value_counts().sort_index()
ax.bar(counts.index, counts.values, color=vseq(len(counts)), width=.8)
ax.axvline(med, color=C["rule"], ls="--", lw=1.4, zorder=3)
ax.set_ylim(0, counts.max() * 1.12)
ax.set_xticks(range(int(counts.index.min()), int(counts.index.max()) + 1))
style_axes(ax, xlabel="years from source data release to virus description",
           ylabel="plant-virus TPA records",
           title="Distribution of data-mining latency")
ax.legend([Line2D([], [], color=C["rule"], ls="--", lw=1.4)],
          [f"median, {med:.0f} years"], fontsize=8, loc="upper right", framealpha=.95)
panel_letter(ax, "a")

# ---- b: year described against year the source data was released ---------
ax = fig.add_subplot(gs[0, 1])
grid = T.groupby(["run_year", "gb_year"]).size().reset_index(name="n")
sc = ax.scatter(grid.run_year, grid.gb_year, s=12 + 9 * grid.n,
                c=grid.n, cmap="viridis", alpha=.85, edgecolor="none", zorder=3)
lo = min(grid.run_year.min(), grid.gb_year.min()) - 1
hi = max(grid.run_year.max(), grid.gb_year.max()) + 1
xs = np.array([lo, hi])
ax.plot(xs, xs, ls="--", color=C["rule"], lw=1.2, zorder=2)
ax.plot(xs, xs + 5, ls=":", color=C["accent"], lw=1.6, zorder=2)
ax.set_xlim(lo, hi)
ax.set_ylim(lo, hi)
cb = plt.colorbar(sc, ax=ax, pad=.02)
cb.set_label("records", fontsize=8)
cb.ax.tick_params(labelsize=7)
style_axes(ax, xlabel="source sequencing run: year made public",
           ylabel="virus: year described (GenBank)",
           title="Description year against source-data year", grid="both")
ax.legend([Line2D([], [], color=C["rule"], ls="--", lw=1.2),
           Line2D([], [], color=C["accent"], ls=":", lw=1.6)],
          ["described in year of release", "5-year lag"],
          fontsize=7.8, loc="lower right", framealpha=.95)
panel_letter(ax, "b")

finish(fig, "Study2_Figure10_mining_latency",
       "Figure 10  Data-mining latency in plant virus discovery")
print(f"Figure 10 complete (n = {len(T)} TPA records, median latency {med:.0f} y)")
```
