## Supplementary Material 1 for "The plant virosphere: catalogue, determinants of discovery, and the scale of what remains": fig39_new.py

```
"""Figures 3 and 9."""

import numpy as np
import pandas as pd
import geopandas as gpd
import matplotlib
matplotlib.use("Agg")
import matplotlib.pyplot as plt
from matplotlib.lines import Line2D
from matplotlib.patches import Patch

from style import (DATA, REF, C, vseq, style_axes, panel_letter, label_bars,
                   label_points, finish, FS_TITLE, FS_ANNOT)

W = gpd.read_file(REF / "world.geojson")
W = W[W.ADMIN != "Antarctica"]
cc = pd.read_csv(DATA / "map_dna_ctry.csv")        # DNA share by sample origin

# ======================================================================
# Figure 3
# ======================================================================
fig = plt.figure(figsize=(15.0, 9.0))
gs = fig.add_gridspec(2, 3, hspace=0.46, wspace=0.32, height_ratios=[1, 1.18],
                      left=0.060, right=0.985, top=0.91, bottom=0.085)

# ---- a: share of species and of records by genome type ------------------
ax = fig.add_subplot(gs[0, 0])
x = np.arange(2)
w = .36
dna = [36.5, 24.3]
rna = [63.5, 75.7]
b1 = ax.bar(x - w / 2, dna, w, color=C["DNA"], label="DNA")
b2 = ax.bar(x + w / 2, rna, w, color=C["RNA"], label="RNA")
label_bars(ax, b1, dna, fmt="{:.1f}%")
label_bars(ax, b2, rna, fmt="{:.1f}%")
ax.set_xticks(x)
ax.set_xticklabels(["described\nspecies", "sequence\nrecords"], fontsize=8.8)
ax.set_ylim(0, 95)
style_axes(ax, ylabel="percentage",
           title="Share of species and of records,\nby genome type")
ax.legend(fontsize=8.2, loc="upper left", framealpha=.95)
panel_letter(ax, "a")

# ---- b: completeness by genome type -------------------------------------
ax = fig.add_subplot(gs[0, 1])
vals = [65.4, 29.8]
ax.bar(["DNA", "RNA"], vals, color=[C["DNA"], C["RNA"]], width=.5)
ax.set_ylim(0, 80)
style_axes(ax, ylabel="% of records that are near-complete genomes",
           title="Record completeness by genome\ntype")
panel_letter(ax, "b")

# ---- c: description rate by period and genome type ----------------------
ax = fig.add_subplot(gs[0, 2])
per = ["1995\u2013\n2004", "2005\u2013\n2011", "2012\u2013\n2017", "2018\u2013\n2025"]
dv = [16, 59, 68, 43]
rv = [27, 55, 58, 159]
x2 = np.arange(4)
w2 = .36
b1 = ax.bar(x2 - w2 / 2, dv, w2, color=C["DNA"], label="DNA")
b2 = ax.bar(x2 + w2 / 2, rv, w2, color=C["RNA"], label="RNA")
label_bars(ax, b1, dv, fmt="{:.0f}")
label_bars(ax, b2, rv, fmt="{:.0f}")
ax.set_xticks(x2)
ax.set_xticklabels(per, fontsize=8.2)
ax.set_ylim(0, 195)
style_axes(ax, ylabel="new species described per year",
           title="Description rate by period and\ngenome type")
ax.legend(fontsize=8.2, loc="upper left", framealpha=.95)
panel_letter(ax, "c")

# ---- d: choropleth of DNA share by sample origin ------------------------
ax = fig.add_subplot(gs[1, :2])
Wm = W.merge(cc[["iso3", "pct_DNA", "total"]], left_on="ADM0_A3", right_on="iso3",
             how="left")
Wm.plot(ax=ax, color=C["nodata"], edgecolor="white", linewidth=.35)
Wm[Wm.pct_DNA.notna()].plot(ax=ax, column="pct_DNA", cmap="viridis", edgecolor="white",
                            linewidth=.35, vmin=0, vmax=90)
ax.set_axis_off()
ax.set_title("Share of a country's plant virus records that are DNA viruses, "
             "by sample origin", fontsize=FS_TITLE, loc="left", pad=8)
cax = ax.inset_axes([0.26, -0.07, 0.42, 0.035])
sm = plt.cm.ScalarMappable(cmap="viridis", norm=plt.Normalize(0, 90))
cb = fig.colorbar(sm, cax=cax, orientation="horizontal")
cb.set_label("% of virus records that are DNA viruses", fontsize=7.6, labelpad=2)
cb.ax.tick_params(labelsize=7.2, pad=1)
panel_letter(ax, "d", dx=-6)

# ---- e: decadal growth by virus family ----------------------------------
ax = fig.add_subplot(gs[1, 2])
fams = ["Fiersviridae", "Amalgaviridae", "Phenuiviridae", "Rhabdoviridae",
        "Genomoviridae", "Secoviridae", "Solemoviridae", "Betaflexiviridae",
        "Closteroviridae", "Caulimoviridae", "Potyviridae", "Tolecusatellitidae",
        "Geminiviridae"]
gr = [43.0, 17.5, 10.5, 8.25, 6.2, 3.83, 2.71, 2.56, 1.87, 1.47, 1.10, 0.50, 0.52]
norm = plt.Normalize(np.log10(min(gr)), np.log10(max(gr)))
cols = [plt.cm.viridis(norm(np.log10(g))) for g in gr]
ax.set_xscale("log")
yy = np.arange(len(fams))[::-1]
ax.hlines(yy, 1, gr, color=[c for c in cols], lw=2.0, zorder=2)
ax.scatter(gr, yy, s=55, color=cols, zorder=3)
ax.axvline(1, color=C["rule"], lw=1.3, zorder=1)
ax.set_yticks(yy)
ax.set_yticklabels(fams)
ax.set_ylim(-0.8, len(fams) - 0.2)
ax.set_xlim(0.3, 130)
for g, yv in zip(gr, yy):
    right = g >= 1
    ax.annotate(f"{g:.1f}\u00d7", xy=(g, yv), xytext=(6 if right else -6, 0),
                textcoords="offset points", va="center",
                ha="left" if right else "right",
                fontsize=7.4, color=C["label"])
style_axes(ax, xlabel="species described 2016\u201325 \u00f7 2006\u201315",
           title="Decadal growth in description,\nby virus family", grid="x")
ax.tick_params(labelsize=7.4)
panel_letter(ax, "e")

finish(fig, "Study2_Figure3_dna_rna_economies",
       "Figure 3  DNA and RNA plant viruses are discovered by different methods, "
       "in different countries")

# ======================================================================
# Figure 9
# ======================================================================
fig = plt.figure(figsize=(14.2, 8.6))
gs = fig.add_gridspec(2, 3, hspace=0.62, wspace=0.36,
                      left=0.070, right=0.985, top=0.90, bottom=0.095)

# ---- a: discovery per unit of sequencing, by host -----------------------
ax = fig.add_subplot(gs[0, 0])
hosts = ["A. thaliana", "O. sativa", "Z. mays", "T. aestivum", "G. max",
         "S. tuberosum", "V. vinifera", "S. lycopersicum"]
vals = [0.04, 0.35, 0.43, 0.64, 2.84, 3.33, 6.44, 9.49]
ax.set_xscale("log")
yy = np.arange(len(hosts))[::-1]
ax.scatter(vals, yy, s=85, color=vseq(8), zorder=3)
ax.set_yticks(yy)
ax.set_yticklabels(hosts)
ax.set_ylim(-0.8, len(hosts) - 0.2)
ax.set_xlim(0.02, 40)
for v, yv in zip(vals, yy):
    ax.annotate(f"{v:g}", xy=(v, yv), xytext=(7, 0),
                textcoords="offset points", va="center", ha="left",
                fontsize=FS_ANNOT, color=C["label"])
style_axes(ax, xlabel="virus species described per 1,000 sequencing runs",
           title="Virus discovery per unit of\nsequencing, by host species", grid="both")
ax.tick_params(labelsize=7.8)
panel_letter(ax, "a")

# ---- b: host-exclusive viruses ------------------------------------------
ax = fig.add_subplot(gs[0, 1])
hh = ["A. thaliana", "N. glutinosa", "S. nigrum", "N. benthamiana", "N. tabacum",
      "C. quinoa", "S. lycopersicum", "V. vinifera", "D. chinensis"]
uu = [0, 0, 3, 8, 11, 21, 33, 43, 67]
cols = [plt.cm.viridis(x) for x in np.linspace(.05, .9, len(uu))]
bb = ax.barh(hh[::-1], uu[::-1], color=cols[::-1], height=.68)
ax.axvline(15, color=C["rule"], ls=":", lw=1.3, zorder=1)
label_bars(ax, bb, uu[::-1], fmt="{:.0f}%", horizontal=True)
ax.set_xlim(0, 86)
style_axes(ax, xlabel="% of the host's viruses found only in that host",
           title="Host-exclusive viruses, by host\nspecies", grid="x")
ax.legend([Line2D([], [], color=C["rule"], ls=":", lw=1.3)], ["15% threshold"],
          fontsize=7.4, loc="upper right", framealpha=.95)
ax.tick_params(labelsize=7.6)
panel_letter(ax, "b")

# ---- c: out-of-sample validation of growth models -----------------------
ax = fig.add_subplot(gs[0, 2])
mods = ["power law", "cubic", "quadratic", "logistic", "linear", "exponential"]
err = [-4.5, -8.7, -11.1, -45.8, -48.6, 69.4]
cols = [C["RNA"] if abs(e) < 15 else C["Gemini"] for e in err]
ax.axvspan(-15, 15, color=C["accent"], alpha=.12, zorder=0)
bb = ax.barh(mods[::-1], err[::-1], color=cols[::-1], height=.68, zorder=2)
ax.axvline(0, color=C["rule"], lw=1.4, zorder=3)
for b, e in zip(bb, err[::-1]):
    off = 4 if e >= 0 else -4
    ax.annotate(f"{e:+.0f}%", xy=(e, b.get_y() + b.get_height() / 2),
                xytext=(off, 0), textcoords="offset points", va="center",
                ha="left" if e >= 0 else "right",
                fontsize=FS_ANNOT, color=C["label"])
ax.set_xlim(-78, 100)
style_axes(ax, xlabel="error predicting 2025 from 1990\u20132015 data",
           title="Out-of-sample error of six growth\nmodels", grid="x")
ax.legend([Patch(facecolor=C["accent"], alpha=.45)], ["\u00b115% error"],
          fontsize=7.4, loc="upper left", framealpha=.95)
ax.tick_params(labelsize=8)
panel_letter(ax, "c")

# ---- d: global sequencing output ----------------------------------------
ax = fig.add_subplot(gs[1, 0])
E = pd.read_csv(DATA / "effort_series.csv")
ax.plot(E.year, E.all_runs / 1e6, "o-", color=C["Gemini"], lw=2.2, ms=5)
ax.axvline(2022, color=C["accent"], ls=":", lw=1.5, zorder=1)
ax.set_ylim(0, None)
style_axes(ax, xlabel="year", ylabel="ENA sequencing runs released (millions)",
           title="Annual global sequencing output")
ax.legend([Line2D([], [], color=C["accent"], ls=":", lw=1.5)], ["2022"],
          fontsize=7.6, loc="lower right", framealpha=.95)
panel_letter(ax, "d")

# ---- e: platform composition --------------------------------------------
ax = fig.add_subplot(gs[1, 1])
yrs = [2015, 2017, 2019, 2021, 2023, 2025]
ill = [97.1, 97.9, 97.1, 94.9, 91.0, 90.1]
chi = [0.02, 0.1, 1.3, 3.7, 7.8, 8.4]
lr = [0.1, 0.4, 0.9, 0.9, 1.0, 1.2]
ax.set_yscale("log")
for ser, lab, col, mk in [(ill, "Illumina", C["RNA"], "o"),
                          (chi, "BGISEQ / DNBSEQ", C["otherDNA"], "s"),
                          (lr, "long-read", C["accent"], "^")]:
    ax.plot(yrs, ser, marker=mk, ls="-", color=col, lw=2.2, ms=5, label=lab)
ax.set_ylim(0.01, 300)
style_axes(ax, xlabel="year", ylabel="% of plant transcriptomic runs",
           title="Platform composition of plant\ntranscriptomic runs", grid="both")
ax.legend(fontsize=7.6, loc="lower right", framealpha=.95, ncol=1)
panel_letter(ax, "e")

# ---- f: month of collection ----------------------------------------------
ax = fig.add_subplot(gs[1, 2])
mo = list(range(1, 13))
mv = [6, 5, 6, 8, 9, 11, 12, 12, 8, 9, 7, 7]
ax.bar(mo, mv, color=[plt.cm.viridis(v / 13) for v in mv], width=.75)
ax.axhline(100 / 12, color=C["rule"], ls="--", lw=1.3, zorder=3)
ax.set_xticks(mo)
ax.set_xticklabels(["Jan", "Feb", "Mar", "Apr", "May", "Jun", "Jul", "Aug",
                    "Sep", "Oct", "Nov", "Dec"], fontsize=7.4, rotation=45, ha="right")
ax.set_ylim(0, 15)
style_axes(ax, xlabel="month of collection", ylabel="% of dated samples",
           title="Month of collection of dated\nplant sequencing runs")
ax.legend([Line2D([], [], color=C["rule"], ls="--", lw=1.3)],
          ["uniform expectation (8.3%)"], fontsize=7.4, loc="upper right",
          framealpha=.95)
panel_letter(ax, "f")

finish(fig, "Study2_Figure9_validation",
       "Figure 9  Validation: what drives discovery, what the controls show, "
       "and how the projections were tested")
print("Figures 3, 9 complete")
```
