## Supplementary Material 1 for "The plant virosphere: catalogue, determinants of discovery, and the scale of what remains": fig56_new.py

```
"""Figures 5 and 6."""

import json
from collections import Counter

import numpy as np
import pandas as pd
import squarify
import matplotlib
matplotlib.use("Agg")
import matplotlib.pyplot as plt
from matplotlib.lines import Line2D
from matplotlib.patches import Patch

from style import (DATA, C, vseq, style_axes, panel_letter, label_bars,
                   finish, FS_TITLE, FS_ANNOT)
from taxlists import CROPS, WEEDS

D = json.load(open(DATA / "figdata.json"))
G = pd.read_csv(DATA / "virus_genometype.csv", low_memory=False)
G["host_sp"] = (G.host.astype(str).str.replace("(", " ", regex=False)
                .str.split().str[:2].str.join(" "))
G = G[~G.host_sp.str.contains(r"sp\.|nan|unidentified|environmental", case=False, na=True)]
G["cls"] = np.where(G.host_sp.isin(CROPS), "crop",
                    np.where(G.host_sp.isin(WEEDS), "weed", "wild"))


# ======================================================================
# Figure 5
# ======================================================================
def nested_matrix(ax):
    hv = {h: set(g.species) for h, g in G.groupby("host_sp") if g.species.nunique() >= 8}
    hosts = sorted(hv, key=lambda h: -len(hv[h]))[:70]
    prev = Counter()
    for h in hosts:
        for v in hv[h]:
            prev[v] += 1
    viruses = [v for v, _ in prev.most_common(320)]
    Mx = np.zeros((len(hosts), len(viruses)))
    for i, h in enumerate(hosts):
        for j, v in enumerate(viruses):
            if v in hv[h]:
                Mx[i, j] = 1
    cls = [("crop" if h in CROPS else "weed" if h in WEEDS else "wild") for h in hosts]
    rgb = np.ones(Mx.shape + (4,))
    for i, c in enumerate(cls):
        col = np.array(C[c])
        for j in range(Mx.shape[1]):
            rgb[i, j] = col if Mx[i, j] else np.array([1, 1, 1, 0.06])
    ax.imshow(rgb, aspect="auto", interpolation="nearest")
    ax.set_xlabel("virus species, ordered by number of hosts", fontsize=9)
    ax.set_ylabel("host species, ordered by virome size", fontsize=9)
    ax.set_xticks([0, 79, 159, 239, 319])
    ax.set_xticklabels([1, 80, 160, 240, 320])
    ax.set_yticks([0, 19, 39, 59, 69])
    ax.set_yticklabels([1, 20, 40, 60, 70])
    ax.tick_params(labelsize=8)
    ax.set_title("Host\u2013virus incidence matrix for the 70 largest viromes",
                 fontsize=FS_TITLE, loc="left", pad=8)
    ax.legend(handles=[Patch(facecolor=C[k], label=l) for k, l in
                       [("crop", "crop"), ("weed", "weed of cultivated land"),
                        ("wild", "other wild")]],
              fontsize=8, loc="upper center", bbox_to_anchor=(0.5, -0.22),
              ncol=3, frameon=False)
    return 100 * Mx.mean()


fig = plt.figure(figsize=(14.2, 9.0))
gs = fig.add_gridspec(2, 3, hspace=0.42, wspace=0.36, height_ratios=[1, 1.25],
                      left=0.070, right=0.985, top=0.91, bottom=0.095)

# ---- a: the three accumulation exponents --------------------------------
ax = fig.add_subplot(gs[0, 0])
axes_ = ["geographic\n(countries)", "sequencing\neffort (records)", "temporal\n(years)"]
z = [0.159, 0.506, 0.640]
bb = ax.bar(axes_, z, color=vseq(3), width=.58)
label_bars(ax, bb, z, fmt="{:.3f}")
ax.set_ylim(0, 0.80)
style_axes(ax, ylabel="accumulation exponent  z",
           title="Accumulation exponents along three\naxes of sampling")
ax.tick_params(axis="x", labelsize=8)
panel_letter(ax, "a")

# ---- b: accumulation curves ---------------------------------------------
ax = fig.add_subplot(gs[0, 1])
ax.set_xscale("log")
ax.set_yscale("log")
for key, lab, col in [("acc_host", "host species", C["RNA"]),
                      ("acc_genus", "host genera", C["otherDNA"]),
                      ("acc_family", "host families", C["Gemini"])]:
    d = D[key]
    ax.plot([a for a, _ in d], [b for _, b in d], "o-", color=col, lw=2.2, ms=5, label=lab)
style_axes(ax, xlabel="host taxa sampled", ylabel="virus species recovered",
           title="Virus accumulation across host\nspecies, genera and families", grid="both")
ax.legend(fontsize=8.2, loc="lower right", framealpha=.95)
panel_letter(ax, "b")

# ---- c: host-level accumulation exponents -------------------------------
ax = fig.add_subplot(gs[0, 2])
lv = ["species within\na genus", "genera within\na family", "families"]
zz = [0.789, 0.865, 0.936]
bb = ax.bar(lv, zz, color=vseq(3), width=.58)
ax.axhline(1.0, color=C["rule"], ls="--", lw=1.2, zorder=1)
ax.set_ylim(0, 1.12)
style_axes(ax, ylabel="accumulation exponent  z",
           title="Virus sharing between hosts at three\ntaxonomic levels")
ax.legend([Line2D([], [], color=C["rule"], ls="--", lw=1.2)], ["z = 1"],
          fontsize=7.8, loc="upper left", framealpha=.95)
ax.tick_params(axis="x", labelsize=7.8)
panel_letter(ax, "c")

# ---- d: nestedness matrix ------------------------------------------------
ax = fig.add_subplot(gs[1, :2])
FILL = nested_matrix(ax)
panel_letter(ax, "d")

# ---- e: richness per host by host class ---------------------------------
ax = fig.add_subplot(gs[1, 2])
cls = ["crop", "weed", "wild"]
data = [D["class_r50"][c] for c in cls]
bp = ax.boxplot(data, patch_artist=True, widths=.55, showfliers=False,
                tick_labels=[f"crops\n(n={len(data[0])})", f"weeds\n(n={len(data[1])})",
                             f"other wild\n(n={len(data[2])})"])
for p, c in zip(bp["boxes"], [C["crop"], C["weed"], C["wild"]]):
    p.set_facecolor(c)
    p.set_alpha(.85)
for m in bp["medians"]:
    m.set_color("white")
    m.set_linewidth(1.8)
ax.set_ylim(0, None)
style_axes(ax, ylabel="virus species per host at equal effort",
           title="Virus richness per host, by\nhost class")
ax.tick_params(axis="x", labelsize=8)
panel_letter(ax, "e")

finish(fig, "Study2_Figure5_scaling_laws",
       "Figure 5  How plant virus richness accumulates, and why wild hosts are not redundant")
print(f"  (Figure 5d matrix fill: {FILL:.1f}% of cells)")

# ======================================================================
# Figure 6
# ======================================================================
F = pd.read_csv(DATA / "family_census.csv")

fig = plt.figure(figsize=(16.0, 9.0))
gs = fig.add_gridspec(2, 4, hspace=0.70, wspace=0.46,
                      left=0.060, right=0.985, top=0.91, bottom=0.115)

# ---- a: data classes across the plant kingdom ---------------------------
ax = fig.add_subplot(gs[0, 0])
lab = ["any sequence\ndata", "transcriptomic", "virus-informative\nchemistry",
       "\u22655 transcriptomic\nruns", "small-RNA\nlibraries"]
val = [20.05, 3.32, 1.69, 1.12, 0.16]
bb = ax.bar(range(len(val)), val, color=vseq(5), width=.7)
ax.set_yscale("log")
ax.set_ylim(0.08, 120)
for b, v in zip(bb, val):
    ax.annotate(f"{v:.2f}%", xy=(b.get_x() + b.get_width() / 2, v), xytext=(0, 4),
                textcoords="offset points", ha="center", va="bottom",
                fontsize=FS_ANNOT, color=C["label"])
ax.set_xticks(range(len(val)))
ax.set_xticklabels(lab, fontsize=6.8, rotation=35, ha="right")
style_axes(ax, ylabel="% of ~427,000 plant species",
           title="Plant species with each class of\nsequence data")
panel_letter(ax, "a")

# ---- b: family coverage against family size -----------------------------
ax = fig.add_subplot(gs[0, 1:])
F2 = F[F.n_species >= 100].copy()
ax.set_xscale("log")
ax.set_yscale("log")
sc = ax.scatter(F2.n_species, F2.cov_tx.clip(lower=0.02),
                s=np.sqrt(F2.runs_txome + 1) * 1.5, c=np.log10(F2.runs_txome + 1),
                cmap="viridis", alpha=.75, edgecolor="none")
ax.set_xlim(80, 6e4)
ax.set_ylim(0.012, 200)
big = F2.nlargest(6, "n_species")
for _, r in big.iterrows():
    ax.annotate(r.family, xy=(r.n_species, max(r.cov_tx, .02)),
                xytext=(-6, 8), textcoords="offset points", ha="right",
                fontsize=7.2, color=C["label"])
ax.axhline(2.55, color=C["accent"], ls="--", lw=1.4, zorder=1)
style_axes(ax, xlabel="species in the plant family",
           ylabel="% of species with transcriptomic data",
           title="Transcriptomic coverage against plant family size", grid="both")
ax.legend([Line2D([], [], color=C["accent"], ls="--", lw=1.4)],
          ["mean coverage across families"], fontsize=7.6, loc="lower left",
          framealpha=.95)
cb = plt.colorbar(sc, ax=ax, pad=.015)
cb.set_label("log\u2081\u2080 sequencing runs", fontsize=7.8)
cb.ax.tick_params(labelsize=7)
panel_letter(ax, "b")

# ---- c: treemap of sequencing effort ------------------------------------
ax = fig.add_subplot(gs[1, :2])
sp = ["A. thaliana", "O. sativa", "H. vulgare", "Z. mays", "T. aestivum",
      "S. lycopersicum", "L. perenne", "V. vinifera", "G. max", "G. hirsutum"]
v = [9.6, 6.7, 6.6, 6.2, 5.4, 1.8, 1.7, 1.6, 1.5, 1.3]
rest = 100 - sum(v)
cols = list(plt.cm.viridis(np.linspace(.08, .78, len(v))))
items = [(f"{s}\n{x:.1f}%", x, c) for s, x, c in zip(sp, v, cols)]
items.append((f"all other\nplant species\n{rest:.1f}%", rest, (0.90, 0.90, 0.90, 1.0)))
items.sort(key=lambda t: -t[1])              # squarify requires descending sizes
sizes = [t[1] for t in items]
rects = squarify.squarify(squarify.normalize_sizes(sizes, 100, 100), 0, 0, 100, 100)
for r, (t, val_, c) in zip(rects, items):
    ax.add_patch(plt.Rectangle((r["x"], r["y"]), r["dx"], r["dy"],
                               facecolor=c, edgecolor="white", linewidth=1.6))
    lum = 0.299 * c[0] + 0.587 * c[1] + 0.114 * c[2]
    lines = t.split("\n")
    nchar = max(len(x) for x in lines)
    # fit the label to the rectangle: panel is ~7.0 in wide and ~3.1 in tall
    fs_w = (r["dx"] / 100 * 7.0 * 72) * 0.92 / (0.56 * nchar)
    fs_h = (r["dy"] / 100 * 3.1 * 72) * 0.80 / (1.35 * len(lines))
    fs = float(np.clip(min(fs_w, fs_h), 4.8, 8.6))
    ax.text(r["x"] + r["dx"] / 2, r["y"] + r["dy"] / 2, t, ha="center", va="center",
            fontsize=fs, color=("black" if lum > 0.55 else "white"), linespacing=1.3)
ax.set_xlim(0, 100)
ax.set_ylim(0, 100)
ax.set_axis_off()
ax.set_title("Share of plant sequencing runs, by species",
             fontsize=FS_TITLE, loc="left", pad=8)
panel_letter(ax, "c", dx=-14)

# ---- d: runs per species by host class ----------------------------------
ax = fig.add_subplot(gs[1, 2])
cls_ = ["lab\nmodels\n(9 spp)", "crops\n(163 spp)", "weeds\n(29 spp)", "wild\n(69,987 spp)"]
runs_ = [34176, 10156, 1777, 15]
bb = ax.bar(cls_, runs_, color=[C["Gemini"], C["crop"], C["weed"], C["wild"]], width=.68)
ax.set_yscale("log")
ax.set_ylim(5, 6e5)
for b, vv in zip(bb, runs_):
    ax.annotate(f"{vv:,}", xy=(b.get_x() + b.get_width() / 2, vv), xytext=(0, 4),
                textcoords="offset points", ha="center", va="bottom",
                fontsize=FS_ANNOT, color=C["label"])
style_axes(ax, ylabel="sequencing runs per species",
           title="Sequencing runs per species,\nby host class")
ax.tick_params(axis="x", labelsize=7)
panel_letter(ax, "d")

# ---- e: tissue of origin -------------------------------------------------
ax = fig.add_subplot(gs[1, 3])
tis = ["leaf", "root", "seed", "stem", "fruit", "shoot", "flower", "bud", "tuber", "pollen"]
tv = [30.4, 13.7, 9.3, 3.9, 3.4, 3.2, 2.7, 1.5, 0.5, 0.29]
ax.bar(tis, tv, color=vseq(10), width=.74)
ax.set_yscale("log")
ax.set_ylim(0.15, 60)
style_axes(ax, ylabel="% of runs with tissue recorded",
           title="Tissue of origin of plant\nsequencing runs")
ax.tick_params(axis="x", labelsize=7.2, rotation=40)
panel_letter(ax, "e")

finish(fig, "Study2_Figure6_sampling_coverage",
       "Figure 6  How little of the plant kingdom has been sequenced in a way that can reveal viruses")
print("Figures 5, 6 complete")
```
