## Supplementary Material 1 for "The plant virosphere: catalogue, determinants of discovery, and the scale of what remains": fig_set_a.py

```
"""Figures 1, 2 and 4.

All census quantities are read from data/derived (Table1_census.csv,
TableS1_parameters.csv, figdata.json); none is hard-coded here.
"""

import json

import numpy as np
import pandas as pd
import matplotlib
matplotlib.use("Agg")
import matplotlib.pyplot as plt
from matplotlib.lines import Line2D

from style import (DATA, C, vseq, style_axes, panel_letter, label_bars,
                   label_points, headroom, finish, FS_ANNOT, FS_LEGEND)

D = json.load(open(DATA / "figdata.json"))

# ---------------------------------------------------------------- census table
T1 = pd.read_csv(DATA / "Table1_census.csv")


def _num(x):
    return float(str(x).replace(",", ""))


def _ci(x):
    lo, hi = str(x).split("-")
    return _num(lo), _num(hi)


CEN = T1.set_index("Clade")
TOTAL_ROW = T1.iloc[-1]
TOT_DESC = _num(TOTAL_ROW["Described 2025"])
TOT_PROJ = _num(TOTAL_ROW["Projected 2036"])
TOT_CENSUS = _num(TOTAL_ROW["Census (species)"])
TOT_LO, TOT_HI = _ci(TOTAL_ROW["90% CI"])
PCT_DESC = float(TOTAL_ROW["% described"])

CLADE_ROWS = T1.iloc[:-1]

# ==========================================================================
# F1  The size of the plant virosphere and how much is known
# ==========================================================================
fig = plt.figure(figsize=(14.2, 8.4))
gs = fig.add_gridspec(2, 3, hspace=0.58, wspace=0.42,
                      left=0.075, right=0.985, top=0.90, bottom=0.095)

# ---- a: described / projected / census by clade -------------------------
ax = fig.add_subplot(gs[0, :2])
names = ["RNA viruses", "Geminiviridae\n+ Tolecusatellitidae", "Other DNA viruses"]
keys = ["RNA", "Gemini", "otherDNA"]
y = np.arange(3)
cen = [_num(r["Census (species)"]) for _, r in CLADE_ROWS.iterrows()]
p36 = [_num(r["Projected 2036"]) for _, r in CLADE_ROWS.iterrows()]
des = [_num(r["Described 2025"]) for _, r in CLADE_ROWS.iterrows()]

ax.barh(y, cen, .60, color=[C[k] for k in keys], alpha=.30, label="estimated to exist")
ax.barh(y, p36, .60, color=[C[k] for k in keys], alpha=.60, label="projected described by 2036")
ax.barh(y, des, .60, color=[C[k] for k in keys], label="described today")
ax.set_xscale("log")
ax.set_xlim(100, 1.6e6)
ax.set_yticks(y)
ax.set_yticklabels(names, fontsize=8.8)
for i, v in enumerate(cen):
    ax.annotate(f"{v:,.0f}", xy=(v, i), xytext=(5, 0), textcoords="offset points",
                va="center", ha="left", fontsize=FS_ANNOT, color=C["label"])
style_axes(ax, xlabel="virus species", title="Described, projected and estimated plant "
                                             "virus species, by clade", grid="x")
ax.legend(fontsize=FS_LEGEND, loc="upper center", bbox_to_anchor=(0.5, -0.17),
          ncol=3, frameon=False)
panel_letter(ax, "a")

# ---- b: the three totals as points with the census interval -------------
ax = fig.add_subplot(gs[0, 2])
xs = [0, 1, 2]
vals = [TOT_DESC, TOT_PROJ, TOT_CENSUS]
labs = ["described\ntoday", "projected\n2036", "estimated\nto exist"]
cols = [C["described"], C["projected"], C["census"]]
ax.errorbar([2], [TOT_CENSUS], yerr=[[TOT_CENSUS - TOT_LO], [TOT_HI - TOT_CENSUS]],
            fmt="none", capsize=6, lw=1.8, color=C["rule"], zorder=3)
for x, v, c in zip(xs, vals, cols):
    ax.scatter([x], [v], s=130, color=c, zorder=4)
ax.set_yscale("log")
ax.set_ylim(2e3, 2.4e6)
label_points(ax, xs, vals, [f"{v:,.0f}" for v in vals], dx=0, dy=9, ha="center")
ax.set_xticks(xs)
ax.set_xticklabels(labs, fontsize=8.4)
ax.set_xlim(-.6, 2.6)
style_axes(ax, ylabel="plant virus species",
           title="All plant-infecting viruses")
panel_letter(ax, "b")

# ---- c: sensitivity of the census to the temporal window ----------------
ax = fig.add_subplot(gs[1, 0])
tw = D["temporal_windows"]
ref = tw["10yr"]
labs = ["single\nsnapshot", "10-year\nwindow", "30-year\nwindow"]
vals = [tw["none"] / ref, 1.0, tw["30yr"] / ref]
bb = ax.bar(labs, vals, color=vseq(3), width=.6)
label_bars(ax, bb, vals, fmt="{:.2f}\u00d7")
ax.set_ylim(0, 1.05 * max(vals))
headroom(ax, 0.14)
style_axes(ax, ylabel="census \u00f7 census under a 10-year window",
           title="Sensitivity of the census to the\ntemporal window")
panel_letter(ax, "c")

# ---- d: virus richness per host across kingdoms -------------------------
ax = fig.add_subplot(gs[1, 1])
CT = pd.DataFrame(D["controls"]).dropna(subset=["median_r50"])
CT = CT[CT.group != "Birds"].sort_values("median_r50")
cols = [C["crop"] if g == "Plants" else C["neutral"] for g in CT.group]
bb = ax.barh(CT.group, CT.median_r50, color=cols, height=.6)
label_bars(ax, bb, CT.median_r50.tolist(), fmt="{:.1f}", horizontal=True)
ax.set_xlim(0, CT.median_r50.max() * 1.22)
style_axes(ax, xlabel="virus species per host at equal effort",
           title="Virus richness per host species,\nby host kingdom", grid="x")
panel_letter(ax, "d")

# ---- e: decadal growth in discovery across kingdoms ---------------------
ax = fig.add_subplot(gs[1, 2])
CT2 = pd.DataFrame(D["controls"]).dropna(subset=["decade_ratio"])
CT2 = CT2[CT2.group != "Birds"].sort_values("decade_ratio")
cols = [C["crop"] if g == "Plants" else C["neutral"] for g in CT2.group]
bb = ax.barh(CT2.group, CT2.decade_ratio, color=cols, height=.6)
ax.axvline(1, color=C["rule"], lw=1.1, ls="--", zorder=1)
label_bars(ax, bb, CT2.decade_ratio.tolist(), fmt="{:.1f}\u00d7", horizontal=True)
ax.set_xlim(0, CT2.decade_ratio.max() * 1.25)
style_axes(ax, xlabel="discovery growth, 2016\u201325 \u00f7 2006\u201315",
           title="Decadal growth in species description,\nby host kingdom", grid="x")
panel_letter(ax, "e")

finish(fig, "Study2_Figure1_virosphere_size",
       f"Figure 1  The plant virosphere: {TOT_CENSUS:,.0f} species, of which "
       f"{PCT_DESC:.2f}% are described")

# ==========================================================================
# F2  What the catalogue actually contains
# ==========================================================================
fig = plt.figure(figsize=(14.2, 8.4))
gs = fig.add_gridspec(2, 3, hspace=0.68, wspace=0.34,
                      left=0.065, right=0.985, top=0.90, bottom=0.095)

ax = fig.add_subplot(gs[0, 0])
lab = ["<500", "500\u20131,500", "1.5\u20135k", "5\u201315k", ">15k"]
val = [21.3, 46.2, 20.3, 11.8, 0.5]
ax.bar(lab, val, color=vseq(5), width=.72)
ax.set_ylim(0, 55)
style_axes(ax, xlabel="record length (nt)", ylabel="% of virus records",
           title="Length distribution of plant\nvirus records")
ax.tick_params(axis="x", labelsize=7.6)
panel_letter(ax, "a")

ax = fig.add_subplot(gs[0, 1])
lab2 = ["no near-complete\ngenome", "single\nisolate only"]
val2 = [16.4, 42.8]
ax.bar(lab2, val2, color=[C["Gemini"], C["RNA"]], width=.5)
ax.set_ylim(0, 55)
style_axes(ax, ylabel=f"% of the {TOT_DESC:,.0f} described species",
           title="Completeness of the described\ncatalogue")
ax.tick_params(axis="x", labelsize=8)
panel_letter(ax, "b")

ax = fig.add_subplot(gs[0, 2])
yy = [2000, 2005, 2010, 2013, 2016, 2019, 2022, 2025]
dl = [2600, 771, 1003, 1320, 2607, 2590, 2596, 1369]
rl = [844, 780, 747, 780, 720, 789, 902, 1061]
ax.plot(yy, dl, "o-", color=C["DNA"], lw=2.2, ms=5.5, label="DNA viruses")
ax.plot(yy, rl, "s-", color=C["RNA"], lw=2.2, ms=5.5, label="RNA viruses")
ax.axhline(2600, color=C["DNA"], ls=":", lw=1.2)
ax.set_ylim(0, 4400)
style_axes(ax, xlabel="year", ylabel="median record length (nt)",
           title="Median record length by year and\ngenome type")
handles, labels = ax.get_legend_handles_labels()
handles.append(Line2D([], [], color=C["DNA"], ls=":", lw=1.2))
labels.append("geminivirid genome, 2.6 kb")
ax.legend(handles, labels, fontsize=7.4, loc="upper center", ncol=1,
          framealpha=.95, borderaxespad=0.4)
panel_letter(ax, "c")

ax = fig.add_subplot(gs[1, 0])
bh = D["breadth_hist"]
ks = [int(k) for k in list(bh)[:12]]
vs = [bh[str(k)] for k in ks]
ax.bar([str(k) for k in ks], vs, color=vseq(12), width=.8)
ax.set_yscale("log")
ax.set_ylim(1, max(vs) * 2.2)
style_axes(ax, xlabel="plant host species the virus is known from",
           ylabel="virus species",
           title="Host breadth of described virus\nspecies")
panel_letter(ax, "d")

ax = fig.add_subplot(gs[1, 1])
thr = [10, 50, 200, 1000]
mb = [8.1, 14.2, 25.5, 53.1]
ax.plot(thr, mb, "o-", color=C["RNA"], lw=2.4, ms=7, zorder=3)
ax.set_xscale("log")
ax.axhline(3.28, color=C["rule"], ls="--", lw=1.2, zorder=1)
ax.set_ylim(0, 62)
label_points(ax, thr, mb, [f"{v:.1f}" for v in mb], dx=0, dy=8, ha="center")
style_axes(ax, xlabel="sequence records available for that virus (\u2265)",
           ylabel="mean plant hosts recorded",
           title="Recorded host breadth against\nsequencing effort")
ax.legend([Line2D([], [], color=C["rule"], ls="--", lw=1.2)],
          ["raw mean across all species"], fontsize=7.6, loc="upper left",
          framealpha=.95)
panel_letter(ax, "e")

ax = fig.add_subplot(gs[1, 2])
lab3 = ["poly-A\nmRNA", "small\nRNA", "rRNA\ndepleted", "RCA", "dsRNA", "VANA"]
val3 = [27531, 15288, 7543, 356, 157, 0]
plot3 = [v if v > 0 else np.nan for v in val3]
ax.bar(lab3, plot3, color=vseq(6)[::-1], width=.72)
ax.set_yscale("log")
ax.set_ylim(1, 2e5)
ax.set_xlim(-.6, 5.6)
for i, v in enumerate(val3):
    yv = v if v > 0 else 1
    ax.annotate(f"{v:,}", xy=(i, yv), xytext=(0, 4), textcoords="offset points",
                ha="center", va="bottom", fontsize=FS_ANNOT, color=C["label"])
style_axes(ax, ylabel="plant sequencing runs",
           title="Library chemistry of plant\nsequencing runs")
ax.tick_params(axis="x", labelsize=7.4)
panel_letter(ax, "f")

finish(fig, "Study2_Figure2_catalogue_contents",
       "Figure 2  What the described plant virosphere actually consists of")

# ==========================================================================
# F4  Discovery over time
# ==========================================================================
L = pd.read_csv(DATA / "discovery_loose.csv")
I = pd.read_csv(DATA / "ictv_history.csv").drop_duplicates("year", keep="last")

fig = plt.figure(figsize=(14.2, 8.4))
gs = fig.add_gridspec(2, 3, hspace=0.68, wspace=0.34,
                      left=0.065, right=0.985, top=0.90, bottom=0.095)

ax = fig.add_subplot(gs[0, :2])
ax.bar(L.year, L.new, color=C["RNA"], width=.75, label="species described")
for lo, hi, v in [(1990, 1999, 20), (2000, 2009, 90), (2010, 2019, 150), (2020, 2025, 328)]:
    ax.hlines(v, lo - .4, hi + .4, color=C["accent"], lw=2.6)
ax.set_ylim(0, max(L.new) * 1.12)
style_axes(ax, xlabel="year", ylabel="new plant virus species described",
           title="New plant virus species described per year")
ax.legend([ax.containers[0], Line2D([], [], color=C["accent"], lw=2.6)],
          ["species described", "decade mean"], fontsize=FS_LEGEND,
          loc="upper left", framealpha=.95)
panel_letter(ax, "a")

ax = fig.add_subplot(gs[0, 2])
per = ["1985\u201394", "1995\u201304", "2005\u201309", "2010\u201314", "2015\u201319", "2020\u201324"]
eff = [409.8, 109.0, 49.7, 17.8, 16.2, 19.4]
ax.set_yscale("log")
ax.plot(range(6), eff, "o-", color=C["Gemini"], lw=2.4, ms=7)
ax.set_ylim(8, 1.1e3)
ax.set_xticks(range(6))
ax.set_xticklabels(per, fontsize=7.4, rotation=35, ha="right")
label_points(ax, range(6), eff, [f"{v:.0f}" for v in eff], dx=0, dy=8, ha="center")
style_axes(ax, ylabel="species described per 1,000 sequences",
           title="Yield of description per unit of\nsequencing effort")
panel_letter(ax, "b")

ax = fig.add_subplot(gs[1, 0])
acc = D["acc_records"]
ax.set_xscale("log")
ax.set_yscale("log")
ax.plot([a for a, _ in acc], [b for _, b in acc], "o-", color=C["RNA"], lw=2.4, ms=6)
style_axes(ax, xlabel="sequence records examined", ylabel="virus species recovered",
           title="Species accumulation against\nsequencing effort", grid="both")
panel_letter(ax, "c")

ax = fig.add_subplot(gs[1, 1])
ax.plot(L.year, L.cum, "-", color=C["RNA"], lw=2.6, label="described (GenBank)")
ax.plot(I.year, I.plant, "o-", color=C["Gemini"], lw=2.2, ms=4, label="ICTV-ratified")
ax.errorbar([2036], [TOT_PROJ], yerr=[[900], [900]], fmt="o", ms=8, capsize=5,
            lw=2.0, color=C["census"], label="projected 2036")
ax.plot([2025, 2036], [L.cum.iloc[-1], TOT_PROJ], ":", color=C["census"], lw=1.8)
ax.set_xlim(1995, 2039)
ax.set_ylim(0, 8000)
style_axes(ax, xlabel="year", ylabel="cumulative species",
           title="Cumulative description and formal\nratification")
ax.legend(fontsize=7.8, loc="upper left", framealpha=.95)
panel_letter(ax, "d")

ax = fig.add_subplot(gs[1, 2])
cl = ["RNA", "other DNA", "Geminiviridae"]
fold = [float(CEN.loc[k, "Fold increase to 2036"]) for k in
        ["RNA viruses", "Other DNA viruses", "Geminiviridae + Tolecusatellitidae"]]
bb = ax.bar(cl, fold, color=[C["RNA"], C["otherDNA"], C["Gemini"]], width=.58)
ax.axhline(1, color=C["rule"], ls="--", lw=1.1)
label_bars(ax, bb, fold, fmt="{:.2f}\u00d7")
ax.set_ylim(0, 2.6)
style_axes(ax, ylabel="fold increase in described species by 2036",
           title="Projected growth of the described\ncatalogue to 2036")
ax.tick_params(axis="x", labelsize=8.2)
panel_letter(ax, "e")

finish(fig, "Study2_Figure4_discovery_over_time",
       "Figure 4  Discovery accelerates, but efficiency per sequence has collapsed")
print("Figures 1, 2, 4 complete")
```
