## Supplementary Material 1 for "The plant virosphere: catalogue, determinants of discovery, and the scale of what remains": fig_set_b.py

```
"""Figure 8 — where the undescribed plant virosphere is concentrated."""

import numpy as np
import pandas as pd
import matplotlib
matplotlib.use("Agg")
import matplotlib.pyplot as plt

from style import (DATA, C, vseq, style_axes, panel_letter, label_bars,
                   label_points, finish, FS_ANNOT)

P = pd.read_csv(DATA / "priority_joined.csv")

fig = plt.figure(figsize=(14.2, 8.6))
gs = fig.add_gridspec(2, 3, hspace=0.62, wspace=0.40,
                      left=0.075, right=0.975, top=0.90, bottom=0.095)

# ---- a: expected yield per 100 species sampled --------------------------
ax = fig.add_subplot(gs[0, :2])
top = P.nlargest(14, "budget_yield").sort_values("budget_yield")
cols = [plt.cm.viridis(x) for x in np.linspace(.15, .9, len(top))]
bb = ax.barh(top.family, top.budget_yield, color=cols, height=.7)
label_bars(ax, bb, top.budget_yield.tolist(), fmt="{:.0f}", horizontal=True)
ax.set_xlim(0, top.budget_yield.max() * 1.12)
style_axes(ax, xlabel="expected new virus species per 100 plant species sampled",
           title="Expected yield of additional sampling, by plant family", grid="x")
ax.tick_params(labelsize=8)
panel_letter(ax, "a")

# ---- b: yield against current coverage ----------------------------------
ax = fig.add_subplot(gs[0, 2])
P2 = P[(P.n_species >= 500) & P.herbarium_specimens.notna()].copy()
P2["covpct"] = 100 * P2.n_eff / P2.n_species + .01
sc = ax.scatter(P2["covpct"], P2.budget_yield,
                s=np.sqrt(P2.n_species) * 1.2,
                c=np.log10(P2.specimens_per_species.clip(lower=1)),
                cmap="viridis", alpha=.8, edgecolor="none")
ax.set_xscale("log")
ax.set_xlim(.03, 90)
ax.set_ylim(0, P2.budget_yield.max() * 1.30)
lab = P2.nlargest(4, "budget_yield").sort_values("budget_yield", ascending=False)
for i, (_, r) in enumerate(lab.iterrows()):
    ax.annotate(r.family, xy=(r.covpct, r.budget_yield),
                xytext=(6, 6 if i % 2 == 0 else -12), textcoords="offset points",
                fontsize=7.2, ha="left", color=C["label"])
cb = plt.colorbar(sc, ax=ax, pad=.02)
cb.set_label("log\u2081\u2080 herbarium specimens per species", fontsize=7.6)
cb.ax.tick_params(labelsize=7)
style_axes(ax, xlabel="current virus-informative coverage (%)",
           ylabel="expected yield per 100 species",
           title="Expected yield against current\ncoverage", grid="both")
panel_letter(ax, "b")

# ---- c: genus-level coverage of large families --------------------------
ax = fig.add_subplot(gs[1, 0])
fams = ["Asteraceae", "Poaceae", "Fabaceae", "Orchidaceae", "Rubiaceae",
        "Melastomataceae", "Acanthaceae", "Cyperaceae"]
gen = [253, 159, 141, 45, 23, 12, 9, 8]
spp = [41756, 14546, 24496, 33355, 15594, 6189, 5773, 7181]
order = np.argsort(gen)
fams = [fams[i] for i in order]
gen = [gen[i] for i in order]
spp = [spp[i] for i in order]
norm = plt.Normalize(min(gen), max(gen))
bb = ax.barh(fams, gen, color=[plt.cm.viridis(norm(g)) for g in gen], height=.68)
for b, g, sp_ in zip(bb, gen, spp):
    ax.annotate(f"{g}  ({sp_/1000:.0f}k species)",
                xy=(g, b.get_y() + b.get_height() / 2), xytext=(4, 0),
                textcoords="offset points", va="center", ha="left",
                fontsize=7.4, color=C["label"])
ax.set_xlim(0, 400)
style_axes(ax, xlabel="host genera with virus-informative data",
           title="Genus-level coverage of eight large\nplant families", grid="x")
ax.tick_params(labelsize=7.8)
panel_letter(ax, "c")

# ---- d: richness along the agricultural-proximity gradient --------------
ax = fig.add_subplot(gs[1, 1])
tiers = ["crop", "weed of\ncultivated land", "crop wild\nrelative",
         "same family\nas a crop", "no crop\nrelative"]
tv = [11.9, 21.7, 7.5, 8.3, 9.2]
bb = ax.bar(tiers, tv, color=vseq(5), width=.66)
label_bars(ax, bb, tv, fmt="{:.1f}")
ax.set_ylim(0, 25)
style_axes(ax, ylabel="virus species per host at equal effort",
           title="Virus richness along a gradient of\nproximity to agriculture")
ax.tick_params(axis="x", labelsize=7)
panel_letter(ax, "d")

# ---- e: threat status against coverage ----------------------------------
ax = fig.add_subplot(gs[1, 2])
fam2 = ["Oxalidaceae", "Begoniaceae", "Lejeuneaceae", "Gesneriaceae",
        "Proteaceae", "Bromeliaceae"]
thr = [95.1, 58.8, 53.4, 33.1, 19.3, 12.0]
cov = [0.72, 0.48, 0.05, 5.94, 0.94, 1.10]
ax.set_xscale("log")
sc = ax.scatter(cov, thr, s=130, c=thr, cmap="viridis", edgecolor="none", zorder=3)
ax.set_xlim(0.02, 14)
ax.set_ylim(0, 112)
for x, y, n in zip(cov, thr, fam2):
    ha, dx = ("right", -7) if x > 2 else ("left", 7)
    ax.annotate(n, xy=(x, y), xytext=(dx, 6), textcoords="offset points",
                fontsize=7.4, ha=ha, va="bottom", color=C["label"])
style_axes(ax, xlabel="virus-informative coverage (%)",
           ylabel="% of assessed species threatened",
           title="Threat status against virus-informative\ncoverage", grid="both")
panel_letter(ax, "e")

finish(fig, "Study2_Figure8_where_to_sample",
       "Figure 8  Where the undescribed plant virosphere is concentrated")
print("Figure 8 complete")
```
