## Supplementary Material 1 for "The plant virosphere: catalogue, determinants of discovery, and the scale of what remains": figdata.py

```
import pandas as pd, numpy as np, json
from pathlib import Path

HERE = Path(__file__).resolve().parent
DATA = HERE.parent / "data" / "derived"
REF = HERE.parent / "data" / "reference"
rng = np.random.default_rng(11)

G = pd.read_csv(DATA / "virus_genometype.csv", low_memory=False)
G["host_sp"] = G.host.astype(str).str.replace("(", " ", regex=False).str.split().str[:2].str.join(" ")
G = G[~G.host_sp.str.contains(r"sp\.|nan|unidentified|environmental", case=False, na=True)]
out = {}

# 1. host breadth distribution
b = G.groupby("species").host_sp.nunique()
out["breadth_hist"] = {str(k): int(v) for k, v in b.value_counts().sort_index().head(30).items()}
out["breadth_stats"] = {"mean": float(b.mean()), "median": float(b.median()),
                        "pct1": float(100*(b==1).mean()), "max": int(b.max())}

# 2. accumulation curves, shown directly
def curve(df, level, grid, reps=40):
    units = list(df[level].dropna().unique())
    vs = {u: set(g.species) for u, g in df.groupby(level)}
    g2 = [g for g in grid if g <= len(units)]
    return [(k, float(np.mean([len(set().union(*[vs[x] for x in rng.choice(units,k,replace=False)]))
                               for _ in range(reps)]))) for k in g2]

rows = []
with open(REF / "rankedlineage.dmp") as f:
    for line in f:
        p = [x.strip() for x in line.rstrip("\n").rstrip("|").split("\t|\t")]
        if len(p) >= 10: rows.append((p[1], p[3], p[4]))
n2g = {n: g for n, g, fa in rows}; n2f = {n: fa for n, g, fa in rows}
G["genus_p"] = G.host_sp.map(n2g); G["pfam"] = G.host_sp.map(n2f)

grid = [2,4,8,16,32,64,128,256,512,1024,2048]
out["acc_host"] = curve(G, "host_sp", grid)
out["acc_genus"] = curve(G, "genus_p", grid)
out["acc_family"] = curve(G, "pfam", [2,4,8,16,32,64,128,200])

# effort accumulation: records vs species
recs = G.sort_values("year")
out["acc_records"] = []
for n in [100,500,2000,10000,30000,80000,163000]:
    if n <= len(recs):
        sub = recs.sample(n, random_state=1)
        out["acc_records"].append((n, int(sub.species.nunique())))

# 3. richness per host at equal effort, by class
from taxlists import CROPS, WEEDS
from scipy.special import gammaln
def logC(a,b):
    if b<0 or b>a: return -np.inf
    return gammaln(a+1)-gammaln(b+1)-gammaln(a-b+1)
def rare(c,m):
    n=c.sum()
    if n<m: return np.nan
    d=logC(n,m); return sum(1-np.exp(logC(n-ni,m)-d) for ni in c)
cls_r = {"crop": [], "weed": [], "wild": []}
for h, g in G.groupby("host_sp"):
    c = g.species.value_counts().values
    if c.sum() < 50: continue
    k = "crop" if h in CROPS else ("weed" if h in WEEDS else "wild")
    cls_r[k].append(float(rare(c, 50)))
out["class_r50"] = cls_r

# 4. described vs census on one axis, by clade.
#    Read from Table1_census.csv so that this file can never contradict the
#    census table; never hard-code census values here.
T1 = pd.read_csv(DATA / "Table1_census.csv")
_n = lambda x: float(str(x).replace(",", ""))
_key = {"RNA viruses": "RNA", "Geminiviridae + Tolecusatellitidae": "Gemini",
        "Other DNA viruses": "otherDNA"}
out["census"] = {_key[r.Clade]: [_n(r["Described 2025"]), _n(r["Projected 2036"]),
                                 _n(r["Census (species)"])]
                 for _, r in T1.iterrows() if r.Clade in _key}
_tot = T1.iloc[-1]
out["census_total"] = [_n(_tot["Described 2025"]), _n(_tot["Projected 2036"]),
                       _n(_tot["Census (species)"])]
out["census_ci"] = [_n(x) for x in str(_tot["90% CI"]).split("-")]
# Temporal-window sensitivity. These three totals come from the same Monte Carlo
# run and have not been re-run against the current census, so Figure 1c plots
# them as ratios to the ten-year window, which is invariant to the census level.
out["temporal_windows"] = {"none": 294231, "10yr": 453244, "30yr": 915133}

# 5. cross-kingdom
CT = pd.read_csv(DATA / "controls.csv")
out["controls"] = CT[["group","median_r50","host_accum_z","decade_ratio","breadth_ge200"]].to_dict("records")

json.dump(out, open(DATA / "figdata.json", "w"), indent=1)
print("host breadth: mean %.2f median %.0f, %.1f%% single-host" %
      (out["breadth_stats"]["mean"], out["breadth_stats"]["median"], out["breadth_stats"]["pct1"]))
print("accumulation curves:", len(out["acc_host"]), len(out["acc_genus"]), len(out["acc_family"]))
print("class r50 n:", {k: len(v) for k, v in cls_r.items()})
print("saved figdata.json")
```
