## Supplementary Material 1 for "The plant virosphere: catalogue, determinants of discovery, and the scale of what remains": review_fig.py

```
"""Supplementary review figure: expected returns of competing discovery strategies.

Not part of the numbered ten-figure set; built from data/derived/Table2_scenarios.csv
(written by 03_figures/scenarios.py).
"""

import numpy as np
import pandas as pd
import matplotlib
matplotlib.use("Agg")
import matplotlib.pyplot as plt

from style import DATA, C, style_axes, panel_letter, finish

S = pd.read_csv(DATA / "Table2_scenarios.csv")
S = S.rename(columns={S.columns[0]: "strategy", "5th percentile": "p5",
                      "Median": "median", "95th percentile": "p95",
                      "Fold vs. continue": "fold_vs_continue"})
S = S.set_index("strategy").sort_values("median")

T1 = pd.read_csv(DATA / "Table1_census.csv")
NOW = float(str(T1.iloc[-1]["Described 2025"]).replace(",", ""))
PROJ = float(str(T1.iloc[-1]["Projected 2036"]).replace(",", ""))
CENSUS = float(str(T1.iloc[-1]["Census (species)"]).replace(",", ""))

fig = plt.figure(figsize=(13.0, 5.4))
gs = fig.add_gridspec(1, 2, width_ratios=[1.35, 1], wspace=0.34,
                      left=0.26, right=0.975, top=0.84, bottom=0.145)

# ---- a: expected yield on a common budget -------------------------------
ax = fig.add_subplot(gs[0, 0])
y = np.arange(len(S))
cols = [C["neutral"] if ("Continue" in i or "harder" in i) else plt.cm.viridis(v)
        for i, v in zip(S.index, np.linspace(.25, .85, len(S)))]
ax.set_xscale("log")
ax.hlines(y, S.p5, S.p95, color="#444", lw=1.4, zorder=2)
ax.scatter(S["median"], y, s=90, color=cols, zorder=3)
ax.set_yticks(y)
ax.set_yticklabels([i.replace(" (", "\n(") for i in S.index], fontsize=8.4)
ax.set_ylim(-0.7, len(S) - 0.3)
ax.set_xlim(10, 1.2e4)
for i, (m, hi) in enumerate(zip(S["median"], S.p95)):
    ax.annotate(f"{m:,.0f}", xy=(hi, i), xytext=(6, 0), textcoords="offset points",
                va="center", ha="left", fontsize=8.2, color=C["label"])
style_axes(ax, xlabel="new virus species expected from 10,000 virus-informative "
                      "sequencing runs",
           title="Expected return of six strategies on one budget", grid="x")
panel_letter(ax, "a", dx=-150)

# ---- b: cumulative trajectory to 2036 -----------------------------------
ax = fig.add_subplot(gs[0, 1])
yrs = np.arange(2025, 2037)
gain = float(S["median"].max() - S["median"].min())
bau = NOW + (PROJ - NOW) * (yrs - 2025) / 11
redirect = NOW + (PROJ - NOW + gain) * (yrs - 2025) / 11
ax.plot(yrs, bau, "-", color=C["neutral"], lw=2.6, label="continue current allocation")
ax.plot(yrs, redirect, "-", color=C["RNA"], lw=2.6, label="redirect a fraction of effort")
ax.fill_between(yrs, bau, redirect, color=C["RNA"], alpha=.12)
ax.scatter([2036, 2036], [bau[-1], redirect[-1]], s=70,
           color=[C["neutral"], C["RNA"]], zorder=5)
ax.set_xlim(2025, 2038)
ax.set_ylim(0, redirect[-1] * 1.25)
for v, col in [(bau[-1], C["neutral"]), (redirect[-1], C["RNA"])]:
    ax.annotate(f"{v:,.0f}", xy=(2036, v), xytext=(6, 0), textcoords="offset points",
                fontsize=8.2, ha="left", va="center", color=C["label"])
style_axes(ax, xlabel="year", ylabel="plant virus species described",
           title="Described catalogue to 2036 under two\nallocations")
ax.legend(fontsize=8.0, loc="upper left", framealpha=.95)
panel_letter(ax, "b")

finish(fig, "Study2_FigureS1_strategy_returns",
       "Figure S1  Expected returns from competing plant virus discovery strategies, "
       "on a fixed budget")
print("review figure built")
```
