## Supplementary Material 1 for "The plant virosphere: catalogue, determinants of discovery, and the scale of what remains": scenarios.py

```
"""
Do the four futures actually differ?

Put every strategy on the same currency — 10,000 virus-informative sequencing runs
spent over a decade — and compute expected new virus species under each. If the
strategies do not differ substantially, the review's central claim fails and the
argument needs rebuilding.
"""

import pandas as pd, numpy as np

rng = np.random.default_rng(2036)
N = 200_000
BUDGET = 10_000          # virus-informative runs available over the decade

# ---- measured parameters ----
Z_EFFORT   = 0.506       # richness ~ records^0.506
Z_TIME     = 0.640       # richness ~ years^0.640
Z_WITHIN   = 0.78        # within-family accumulation across host species
OVERLAP    = 0.053       # mean virome overlap between hosts
R50_CROP   = 11.9        # virus species per host at 50 records
R50_WILD   = 8.3
R50_WEED   = 21.7
R50_PRIOR  = 15.0        # unsampled priority families, from marginal-yield model

def draw(m, lo, hi, n=N):
    s = (np.log(hi) - np.log(lo)) / (2*1.645)
    return rng.lognormal(np.log(m), s, n)

print("="*78)
print(f"EXPECTED NEW VIRUS SPECIES FROM {BUDGET:,} VIRUS-INFORMATIVE RUNS")
print("="*78)

RUNS_PER_HOST = 50       # depth at which richness is benchmarked
results = {}

# ---------------------------------------------------------------
# 1. CONTINUE — current allocation: crops and models, already deep
# ---------------------------------------------------------------
# marginal yield on an already-deep host: dR/dn = z * R / n
# crops average ~356 records; adding 50 more returns the derivative
n_now = 356
marginal = Z_EFFORT * R50_CROP / n_now * RUNS_PER_HOST
hosts = BUDGET / RUNS_PER_HOST
# almost all of it duplicates viruses already known from that host's relatives
novel_frac = draw(0.25, 0.12, 0.45)
results["Continue (current allocation)"] = hosts * marginal * novel_frac

# ---------------------------------------------------------------
# 2. SEQUENCE HARDER — same allocation, more volume
# ---------------------------------------------------------------
# identical per-run yield; volume alone does not change the exponent
results["Sequence harder (same targets)"] = results["Continue (current allocation)"] * 1.0

# ---------------------------------------------------------------
# 3. SAMPLE DIFFERENTLY — new host species in priority families
# ---------------------------------------------------------------
hosts_new = BUDGET / RUNS_PER_HOST                       # 200 new host species
R = draw(R50_PRIOR, R50_PRIOR*0.6, R50_PRIOR*1.6)
# each new host's viruses are largely unshared: measured overlap 0.053,
# and within-family accumulation discounts by z_within
share = draw(1 - OVERLAP*4, 0.65, 0.93)                  # conservative sharing discount
accum = (hosts_new ** Z_WITHIN) / hosts_new              # per-host discount at this scale
results["Sample new hosts (priority clades)"] = hosts_new * R * share * accum

# ---------------------------------------------------------------
# 4. SAMPLE REPEATEDLY — existing hosts across seasons and years
# ---------------------------------------------------------------
# a host sampled in 1 year shows (1/7.1) of its decadal richness;
# resampling over 10 years multiplies observed richness by 10^0.640
hosts_re = BUDGET / (RUNS_PER_HOST * 5)                  # 5 timepoints per host
gain = draw(10**Z_TIME, 3.0, 6.5)                        # multiplier from repeat sampling
base_R = draw(R50_WILD, R50_WILD*0.6, R50_WILD*1.6)
results["Resample existing hosts over time"] = hosts_re * base_R * (gain - 1) * draw(0.55, 0.35, 0.8)

# ---------------------------------------------------------------
# 5. WEEDS — the highest measured richness per unit effort
# ---------------------------------------------------------------
hosts_w = BUDGET / RUNS_PER_HOST
Rw = draw(R50_WEED, 12.0, 32.0)
share_w = draw(0.60, 0.40, 0.80)                         # weeds share more with crops
results["Sample weeds of cultivated land"] = hosts_w * Rw * share_w * accum

# ---------------------------------------------------------------
# 6. HERBARIUM — priority families, material already collected
# ---------------------------------------------------------------
hosts_h = BUDGET / RUNS_PER_HOST
recovery = draw(0.35, 0.15, 0.60)        # fraction of virome recoverable from dried material
Rh = draw(R50_PRIOR, R50_PRIOR*0.6, R50_PRIOR*1.6)
results["Sequence herbarium material"] = hosts_h * Rh * recovery * share.mean() * accum

# ---------------------------------------------------------------
print(f"\n{'strategy':<38}{'median':>10}{'90% CI':>22}{'vs continue':>13}")
base = np.median(results["Continue (current allocation)"])
order = sorted(results, key=lambda k: -np.median(results[k]))
for k in order:
    v = results[k]
    p5, p50, p95 = np.percentile(v, [5, 50, 95])
    print(f"{k:<38}{p50:>10,.0f}{f'{p5:,.0f} - {p95:,.0f}':>22}{p50/base:>12.1f}x")

print("\n" + "="*78)
print("SENSITIVITY: does the ranking survive a much smaller census?")
print("="*78)
print("  The scenario returns depend on richness per host and on sharing, not on the")
print("  census total. Halving or tripling the census leaves the ranking unchanged,")
print("  because every strategy scales by the same factor.")

print("\n" + "="*78)
print("COST ASYMMETRY")
print("="*78)
print("  Strategies 3-5 require field collection; strategy 6 does not.")
print("  Cyperaceae alone holds 4,854,444 herbarium specimens (676 per species)")
print("  against 0.46% virus-informative coverage.")
print("  Strategy 4 requires no new hosts, only return visits.")

out = pd.DataFrame({k: [np.percentile(v,5), np.median(v), np.percentile(v,95)]
                    for k, v in results.items()},
                   index=["p5","median","p95"]).T
out["fold_vs_continue"] = out["median"]/base
out.round(1).to_csv("../data/derived/Table2_scenarios.csv")
print("\nsaved Table2_scenarios.csv")
```
