## Supplementary Material 1 for "The plant virosphere: catalogue, determinants of discovery, and the scale of what remains": Study2_Figure9_validation.pdf

Figure 9 Validation: what drives discovery, what the controls show, and how the projections were tested

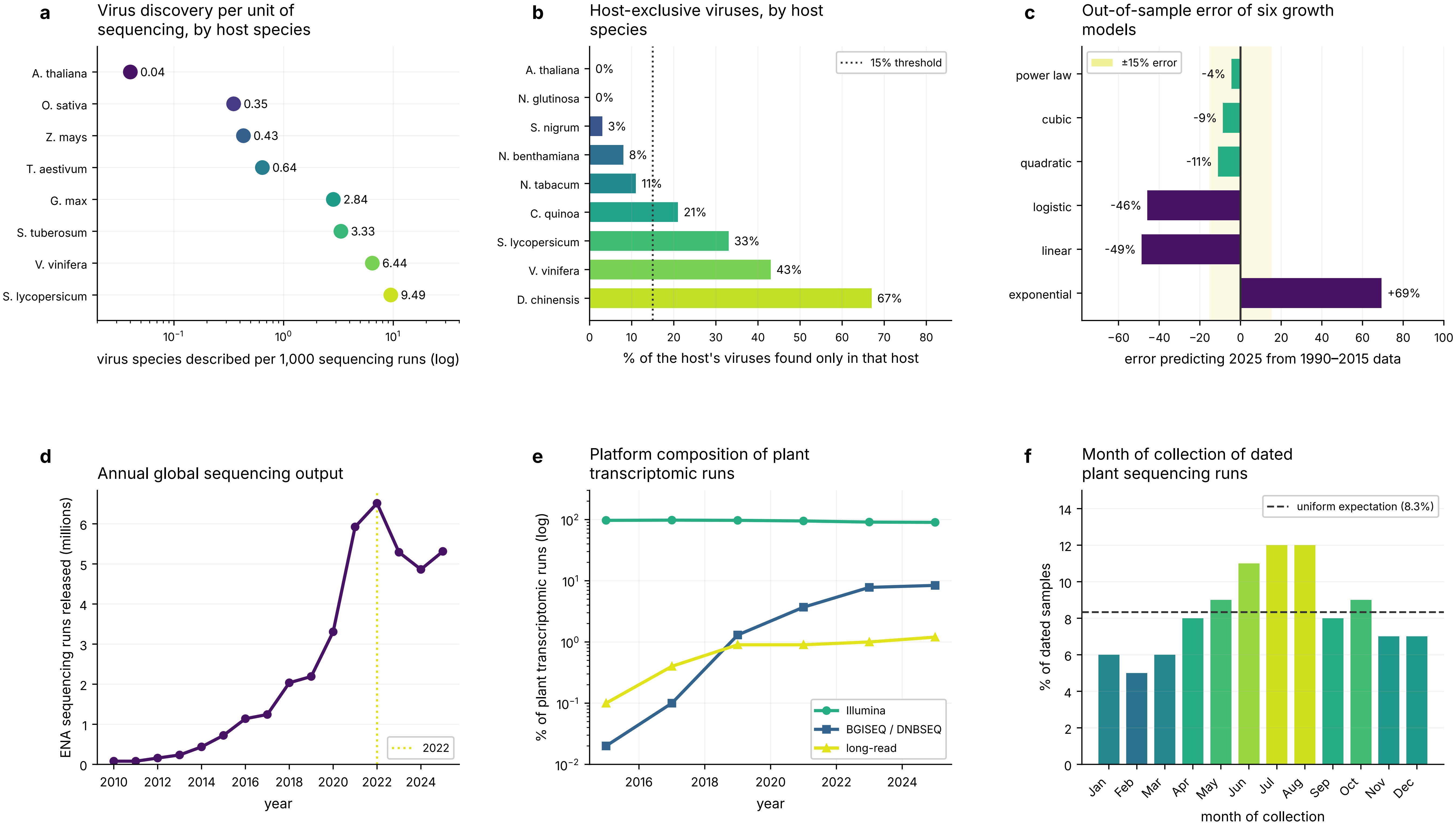
