## Supplementary Material 1 for "The plant virosphere: catalogue, determinants of discovery, and the scale of what remains": style.py

```
"""
Shared house style for the ten-figure set of the plant virosphere study.

House rules enforced here (see the figure legends for the explanatory text that
was moved out of the plotting area):

  * Explanatory, summary and methodological text lives in the figure legend.
    Inside the axes only labels that identify a plotted element are allowed:
    series names, category names, axis ticks and the one data-label rule below.
  * Panel letters are bold, lower-case, outside the axes, at a fixed offset in
    points from the top-left corner of the axes, so they can never collide with
    an axis label.
  * Suptitles read "Figure N  Title", left-aligned, one weight, one size.
  * Bar charts start at zero.
  * Logarithmic axes are marked "(log)" in the axis title.
  * One data-label rule: outside the mark, black, fixed offset in points.
  * One named colour dictionary, so crop/weed/wild and DNA/RNA keep the same
    colour in every figure.
  * All paths are resolved relative to this file.
"""

from pathlib import Path

import matplotlib
matplotlib.use("Agg")
import matplotlib.pyplot as plt
import numpy as np

# ---------------------------------------------------------------- paths
HERE = Path(__file__).resolve().parent
ROOT = HERE.parent
DATA = ROOT / "data" / "derived"
REF = ROOT / "data" / "reference"
OUTDIR = HERE

# ---------------------------------------------------------------- palette
VIR = matplotlib.colormaps["viridis"]


def vseq(n, lo=0.05, hi=0.92):
    """n evenly spaced viridis colours."""
    return [VIR(x) for x in np.linspace(lo, hi, n)]


#: the single named colour dictionary for the whole figure set
C = {
    "RNA":        VIR(0.62),
    "DNA":        VIR(0.16),
    "Gemini":     VIR(0.05),
    "otherDNA":   VIR(0.32),
    "crop":       VIR(0.14),
    "weed":       VIR(0.78),
    "wild":       VIR(0.52),
    "described":  VIR(0.10),
    "projected":  VIR(0.45),
    "census":     VIR(0.85),
    "accent":     VIR(0.95),
    "neutral":    "#8a8a8a",
    "nodata":     "#ededed",
    "rule":       "#333333",
    "label":      "#000000",
}

FS_TITLE = 11.0
FS_LABEL = 9.5
FS_TICK = 8.5
FS_ANNOT = 8.0
FS_LEGEND = 8.0
FS_SUPER = 14.0

#: fixed offset, in points, for every data label
LAB_OFFSET = 4.0

plt.rcParams.update({
    "font.size": FS_LABEL,
    "axes.titlesize": FS_TITLE,
    "axes.labelsize": FS_LABEL,
    "xtick.labelsize": FS_TICK,
    "ytick.labelsize": FS_TICK,
    "legend.fontsize": FS_LEGEND,
    "axes.linewidth": 0.8,
    "savefig.facecolor": "white",
    "pdf.fonttype": 42,
    "ps.fonttype": 42,
})


# ---------------------------------------------------------------- axes
def _logmark(label, is_log):
    if not label or not is_log:
        return label
    return label if label.rstrip().endswith("(log)") else f"{label} (log)"


def style_axes(ax, xlabel=None, ylabel=None, title=None, grid="y"):
    """Apply the shared axis style. Log axes are marked '(log)' automatically."""
    if xlabel:
        ax.set_xlabel(_logmark(xlabel, ax.get_xscale() == "log"), fontsize=FS_LABEL)
    if ylabel:
        ax.set_ylabel(_logmark(ylabel, ax.get_yscale() == "log"), fontsize=FS_LABEL)
    if title:
        ax.set_title(title, fontsize=FS_TITLE, loc="left", pad=8)
    ax.tick_params(labelsize=FS_TICK)
    if grid in ("y", "both"):
        ax.grid(axis="y", alpha=.18, lw=.6, zorder=0)
    if grid in ("x", "both"):
        ax.grid(axis="x", alpha=.18, lw=.6, zorder=0)
    for s in ("top", "right"):
        ax.spines[s].set_visible(False)
    return ax


def mark_log(ax, which="both"):
    """Re-apply the '(log)' suffix after a scale change made post-styling."""
    if which in ("x", "both") and ax.get_xscale() == "log":
        ax.set_xlabel(_logmark(ax.get_xlabel(), True), fontsize=FS_LABEL)
    if which in ("y", "both") and ax.get_yscale() == "log":
        ax.set_ylabel(_logmark(ax.get_ylabel(), True), fontsize=FS_LABEL)
    return ax


def panel_letter(ax, letter, dx=-40, dy=16):
    """Bold lower-case panel letter, outside the axes, fixed offset in points."""
    ax.annotate(letter, xy=(0, 1), xycoords="axes fraction",
                xytext=(dx, dy), textcoords="offset points",
                fontsize=13, fontweight="bold", va="bottom", ha="left",
                annotation_clip=False)


# ---------------------------------------------------------------- data labels
def label_bars(ax, bars, values, fmt="{:.0f}", horizontal=False, fontsize=FS_ANNOT):
    """The one data-label rule: outside the mark, black, fixed offset in points."""
    for b, v in zip(bars, values):
        if v is None or (isinstance(v, float) and not np.isfinite(v)):
            continue
        if horizontal:
            x = b.get_width()
            y = b.get_y() + b.get_height() / 2
            ax.annotate(fmt.format(v), xy=(x, y), xytext=(LAB_OFFSET, 0),
                        textcoords="offset points", va="center", ha="left",
                        fontsize=fontsize, color=C["label"], clip_on=False)
        else:
            x = b.get_x() + b.get_width() / 2
            y = b.get_height()
            ax.annotate(fmt.format(v), xy=(x, y), xytext=(0, LAB_OFFSET),
                        textcoords="offset points", va="bottom", ha="center",
                        fontsize=fontsize, color=C["label"], clip_on=False)


def label_points(ax, xs, ys, labels, dx=LAB_OFFSET, dy=LAB_OFFSET, fontsize=FS_ANNOT,
                 ha="left", va="bottom"):
    """Point labels under the same rule: outside the mark, black, fixed offset."""
    for x, y, t in zip(xs, ys, labels):
        ax.annotate(t, xy=(x, y), xytext=(dx, dy), textcoords="offset points",
                    fontsize=fontsize, color=C["label"], ha=ha, va=va, clip_on=False)


def headroom(ax, frac=0.16, log=False):
    """Leave room above the tallest bar for its label; bars always start at zero."""
    lo, hi = ax.get_ylim()
    if log:
        ax.set_ylim(lo, hi * (1 + 6 * frac))
    else:
        ax.set_ylim(0, hi * (1 + frac))


def xheadroom(ax, frac=0.16, log=False):
    lo, hi = ax.get_xlim()
    if log:
        ax.set_xlim(lo, hi * (1 + 6 * frac))
    else:
        ax.set_xlim(0, hi * (1 + frac))


# ---------------------------------------------------------------- output
def finish(fig, stem, suptitle=None, dpi=400):
    """Write PNG (>=400 dpi) and PDF next to the figure scripts."""
    if suptitle:
        fig.suptitle(suptitle, fontsize=FS_SUPER, y=0.995, x=0.008,
                     ha="left", va="top", fontweight="normal")
    png = OUTDIR / f"{stem}.png"
    pdf = OUTDIR / f"{stem}.pdf"
    fig.savefig(png, dpi=dpi, bbox_inches="tight", facecolor="white")
    fig.savefig(pdf, bbox_inches="tight", facecolor="white")
    plt.close(fig)
    print(f"  wrote {png.name} + {pdf.name}")


__all__ = ["HERE", "ROOT", "DATA", "REF", "OUTDIR", "C", "vseq", "style_axes",
           "mark_log", "panel_letter", "label_bars", "label_points", "headroom",
           "xheadroom", "finish", "FS_TITLE", "FS_LABEL", "FS_TICK", "FS_ANNOT",
           "FS_LEGEND", "FS_SUPER"]
```
