## Supplementary Material 1 for "The plant virosphere: catalogue, determinants of discovery, and the scale of what remains": SOURCES.md

# Reference layers

Small reference files needed by the pipeline that are not derived from the analysis.

| File | Source | Note |
|---|---|---|
| ICTV VMR MSL41 | https://ictv.global/vmr/current | ~4 MB xlsx; plant host designation and genome composition |
| ICTV MSL30-MSL41 | https://ictv.global/msl | twelve archived Master Species Lists |
| NCBI new_taxdump | https://ftp.ncbi.nlm.nih.gov/pub/taxonomy/new_taxdump/ | rankedlineage.dmp only |
| Natural Earth countries | https://raw.githubusercontent.com/nvkelso/natural-earth-vector/master/geojson/ne_110m_admin_0_countries.geojson | 110m admin-0, for choropleths |

These are downloaded by the retrieval scripts and are not redistributed here.
