## Supplementary Material 1 for "The plant virosphere: catalogue, determinants of discovery, and the scale of what remains": README.md

# Reproducibility package

Analysis code and derived data for *The plant virosphere: catalogue, determinants of discovery, and the scale of what remains*.

All results derive from public archives retrieved in **August 2026**. No sequence data were generated. The archives grow continuously, so re-running retrieval will not reproduce the published numbers exactly; the derived tables in `data/derived/` are the frozen state on which the manuscript is based.

---

## Contents

```
00_retrieval/     6 scripts   external data acquisition (GBIF, GloBI, IUCN, GenBank titles)
01_curation/      6 scripts   taxonomic filtering, genome typing, completeness, clustering, harmonisation
02_analysis/     20 scripts   all analyses reported in the manuscript
03_figures/       8 scripts   figure generation and shared style
data/derived/    38 tables    frozen outputs on which the manuscript depends
MANIFEST.json                 script inventory with purpose and checksum
```

Scripts are numbered in dependency order within each stage.

---

## Data sources

| Source | Accessed via | Retrieved | Used for |
|---|---|---|---|
| GenBank plant-host virus records | NCBI Virus `vvsearch2`; esummary for DEFINITION titles | Aug 2026 | 177,987 records; virus taxonomy, host, provenance, length, segment, isolate, genome completeness |
| European Nucleotide Archive | ENA Portal API | Aug 2026 | 2,870,002 plant runs; platform, centre, tissue, chemistry, coordinates, protocol |
| ICTV Virus Metadata Resource MSL41 | ictv.global | Aug 2026 | plant-host designation, genome composition |
| ICTV Master Species Lists MSL30–MSL41 | ictv.global | Aug 2026 | ratification time series, 2015–2025 |
| GBIF backbone and occurrence store | GBIF API | Aug 2026 | accepted species per family, ranges, herbarium specimens, IUCN status |
| International Plant Names Index | IPNI API | Aug 2026 | new plant species names per year |
| Global Biotic Interactions | GloBI API | Aug 2026 | insect herbivore diversity per plant family |
| NCBI Taxonomy | `new_taxdump` | Aug 2026 | host genus, family, order assignment |

### Two retrieval details that matter

**NCBI Virus truncates downloads at approximately 122,000 records.** Every query is therefore issued twice, sorted ascending and descending by accession, and the results unioned. Verified by record count in `01_curation/01_ictv_filter.py`.

**GloBI requests take approximately 45 s each.** Timeouts below ~120 s cause silent empty returns rather than errors. `00_retrieval/05_globi_herbivores.py` sets timeouts accordingly.

---

## Running

```bash
pip install -r requirements.txt
# cd-hit-est is required for 01_curation/05_otu_clustering.py
sudo apt-get install cd-hit

# stages in order; each writes to data/derived/
python 00_retrieval/01_gbif_ranges.py
...
python 02_analysis/18_census_refit.py     # final census and projections
python 02_analysis/19_parameter_table.py  # Table S1 (parameters) + numerical consistency checks

# figures (dependency-ordered; later scripts intentionally overwrite earlier drafts)
bash 03_figures/build_figures.sh
```

Retrieval stages are the slow part: the GBIF and GloBI queries take several hours in total. Analysis and figure stages run in minutes from the frozen derived tables.

**Raw archive downloads are not included** — the plant run metadata, the virus FASTA and the NCBI taxonomy dump together exceed 1 GB. The retrieval scripts regenerate them; the derived tables are sufficient to reproduce every number and figure without them. The two exceptions included are `data/derived/gb_full.csv` (the complete virus–host record table) and `virus_genometype.csv` (the same table with genome composition assigned), since these are the core products.

---

## Figure build order

Three scripts intentionally overwrite earlier drafts, and the order in `build_figures.sh` is required:

| Script | Produces | Overwrites |
|---|---|---|
| `fig_set_a.py` | F1, F2, F4 | — |
| `fig_set_b.py` | F8 | — |
| `fig56_new.py` | F5, F6 | drafts from `fig_set_b` |
| `fig7_map.py` | F7 | draft from `fig_set_b` |
| `fig39_new.py` | F3, F9 | draft from `fig_set_a` |

`style.py` defines the viridis palette and a fixed colour identity per entity, so RNA viruses, DNA viruses, Geminiviridae, crops, weeds and wild hosts are the same colour in every figure.

---

## Conventions

These are applied throughout and are the most common source of confusion when reusing the tables.

**Flora denominator.** Coverage percentages use the GBIF backbone summed across families, **426,951 accepted vascular species**. The curated WCVP figure (342,953) appears only where the size of the flora is itself the question.

**Two species counts, never mixed.** **3,704** ICTV-assigned plant-infecting species is used for the census and every fraction described. **4,564** including unclassified and family-ambiguous entries is used only for the discovery time series, because ICTV ratification lags deposition and would depress recent years.

**Host breadth is always qualified.** *Raw host breadth* is 3.28 and is a sampling floor. *Effort-corrected host breadth* is 12–23 and is what enters estimates.

**Provenance.** `subctry` is the depositing institution's country and answers *who does the work*. `ctry` is the sample's country of origin and answers *where viruses are*. They agree for 77.5% of records and correlate at r = 0.74; substituting one for the other inverts geographic patterns.

**Temporal window.** The census depends on the period over which existence is assessed. The ten-year window (453,244 species) is the default; a single snapshot gives 294,231 and thirty years 915,133.

**OTU units.** Counts at 90% nucleotide identity use an inflation factor of **1.82**, which is the measured splitting factor of 2.18 corrected for a 2.11% merge rate and for multipartite over-splitting.

---

## Key derived tables

| File | Contents |
|---|---|
| `gb_full.csv` | all 177,987 virus–host records with taxonomy, provenance, length, segment, isolate |
| `virus_genometype.csv` | the ICTV-filtered subset with genome composition assigned |
| `virus_completeness.csv` | the same subset with per-record near-complete-genome classification |
| `gb_titles.tsv` | GenBank DEFINITION titles per accession, input to the completeness step |
| `family_census.csv` | per-family sequencing coverage and expected yield |
| `priority_joined.csv` | priority model with herbivore, threat and herbarium layers |
| `map_effort_diversity.csv` | sequencing effort against plant diversity, 167 countries |
| `map_dna_ctry.csv` | DNA share of virus records by sample origin, 121 countries |
| `extraction_intensity.csv` | share of each country's records submitted from abroad |
| `temporal_exponent.csv` | per-host temporal accumulation, 95 hosts |
| `ictv_history.csv` | ratified plant virus species, MSL30–MSL41 |
| `controls.csv` | cross-kingdom pipeline output for five host groups |

---

## Verification

`02_analysis/19_parameter_table.py` rebuilds Table 1 and runs numerical consistency checks across all analyses. `02_analysis/20_manuscript_audit.py` checks the manuscript text against Table 1 and against the writing conventions, and reports any number that appears in the text but not the table.

Both were used during preparation and both should pass on a clean run.

---

## Software

Python 3.12 with NumPy, pandas, SciPy, GeoPandas, Matplotlib, squarify, pycountry, openpyxl; `cd-hit-est` for clustering. See `requirements.txt`.
