## Supplementary figures and images for "The plant virosphere: catalogue, determinants of discovery, and the scale of what remains"

### Study2_Figure1_virosphere_size.pdf

Figure 1 The plant virosphere: 518,609 species, of which 0.71% are described

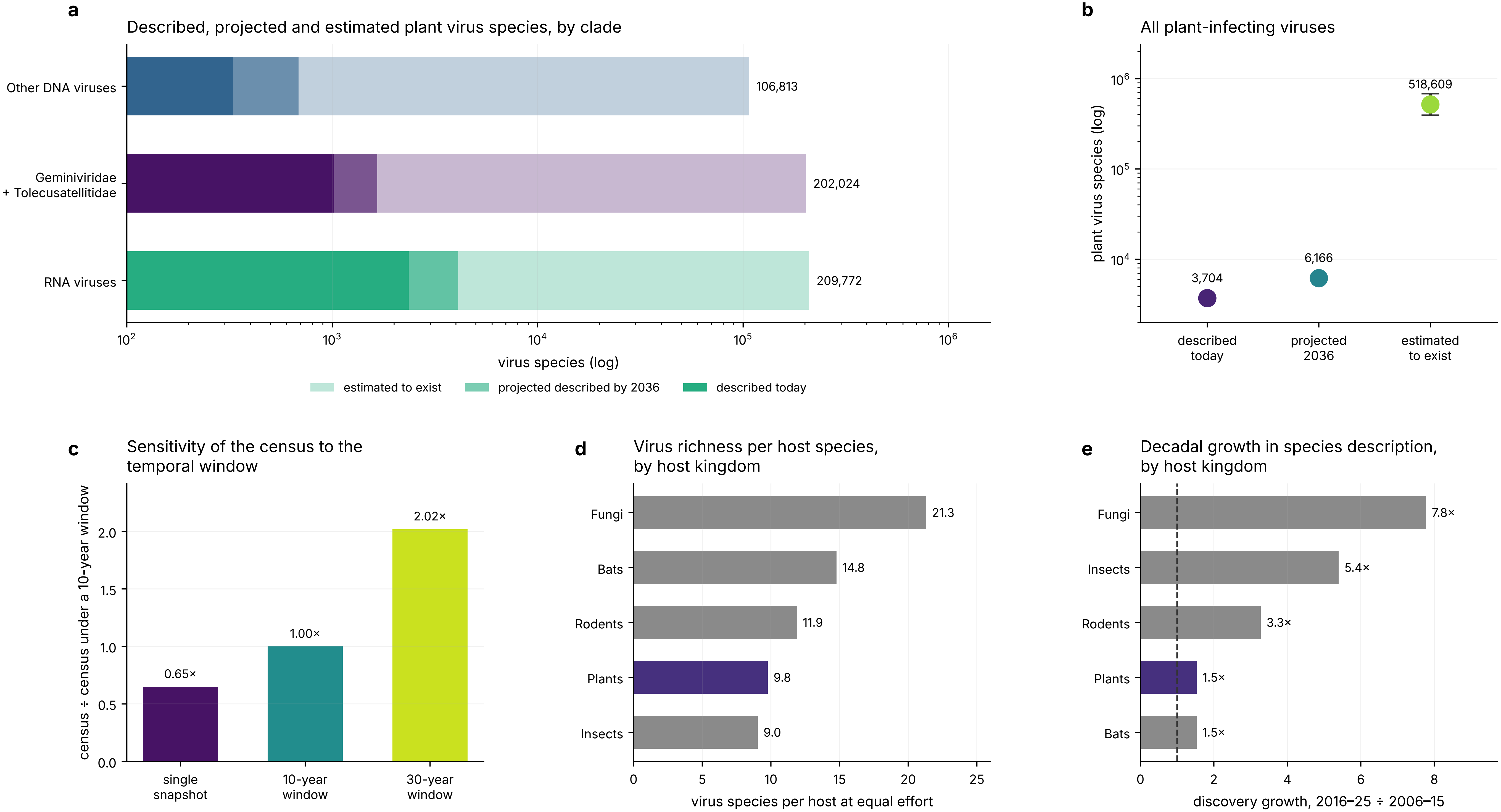

### Study2_Figure1_virosphere_size.png

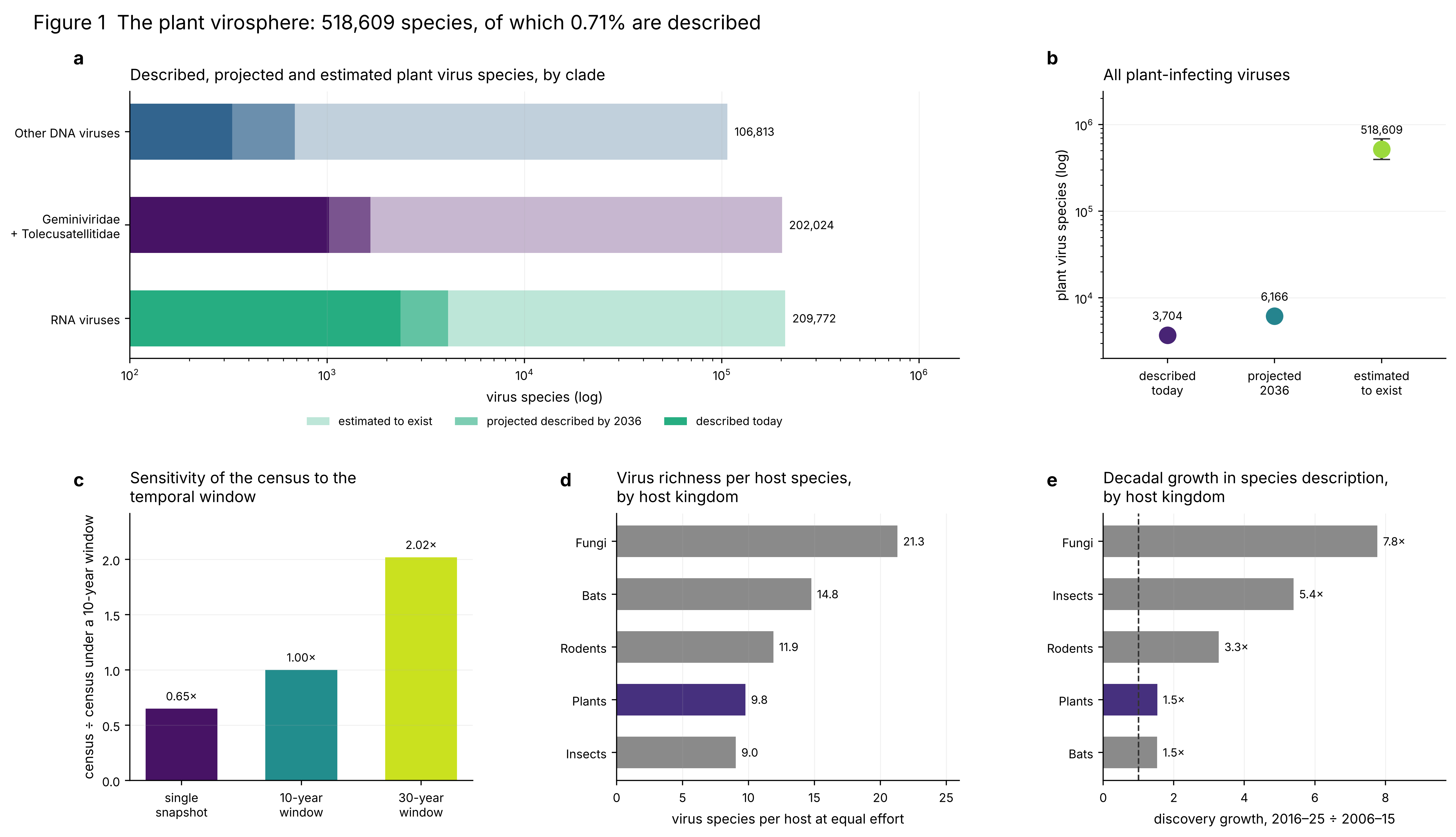

### Study2_Figure2_catalogue_contents.pdf

Figure 2 What the described plant virosphere actually consists of

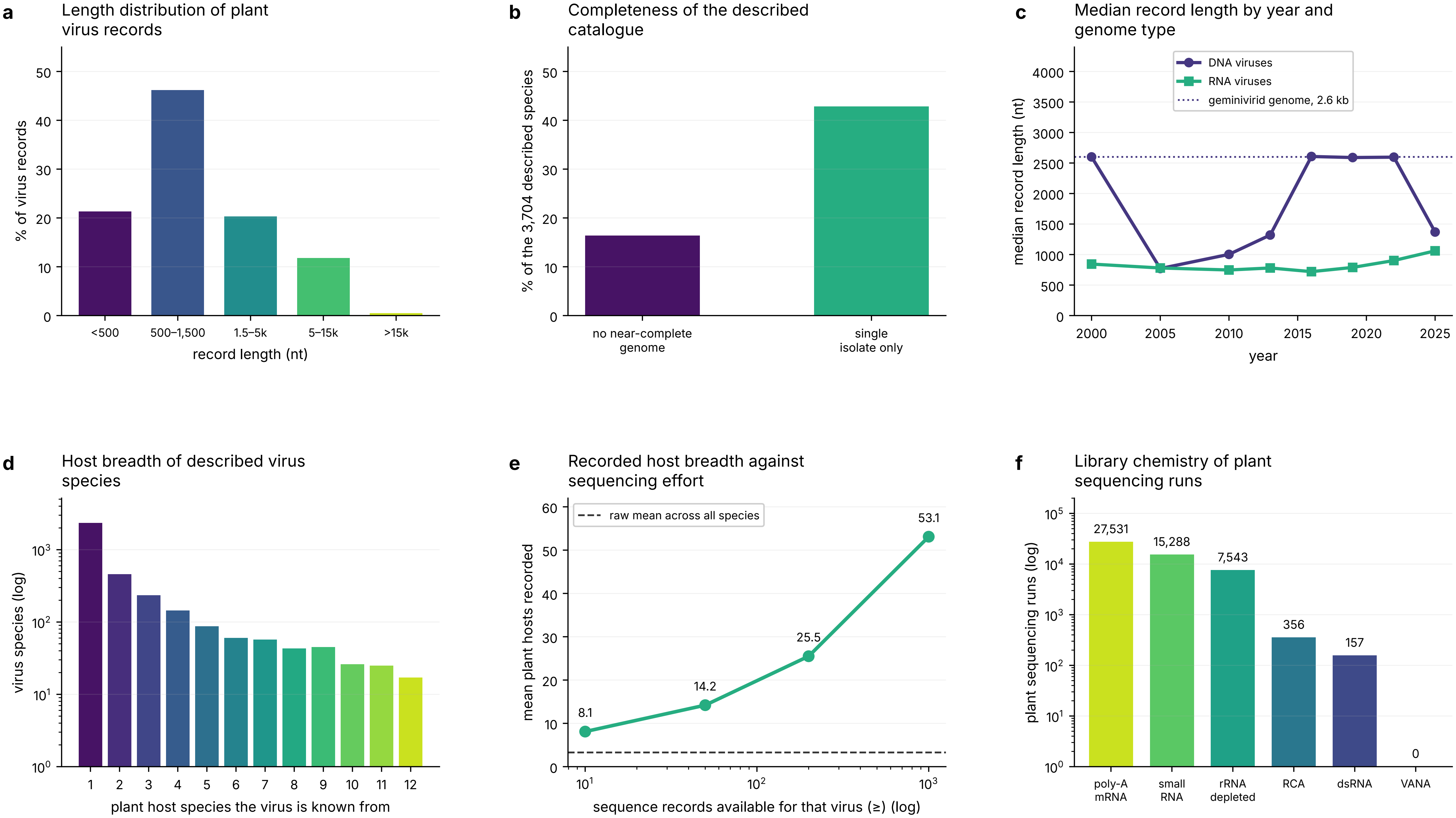

### Study2_Figure2_catalogue_contents.png

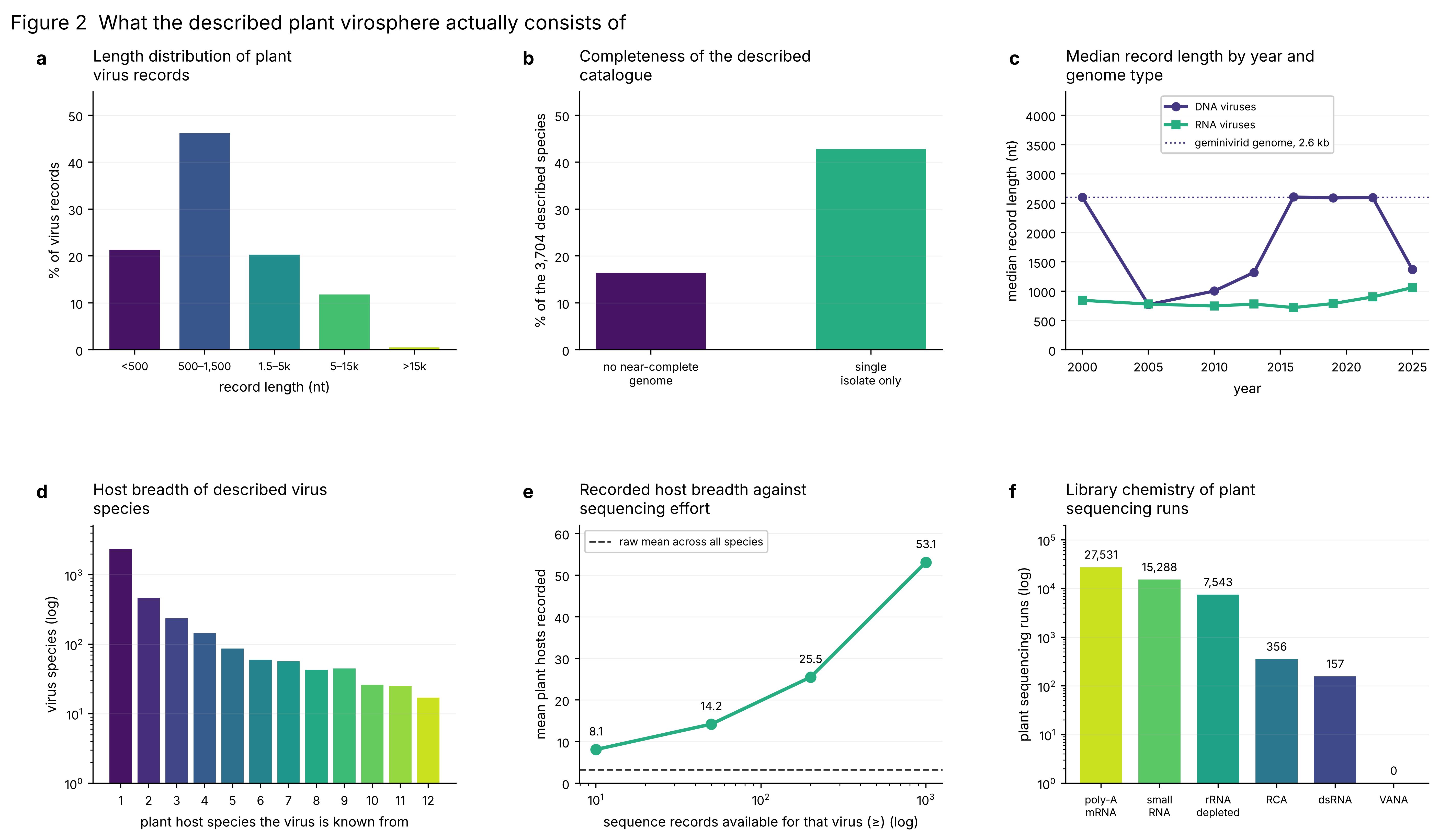

### Study2_Figure3_dna_rna_economies.pdf

Figure 3 DNA and RNA plant viruses are discovered by different methods, in different countries

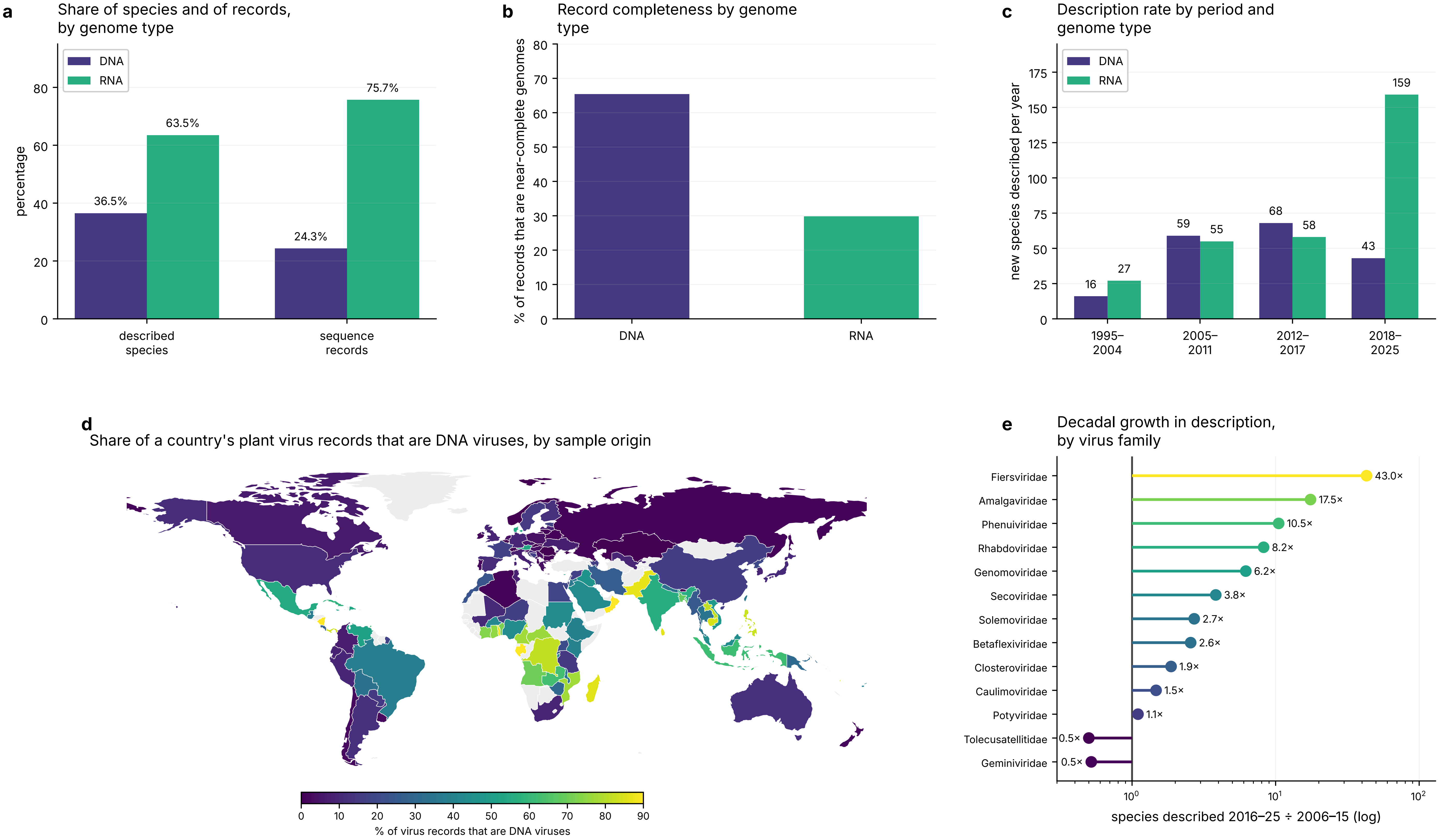

### Study2_Figure3_dna_rna_economies.png

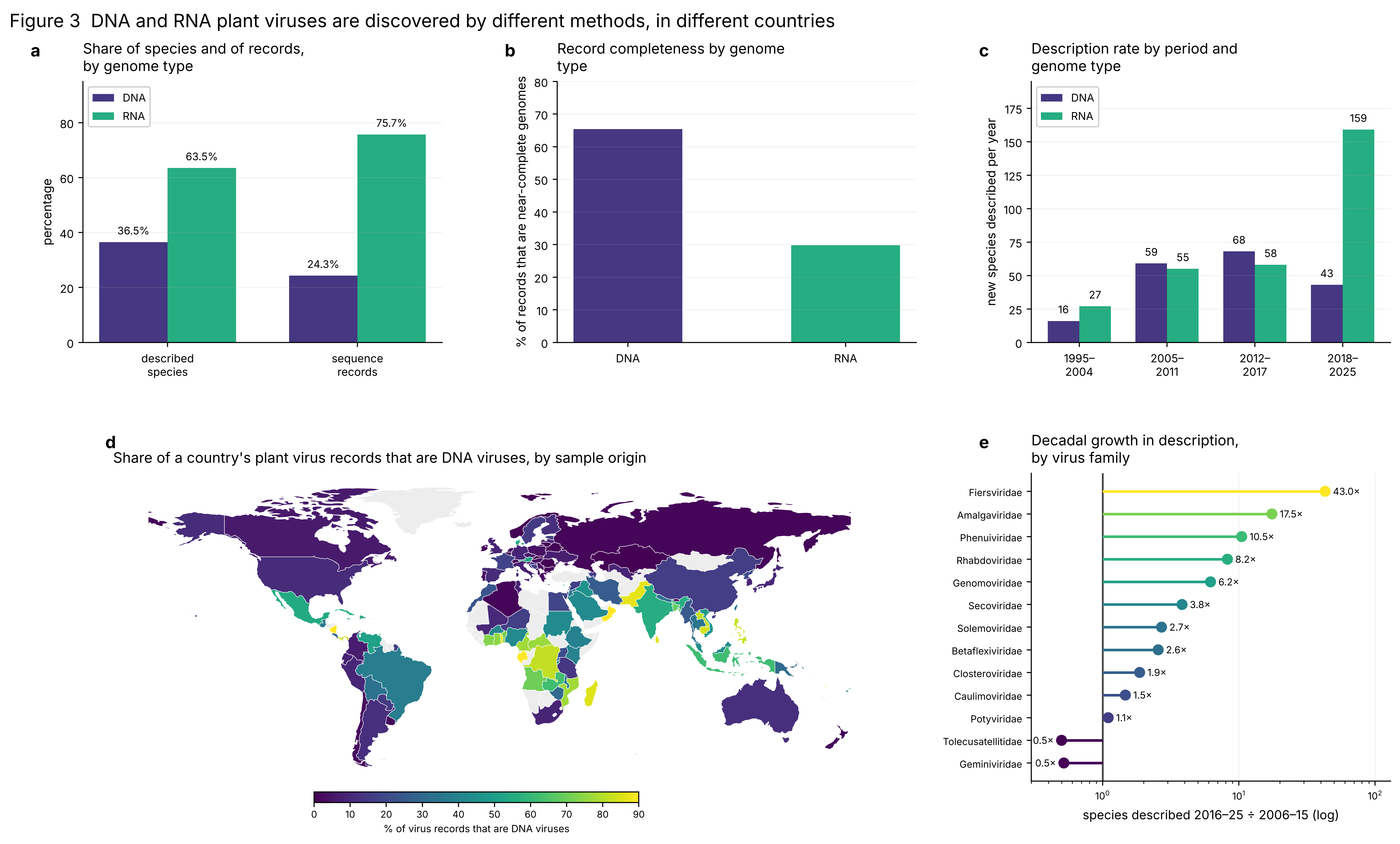

### Study2_Figure4_discovery_over_time.pdf

#### Figure 4 Discovery accelerates, but efficiency per sequence has collapsed

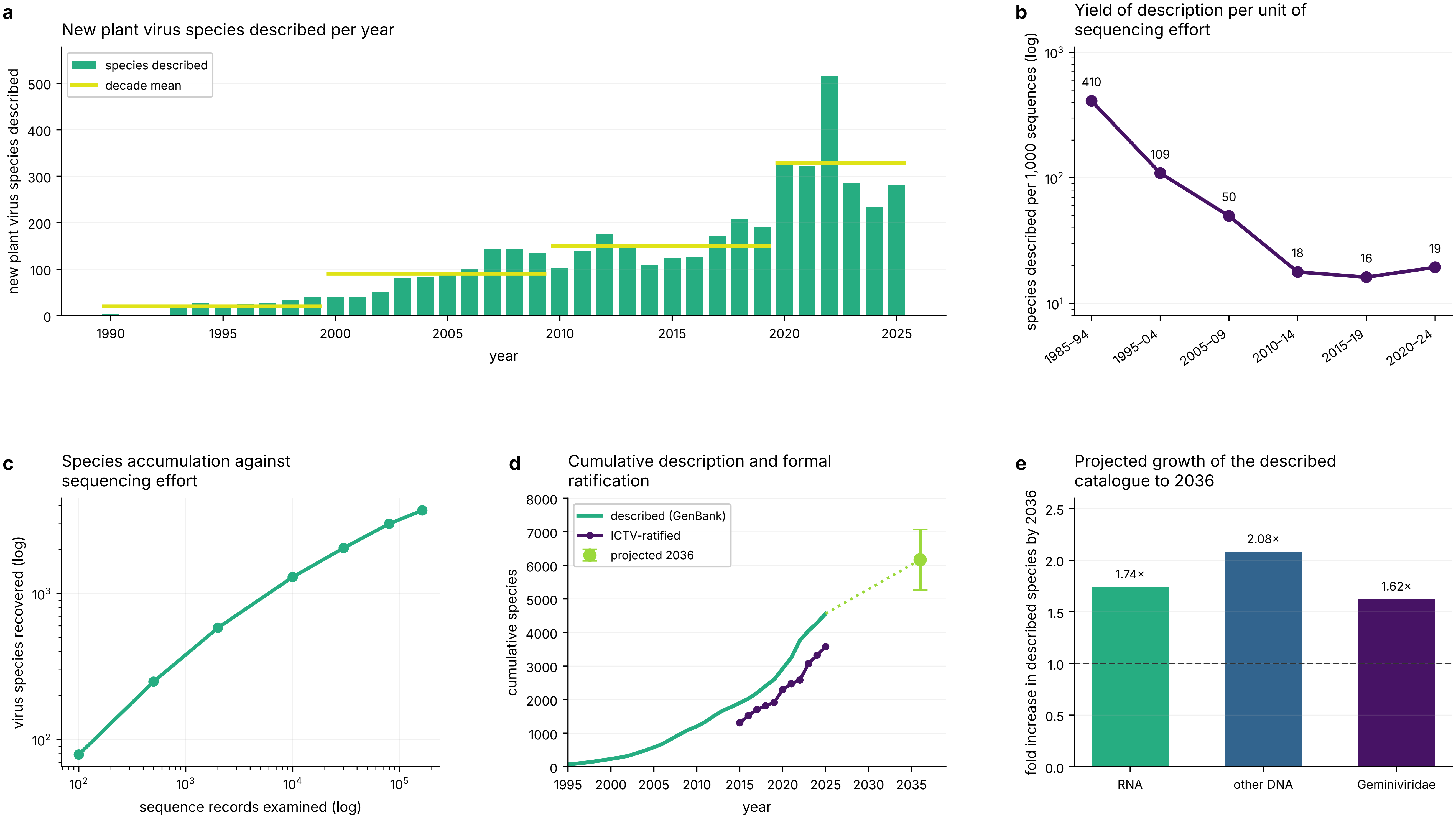

### Study2_Figure4_discovery_over_time.png

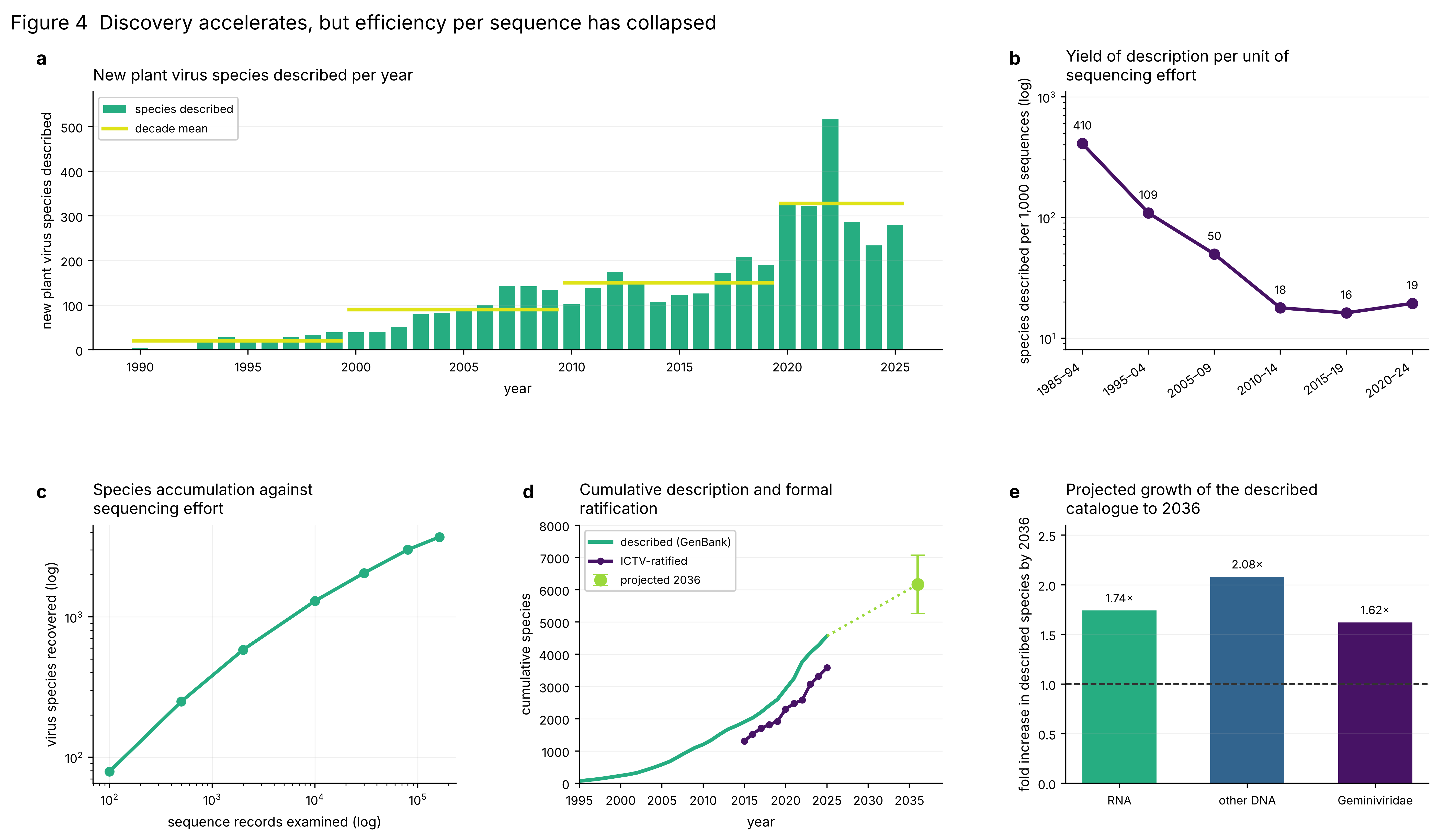

### Study2_Figure5_scaling_laws.pdf

#### Figure 5 How plant virus richness accumulates, and why wild hosts are not redundant

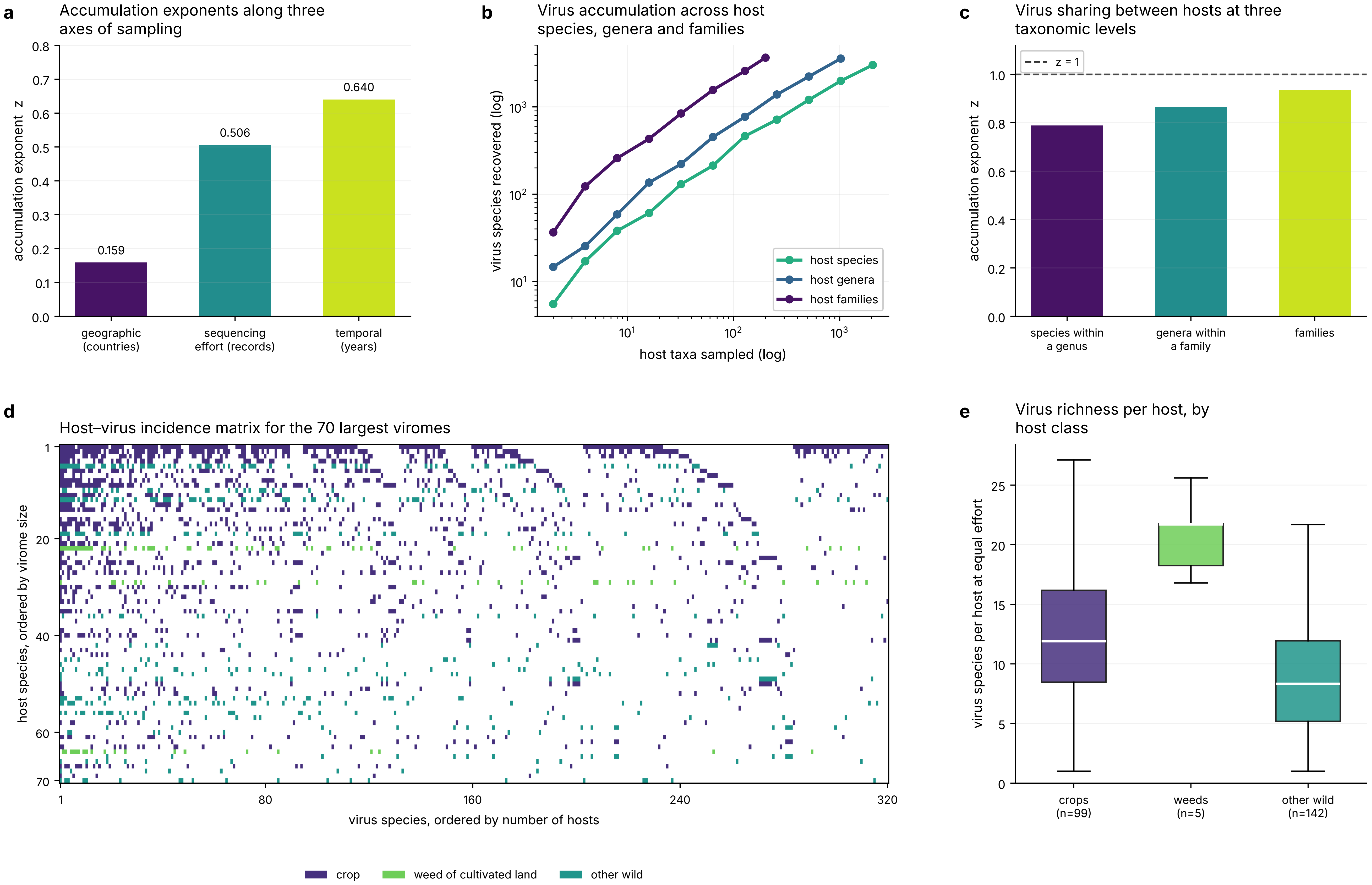

### Study2_Figure5_scaling_laws.png

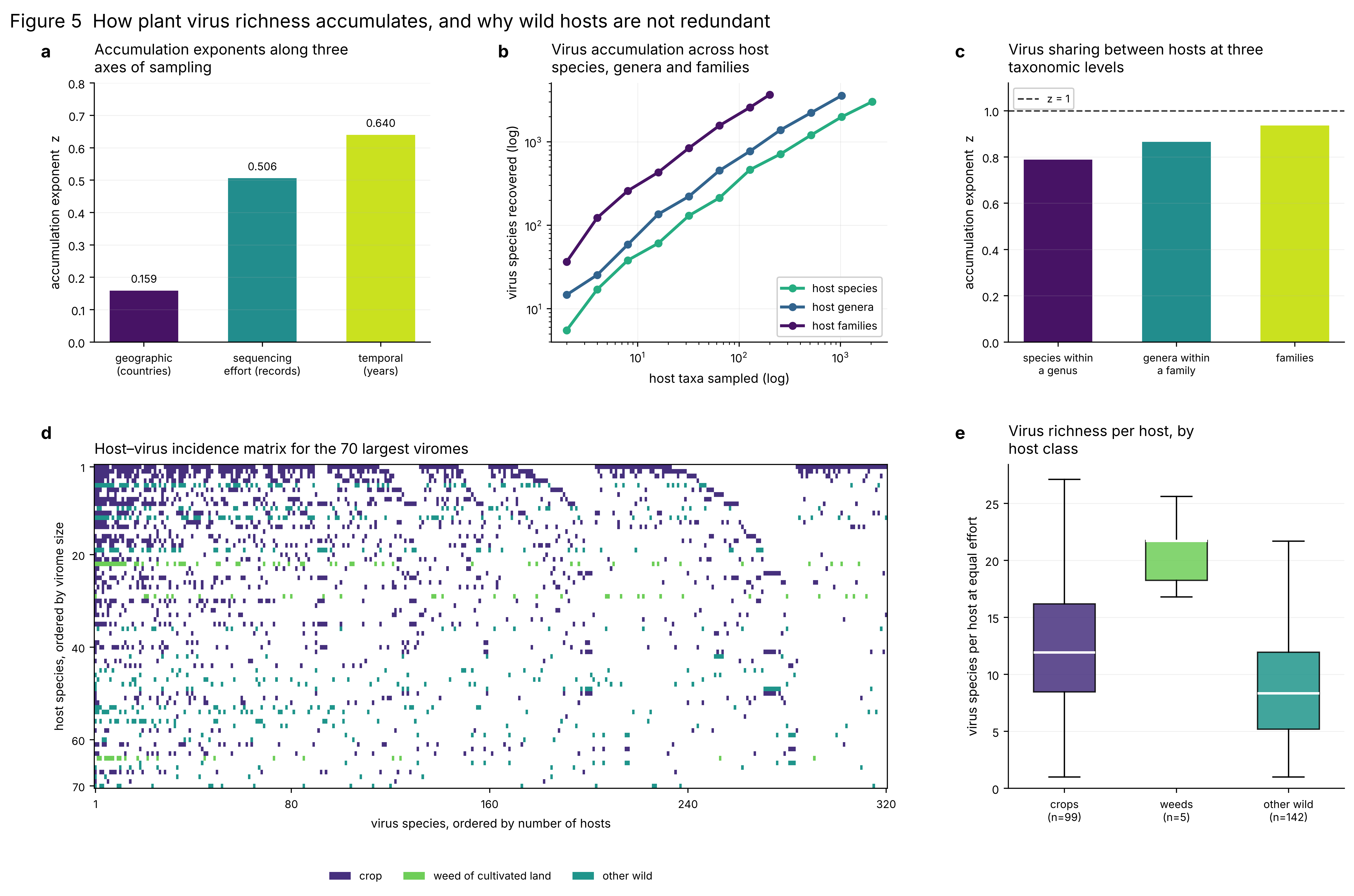

### Study2_Figure6_sampling_coverage.pdf

Figure 6 How little of the plant kingdom has been sequenced in a way that can reveal viruses

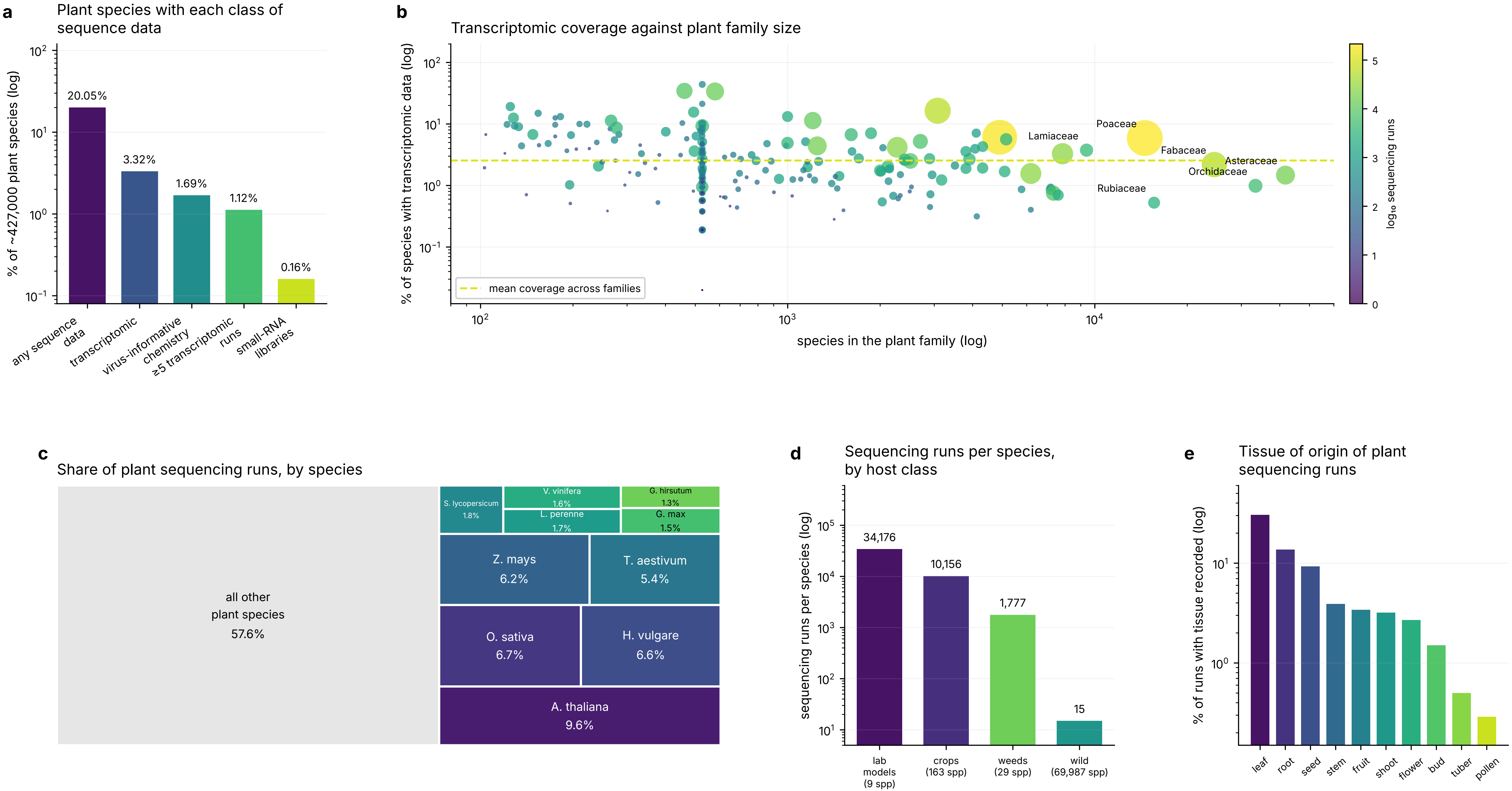

### Study2_Figure6_sampling_coverage.png

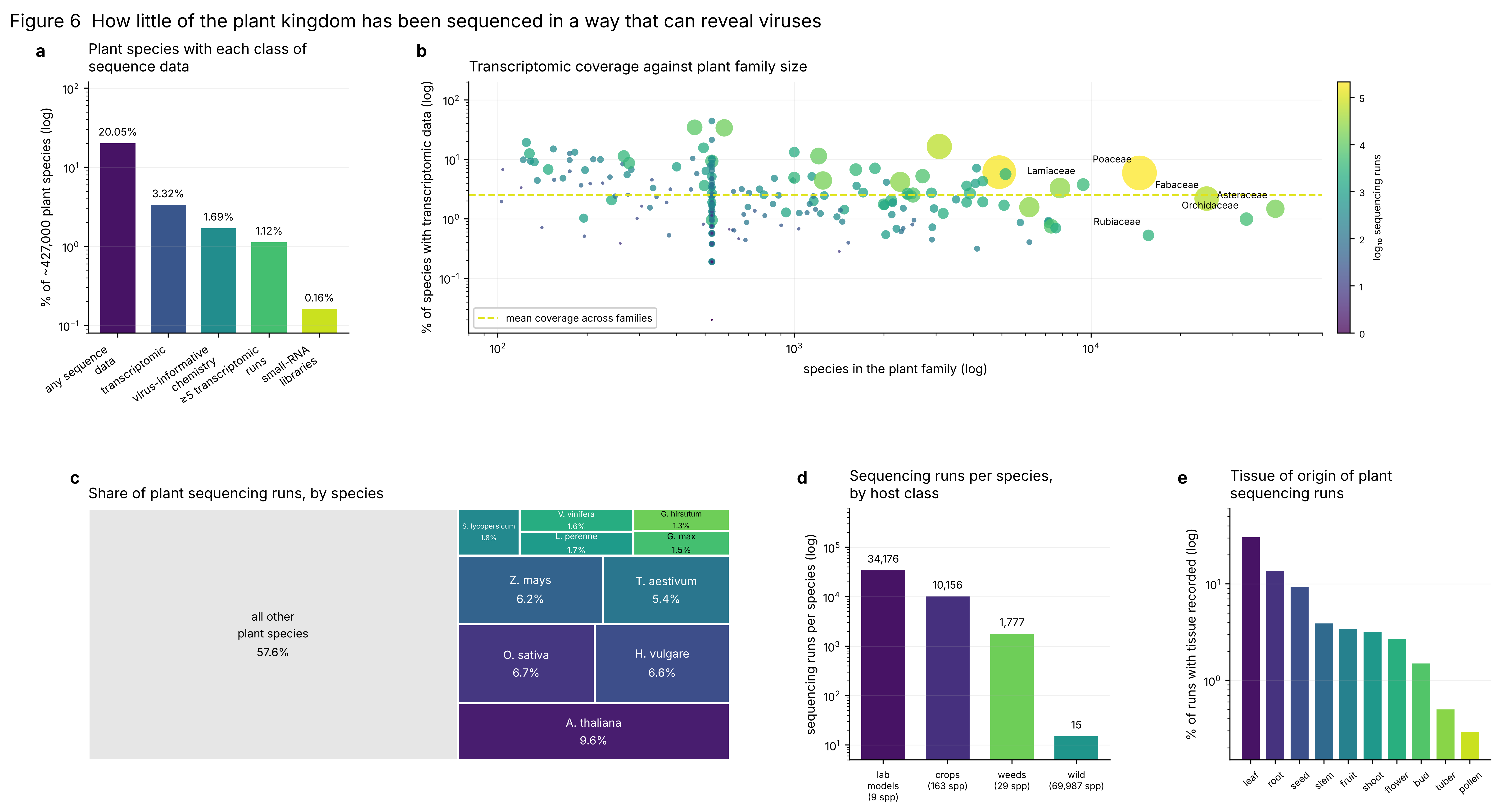

### Study2_Figure7_geography.pdf

#### Figure 7 The geography of plant sequencing, virus discovery, and where diversity actually is

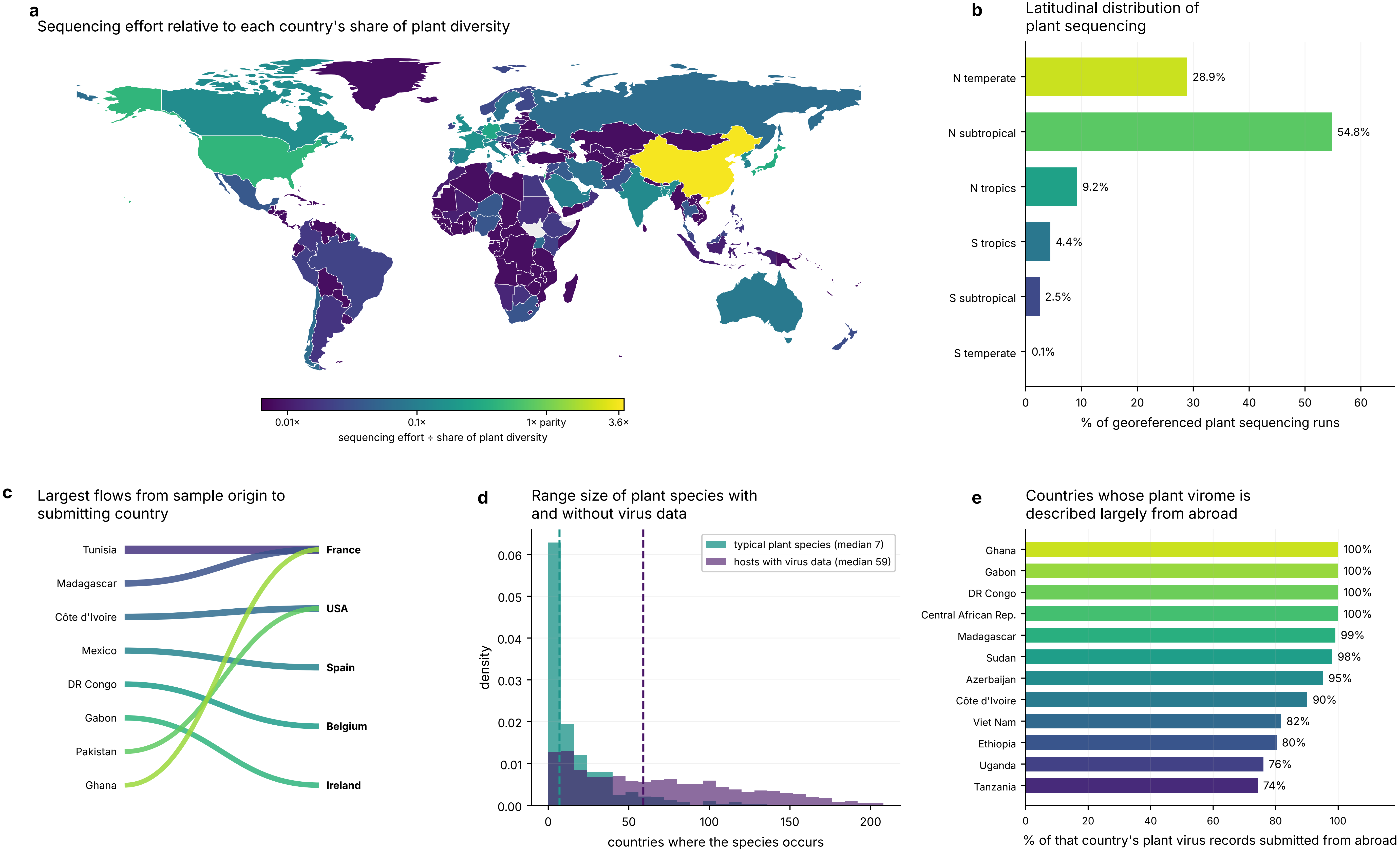

### Study2_Figure7_geography.png

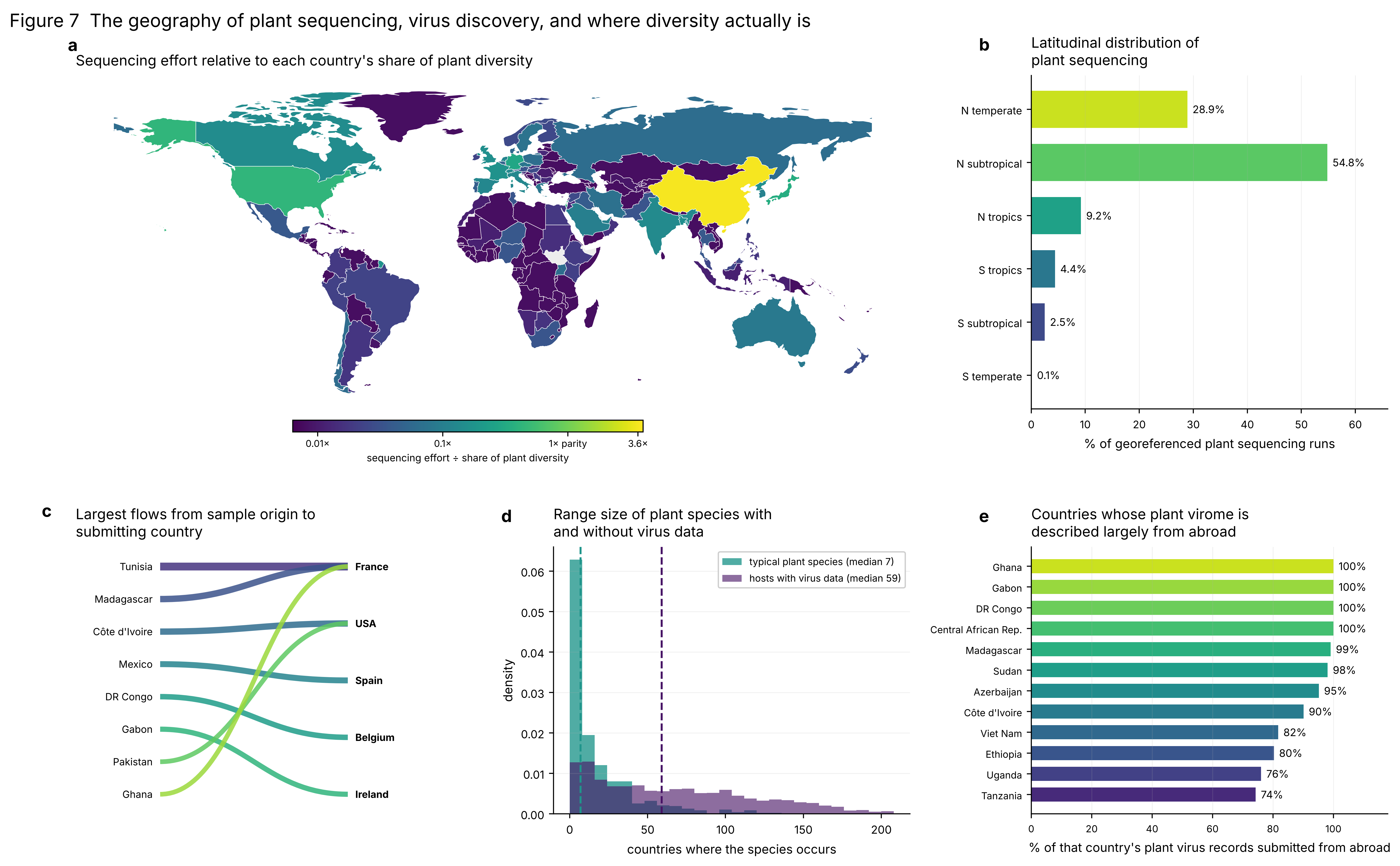

### Study2_Figure8_where_to_sample.pdf

#### Figure 8 Where the undescribed plant virosphere is concentrated

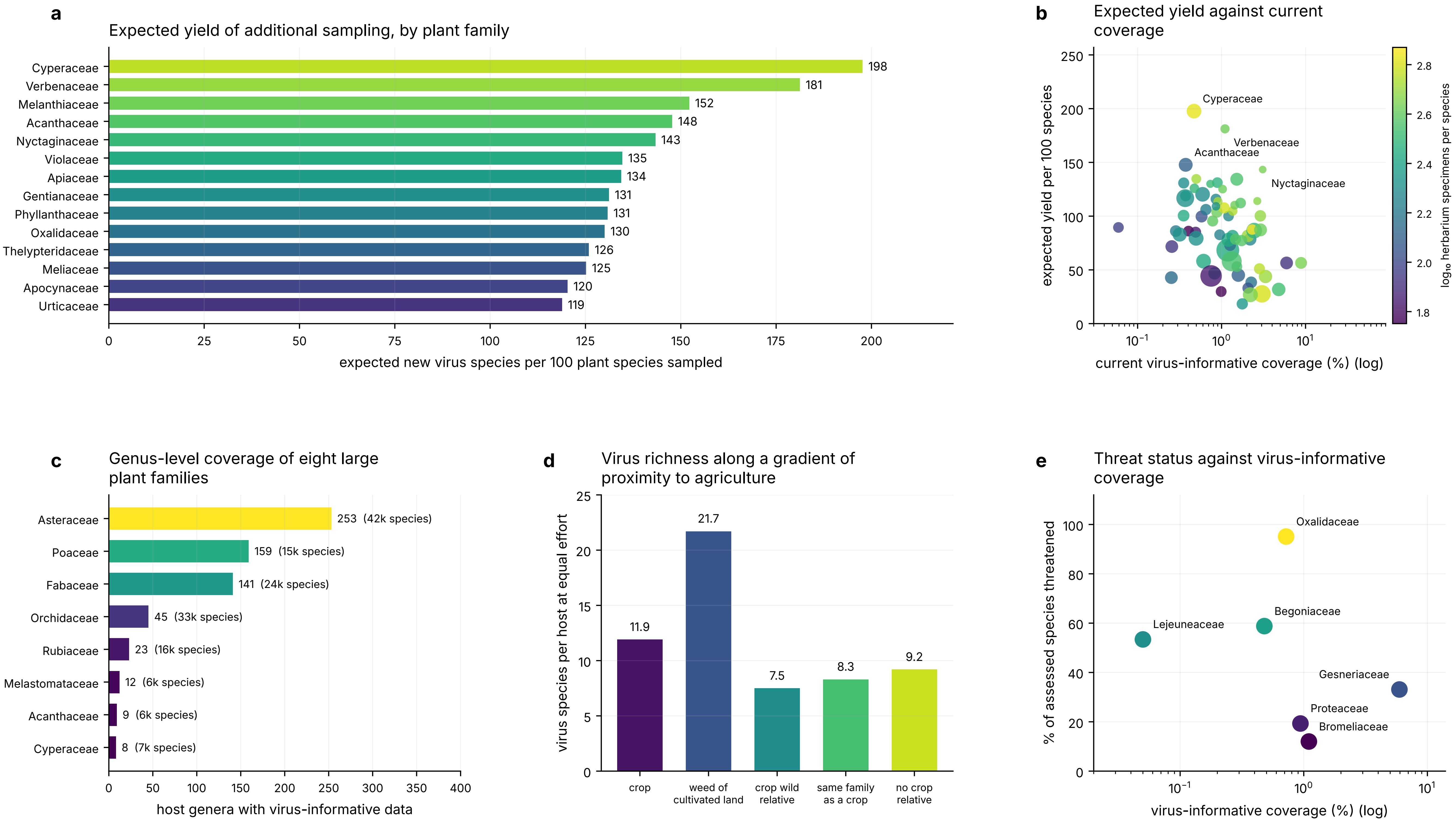

### Study2_Figure8_where_to_sample.png

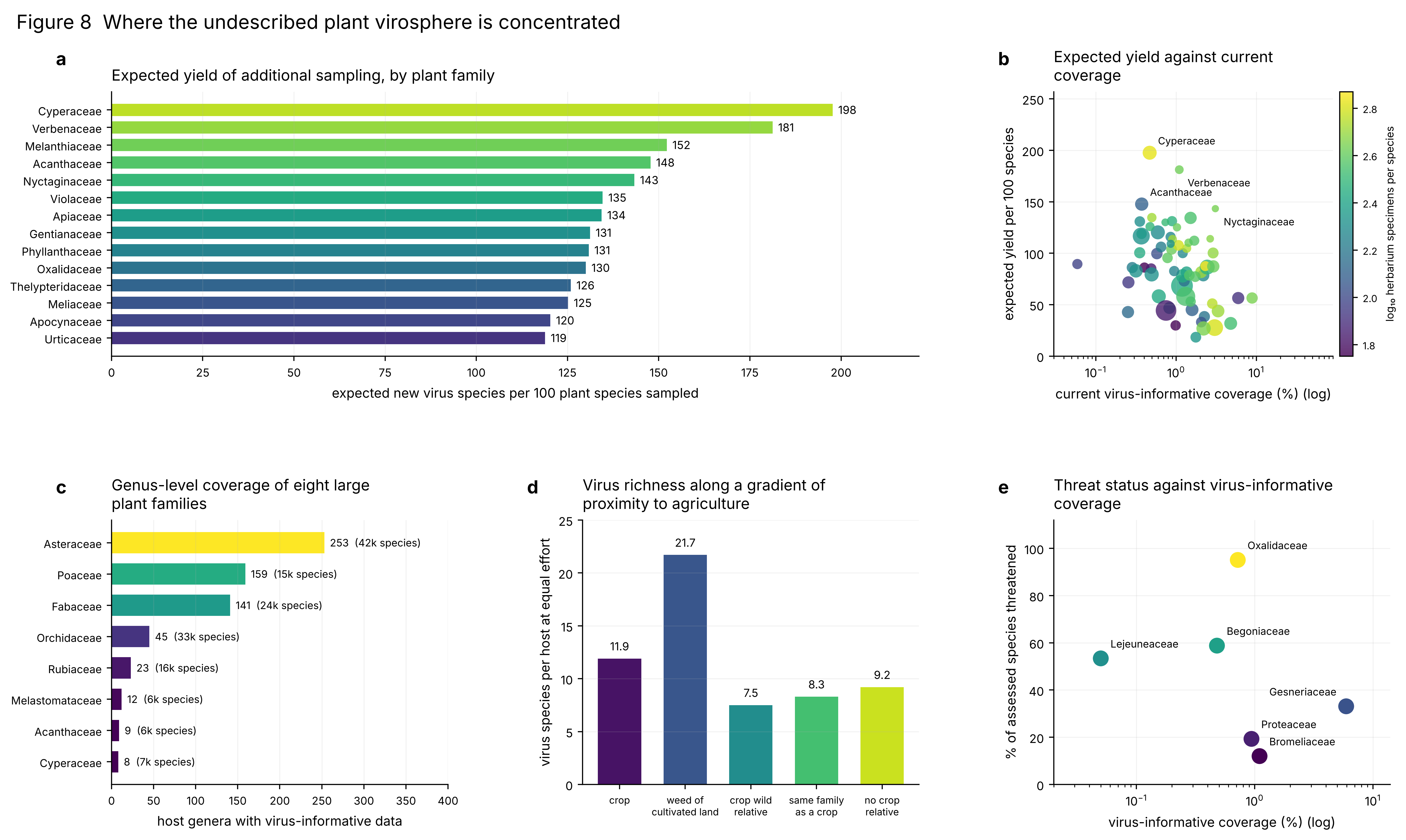

### Study2_Figure9_validation.png

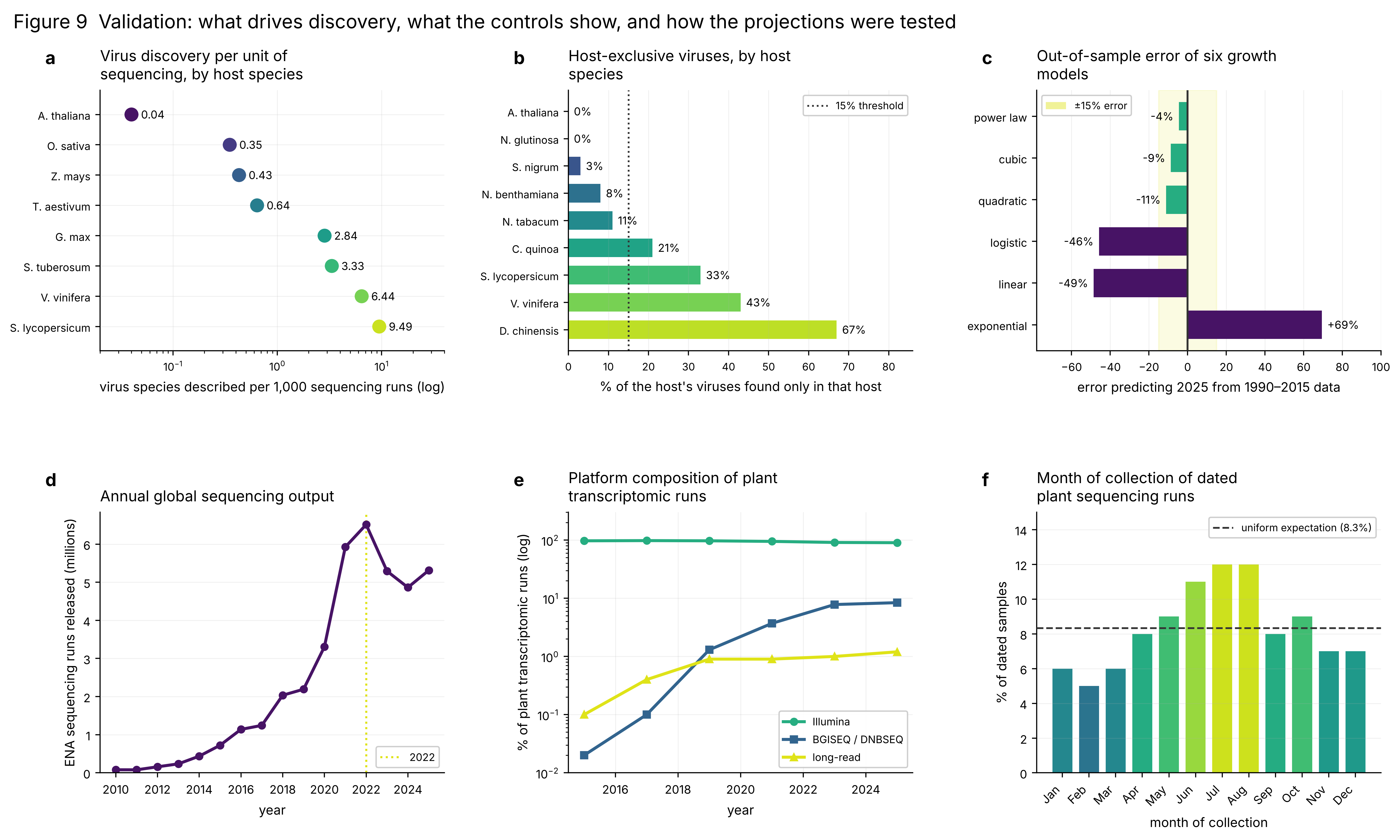

### Study2_Figure10_mining_latency.pdf

#### Figure 10 Data-mining latency in plant virus discovery

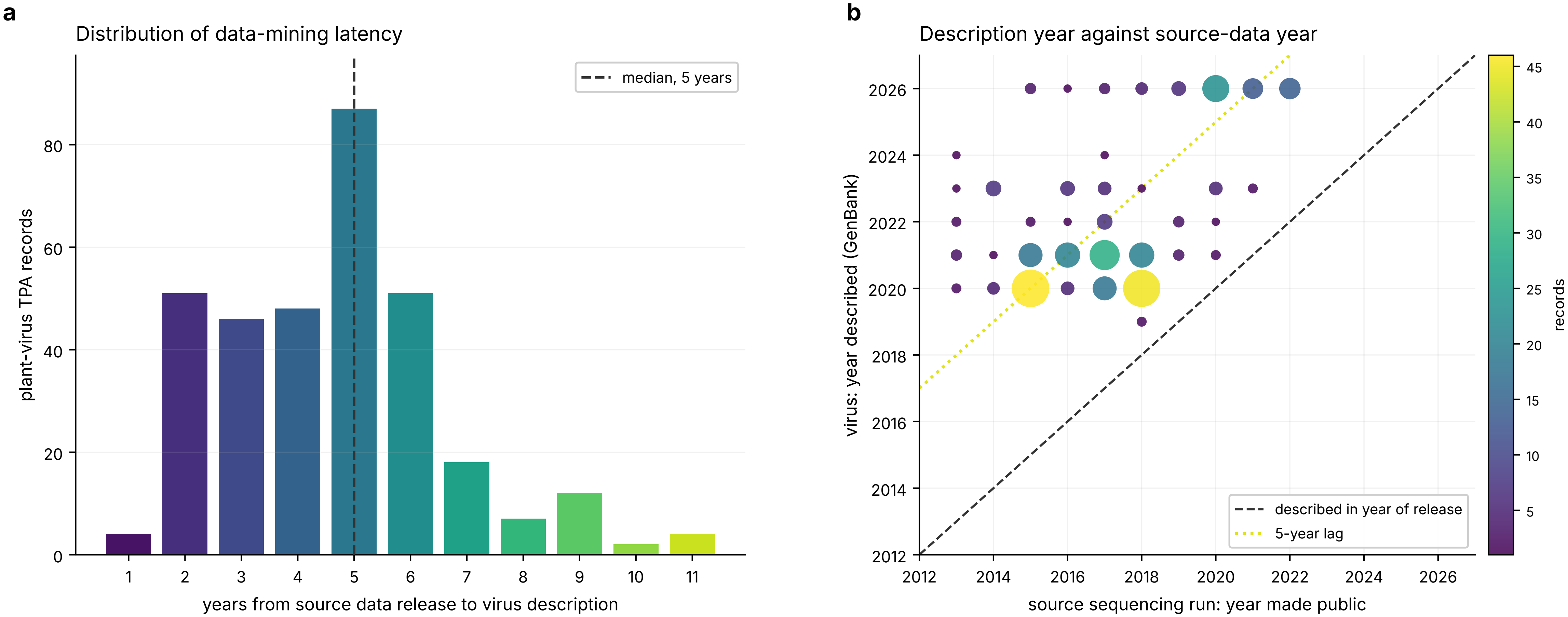

### Study2_Figure10_mining_latency.png

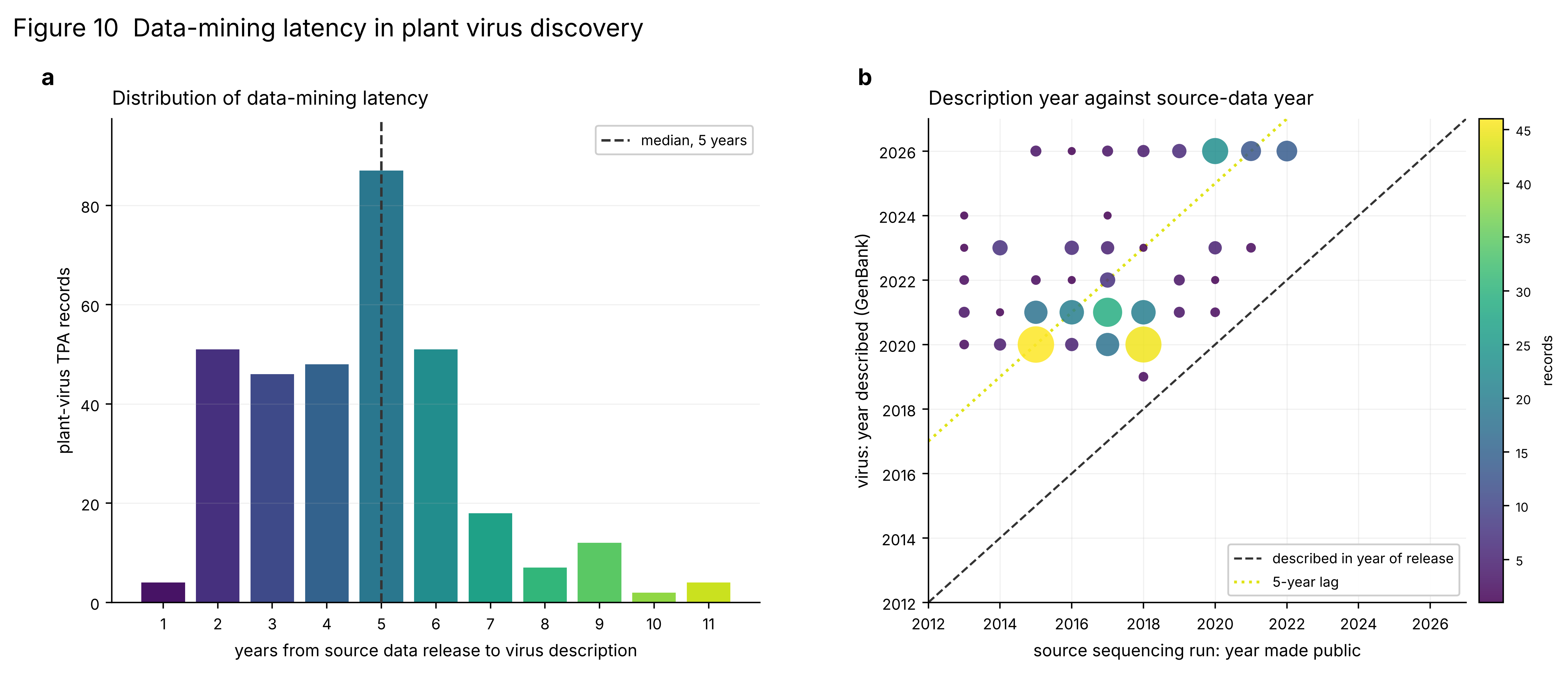

### Study2_FigureS1_strategy_returns.pdf

#### Figure S1 Expected returns from competing plant virus discovery strategies, on a fixed budget

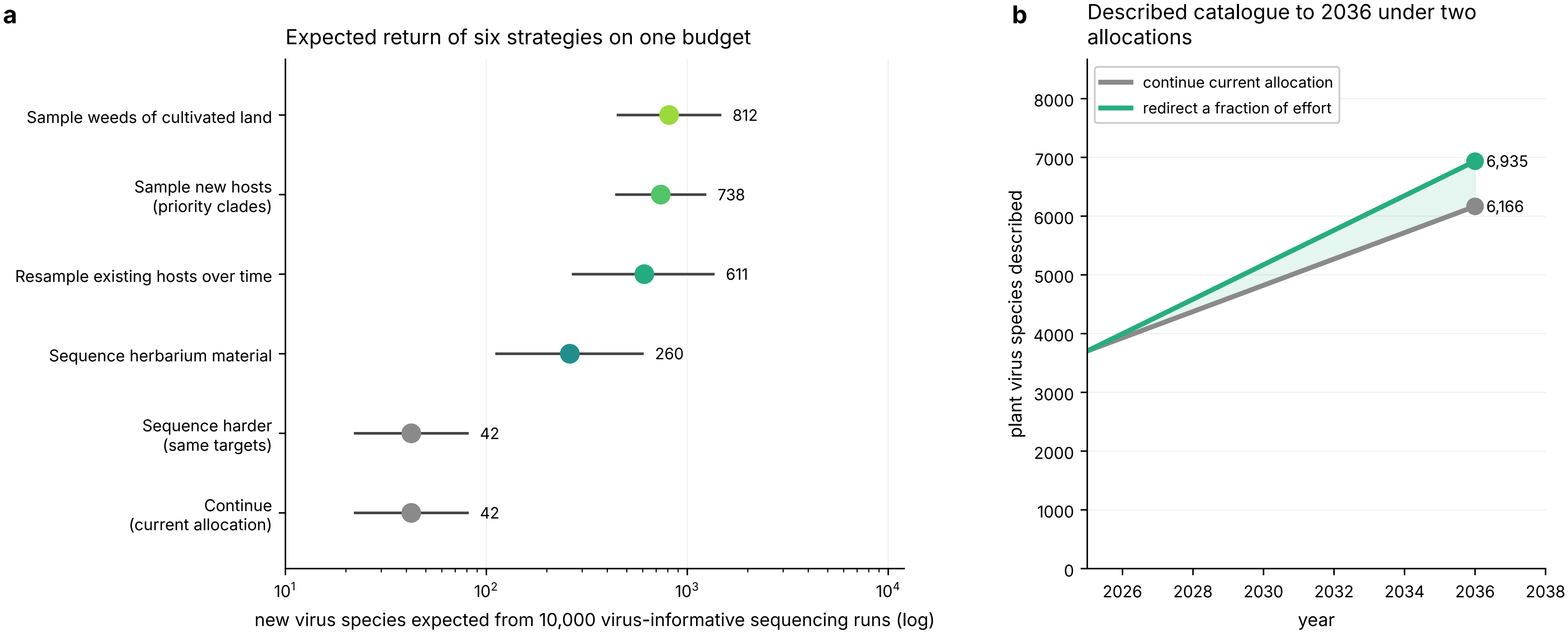

### Study2_FigureS1_strategy_returns.png

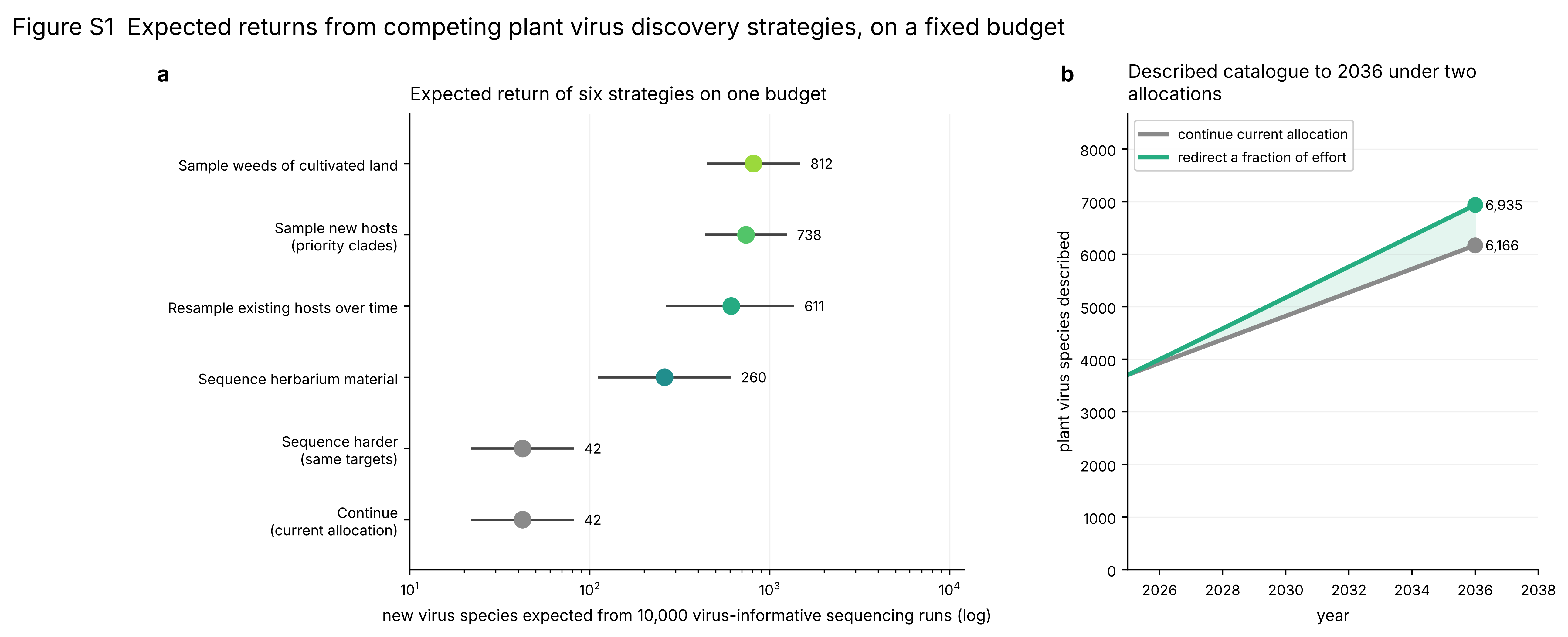
